# Iterative Structure-Guided Design of Small Molecules That Disrupt a Pathogenic RNA–Protein Interaction

**DOI:** 10.64898/2026.12.17.774848

**Authors:** Jingsong Shan, Amirhossein Taghavi, Shruti Choudhary, Jonathan L. Chen, Kisu Sung, Raphael I. Benhamou, Matthew A. Fountain, Jessica L. Childs-Disney, Matthew D. Disney

## Abstract

Structure-guided medicinal chemistry has transformed the discovery of small molecules targeting proteins, yet its application to RNA remains limited by conformational dynamics and a scarcity of experimentally characterized RNA–ligand complexes. Here, we demonstrate that successive rounds of NMR-guided medicinal chemistry can transform a weak RNA-binding screening hit into a potent modulator of a disease-causing RNA. Targeting the expanded r(CUG) repeat responsible for myotonic dystrophy type 1, we identified a quinazoline scaffold that selectively recognizes repeating U/U internal loops. NMR-restrained structural models of three successive RNA–ligand complexes revealed conserved recognition elements and chemically accessible growth vectors that guided iterative ligand optimization. Integration of these structural insights with high-throughput synthesis afforded a monovalent small molecule with a greater than 150-fold improvement in biochemical potency over the initial hit. Remarkably, the final round of optimization enhanced inhibition of the RNA–protein interaction by over 60-fold without a corresponding increase in apparent RNA-binding affinity, accompanied by more extensive perturbations of neighboring base pairs involved in protein recognition. The optimized compound inhibited the pathogenic RNA–protein interaction in vitro and in cells with IC₅₀ values of 0.6 µM and 3 µM, respectively, and rescued multiple alternative splicing defects in patient-derived myoblasts. These findings establish a framework for iterative structure-guided medicinal chemistry of RNA and highlight the potential to optimize biological activity through modulation of the local RNA environment beyond improvements in binding affinity.

## INTRODUCTION

Leveraging structural information that describes the 3-dimensional (3D) conformation a macromolecule to guide drug design began in the 1950s and 1960s when the first X-ray crystal structures of myoglobin and hemoglobin were reported by Perutz and Kendrew.^1^ Since then, structure-based drug design (SBDD) has become an integral part of drug discovery.^2–4^ A high-resolution atomic structure of a target macromolecule in both *apo* and *holo* forms provides invaluable information about binding site topology as well as the interactions (hydrogen bonds, electrostatic interactions, etc.) that govern molecular recognition of the target.^5, 6^ Different techniques are available to determine a 3D structure of a macromolecule bound to a ligand including X-ray crystallography,^7^ nuclear magnetic resonance (NMR) spectrometry,^8^ and cryogenic electron microscopy (cryo-EM),^9^ each with its own advantages and limitations. One key advantage of cryo-EM and NMR spectrometry is that they capture the structural dynamics of the macromolecule, which can be modeled by molecular dynamics simulations,^10^ particularly important for RNA.^11, 12^ Indeed, virtual screening campaigns that employ ensemble molecular docking have had greater success for RNA targets.^13, 14^ Here, the structure of a high-throughput screening hit complexed to its RNA target resolved by NMR spectrometry guided design of analogs, affording a bioactive small molecule that binds and deactivates the root cause of myotonic dystrophy type 1 (DM1), the trinucleotide RNA repeat expansion, r(CUG)^exp^.

This r(CUG)^exp^ is harbored in the 3′ untranslated region (UTR) of the dystrophia myotonia protein kinase (*DMPK*) gene.^15, 16^ When repeat length exceeds 50, the RNA adopts a long hairpin structure with repeating units of a 1×1 nucleotide UU internal loops, or 5′C<u>U</u>G/3′G<u>U</u>C (where the underlined letters indicate the noncanonically paired nucleotides).^17^ These loops are high affinity binding sites for the alternative splicing regulator muscleblind-like 1 protein (MBNL1) as well as other RNA-binding proteins (RBPs);^18^ thus, DM1, an autosomal dominant disorder, is caused by an RNA gain-of-function. The RBPs are sequestered in nuclear foci with concomitant loss-of-function.^19^ Sequestration of MBNL1 in particular leads to mis-regulation of alternative pre-mRNA splicing events and disease-associated phenotypes.^20, 21^ Thus, one therapeutic strategy for the treatment of DM1 is to eliminate r(CUG)^exp^ with antisense oligonucleotides (ASOs),^22^ CRISPR/Cas9 gene editing,^23^ or small molecules with degrading modes of action, or to prevent the binding of MBNL1 using oligonucleotides, peptides,^22, 24, 25^ or small molecules.^26–28^

RNA-focused chemical libraries have been developed to improve the discovery of small molecules that selectively bind structured RNA motifs,^29^ such those present in r(CUG)^exp^. Early studies demonstrated that libraries enriched with known RNA-binding chemotypes such as aminoglycosides, benzimidazoles, indoles, and diamidine-like scaffolds produce substantially higher hit rates in RNA screening assays compared with conventional protein-targeted compound collections.^30^ In particular, screening RNA-focused compounds against libraries of RNA structural motifs yielded hit rates approaching ∼19%, whereas protein-focused libraries showed hit rates of only ∼1%.^30, 31^ These studies highlight that incorporating prior knowledge of RNA-binding scaffolds and motifs can significantly improve the efficiency of identifying RNA-binding ligands.

Subsequent efforts expanded this concept through curated datasets and large screening campaigns designed to identify general principles of RNA–small molecule recognition. Resources such as Inforna,^32^ ROBIN,^33^ and related RNA-ligand datasets (e.g., R-BIND^34^) compile experimentally validated RNA-binding molecules and have been used to derive common structural and physicochemical features associated with RNA recognition. Analysis of these datasets indicates that RNA-binding molecules often exhibit distinctive properties, including enriched aromatic heterocycles, higher nitrogen content, increased polar surface area, and fewer rotatable bonds compared with typical protein-binding compounds.^29^ These insights have guided the design of more diverse RNA-focused libraries and fragment collections,^35, 36^ enabling systematic exploration of RNA-targeting chemical space and facilitating the development of computational and experimental approaches for RNA-targeted drug discovery.^29^

In this study, we present a generalizable workflow using a high-throughput biochemical assay^37^ to screen an RNA-focused library^30^ for inhibitors of the r(CUG)^exp^-MBNL1 complex, medicinal chemistry to define structure-activity relationships (SAR), biophysical assays to assess binding affinity and specificity, and cellular evaluation in model systems and patient-derived myoblasts. The workflow afforded a bioactive small molecule that binds with low µM affinity, inhibits the toxic r(CUG)^exp^-MBNL1 complex in vitro and in cells with low µM IC_50_s, and rescues multiple DM1-associated alternative pre-mRNA splicing defects in patient-derived myoblasts.

## METHODS

### Small molecule inhibition of r(CUG)_12_-MBNL1 complex formation in vitro

A previously reported TR-FRET assay^37^ was used to screen small molecules for inhibiting formation of the r(CUG)_12_–MBNL1 complex and to measure IC_50_s for various compounds. In brief, 5′-biotinylated r(CUG)_12_ (80 nM final concentration) was folded in 1× Folding Buffer (20 mM HEPES, pH 7.5, 110 mM KCl, and 10 mM NaCl) by heating at 60 °C followed by slowly cooling to room temperature on the benchtop. The buffer was adjusted to 1× Assay Buffer (20 mM HEPES, pH 7.5, 110 mM KCl, 10 mM NaCl, 2 mM MgCl_2_, 2 mM CaCl_2_, 5 mM dithiothreitol (DTT), 0.1% (w/v) bovine serum albumin (BSA), and 0.05% (v/v) Tween-20), and then MBNL1-His_6_ (60 nM final concentration) was added. The samples were equilibrated at room temperature for 5 min, followed by addition of the compound of interest. For high-throughput screening, the concentration of the compound was 100 µM, and the samples were prepared in 384-well plates. For IC_50_ measurements, the samples were prepared in microcentrifuge tubes as described above. After incubating for 15 min at room temperature, streptavidin-XL665 and anti-His_6_-Tb antibody were added to final concentrations of 40 nM and 0.44 ng/µL, respectively. The total volume of the assay was 10 µL. Samples were incubated for 1 h at room temperature. For IC_50_ measurements, 9 µL of the sample was transferred to a well of a 384-well plate. TR-FRET was measured on a Molecular Devices SpectraMax M5 plate reader. Fluorescence was first measured using an excitation wavelength of 345 nm and an emission wavelength of 545 nm (fluorescence due to Tb). TR-FRET was then measured by using an excitation wavelength of 345 nm, an emission wavelength of 665 nm, a 200 µs evolution time, and a 1.5 ms integration time. The ratio of fluorescence intensity of 545 and 665 nm as compared to the ratios in the absence of ligand (maximum FRET) and in the absence of RNA (minimum FRET) was used to calculate percent inhibition. TR-FRET inhibition rate was calculated using Equation 1:

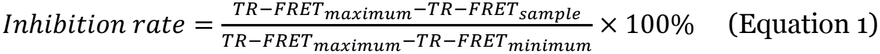

Hits from the HTS were defined as those that inhibited TR-FRET by at least 50%. The IC_50_ (half-maximal inhibitory concentration) was calculated by fitting dose-response curves to a four-parameter logistic (4PL) equation:

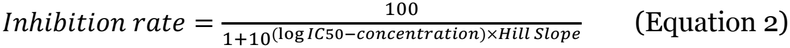

### Preparation of NMR samples

The self-complementary RNA oligonucleotide, r(GACAGC<u>U</u>GCUGUC) harboring one 5′C<u>U</u>G/3′G<u>U</u>C internal loop, was purchased from Dharmacon, deprotected per the manufacturer’s recommended protocol, and desalted using PD-10 Sephadex columns (Cytiva) using the manufacturer’s recommended protocol. The r(CUG)_4_ oligonucleotide, 5’-GCGC<u>U</u>GC<u>U</u>GCU<u>GAAA</u>AGC<u>U</u>GC<u>U</u>GCGC-3’, where internal and hairpin loop nucleotides are underlined) and the fully base paired control RNA where the UU loop was replaced with an AU base pair (5’-GCGCUGCUGCU<u>GAAA</u>AGCAGCAGCGC-3’) were purchased from Dharmacon (GE Healthcare) as HPLC-purified oligonucleotides. The RNA oligonucleotides were dissolved in NMR Buffer (5 mM KH_2_PO_4_/K_2_HPO_4_, pH 6.0, and 0.25 mM EDTA) or NMR Buffer supplemented with 50 mM NaCl. RNA samples were reannealed by heating to 95 °C for 3 min, and then slowly cooling the sample to room temperature for the duplex RNA and snap cooled on ice for RNA hairpins.

### NMR spectroscopy

NMR samples in Shigemi tubes were acquired on Bruker Avance III 600, 700, 850, and 900 MHz spectrometers. Both 1D and 2D spectra were acquired at the indicated temperature (5, 9, 15, 25, 30 and/or 35 °C). Excitation sculpting was applied to suppress the water signal in samples containing 95% H_2_O.^38^ The water peak was used to reference proton chemical shifts. All 1D NMR spectra were processed and assigned with Bruker TopSpin; 2D NMR spectra were processed with TopSpin or NMRPipe^39^ and assigned with SPARKY.^40^

#### 1D NMR Studies

To prepare ligand-RNA samples for water-ligand observed via gradient spectroscopy (WaterLOGSY^41^) experiments, 15 µM of RNA was mixed with 300 µM of compound to afford a 1:20 RNA:compound ratio. For imino titration experiments, RNA samples were prepared in buffer at a final concentration of 50 µM, folded, and then titrated with **6**, **24**, or **27** (10 mM stock concentration) affording an RNA:ligand ratios ranging from 1:0 to 1:4. RNA-based imino titrations were performed by preparing a 50 µM RNA sample and mixing with compounds dissolved in DMSO-D_6_, affording an RNA:ligand ratio of 1:1. RNA-based competition assays were performed using 50 µM of r(CUG)_4_. After adding the ligand, affording a final molar ratio of 1:1, the complex was titrated with the fully base-paired construct, reaching a final concentration of the base-paired construct at 10× the concentration of r(CUG)_4_. A highly concentrated base-paired construct was used for the titrations, affording <5% change in the final volume.

#### K_d_ measurements

Changes in chemical shift perturbations (ΔCSP) were plotted as a function of RNA concentration and fitted by nonlinear regression in GraphPad Prism using a one-site specific binding model, Y = B_max_X/(*K*_d_+X), where X is the RNA concentration, Y is the observed chemical shift perturbation, B_max_ is the maximum chemical shift perturbation at saturation, and *K*_d_ is the equilibrium dissociation constant.

#### 2D NMR Studies

For 2D NMR experiments, the concentration of RNA was 0.3 mM, and the concentration of compound (**6**, **24**, or **27**) was 0.6 mM. The final concentration of DMSO-d_6_ was no greater than 5% (v/v).

### Methods for obtaining distance and dihedral restraints

Proton assignments were made by analyzing nuclear Overhauser effect (NOE) cross-peaks in 2D nuclear Overhauser effect spectroscopy (NOESY) spectra collected in H_₂_O and D_₂_O, while correlation cross-peaks in double quantum filtered correlation spectroscopy (DQF-COSY) spectra recorded in D_₂_O. Assigned RNA–RNA NOESY cross-peak volumes from 100 ms and/or 175 ms NOESY spectra were integrated using SPARKY, and distance restraints were obtained using the isolated spin-pair approximation.^42^ NOE volumes were referenced to fixed intra-residue distances: H2′–H1′ (2.75 Å) or cytosine/uracil H5–H6 (2.45 Å). Observed imino and amino proton NOEs were used to identify Watson–Crick and wobble G–U base pairs. For hydrogen-bonded base pairs, the distance restraints between hydrogen bond donors and acceptors were set to 2.1 ± 0.3 Å. The H6/H8–H1′ NOESY cross-peak volumes were weaker than the H5–H6 cross-peaks, indicating that the χ dihedral angle adopted an anti-conformation.^43^ Accordingly, χ was constrained between 170° and 340° (anti) for all residues except terminal residues and those in the 5’C<u>U</u>G/3’G<u>U</u>C loops.

The RNA duplex is self-complementary and therefore symmetric. Upon ligand binding, we expected the symmetry to be broken and observe two sets of peaks corresponding to structural changes in the r(CUG) nucleotides on opposite strands. For all the compounds studied, there was only one set of RNA cross-peaks, indicating fast exchange among multiple states and resulting in averaged chemical shifts rather than two distinct resonance sets. In addition, NOESY cross-peaks between terminal nucleotide protons and the compounds indicate end-stacking interactions, suggesting that a strict 1:1 compound:5’C<u>U</u>G/3’G<u>U</u>C stoichiometry may not be present. These observations would indicate the NOEs would be weaker than expected, so the restraint distance bounds between the compound and RNA protons were broadened to 3–7 Å to accommodate potentially shorter distances. Strand specific distance restraints between the compound and nucleotide protons were problematic because the two strands could not be distinguished in the NMR spectra. To provide a usable model for binding, compounds were manually positioned into the binding site, and restraints were systematically assigned to one strand or the other. For all three compounds, the quinazoline ring was positioned based on observed NOEs to one strand; due to their size and position on the quinazoline ring the bulky groups could only exhibit interactions with the opposite strand. Therefore, the protons distal to the quinazoline ring protons were restrained to nucleotide protons on the opposite strand. The 3–7 Å restraint bounds between the compound and RNA protons also allowed sufficient mobility to position the compounds in the binding pocket. Structural calculations produced conformations characteristic of A-form RNA, with localized distortion of the UU mismatch consistent with the available NMR observations.

### NMR-restrained modeling methods

A starting structure for the r(CUG) repeat-containing construct was generated using Nucleic Acid Builder and UCSF Chimera solely to provide a physically reasonable starting geometry (A-form RNA) for subsequent structure calculations.^44, 45^ Compounds with correct protonation state at physiological pH (7.4) were incorporated in the modeling. At this stage, no experimental NMR restraints were applied, and the initial model was not intended to represent the final bound conformation. The initial ligand-RNA structures were then minimized using AMBER. Structure calculations were carried out by AMBER^46^ using restrained molecular dynamics with simulated annealing (SA). Parameters were provided by the parm99χ_YIL force field.^47^

The system was heated from 0 to 1,000 K in 5,000 steps for 5 ps, then gradually cooled to 100 K in 93,000 steps for 93 ps, and then cooled to 0 K in 2,000 steps for 2 ps. The Generalized Born implicit solvent model with 0.1 M NaCl was used to represent solvent.^48^ Force constants were set to 20 kcal mol^−1^ Å^−2^ for NOEs; simulated annealing was repeated with different initial velocities to generate ensembles of structures. The structures were then put through 1000 iterations of conjugate gradient restrained energy minimization to generate the final structure. The resulting structures were then analyzed based on the number of restraint violations and overall energy. For each ligand-RNA complex, the 20 structures with the fewest distance restraint violations were assembled into a final ensemble of structures. Root mean square deviations (RMSDs) between heavy atoms in each ensemble were calculated using VMD.^49^ Overall, these NMR restraint models primarily serve to guide and orient the compound within the binding site to provide insight into structural interactions that correlate with changes in binding and to progress the lead compound to optimized analogs.

### Cell culture

HeLa480 cells^50^ were cultured in Dulbecco’s Modified Eagle Medium (DMEM; Corning, cat. #15-017-CV) supplemented with 10% (v/v) fetal bovine serum (FBS; Gibco, cat. #12676029), 1% (v/v) Antibiotic-Antimycotic Solution (Corning, cat. #30-004-CI), and 1% (v/v) Glutagro (Corning, cat. #25-015-CI).^50^

DM1 patient-derived conditional MyoD-fibroblasts (*DMPK* bearing 1300 CUG repeats) and wild-type conditional MyoD-fibroblasts were generously provided by Denis Furling (Centre de Recherche en Myologie, UPMC/INSERM/CNRS, Institute Myologie, Paris, France).^51^ Cells were propagated in DMEM (4.5 g/L glucose, without L-glutamine and sodium pyruvate; Corning, cat. #15-017-CV) supplemented with 15% (v/v) FBS (Gibco, cat. #16-000-044), 1% (v/v) Glutagro (200 mM; Corning, cat. #25-015-CI), and 1% (v/v) Antibiotic-Antimycotic Solution. Differentiation was induced by switching to DMEM (same base formulation) containing 100 µg/mL human transferrin (Sigma, cat. #T8158-1G), 10 µg/mL insulin (Sigma-Aldrich, cat. #I0516-5ML), 2 µg/mL doxycycline (freshly added from 1000× DMSO stock), and 1% (v/v) Antibiotic-Antimycotic solution. All cultures were maintained and differentiated at 37 °C in a humidified incubator with 5% CO_₂_ and were used at passages <20. Prior to experimental use, cells were confirmed to be free of mycoplasma contamination.

### NanoBRET assay to study cellular r(CUG)^exp^-MBNL1 complex formation

^52^ HeLa480 cells^50^ were co-transfected in a 6-well plate (∼80% conflency) with 2500 ng plasmid encoding HaloTag-MBNL1 and 50 ng plasmid encoding NanoLuc-MBNL1 using 8 µL of FuGENE® HD Transfection Reagent (Promega, cat. #E2311) in 110 µL of Opti-MEM (Giboco, cat. #31985070), following the manufacturer’s protocol. The transfection mixture was incubated for 10 min at room temperature and then added to the cells, which were in growth medium. After incubating the cells for 20 h, they were reseeded into white 96-well tissue culture plates (Corning, cat. #3903) at a density of 1.2 × 10⁴ cells per well (∼70% conflunecy) in the presence of 200 nM HaloTag NanoBRET 618 Ligand (Promega, cat. #N1662). Following a 4 h incubation at 37 °C to allow the cells to adhere to the plate, compounds (200× stocks prepared in DMSO; 0.5% (v/v) final concentration) were added directly to the culture medium at final working concentrations, and incubation continued for 16 h prior to analysis. Control wells (three per experiment) contained 100 µL of growth medium with no compound of interest or NanoBRET 618 ligand.

The next day, 1× NanoLuc substrate and 20 µM extracellular NanoLuc inhibitor (Promega, cat. #N2160) were added to the wells. Following a 5 min incubation at room temperature, the interaction between MBNL1 and r(CUG)_480_ was quantified by NanoBRET using the GloMax Discover System (Promega, cat. #GM3000). Luminescence was recorded with dual filters: a 460/80 nm bandpass for the donor (NanoLuc) and a 610 nm long-pass for the acceptor (HaloTag ligand), each with a 500 ms integration time. The corrected NanoBRET ratio was then calculated in milliBRET units (mBU) according to Equation 3:

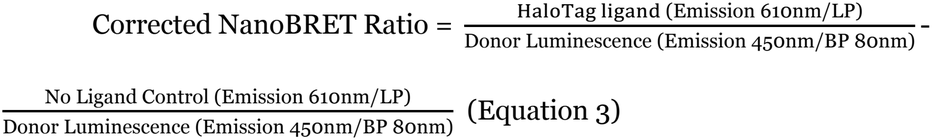

Cell viability was measured using the CellTiter-Glo 2.0 Cell Viability Assay (Promega, cat. #G9242) following NanoBRET measurements. After recording the NanoBRET signal, CellTiter-Glo 2.0 reagent was equilibrated to room temperature and added to each well in a 1:1 ratio with the culture medium (e.g. 125 µL of reagent for 125 µL of medium in a 96-well plate per well). Plates were shaken at 500–700 rpm for 30 min at 37 °C. Total luminescence was then measured using the GloMax Discover System according to the manufacturer’s protocol. Relative luminescence units (RLU) from vehicle-treated cells were compared to those from compound-treated wells to assess effects on cell viability.

### Analysis of alternative pre-mRNA splicing events

To investigate the rescue of disease-associated splicing defects by small molecules **24** and **27**, DM1 patient-derived fibroblasts^51^ were seeded into 12-well plates and maintained in growth medium until they reached a confluency of ∼100%. The growth medium was then removed and replaced with differentiation medium with or without compound, and the cells were incubated for 48 h. The final concentration of DMSO in all samples, whether compound- or vehicle-treated, was 0.1% (v/v). Following treatment, total RNA was extracted using a Zymo Quick RNA Miniprep Kit per the manufacturer’s instructions, including the on-column DNase I treatment. Approximately 250 ng of RNA was reverse transcribed at 50 °C using qScript cDNA synthesis kit (Quanta BioSciences) in a 20 µL reaction volume per the manufacturer’s recommended protocol.

For PCR amplification to assess alternative pre-mRNA splicing events, 2 µL of the cDNA reaction was used as a template and amplified using GoTaq DNA Polymerase (Promega, cat. #M3005) and the primers indicated in **Table S1** with a final volume of 25 µL. Next, 30 cycles of: denaturation at 95 °C for 30 s, annealing at 58 °C for 30 s, and extension at 72 °C for 1 min were completed, followed by a final extension step at 72 °C for 5 min. PCR products were analyzed and quantified using a 5300 Fragment Analyzer System (Agilent Technologies) with the dsDNA 910 Reagent Kit (35–1500 bp). DNA concentration for each band is automatically calculated by integrating each peak area and normalizing to fragment size using the software’s built-in calibration curve. These concentration values were used to compare the relative abundance of the exon-included (+e) and exon-skipped (−e) amplicons. An extra band above the *MBNL1* Exon 5 inclusion (+e) and Exon 5 exclusion (−e) peaks is a heteroduplex DNA species formed by annealing between the two amplicons, which was excluded from the exon-inclusion calculation.

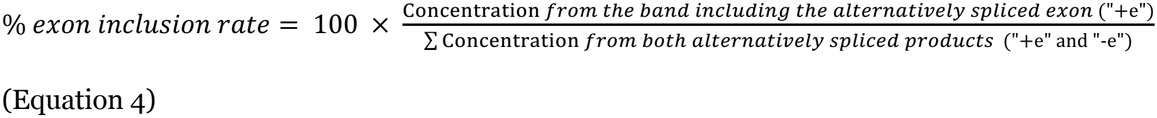

Additionally, MyoD expression levels were measured using RT-qPCR as a biomarker of differentiation, while *DMPK* and *MBNL1* transcript levels were measured to rule out transcriptional effects potentially caused by the test compounds. For these analyses, the same cDNA samples generated from the splicing analyses were used. For each biological replicate, a 35 µL qPCR master mix was prepared, sufficient for three 10 µL technical replicates. Each 35 µL sample contained 17.5 µL of 2× SYBR Green Master Mix (Applied Biosystems), 0.2 µM of each primer (**Table S1**), 2 µL of cDNA template, and nuclease-free water. Reactions were amplified as follows: 95 °C for 2 min; 40 cycles of 95 °C for 15 s, and 60 °C for 1 min. Melt-curve analysis was used to verify amplification specificity. Transcript levels of *MyoD* and *DMPK* were normalized to *GAPDH* using the ΔΔCt method.^53^

### Target validation using a bleomycin A5 conjugate

DM1 patient-derived fibroblasts were seeded in 24-well plates and maintained in growth medium until they reached ∼100% confluency. The growth medium was removed and replaced with differentiation medium supplemented with the indicated concentrations of **28**. For competition experiments, cells were treated with 5 µM of **28** and varying concentrations of **27** (0, 1, 5, or 20 µM). The final DMSO concentration in all samples, including vehicle-treated myoblasts, was kept constant at 0.1% (v/v). Cells were maintained under these conditions for 48 h. After treatment, cells were lysed, and total RNA was purified using the Zymo Quick-RNA Miniprep Kit with on-column DNase I digestion according to the manufacturer’s protocol. *DMPK* transcript levels were measured by using RT-qPCR as described in “**Analysis of alternative pre-mRNA splicing events**”.

## RESULTS

### High-throughput screening of an RNA-focused library for inhibiting r(CUG) repeat-MBNL1 complex formation

A previously reported RNA-focused library^30^ was screened using a time-resolved fluorescence resonance energy transfer (TR-FRET)-based assay that reports on the formation of r(CUG) repeat-MBNL1 complexes.^37^ The library was designed from known RNA-binding small molecules and contains 3,271 small molecules. Physicochemical properties of the RNA-focused library were compared with those of the ChemBridge Core (n = 2500) and Express libraries (n = 3009). The RNA-focused library exhibited a mean molecular weight of 366.6 ± 58.6 Da, cLogP of 3.24 ± 1.33, TPSA of 71.4 ± 20.4 Å², 1.39 ± 0.86 hydrogen bond donors, and 4.88 ± 1.41 hydrogen bond acceptors (**Figure 1A and Table S2**). Relative to the parent ChemBridge libraries, the RNA-focused collection was enriched in compounds with greater polarity and hydrogen bonding capacity while maintaining moderate lipophilicity (**Table S2**). These properties are consistent with previously reported trends among RNA-targeted small molecules^29^ and were used to bias library selection toward chemotypes likely to engage structured RNA targets.^54^ Approximately 20% of the final collection was intentionally selected outside these criteria to preserve chemical diversity and explore underrepresented regions of chemical space.^32^ Bemis–Murcko^55^ scaffold analysis was used to classify the 3,271 RNA-focused small molecules according to core ring and linker architectures (**Figure S1**). Murcko scaffolds represent the core structural framework of a molecule, consisting of its ring systems and connecting linkers after removal of terminal substituents and side chains. After removal of terminal substituents, the resulting scaffolds were grouped by recurring heteroaromatic core motifs. This analysis showed that the library is dominated by nitrogen-rich heteroaromatic scaffolds, including quinazoline-containing cores, five-membered azoles, benzimidazoles, indoles, and related fused heteroaromatic systems. Quinazoline-containing scaffolds represented the largest chemotype class, while azole- and benzimidazole-containing scaffolds formed additional prominent clusters (**Figure 1A**). In contrast, purine-like nucleobase scaffolds were rare or absent, indicating that the library was not simply enriched for nucleobase mimics but instead emphasized drug-like heteroaromatic frameworks with potential for RNA recognition.

**Figure 1.**
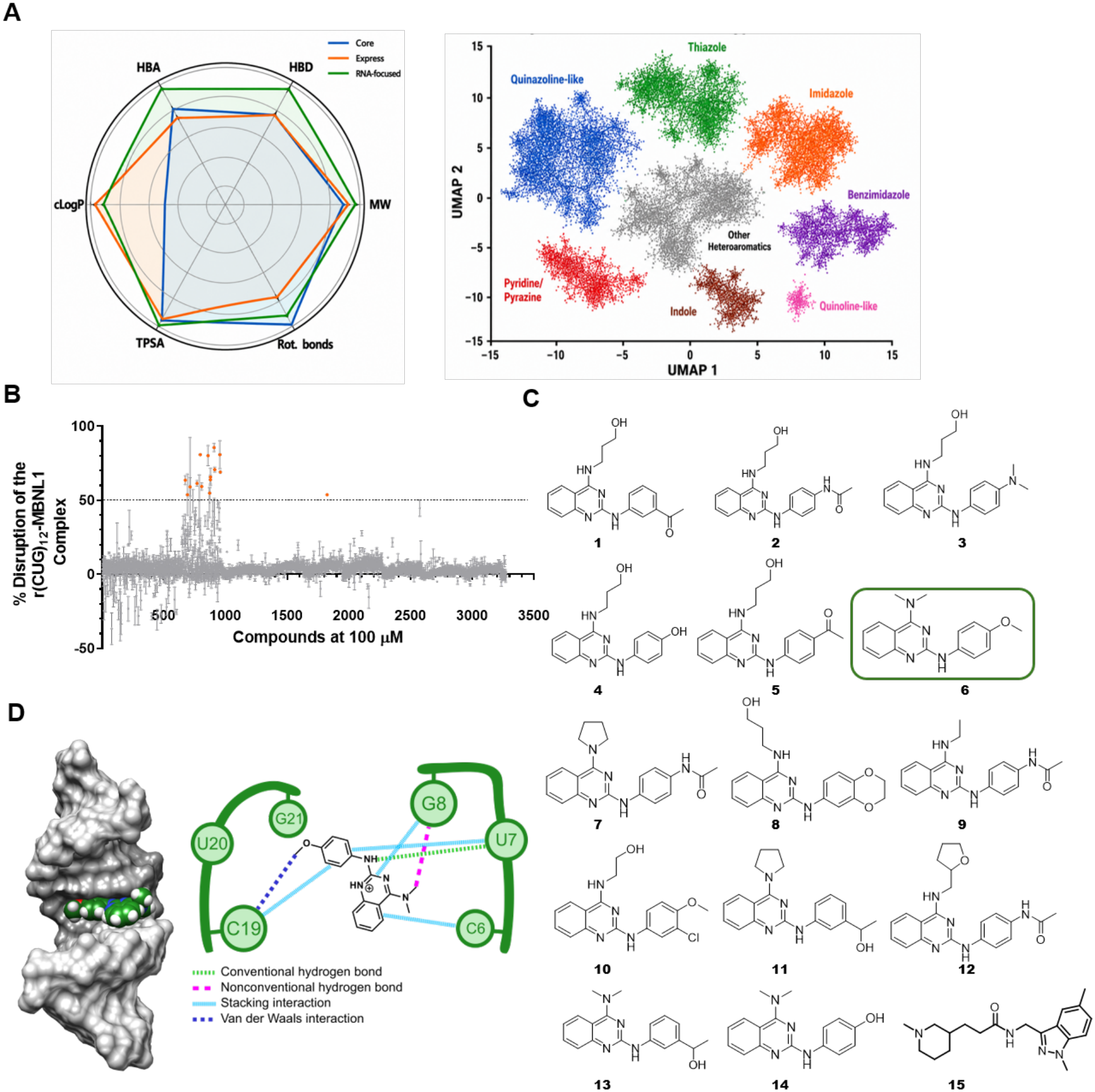
Identification of a quinazoline scaffold as a selective binder of r(CUG)^exp^. (A) Overview of the RNA-focused screening library. Left, radar plot comparing the average physicochemical properties of the RNA-focused collection with the Chembridge Core and Express subsets, illustrating enrichment of molecular features associated with RNA recognition.^29^ Right, UMAP visualization generated from Morgan fingerprints (radius = 2; bits = 2048) showing the chemical diversity of the 3,271-member RNA-focused library and the distribution of the major heteroaromatic chemotypes. Quinazoline-containing compounds constitute the largest scaffold class, representing ∼44% of the library. (B) High-throughput time resolved fluorescence resonance energy transfer (TR-FRET) displacement assay monitoring disruption of the r(CUG)_12_-MBNL1 complex. Each compound was screened at a concentration of 100 µM. The dashed line denotes the activity threshold used to define primary hits, and compounds exceeding this cutoff were advanced for secondary validation. (C) Chemical structures of the 15 compounds selected for dose-response evaluation following primary screening. Compound **6**, highlighted in green, was selected for further structural and mechanistic studies based on its potency, favorable physicochemical properties, and suitability for NMR characterization. (D) NMR-derived binding model of **6** bound to a model r(CUG) repeat RNA. Left, solvent-accessible surface representation illustrating ligand occupancy within the U/U internal loop. Right, detailed interaction map showing π-stacking, conventional and non-conventional hydrogen bonds, and van der Waals contacts that stabilize the complex, providing the structural basis for subsequent structure-guided optimization.

The RNA-focused library was screened in TR-FRET based MBNL1 displacement assay at a concentration of 100 µM (**Figure 1B**). In this assay, RNA–protein complex formation is quantified using bi-r(CUG)_12_ and MBNL1-His_6_, and disruption of the complex by a small molecule reduces TR-FRET intensity. Compounds that suppressed more than 50% TR-FRET signal were carried forward to IC_50_ measurements, affording 15 small molecules (0.46% hit rate). Interestingly, 14 of the 15 small molecules share a quinazoline core while the other is an indazole (**Figure 1C**). Of these, seven share a hydroxypropylamine modification at C5 of the quinazoline.

The IC_50_ values of the primary TR-FRET hits ranged from 44 µM to >100 µM, where the most potent compounds were **2** (44 ± 3 µM), **14** (48 ± 4 µM), **5** (52 ± 5 µM), **3** (52 ± 5 µM), and **12** (53 ± 6 µM) (**Figure S2**). Structure–activity relationship (SAR) analysis based on the primary screening data revealed that the active compounds were not broadly distributed across unrelated scaffolds but instead clustered around a conserved anilinoquinazoline chemotype. This scaffold consists of a quinazoline heteroaromatic core linked through an anilino substituent to a second aromatic ring, with variable polar substituents appended to either the quinazoline or aryl region. Several trends were observed in the IC_50_ data. First, the anilinoquinazoline core likely represents the minimum recognition scaffold for disruption of the r(CUG)_₁₂_–MBNL1 complex. Second, polar side chains, particularly hydroxyalkylamino substituents, were frequently observed among the more active compounds. For example, **1 – 5** each contain hydroxyalkylamino or related polar substituents, suggesting that hydrogen bonding functionality may contribute to RNA–ligand complex engagement. Finally, aryl substituents bearing hydrogen bond donors or acceptors, including acetanilide, phenol, methoxy, or hydroxyalkyl groups, were tolerated. In contrast, compounds with similar quinazoline cores but less favorable substituent placement or weaker polar functionality showed reduced potency, with several analogs displaying IC_50_ values >100 µM. Thus, the quinazoline core alone is not sufficient for activity; productive disruption of the RNA-protein complex appears to require an appropriate combination of a planar heteroaromatic scaffold and peripheral polar functionality.

These trends support a preliminary pharmacophore model composed of: (i) a planar quinazoline heteroaromatic core capable of stacking or groove interactions with RNA; (ii) an anilino linker that projects a second aromatic ring into the binding region; and (iii) one or more peripheral hydrogen bonding groups, such as alcohols, phenols, amides, or amino alcohols, that may engage RNA bases and the phosphate backbone. The relatively narrow IC_50_ range among the active compounds suggests that potency is not driven by a single substituent but rather by the combined spatial arrangement of aromatic surface area and polar contacts.

Although **2** exhibited the lowest IC_50_ value in the primary screen, **6** was selected for further characterization due to its superior aqueous solubility under NMR conditions, enabling acquisition of high-quality structural data that could not be readily obtained for several of the more potent analogs. The resulting 3D structure of the **6**–RNA complex (vide infra) provided insight into the molecular basis of binding and established a structural framework for subsequent optimization efforts. Analysis of the complex identified key ligand–RNA interactions and revealed regions of the scaffold that could potentially tolerate modification. Consequently, **6** served not only as a validated RNA-binding ligand but also as a structural starting point for structure-based optimization, including analog design and prioritization as well as high-throughput synthesis, collectively aimed at improving affinity, selectivity, and physicochemical properties.

### Compound 6 binds r(CUG) repeats

In the TR-FRET assay, small molecules can inhibit r(CUG)^exp^-MBNL1 complex formation by binding to the RNA or to the protein. The former are expected to improve DM1-associated cellular phenotypes while the latter is expected to exacerbate them by further inhibiting MBNL1 function. The binding of a r(CUG) model duplex that contains one 5’C<u>U</u>G/3’G<u>U</u>C binding site by **6** was therefore assessed by WaterLOGSY (ligand-observed) experiments and by imino proton titrations (RNA-observed). Addition of **6** to a duplex model of a r(CUG) repeat afforded negative NOEs relative to water in WaterLOGSY spectra (**Figure S3**). WaterLOGSY signals for the unbound small molecule were opposite to those when bound to the RNA, indicative of binding rather than compound aggregation.

To gain preliminary insight into which nucleotides **6** bound, changes in the imino proton spectra, whether line broadening or chemical shift perturbation, upon addition of small molecule was assessed. Addition of **6** to r(CUG) duplex model led to broadening and shifting of resonances, notably around the 5’C<u>U</u>G/3’G<u>U</u>C internal loop. For example, at a 1:1 compound:RNA ratio, the U7H3 and G8H1 resonances broadened and G8H1 shifted slightly upfield. Throughout the titration, these resonances, along with G5H1, broadened more than resonances farther away from the r(CUG) motif. Thus, **6** binds to the r(CUG) motif (**Figure S4**).

### Affinity (*K*_d_) of 6 for r(CUG)_4_, quantified by ligand-observed NMR titration experiments

A fixed concentration of **6** (50 µM) was titrated with increasing concentrations of a hairpin RNA containing two tandem U/U internal loops, dubbed r(CUG)_4_, and ligand resonances were monitored by ^1^H NMR. The chemical shift perturbation of the *N*-methyl proton resonance (**Figure S5A**), which exhibited the largest and most reproducible response upon RNA binding, was used as the reporter signal for quantitative analysis. The magnitude of the chemical shift perturbation (ΔCSP) was plotted as a function of RNA concentration and fitted to a one-site binding model, yielding a *K*_d_ of 120 ± 22 µM. To assess sequence specificity, the same experiment was repeated using a control RNA in which the tandem U/U internal loops were replaced with Watson–Crick A–U base pairs (**Figure S5B**). Under identical titration conditions, only minimal chemical shift perturbations were observed, demonstrating that **6** preferentially recognizes the U/U internal loops (**Figure S5B**).

### Structure of the duplex model r(CUG)–6 complex

We next sought to determine the 3D structure of **6** bound to the duplex model of a r(CUG) by NMR spectroscopy. NMR spectra indicated that the RNA retained an overall A-form duplex architecture, with sequential NOESY connectivities observed throughout the duplex (**Figure S6**). Cross-peaks between G8H1 and C9H1′ as well as the C6 amino protons confirmed that the GC base pairs flanking the UU mismatch remained hydrogen bonded (**Figure S6**). In contrast, the U7H3 resonance broadened substantially upon ligand binding, and NOEs between U7H3 and C6H1′ and G8H1′, which are present in the *apo* RNA disappeared, indicating that the UU mismatch becomes conformationally dynamic upon complex formation (**Figure S6**).

Intermolecular NOEs defined the orientation of the ligand within the binding site. The quinazoline ring exhibited NOEs to the H1′ and H2′ protons of C6, while the dimethylamino substituent showed contacts to the H1′ and H2′ protons of C6 and U7 as well as C6H6. On the opposite side of the molecule, the methoxybenzene ring displayed NOEs to the H1′ and H2′ protons of C19 and U20, and its methyl group exhibited contacts with U20H1′, U20H5, and U20H6 (**Figure S6**). Together, these intermolecular restraints established that **6** binds within the major groove at the 5’C<u>U</u>G/3’G<u>U</u>C internal loop with interactions occurring with both strands.

A total of 18 intermolecular NOE-derived distance restraints were incorporated into restrained simulated annealing calculations to generate the structure of the r(CUG)–**6** complex (**Table S3**). The final structural ensemble consisted of the 20 lowest energy structures with the fewest restraint violations. All structures retained the overall A-form duplex architecture, consistent with experimental NMR data, with an ensemble heavy-atom RMSD of 1.14 ± 0.26 Å (**Table S4**). Across the ensemble, **6** consistently occupied the major groove, where it was positioned between the GC base pairs flanking the UU mismatch (**Figure 1D**). Ligand binding displaced both mismatched uridines toward the minor groove, with one uridine forming stabilizing π-stacking interactions with the methoxybenzene ring (**Figure 1D**).

Although the global binding mode was highly conserved throughout the ensemble, local interactions involving the flexible UU mismatch varied between individual structures. Eight of the 20 structures contained two hydrogen bonds between the mismatched uridines; two structures contained a single hydrogen bond; and the remaining ten structures lacked direct uridine–uridine hydrogen bonding, reflecting the intrinsic conformational heterogeneity of the mismatch observed in *apo* structures.^56^ In contrast, one interaction was highly conserved: 19 of the 20 structures contained a hydrogen bond between the H18 proton of **6** and the O2′ hydroxyl of a mismatched uridine, consistent with observed NOEs (**Figure S6**). This conserved contact, together with persistent van der Waals interactions between the dimethylamino substituent and G8 and between the methoxy group and C19 of the flanking GC pair, suggested that these regions of the ligand make important contributions to RNA recognition (**Figure 1D**). The experimentally determined structure therefore not only validated the binding mode of **6** but also identified conserved interaction hotspots that served as a blueprint for subsequent structure-guided optimization. These structural insights informed analog prioritization, high-throughput synthesis, and medicinal chemistry efforts directed toward improving affinity, selectivity, and physicochemical properties while preserving the key RNA recognition elements.

### Optimization of 6: elaboration of the core structure and structure-activity relationships

Using the structure of **6** bound to the r(CUG) repeat duplex model and the SAR gleaned from the primary screening data, an additional 11 small molecules were designed, including hybrids with both the indazole and the piperazine components from the structurally unrelated screening hit (**Figure 2A**). The small molecules were synthesized and studied for inhibiting r(CUG)_12_-MBNL1 complex formation using the TR-FRET assay, with IC_50_s ranging from ∼20 µM (a guanidine-containing compound) to ∼240 µM (a benzyl piperazine substituted quinazoline) (**Figures 2B** and **S7**). As we suspected that the guanidine in the two most potent small molecules might have non-specific interactions due to its positive charge, **24**, the third most potent (IC_50_ = ∼40 µM, a 2.5-fold improvement over **6**), was selected for further investigation.

**Figure 2.**
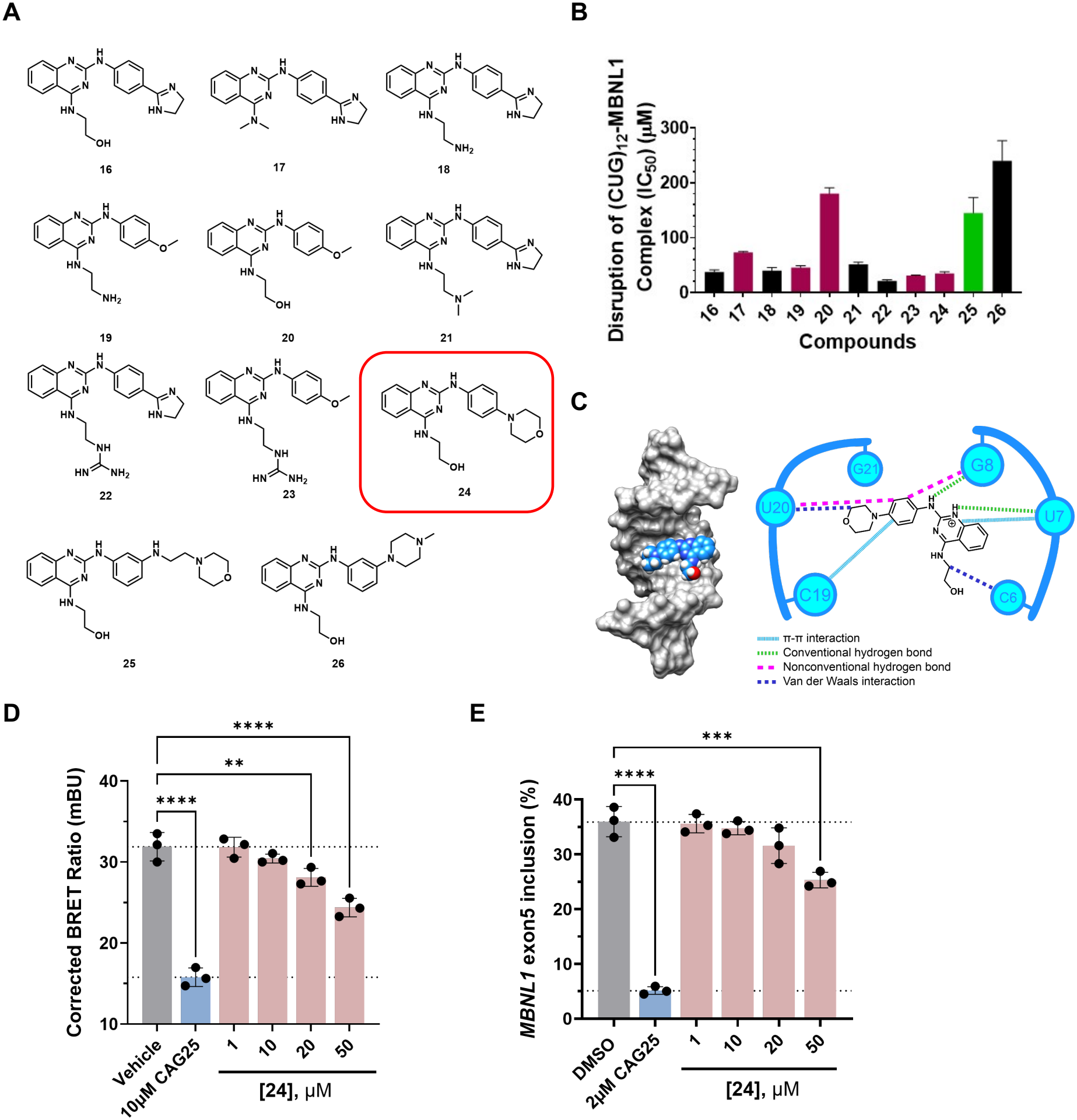
Structure-guided optimization identifies 24 as a potent and selective modulator of r(CUG)^exp^, rescuing MBNL-dependent splicing defects. (A) Chemical structures of the second-generation quinazoline analogues synthesized based on the experimentally determined RNA-bound structure of the first-generation hit, **6**. (B) Structure-guided optimization of the quinazoline scaffold generated a focused series of analogues (**16–27**) that were evaluated for disruption of the r(CUG)_12_–MBNL1 complex using an in vitro TR-FRET displacement assay (n = 3 independent replicates). Compound **24** emerged as the most potent analog and was selected for further structural and biological characterization. (C) Structural characterization of the r(CUG) duplex–**24** complex by solution NMR spectrometry. Left, surface representation of the NMR-derived structure illustrating binding of **24** within the major groove at the U/U internal loop. Right, two-dimensional interaction map highlighting the network of conventional hydrogen bonds, non-conventional hydrogen bonds, π–π stacking, and van der Waals interactions that stabilize the complex. (D) Activity of **24** in the cellular NanoBRET assay that reports on the r(CUG)^exp^-MBNL1 complex in live cells (n = 3 biological replicates). Corrected BRET ratios for vehicle-treated and 10 µM CAG25 Vivo-Morpholino-treated (ASO)-treated cells are included for comparison. (E) Effect of **24** on the MBNL1 exon 5 alternative splicing defect in DM1 patient-derived myoblasts (n = 3 biological replicates). Cells were treated with increasing concentrations of **24** during differentiation, and exon 5 inclusion levels were measured by end-point RT-PCR. Results of 2.5 µM of CAG25 Vivo-Morpholino ASO are included for comparison. For each panel, data are reported as mean ± standard deviation. Statistical significance was determined using one-way ANOVA with multiple-comparison correction (*P < 0.05, **P < 0.01, ***P < 0.001, ****P < 0.0001).

### Compound 24 binds r(CUG) duplex model

To demonstrate that **24** engages the r(CUG) repeats, NMR experiments were performed as described above. As observed for **6**, addition of **24** to a duplex model of a r(CUG) gave negative NOEs relative to water in WaterLOGSY spectra, indicative of binding rather than aggregation (**Figure S8**). Likewise, changes in the 1D imino region spectrum of the r(CUG) model duplex were observed upon addition of **24 (Figure S9)**. Within the 5’C<u>U</u>G/3’G<u>U</u>C internal loop, at a 1:1 molar ratio, U7H3 broadened while G8H1 shifted upfield but remained sharp, while few additional changes are observed at a 2:1 ratio. Both U7H3 and G8H1 resonances were noticeably broadened at higher compound:RNA ratios (**Figure S9**). In summary, **24** binds to and induces changes in the structure of the 5’C<u>U</u>G/3’G<u>U</u>C internal loop motif.

To further evaluate the binding specificity of **24**, its interactions with the r(CUG)_4_ hairpin and a fully base-paired control RNA were compared using 1D ^1^H imino proton NMR titrations. Progressive additions of **24** to r(CUG)_4_ induced concentration-dependent perturbations localized to resonances arising from the U/U internal loops and their neighboring closing base pairs (**Figure S10**). Specifically, the U5/U19 and U8/U22 loop imino resonances exhibited pronounced chemical shift perturbations, accompanied by changes in the adjacent G6/G20 and G9/G23 closing base pairs, while more distal resonances such as U11, U25, and G12 remained largely unaffected. In contrast, titration of the base-paired control RNA produced minimal spectral changes, with no significant perturbation of the corresponding A–U base pairs or neighboring guanosine imino resonances even at the highest ligand concentration (1:2 RNA:ligand ratio; **Figure S11**). The localized nature of the spectral changes in r(CUG)_2_, together with the absence of comparable perturbations in the fully base-paired control, demonstrates that **24** selectively recognizes the U/U internal loop rather than binding non-specifically to RNA base pairs.

### Structure of the duplex model r(CUG)-24 complex

As observed for **6**, binding of **24** to a duplex model of a r(CUG) repeat did not disrupt the overall A-form conformation of the RNA, as indicated by a sequential H6/H8-H1′ walk in a 400 ms NOESY spectrum (**Figure S12**). A 2D exchangeable NOESY spectrum contained NOEs between UH3 and AH2 and between GH1 and C-amino protons for all expected canonical base pairs. In the same spectrum, NOEs between U7H3 and C6H1′, G8H1′, and G8H1, nucleotides in the 5’C<u>U</u>G/3’G<u>U</u>C internal loop, were not observed. Intermolecular NOEs were observed from the H1, H2, and H4 aromatic protons of the quinazoline to C6H2′ and U7H2′ and from the aniline to U7H6. As aforementioned, we determined that NOEs between the phenylmorpholine and RNA were most likely to the opposite strand due to its size and the location of the protons in **24**. Therefore, NOEs were observed from the phenyl to C19H2′ and U20H2′ and from the morpholine to H1′ and H2′ of C19, U20, and G21 (**Figure S12**). Collectively, these data suggest that **24** binds to r(CUG) internal loop motif and disrupts the UU base pair similar to **6**.

A total of 21 intermolecular NOEs were used as distance restraints to model the complex (**Tables S4 and S5**). The RMSD of all heavy atoms for the ensemble of 20 structures with the fewest distance restraints of r(CUG)-**24** is 1.82 ± 0.48 Å. (**Table S5**). Compared to the **6**-bound r(CUG), the loop uracils are displaced less from the helix by **24 (Figure 2C)**. Like **6**, **24** lies in the major groove of the RNA. Not surprisingly based on these observations, **6** and **24** adopt distinct interaction networks within the same RNA pocket (**Figures 1D and 2C**). Compound **6** is positioned toward the G8/U7 side of the pocket, where it forms a prominent stacking interaction with G8 together with additional contacts involving U7, while its opposite end engages C19 (**Figure 1D**). In contrast, **24** due to its size adopts a more extended orientation across the pocket: one end is anchored by stacking with the loop nucleotide U20, while the opposite end interacts with G8 and U7 (**Figure 2C**). Thus, **6** is characterized by a G8-centered binding mode (**Figure 1D**), whereas **24** appears to shift the aromatic stacking interaction toward the loop uracil U20 and spans the pocket through a distinct set of contacts (**Figure 2C**). In the ensemble of structures for **24**, the protonated quinazoline nitrogen forms up to two hydrogen bonds with the internal loop and its closing base pairs, and the 2-amino nitrogen forms up to two hydrogen bonds with r(CUG). The aniline forms van der Waals interactions with a loop uracil in most of the structures, and the morpholine interacts with one of the uracils and its 3′-adjacent guanine via van der Waals and electrostatic interactions (**Figure 2C**).

Subsequently, binding affinity was quantified by monitoring RNA-induced chemical shift perturbations of the ligand during NMR titration with r(CUG)_4_ RNA. Fitting the binding isotherm to a one-site binding model yielded a dissociation constant of 40 ± 5 µM (**Figure S13A**), representing an ∼3-fold improvement over **6** (*K*_d_ = 120 ± 22 µM). The binding titration with the self-complementary control sequence revealed only small linear chemical shift perturbations that did not approach saturation over the concentration range examined, precluding reliable determination of a dissociation constant (**Figure S13B**). These results demonstrate that the improved affinity of **24** is accompanied by preserved selectivity for the U/U internal loop, establishing **24** as an improved scaffold for subsequent structure-guided optimization.

### Small molecule 24 alleviates DM1-associated cellular pathologies

As **24** bound r(CUG) repeats with low µM affinity and displaced MBNL1 with an IC_50_ around 40 µM, its ability to inhibit the r(CUG)^exp^-MBNL1 interaction in cells was evaluated. Here, a Nano-bioluminescence resonance energy transfer (NanoBRET) assay was conducted in HeLa cells^52^ that stably express r(CUG)_480_ (mutant) and r(CUG)_0_ (wild type) alleles (“HeLa480”)^50^ was employed. In brief, HeLa480 cells were transfected with two plasmids encoding different fusion proteins, MBNL1-HaloTag and MBNL1-NanoLuciferase (NanoLuc). Upon binding to adjacent sites within r(CUG)^exp^ in the presence of the Halo ligand, BRET occurs between the two fusions, which is measured upon addition of a NanoLuc substrate. That is, the assay reports on the formation of the r(CUG)^exp^-MBNL1 complex in cells. Indeed, **24** reduced BRET between MBNL1-HaloTag and MBNL1-NanoLuc dose dependently with a maximal reduction of 58± 8% at the 50 µM dose without affecting cell viability (>80%), indicating that the small molecule not only inhibits the complex in vitro but also in a cellular model of DM1 (**Figures 2D and S14**).

The activity of **24** was next assessed in DM1 patient-derived and healthy myoblasts for the rescue of MBNL1-dependent pre-mRNA alternative splicing defects. For these studies, fibroblasts derived from DM1 patients were forced into myogenic differentiation through doxycycline-induced expression of myoblast determination protein 1 (MYOD1). Fibroblasts were differentiated and treated with **24** simultaneously at concentrations of 1 – 50 µM, the same as in NanoBRET assay. Rescue of the *MBNL*1 exon 5 splicing defect was only observed with 50 µM of **24**, where inclusion of exon 5 was reduced from 37 ± 3% in vehicle-treated cells to 25 ± 1% (**Figures 2E and S15**). The rate of inclusion of exon 5 in MyoD-conditional fibroblasts from a healthy patient differentiated into myoblasts was 5 ± 0.6%; thus **24** rescues the exon 5 splicing defect by ∼37% (as calculated by the reduction in inclusion rate in treated vs. untreated DM1 myoblasts divided by the difference in inclusion rate between untreated DM1 and WT myoblasts = (37-25)/(37-5) × 100%). Notably, **24** did not affect *MBNL1* exon 5 alternative splicing in the WT myoblasts or Nova-regulated *MAP4K4* exon 22a alternative splicing in DM1 myoblasts (**Figures S15C and S16**). Additional RT-qPCR measurements confirmed that the observed activity did not arise from off-target effects, as no changes were observed in *DMPK* or *MyoD1* transcript levels (**Figure S17**).

### Structure-guided optimization of 24

The NMR structure of the r(CUG) model duplex–**24** complex provided structural guidance for the next round of ligand optimization. Compound **24** provides a well-defined starting point for structure-guided optimization, with its bound conformation identifying both a conserved recognition anchor and vectors for improving pocket engagement. The aromatic core establishes the principal anchoring interaction through π-stacking with U20, while contacts with G8 and U7 further stabilize the ligand across the major groove (**Figure 2C**). These interactions define the key pharmacophore and should therefore be preserved during analog design. In contrast, the distal portion of **24** makes comparatively limited contacts with the RNA, leaving accessible space toward the C19 of the pocket (**Figure 2C**). This region provides a clear growth vector for medicinal chemistry optimization. Substitution at the solvent- and pocket-facing positions of the distal ring could be used to extend the ligand toward C19 on the opposite strand, thus introducing additional hydrogen-bonding, electrostatic, or van der Waals interactions. Such modifications would be expected to increase ligand–RNA contact density and shape complementarity while maintaining the experimentally defined U20-anchored binding geometry. Thus, the optimization strategy was to retain the U20/G8/U7 recognition motif while systematically elaborating the under-engaged distal region of **24** to capture additional interactions within the UU-loop pocket. Guided by these structural insights, we designed **27**, which preserves the quinazoline core responsible for anchoring the ligand while replacing the distal substituent with an *N*-acetyl piperazine-containing extension capable of reaching additional nucleotides surrounding the internal loop.

Importantly, **27** retained selective recognition of the U/U internal loop, as indicated by RNA-observed NMR experiments (**Figure S18**). At a 0.5:1 compound:RNA ratio, resonances corresponding to U7H3 and G8H1 began to broaden, whereas the adjacent closing base pair G5H1 exhibited only modest chemical shift changes. Increasing the ligand concentration resulted in progressive broadening of the loop resonances, with complete disappearance of the U7H3 signal at a 2:1 ligand:RNA ratio, while nucleotides located further from the binding site remained largely unaffected (**Figure S18**). To further evaluate the binding mode of **27**, a longer r(CUG)_4_ construct was examined by imino proton titration. Consistent with the results obtained for the single internal loop construct, **27** induced concentration dependent perturbations of resonances corresponding to the tandem U/U internal loops (**Figure S19**). In particular, the U5/U19 and U8/U22 imino resonances broadened markedly and were nearly completely abolished at 2:1 compound RNA ratio, whereas the neighboring loop closing GC base pairs (G6/G20) exhibited comparatively smaller chemical shift changes and line broadening. These localized perturbations indicate that **27** primarily engages the tandem U/U internal loops while producing only limited structural effects on the surrounding helical regions (**Figure S19**).

Notably, **27** produced greater perturbation of the U/U loop resonances than **24**. At a 2:1 compound:RNA molar ratio, the U/U loop resonances were completely abolished upon addition of **27**, whereas ∼15% of the corresponding peak intensity remained with **24** (**Figures S10 and S19**). The enhanced line broadening of the same localized resonances, together with preservation of the overall perturbation pattern, indicates that the structural modifications introduced in **27** retained the binding site and selectivity established by **24** while strengthening engagement with the r(CUG) internal loop.

To assess sequence and structural specificity, the same titration was performed using the corresponding fully base-paired control. In contrast to the tandem U/U construct, the base-paired RNA exhibited only minor spectral changes upon addition of **27**, with no substantial broadening of the imino resonances even at the highest ligand concentration examined (**Figure S20**). Together, these experiments demonstrate that **27** selectively recognizes the structural motif created by the tandem U/U internal loops. The binding specificity of **27** was further evaluated using competition between r(CUG)_4_ and its fully base-paired RNA. In these NMR studies, r(CUG)_4_ was first incubated with a saturating amount of **27** and subsequently challenged with a 10-fold excess of the base-paired RNA. Addition of the base paired RNA only recovered ∼30% of the broadened U/U imino resonances’ original intensity, indicating that although the AU can sequester a small fraction of ligand, **27** retains a clear specificity for the U/U internal loop (**Figure S21**).

Because highly aromatic RNA-binding molecules may produce apparent binding through aggregation, we evaluated whether the observed interaction between **27** and the r(CUG)_4_ repeat was sensitive to nonionic detergent. Imino proton titrations were therefore repeated in the presence of increasing concentrations of Tween-20 (0.001–0.05% (v/v)). Remarkably, the addition of detergent had essentially no effect on the observed spectral perturbations. Across all Tween-20 concentrations, the same subset of imino resonances corresponding to G10, G24, G9, G23, G12, U8/U22, and U5/U19 exhibited comparable line broadening and chemical shift perturbations upon addition of **27**, while terminal base pair resonances remained largely unchanged (**Figures S22-S25**). Furthermore, increasing the concentration of **27** from 50 to 100 µM produced progressively larger perturbations regardless of detergent concentration (**Figures S22-S25**). The preservation of both the magnitude and pattern of NMR perturbations in the presence of detergent demonstrates that the interaction does not arise from aggregation or other detergent-sensitive, non-specific mechanisms but instead reflects direct molecular recognition of the RNA target.

Having established that **27** binds selectively to 5’C<u>U</u>G/3’G<u>U</u>C internal loop, we next determined its 3D structure by NMR spectroscopy. The 2D NOESY spectra demonstrated that the model duplex RNA with one U/U internal loop retained an overall A-form duplex architecture, as evidenced by a continuous sequential H6/H8–H1′ NOESY walk throughout the duplex (**Figure S26**). The quinazoline core was anchored at the 5’C<u>U</u>G/3’G<u>U</u>C binding pocket through a network of intermolecular NOEs. Specifically, cross-peaks were observed between the core H1– H4 protons and the C6, U7, and G8-H1’ protons, as well as an NOE between H3 and H4 to the C6-

H6. Because **27**’s quinazoline ring is positioned near C6, U7, and G8, its size restricts piperazine proton NOEs strictly to the opposite strand’s (C19, U20, and G21). Therefore, the piperazine protons are exhibiting NOEs to the C19-H6, and the U20 and G21 H1’ protons. Compounds **6** and **24** exhibit NOEs between the quinazoline protons and the C6 and U7 H2’ protons, which indicates a slightly different binding position for **27**. Exchangeable NOESY spectra further showed that canonical GC and AU base pairs remained intact, whereas NOEs associated with the U/U mismatch were absent, indicating that **27** selectively perturbs the internal loop while preserving the flanking helical structure (**Figure S26**).

To measure the affinity of **27** for r(CUG)_4_, ligand-observed ^1^H NMR titrations were performed by monitoring the chemical shift perturbation of the indicated proton (H9) on **27** upon addition of increasing concentrations of RNA. Fitting the resulting binding isotherm to a one-site binding model afforded a *K*_d_ of 13 ± 4 µM (**Figure S27A**), representing, or ∼3-fold and ∼9-fold higher affinity than **24** (*K*_d_ = 40 ± 5 µM) and **6** *(K*_d_ = 120 ± 22 µM), respectively. To evaluate binding specificity, an identical titration was performed using the corresponding fully paired RNA. Under identical conditions, only weak, non-saturating chemical shift perturbations were observed throughout the titration, preventing reliable determination of a dissociation constant (**Figure S27B**). Together, these data demonstrate that the enhanced affinity of **27** is accompanied by preserved specificity for the U/U internal loop.

Twenty-one intermolecular RNA–compound NOE-derived distance restraints were incorporated into restrained simulated annealing calculations to determine the structure of the r(CUG)–**27** complex (**Table S4C**). A significant number of structures converged on a common binding mode despite the broad distance restraints. Structures containing the fewest restraint violations retained an A-form architecture, and the quinazoline disrupted the UU mismatch. In these structures, the quinazoline ring stacks between the G8 and U7 with the U7 displaced into the major groove and U20 towards the minor groove. This is different than **6** and **24,** where both U7 and U20 were displaced towards the minor groove; however, we cannot be certain if this difference actually occurs based on the expanded distance restraint bounds and the differences in the NOEs observed for three small molecules between the quinazoline ring protons and G8, U7, and C6. The ethanolamine tail on the quinazoline protrudes into the minor groove and was not well defined due to the lack of NOEs. Interestingly, the amine and alcohol were in close proximity to the U7 O4’ and the G8 sugar and thus with potential to form hydrogen bonds.

There was one structure in the ensemble that placed the ethanolamine in the major groove. It retained the U7 in the major groove and the U20 in the minor groove with the quinazoline ring stacking between the C6 and the U7 base. However, the proximity of the ethanolamine protons to the U7-H5/H6 and C6 H5/H6 in this structure would result in NOEs to the H5 and H6 protons of C6 and U7, which were not observed. In contrast, the ethanolamine of **24** was located in the major groove. With the lack of NOEs between the protons on the ethanolamine and RNA, we are uncertain if this is due to the structural differences between **24** and **27.** In the r(CUG)-**27** complex, the phenylpiperazine component was oriented across and stacked in the major groove with several interactions with nucleotides in the binding pocket. Thus, the optimized *N*-acetyl piperazine-containing substituent extended the ligand interaction network beyond that of the quinazoline core.

Comparison of the experimentally determined structures of **24** and **27** illustrates the success of the structure-guided optimization strategy. Both ligands occupy the same major-groove binding pocket and preserve the quinazoline anchor that defines RNA recognition (**Figures 2C and 3A**). However, whereas **24** relies primarily on a combination of π-stacking and relatively localized van der Waals interactions, **27** establishes a substantially richer network of hydrogen bonding, electrostatic, and van der Waals contacts that simultaneously engage nucleotides on both sides of the internal loop (**Figure 3A**), in accord with **27**’s enhanced binding affinity as compared to **6** and **24** (**Figures S5 and S13**). Thus, rather than introducing an entirely new binding mode, optimization strengthened and expanded the interaction network while preserving the experimentally validated binding geometry. These results demonstrate that experimentally determined RNA structures can provide valuable input to guide iterative medicinal chemistry and provide a rational basis for the enhanced affinity and biological activity observed for **27** vide infra.

**Figure 3.**
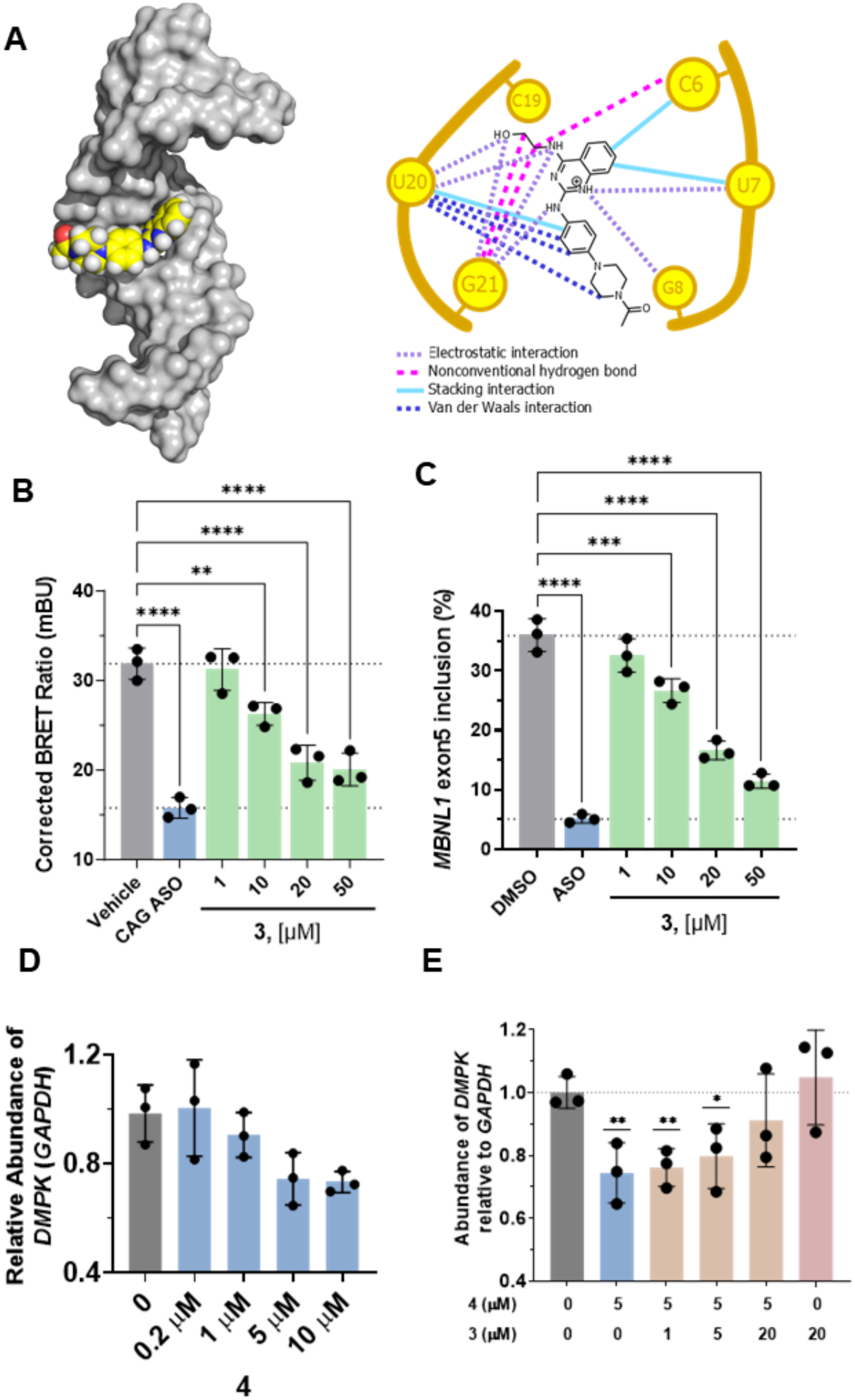
Structure-guided optimization of 24 affords an analog with improved RNA recognition and that rescues DM1-associated cellular defects. (A) Experimentally determined NMR structure of **27** bound to the r(CUG) model duplex. Left, solvent-accessible surface representation illustrating insertion of the quinazoline scaffold into the major groove of the U/U internal loop. Right, two-dimensional interaction map derived from the structural ensemble showing the network of conventional hydrogen bonds, non-conventional hydrogen bonds, electrostatic interactions, and π-stacking interactions formed between **27** and the RNA. (B) Live-cell NanoBRET assay monitoring disruption of the r(CUG)^exp^–MBNL1 complex treated with the indicated concentrations of **27** or 10 µM of CAG25 Vivo Morpholino positive control. (C) Rescue of *MBNL1* exon 5 alternative splicing in DM1 patient-derived myoblasts following treatment with **27**. Exon inclusion was quantified by RT-PCR after differentiation in the presence of the indicated compound concentrations. (D) Relative abundance of *DMPK* mRNA following treatment with the RNA degrader **28,** with its chemical structure provided in **Fig. S17**. Quantitative (q)RT-PCR demonstrates a concentration-dependent reduction of *DMPK* transcript levels, consistent with selective degradation of the expanded repeat-containing transcript. (E) Competition experiment demonstrating that **27** protects the r(CUG)^exp^-containing transcript from degradation by **28**. Cells were treated with a constant concentration of **28** (5 µM) and increasing concentrations of **27**. For panels B – E, data are reported as mean ± SD from n = 3 biological replicates. Statistical significance was determined using one-way ANOVA with multiple-comparison correction (*P < 0.05, **P < 0.01, ***P < 0.001, ****P < 0.0001).

### Small molecule 27 alleviates DM1-associated cellular pathologies

As completed for **24**, the ability of **27** to inhibit formation of the r(CUG)^exp^–MBNL1 complex was assessed by in vitro and in live-cells. Consistent with its enhanced in vitro affinity, **27** was more potent in both assays with an in vitro IC_50_ of 38 ± 6 µM (**Figure S28**) and a cellular IC_50_ (NanoBRET assay) of 25 ± 4 µM (**Figure 3B**). These data indicate that **27**, like **24**, can disrupt the r(CUG)^exp^–MBNL1 interaction in a cellular context, supporting its on-target mechanism of action.

Given these positive results, **27** was evaluated for rescuing DM1-associated alternative pre-mRNA splicing defects in patient-derived myoblasts. Cells were treated with compounds during differentiation, and *MBNL1* exon 5 inclusion was measured as a readout of splicing rescue. The effect of **27** on the viability of the myoblasts was first assessed to define the dosing window, where the small molecule was tolerated up to concentrations of 50 µM (**Figure S29A**). Compound **27** dose-dependently restored *MBNL1* exon 5 inclusion in DM1 myoblasts, with significant rescue observed at 10 µM (26 ± 2% inclusion vs. 37 ± 2% in untreated DM1 myoblast; 29% rescue; p < 0.0004) and progressive improvement at higher concentrations (20–50 µM) (**Figures 3C and S15**). Another MBNL-regulated splicing event, *MBNL2* exon 5, was also rescued dose dependently following treatment with **27** (**Figure S29B**). Notably, **27** did not alter splicing of *MBNL1* exon 5 nor *MBNL2* exon 5 in wild-type myoblasts, demonstrating the effects are specific to the DM1-associated defect (**Figures S15C and 29B**). Consistent with this observation, **27** did not alter splicing of *MAP4K4*, Nova–regulated splicing event, ^57, 58^ at a dose of 50 µM, the highest active concentration in DM1 myoblasts (**Figure S16**), confirming that the rescue is specific to MBNL1-dependent mis-splicing events and not a general effect on alternative splicing. To evaluate potential off-target mechanisms, additional RT-qPCR analyses were performed. Compound **27** did not alter transcript levels of *DMPK* or *MyoD*, indicating that its bioactivity does not arise by affecting transcription or differentiation, respectively (**Figure S17)**. **Target validation: a 27-bleomycin A5 conjugate.** That **27** did not affect *MyoD* and

*DMPK* transcript levels in DM1 or WT myoblasts, nor did it affect splicing in WT myoblasts, suggesting direct target engagement of r(CUG)^exp^. To verify direct target engagement, a **27**-bleomycin A5 conjugate was synthesized. Here, an analog of **27** bearing a carboxylic acid appended from the piperazine ring was conjugated with bleomycin A5’s amine handle, affording **28** (**Figure S30A**). Bleomycin is a natural product that reacts with both DNA and RNA.^59^ The amine handle of bleomycin A5 drives its affinity for DNA;^60^ we have shown that conjugation of this primary amine to an RNA-binding small molecule ablates DNA binding, as evidenced by the lack of DNA double stranded breaks.^61^

Treatment of DM1 myoblasts (48 h) with the bleomycin A5 conjugate **28** resulted in a dose-dependent reduction in total *DMPK* transcript abundance without measurable cytotoxicity at 10 µM (viability > 80%; **Figure S17**). Maximal reduction was observed at 5 µM (26 ± 8%; p < 0.005) and 10 µM (27 ± 3.%; p < 0.005), suggesting efficient engagement of the expanded repeat (**Figure 3D**). Assuming that **28** selectively cleaves the mutant allele and estimating the mutant *DMPK* represents ∼53–71% of total *DMPK* transcripts,^62^ the observed reduction (26-27%) corresponds to ∼38–51% cleavage of the mutant allele. Notably, additional RT-qPCR analysis showed that *MyoD* transcript levels were unaffected when DM1 myoblasts were treated with 10 µM of **28**, confirming the reduction in *DMPK* transcript was not attributable to de-differentiation (**Figure S17B**).

Although not expected, to assess if **28** induced DNA double strand breaks and the potential of off-target effects, double strand breaks were quantified via the formation of γ-H2A.X Variant Histone (γ-H2AX) foci, a marker of DNA damage,^63^ following 48 h treatment of DM1 myoblasts. In this FRET-based assay, bleomycin A5 itself caused a significant increase in γ-H2AX signal at doses of 5 and 20 µM (**Figure S30**), consistent with previous studies.^64^ In contrast, **28** only induced detectable DNA damage at 20 µM, ∼4-fold higher than its bioactive concentration in DM1 myoblasts (**Figure S30B**). Moreover, γ-H2AX immunostaining was further employed to quantify γ-H2AX foci formation. Treatment with 5 µM of bleomycin A5 (p < 0.0001) produced a significant increase the number of γ-H2AX foci per nucleus, whereas 5 µM of **28** (p = 0.6) showed no measurable effect, providing orthogonal validation of its lack of DNA-associated activity (**Figure S30C**).

If reduction of *DMPK* transcript level reflects on-target cleavage of r(CUG)^exp^ by **28**, then co-treatment with **27**, should restore *DMPK* mRNA abundance by blocking access of **28** to the repeat expansion. Consistent with this mechanism, increasing concentrations of **27** dose dependently restored *DMPK* levels in the presence of 5 µM of **28**, with a maximal restoration of 91% achieved at the 20 µM dose (p > 0.05; **Figure 3E**). This dose-dependent protection confirms that **27** and **28** occupy the same binding site of the r(CUG)^exp^ transcript.

Since the quinazoline core of **27** also bears resemblance to kinase inhibitors, we studied whether the small molecule inhibited a panel of tyrosine kinases in vitro. As shown in **Figure S31**, of the 24 kinases studied, only SYK (spleen tyrosine kinase) was significantly inhibited (by ∼50%) by **27** at a dose of 20 µM while no kinase inhibition was observed at the 5 µM dose. Likewise, 5 µM of **28** showed no detectable inhibition of kinase activity. At present, there is no evidence linking SYK inhibition to the phenotypic rescue observed for **27** in DM1 myoblasts.^65^ Nonetheless, to minimize potential off-target effects and improve target affinity, high-throughput synthesis was used to further optimize this chemotype.

### Structure-guided high-throughput synthesis to improve the binding affinity of 27

The experimentally determined NMR structure of the model duplex r(CUG)–**27** complex provided a blueprint for a second round of structure-guided optimization aimed at further improving RNA binding affinity and bioactivity while preserving the validated binding mode. Inspection of the structural ensemble revealed that the quinazoline core and appended aromatic substituent formed the primary recognition elements responsible for engaging the U/U internal loop. While the location of the ethanolamine moiety in either the minor or major groove cannot be unequivocally determined with the available NMR data, the group is most likely oriented away from the groove towards the solvent. This solvent-exposed position therefore represented an attractive vector for chemical diversification, allowing additional functionality to be introduced without disrupting the established RNA-binding pharmacophore. To maximize structural diversity, additional aromatic and heteroaromatic motifs were incorporated to expand the π-conjugated surface available for interactions with structured RNA. Substituents were selected to sample a broad range of steric and electronic environments, including bicyclic and heteroaromatic systems, with the goal of strengthening π-stacking, electrostatic, and van der Waals interactions. To facilitate rapid analog generation, two complementary synthetic handles were incorporated at the solvent-exposed ethanolamine position: a primary amine and a carboxylic acid. The placement of both functional groups was guided directly by the NMR structure of the model duplex r(CUG)–**27** complex together with the emerging SAR from the first optimization campaign. Because the ethanolamine substituent projects into the solvent, modification at this position was expected to accommodate additional substituents with minimal perturbation of the conserved binding mode while enabling formation of new interactions with the RNA. In brief, 33 analogs were prepared by coupling two amino acids and 31 aldehydes to the amine-bearing intermediate (**Figure S32**). Complementarily, 67 structurally diverse amines, encompassing both chiral and achiral scaffolds, were coupled to the corresponding carboxylic acid intermediate and to its proline-linked derivative, affording 134 molecules (**Figure S33**). Together, these libraries systematically sampled a broad range of molecular shapes, electronic properties, and hydrogen bonding capabilities, providing a structurally diverse collection of second-generation quinazoline analogues for identification of compounds with enhanced recognition of r(CUG)^exp^. These compounds were subsequently evaluated in the cellular NanoBRET assay.^52^ Of the 167 compounds tested at 20 µM, 68 reduced the interaction between r(CUG)^exp^ and MBNL1, with BRET ratio decreasing significantly from 26.6 ± 0.6 mBU in vehicle-treated cells to 17.3 ± 0.3 -24.6 ± 0.2 mBU (**Figure S34**). (The minimum mBU in this assay is 16.6 ± 0.8, as determined from a CAG25 antisense oligonucleotide.^52^) Of these 68 small molecules, 12 analogs were as or more potent than **27**, the parent quinazoline (20.3 ± 0.7 mBU at 20 µM). The IC_50_s for these 12 analogs were measured, ranging from 3 – 24 µM, where the IC_50_ of **27** was 25 ± 4 µM (**Figure 4A**). Moreover, all 12 analogs inhibited of r(CUG)_12_–MBNL1 complex formation in vitro (TR-FRET assay), with IC_50_s ranging from 0.6 – 33 µM, each more potent than **27** (IC_50_ = 38 ± 6 µM) (**Figure 4A**). The concordance between cellular and in vitro potencies across these 12 compounds supports that their cellular activity arises from direct disruption of the r(CUG)^exp^– MBNL1 complex.

**Figure 4.**
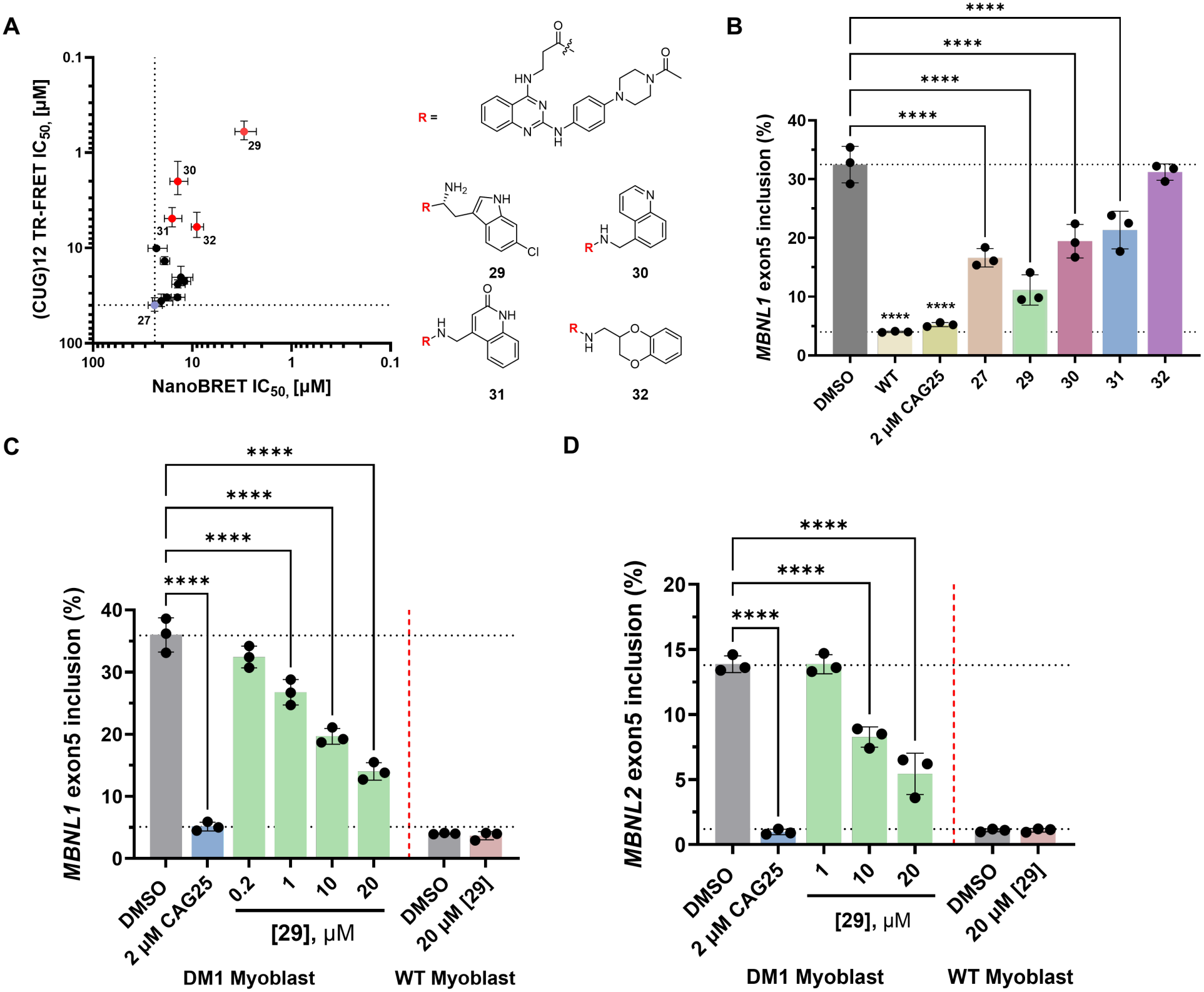
Structure-guided high-throughput synthesis identifies a chlorotryptophan analogue with substantially improved inhibition of the r(CUG)^exp^–MBNL1 complex. (A) Comparison of the IC_50_s of second-generation analogs in the live-cell NanoBRET and in vitro TR-FRET assays that measure disruption of the r(CUG)^exp^–MBNL1 complex (n = 3 independent measurements). Chemical structures of the four most active compounds are shown. (B) Rescue of the DM1-associated *MBNL1* exon 5 splicing defects in patient-derived myoblasts by the most active analogs identified during the second optimization campaign. Compounds were evaluated at 20 µM and compared with vehicle (DMSO) and the CAG antisense oligonucleotide (ASO) positive control. (C) Dose-dependent rescue of *MBNL1* exon 5 alternative splicing by **29** in DM1 patient-derived myoblasts (green) and in WT myoblast (pink). A r(CUG) repeat-targeting oligonucleotide (2 µM of CAG25) was included as positive control (blue). (D) Dose-dependent rescue of *MBNL2* exon 5 alternative splicing by **29** in DM1 patient-derived myoblasts (green) and in WT myoblast (pink). CAG25 (2 µM) was included as positive control (blue). For each panel, data are reported as mean ± SD from n = 3 biological replicates. Statistical significance was determined using one-way ANOVA with multiple-comparison correction (*P < 0.05, **P < 0.01, ***P < 0.001, ****P < 0.0001).

Among the 12 analogs, four compounds with IC_₅₀_s < 10 µM (**29**, **30**, **31** and **32**) were studied for alleviating the *MBNL1* exon 5 alternative splicing defect in DM1 patient-derived myoblasts, first at a single dose of 20 µM (**Figure 4B**). Of these, **29** displayed the strongest rescue, reducing the *MBNL1* exon 5 inclusion rate from 32 ± 2% in untreated DM1 myoblasts to 10 ± 2%, where the inclusion rate in wild-type myoblasts is 4.3 ± 0.8%. For comparison, **27** reduced exon 5 inclusion rate to 17 ± 1% at the 20 µM dose (**Figure 4C**). Notably, **29** is also the most potent in both the in vitro TR-FRET (IC_₅₀_ = 0.6 ± 0.1 µM) and the cellular NanoBRET assays (IC_₅₀_ = 3 ± 0.7 µM). Thus, the activity of **29** for rescuing the *MBNL1* exon 5 splicing defect was studied in dose response, affording an IC_₅₀_ = 4 ± 1 µM (**Figures 4D and S35**) as compared to 12 ± 3 µM for **27** (**Figure 3C**). Moreover, the small molecule also rescued *MBNL2* exon 5 alternative splicing in a dose-dependent manner (**Figures 4D and S36**).

To provide evidence of direct target engagement, transcript abundances of *DMPK* (a change would indicate an effect on transcription, whether at the gene level or transcription factor) and *MyoD1* (would indicate an effect on differentiation, where splicing defects are milder in undifferentiated cells). Indeed, no changes in abundance of either transcript were observed upon **29**-treatment (**Figure S37**). No non-specific activity was observed in wild-type myoblasts (no change in *MBNL1* exon 5 alternative splicing; **Figure S35B**) nor in DM1 myoblast, as no changes in the alternative splicing of Nova-regulated *MAP4K4* exon 22a and *ANK2* exon 21 were observed (**Figure S38**). The same in vitro tyrosine kinase inhibition panel described above was also evaluated for **29** at a concentration of 20 µM. In contrast to **27**, no inhibition of kinase activity >20% was observed, and notably SYK showed no measurable inhibition (**Figure S39**).

To compare the RNA-binding properties of **27** and the optimized chlorotryptophan analog **29**, imino proton titrations were performed under identical NMR conditions in the presence of 0.05% (v/v) Tween-20. Compound **29** produced a perturbation pattern consistent with the binding site previously established for **27** (**Figures S19 and S40**), indicating that incorporation of the chlorotryptophan substituent preserved recognition of the tandem U/U internal loop motif. Notably, however, the effects of **29** were more pronounced and extended beyond the U/U resonances themselves. In addition to strong exchange broadening of the U/U internal loop signals, **29** produced substantially greater perturbations of the neighboring G imino resonances (present in the loop closing pairs; G9/G23 and G6/G20) compared with **27**, with several signals becoming strongly attenuated at a 1:1 RNA:ligand ratio (**Figure S40**). These differences indicate that the chlorotryptophan modification increases the extent of the local RNA structural and/or exchange perturbation surrounding the U/U internal loop, while maintaining the characteristic binding-site fingerprint of **27**. The persistence of these localized NMR perturbations in the presence of Tween-20 supports direct engagement of **29** with the same RNA structural motif despite its reduced solubility.

Unfortunately, the ligand-based NMR studies employed for the other quinazolines to measure affinity could not be employed for **29** as the ligand’s resonances underwent extensive exchange broadening upon RNA binding, preventing accurate tracking of chemical shift changes. To overcome this limitation, an RNA-observed ^19^F NMR titration was developed. A modified r(CUG)_4_ containing a single 5-fluorouridine substitution at U5 loop residue (50 µM) was titrated with increasing concentrations of **29**. Binding induced a progressive chemical shift perturbation of the ^19^F resonance, which reached saturation at a concentration of 220 µM. Fitting the resulting binding isotherm to a one-site specific binding model yielded a *K*_d_ of 12 ± 2 µM, demonstrating that **29** binds the r(CUG) internal loop with substantially higher affinity than the earlier quinazoline analogues but similar to **27**. The selective response of the fluorinated U/U reporter further confirms that **29** directly engages the internal loop binding site (**Figure S41**).

Despite an apparent RNA-binding affinity similar to that of **27**, compound **29** exhibited ∼60-fold greater inhibitory potency in the biochemical TR-FRET assay and 8-fold greater potency in the cellular NanoBRET assay. Previous studies showed that MBNL1 specifically recognizes and binds to guanine–cytosine (GC) steps within expanded CUG repeats via its tandem CCCH zinc-finger domains.^66^ Notably, **29** induces substantially greater perturbations of the GC base pairs adjacent to the U/U internal loops (**Figure S40**) than **27** suggesting that its binding effects extend beyond the immediate U/U recognition site. These additional perturbations may contribute to the improved potency of **29** by altering the local RNA environment involved in MBNL1 recognition and thereby promoting more effective displacement of MBNL1 compared with **27**. This provides a potential structural basis for the enhanced activity of **29**, particularly because its improved potency is unlikely to arise from improved physicochemical properties alone, as **29** exhibits lower solubility than **27**.

## DISCUSSION

Selective recognition of structured RNA remains one of the principal challenges in RNA-targeted drug discovery because RNA surfaces are conformationally dynamic, highly charged, and often lack the deep hydrophobic pockets commonly exploited in protein targets.^67^ Although numerous RNA-binding small molecules have been reported,^68–74^ relatively few have undergone iterative, structure-guided optimization using experimentally determined RNA–ligand complex structures. Consequently, medicinal chemistry campaigns frequently rely on empirical SAR studies without direct structural information describing how chemical modifications influence RNA recognition. In this study, we established an experimentally driven workflow for RNA-targeted ligand optimization by integrating high-throughput screening, NMR structural biology, medicinal chemistry, and cellular functional validation. Beginning with a focused RNA-binding library,^30^ we identified quinazoline derivatives that disrupt the pathogenic interaction between r(CUG)^exp^ and MBNL1 (**Figure 1B**). Rather than relying solely on biochemical activity to guide optimization, experimentally determined NMR structures of multiple RNA–ligand complexes were elucidated, enabling each successive design cycle to be informed by experimentally observed binding modes. These data suggest that not only can this approach be used to optimize RNA binders but that those interactions might be able to modulate RNA-protein interactions that cause other diseases.^75–78^

Quinazoline derivatives have also been reported as ligands for structured RNAs. An aminoquinazoline identified through NMR-based fragment screening was shown to bind the influenza A virus RNA promoter with an affinity of ∼50 µM.^79^ NMR-guided structural modeling placed the ligand within the RNA major groove. Quinazoline derivatives have additionally been identified as ligands for RNA G-quadruplexes.^80^ Together, these studies demonstrate that quinazoline-based compounds can directly recognize structurally distinct RNA motifs and modulate RNA-associated biological functions. The binding of **29** to the r(CUG) U/U internal loop therefore extends the RNA-targeting potential of this chemotype to expanded RNA repeats and suggests that the quinazoline scaffold can support recognition of diverse structured RNA motifs.

The first-generation NMR structure established that the quinazoline scaffold binds within the major groove of the 5’C<u>U</u>G/3’G<u>U</u>C internal loop and displaces the mismatched uridines while preserving the overall A-form duplex architecture (**Figure 1D**). This structure identified potentially conserved recognition elements as well as regions of the ligand that contributed little to RNA binding, providing a rational basis for optimization. Guided by these observations, a second-generation analogue was designed that preserved the validated binding orientation while substantially increasing interaction density through additional hydrogen bonding, electrostatic, and van der Waals interactions (**Figure 2C**). Importantly, complementary ligand-observed and RNA-observed NMR experiments demonstrated that these modifications strengthened binding without sacrificing selectivity for the U/U internal loop (**Figure 2C**), illustrating that affinity can be improved while maintaining recognition of the disease-associated RNA motif.

The NMR structure of a second-generation ligand identified a solvent-exposed growth vector that could be exploited, likely without perturbing the conserved RNA-binding pharmacophore (**Figure 2C**). Rather than redesigning the entire scaffold, diversification was focused on this structurally permissive position, enabling rapid exploration of chemical space through modular high-throughput synthesis. This strategy produced a diverse library of analogs, in which a subset exhibited substantially improved biochemical and cellular activity. The resulting optimization culminated in **29**, which exhibited sub-micromolar inhibition of the r(CUG)_12_–MBNL1 interaction in vitro (**Figure 4A**), low micromolar activity in cells (**Figure 4A**), and rescued two MBNL-dependent splicing defects in DM1 patient-derived myoblasts (**Figure 4D**). The close agreement between biochemical, structural, and cellular assays demonstrates that improvements in RNA recognition translated directly into functional correction of disease-associated phenotypes.

Various small molecules have been developed to target expanded r(CUG) repeats and disrupt their interaction with MBNL proteins. Early studies identified pentamidine as an inhibitor of the r(CUG)–MBNL1 complex, with an IC_₅₀_ of ∼60 µM, although subsequent studies indicated that its activity is assay-dependent and may involve additional mechanisms, including interactions with the corresponding CTG-repeat DNA.^81^ Other nucleic-acid-binding compounds, including neomycin B, showed weaker inhibition (IC_₅₀_ ≈ 280 µM) and limited cellular activity, emphasizing that RNA affinity alone does not necessarily translate into functional rescue.^81^ Bisamidinium ligands also inhibit the MBNL1–r(CUG)_₁₂_ interaction with apparent inhibition constants in the low-micromolar range displaying a *K*_i_ of 8 ± 2 µM, although the measured IC_₅₀_ under stringent assay conditions was 115 ± 14 µM.^82^ More extensively optimized multivalent ligands can achieve substantially higher affinity and potency. Modular *bis*-benzimidazole compounds have been reported with r(CUG) binding affinities as low as 13 nM and inhibition of the r(CUG)–MBNL1 interaction in the nanomolar range, while later optimized dimeric compounds showed activity in DM1 patient-derived cells at submicromolar concentrations.^83^ Cugamycin (bleomycin conjugated small molecule) has also been reported with specific binding to only r(CUG)^exp^ with EC_50_ = 365 nM cleaving the RNA in both cells and an animal model.^84^

Importantly, these potency comparisons must also be considered in the context of molecular complexity and drug-like properties. Many of the highest-affinity r(CUG) ligands achieved their potency through multivalency, in which two or more RNA-binding modules are connected by relatively large linkers to simultaneously recognize multiple U/U internal loops. Although this strategy can produce nanomolar RNA affinity and cellular activity, the resulting molecules are generally larger and more structurally complex than conventional monovalent drug-like small molecules. In contrast, the optimized compounds described here retain a compact, monovalent small molecule architecture while achieving low-micromolar RNA affinity and functional activity. Thus, although their absolute affinity does not exceed that of the most potent multivalent r(CUG)-targeting agents, they provide a complementary advantage as more conventional drug-like chemical matter that can be further optimized through medicinal chemistry. This distinction is important because high RNA affinity alone is insufficient for therapeutic development; cellular permeability, solubility, selectivity, metabolic stability, and the ability to disrupt the pathogenic r(CUG)^exp^-MBNL interaction must also be considered.

Beyond identifying potent DM1 ligands, this work demonstrates the value of experimentally determined RNA structures as active design tools rather than post hoc validation. Each NMR structure directly informed the next round of medicinal chemistry by revealing conserved interactions, flexible regions, and chemically accessible growth vectors that would have been difficult to predict from docking or SAR alone. The iterative optimization strategy therefore reduced reliance on empirical chemical exploration and instead enabled rational expansion of the interaction network while preserving the validated binding mode. More broadly, the workflow described herein provides a general framework for RNA-targeted drug discovery. Many disease-associated RNAs, including repeat expansion disorders,^85^ viral RNAs,^86^ and regulatory non-coding RNAs, contain recurring structural motifs. The combination of experimental structural determination, structure-guided medicinal chemistry, modular high-throughput synthesis, and orthogonal biochemical and cellular validation should therefore be broadly applicable to the optimization of ligands targeting other structured RNAs.

In summary, this study establishes an iterative structure-guided platform in which experimentally determined RNA–ligand structures serve as the central engine driving ligand optimization. By linking atomic-resolution structural information directly to medicinal chemistry, biochemical potency, and cellular activity, we demonstrate that rational, experimentally informed design can efficiently transform modest screening hits into potent and selective RNA-targeted chemical probes. More broadly, these findings support the growing view that RNA is a tractable target for small molecule therapeutics and provide a practical roadmap for developing future medicines that selectively modulate disease-associated RNA structures.

## Supporting information

PDB file for compound 6 bound to r(CUG) repeats

PDB file for compound 24 bound to r(CUG) repeats

PDB file for compound 27 bound to r(CUG) repeats

## SUPPORTING INFORMATION

The Supporting Information is available free of charge at [to be filled in].

Supplementary Tables and Figures

Complete synthetic methods and compound characterization

Coordinate files for the structures of **6**, **24**, and **27** bound to r(CUG) repeats.

## ACKNOWLEDGMENT

This work was funded by the Department of Defense (HT94252310336 to M.D.D.), the Muscular Dystrophy Association (Development grant ID #963835 to A. T.), and the Phyllis W. and Lawrence A. Patrie Endowment for the Sciences (to M. F.). This study made use of NMR spectrometers at The Scripps Research Institute, Campus Chemical Instrument Center NMR facility at Ohio State University, Minnesota NMR Center, and the National Magnetic Resonance Facility at Madison (NMRFAM). NMR equipment at The Scripps Research Institute was purchased with funds from the NIH S10 OD021550. NMR equipment, helium recovery equipment, and computers at NMRFAM were purchased with funds from the University of Wisconsin-Madison and the National Institutes of Health (P41 GM136463, R24 GM141526, P41 GM103399, S10 RR023438, S10 RR025062, and S10 RR029220).

## Conflicts of interest

M.D.D. and J.L.C. are founders of Ribonaut Therapeutics.

## TOC GRAPHIC

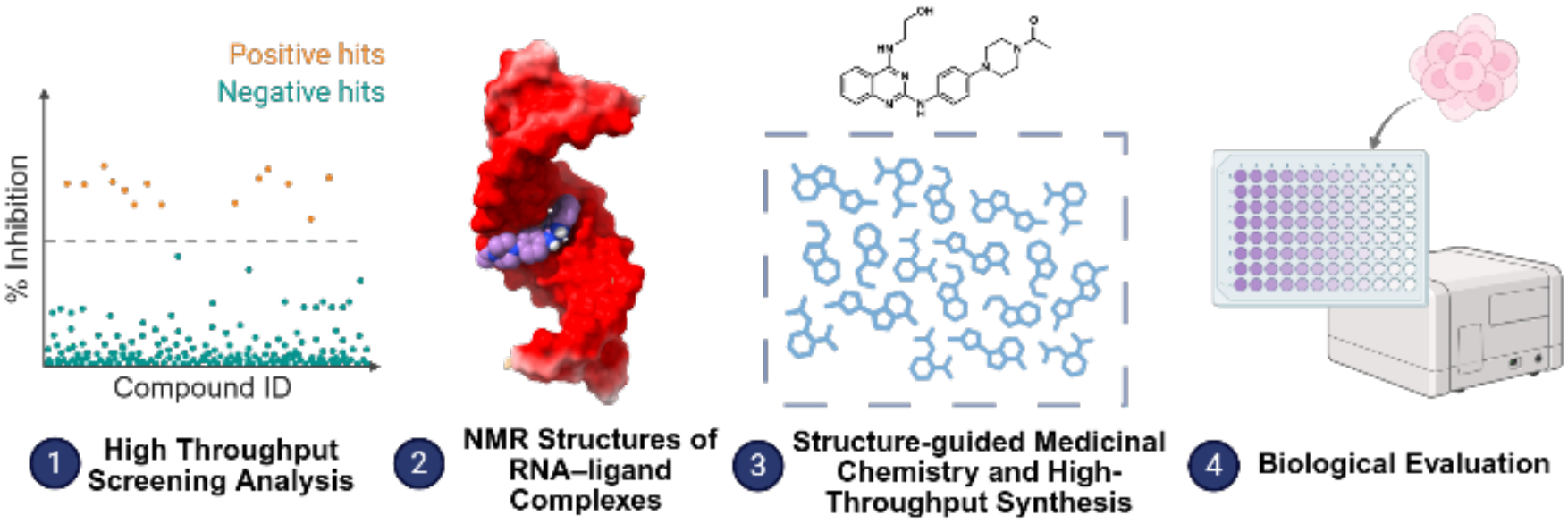

