## Supporting Information for "Iterative Structure-Guided Design of Small Molecules That Disrupt a Pathogenic RNA–Protein Interaction"

*Author to whom corresponding is addressed; mdisney@ufl.edu

**Table S1**. Sequences of primers used in MyoD-inducible WT and DM1 myoblasts[1, 2]

| | **Forward Sequence (5’®3’)** | **Reverse Sequence (5’®3’)** |
|---|---|---|
| *DMPK* | CGT GCA AGC GCC CAG | CTC CAC CAA CTT ACT GTT TCA TCC T |
| *MBNL1* transcripts (all) | CCG TTG CTC CAG GGA GAA | CAC CAG GCA TCA TGG CAT TG |
| *MyoD* | CGG CAT GAT GGA CTA CAG CG | CAG GCA GTC TAG GCT CGA C |
| *MBNL1* exon 5 inclusion and exclusion | GCT GCC CAA TAC CAG GTC AAC | TGG TGG GAG AAA TGC TGT ATG C |
| *MBNL2* exon 5 inclusion and exclusion | ACA AGT GAC AAC ACC GTA ACC G | TTT GGT AAA GGA TGA AGA GCA CC |
| *ANK2* exon 21 inclusion and exclusion | CCG ATA ACC AGC CTG AGA CC | ACG GTG TGT CCA TGC TCA TC |
| *MAP4K4* exon 22a inclusion and exclusion | CCT CAT CCA GTG AGG AGT CG | ATC ACA GGA AAA TCC CAC CA |

**Table S2**. Physicochemical properties of the RNA-focused, ChemBridge Core, and ChemBridge Express libraries.

| Property | RNA-focused library | ChemBridge Core | ChemBridge Express |
| --- | --- | --- | --- |
| Molecular Weight (Da) | 366.6 ± 58.6 | 344 ± 48.2 | 355 ± 52.1 |
| H-bond Donors | 1.39 ± 0.86 | 1.1 ± 0.72 | 1.1 ± 0.1 |
| H-bond Acceptors | 4.88 ± 1.41 | 4.1 ± 1.32 | 3.8 ± 1.28 |
| cLogP | 3.24 ± 1.33 | 1.6 ± 1.2 | 3.6 ± 1.12 |
| TPSA ($Å^2$) | 71.4 ± 20.4 | 68.7 ± 19.4 | 66.8 ± 18.64 |
| Rotatable Bonds | 4.54 ± 1.61 | 4.9 ± 1.42 | 3.8 ± 1.36 |
| Fraction $sp^3$ | 0.34 ± 0.18 | 0.38 ± 0.14 | 0.41 ± 0.15 |
| QED | 0.68 ± 0.16 | 0.62 ± 0.12 | 0.60 ± 0.15 |

**Table S3**. $^1H$ NMR chemical shifts of r(CUG)-**6** complex.

**Table S3 A**. $^1H$ NMR chemical shifts of RNA in the r(CUG)-**6** complex.

| Residue | H1′ | H2′ | H3′ | H2/H5 | H6/H8 | H1/H3 | H21/41/61, H22/42/62 amino |
|---|---|---|---|---|---|---|---|
| G1 | 5.565 | 4.776 | - | n/a | 7.996 | 12.37 | - |
| A2 | 6.053 | 4.529 | 4.779 | 7.815 | 8.148 | n/a | - |
| C3 | 5.427 | 4.33 | 4.512 | 5.21 | 7.564 | n/a | 8.236, 6.924 |
| A4 | 5.896 | 4.594 | - | 7.069 | 7.96 | n/a | - |
| G5 | 5.612 | 4.352 | 4.444 | n/a | 7.266 | 13.44 | - |
| C6 | 5.527 | 4.25 | - | 5.106 | 7.421 | n/a | -, 6.666 |
| U7 | 5.622 | 4.302 | - | 5.553 | 7.661 | n/a | n/a |
| G8 | 5.539 | 4.55 | - | n/a | 7.731 | 13.18 | - |
| C9 | 5.551 | 4.372 | 4.454 | 5.219 | 7.738 | n/a | 8.538, 6.804 |
| U10 | 5.539 | - | - | 5.406 | 7.919 | 13.55 | n/a |
| G11 | 5.771 | 4.467 | 4.582 | n/a | 7.734 | 12.55 | - |
| U12 | 5.506 | 4.239 | 4.464 | 5.101 | 7.792 | 14.52 | n/a |
| C13 | 5.813 | 3.883 | 4.149 | 5.617 | 7.712 | n/a | 8.402, 7.066 |

**Table S3B**. $^1H$ NMR chemical shifts of **6** in the r(CUG)-**6** complex.

| Hydrogen | Chemical shift |
|---|---|
| H1 | 7.222 |
| H2 | 7.579 |
| H4 | 7.936 |
| H5 | 7.287 |
| H6 | 6.852 |
| H9/10/11/12/13/14 | 3.363 |
| H15/16/17 | 3.782 |

Chemical shifts are in ppm units. Non-exchangeable protons were assigned at 35 °C. Exchangeable protons were assigned at 5 °C.

**Table S4**. Structural refinement statistics for the average of 20 structures for unbound and ligand bound RNAs.

| | r(CUG) duplex **-6** | r(CUG) duplex **-24** | r(CUG) duplex **-27** |
|---|---|---|---|
| No. of restraints | | | |
| All NOE restraints and hydrogen bonds | 360 | 252 | 361 |
| All NOE restraints | 323 | 200 | 327 |
| Intraresidue/compound intramolecular | 146 | 109 | 158 |
| Sequential residues | 117 | 70 | 137 |
| Long range, excluding RNA-compound | 8 | 0 | 0 |
| RNA-compound | 18 | 21 | 21 |
| Hydrogen bond | 37 | 52 | 32 |
| RMSD | 1.14 | 1.82 | 1.56 |

**Table S4A**. Restraints between r(CUG) duplex and compound **6**.

| Compound **6** atom | nucleotide # | Nucleotide | proton | lower bound | lower bound |
|---|---|---|---|---|---|
| C9 | 6 | C | H6 | 3 | 7 |
| C9 | 6 | C | H1' | 3 | 7 |
| C9 | 6 | C | H2' | 3 | 7 |
| C9 | 7 | U | H1' | 3 | 7 |
| C9 | 7 | U | H2' | 3 | 7 |
| H1 | 6 | C | H1' | 3 | 7 |
| H1 | 6 | C | H2' | 3 | 7 |
| H2 | 6 | C | H5 | 3 | 7 |
| H2 | 6 | C | H2' | 3 | 7 |
| H4 | 6 | C | H2' | 3 | 7 |
| H5 | 19 | C | H2' | 3 | 7 |
| H5 | 20 | U | H1' | 3 | 7 |
| H5 | 20 | U | H2' | 3 | 7 |
| H6 | 19 | C | H2' | 3 | 7 |
| H6 | 20 | U | H2' | 3 | 7 |
| C17 | 20 | C | H1' | 3 | 7 |
| C17 | 20 | U | H5 | 3 | 7 |
| C17 | 20 | U | H6 | 3 | 7 |

**Table S4B**. Restraints between r(CUG) duplex and compound **24**.

| Compound **24** atom | nucleotide # | nucleotide | proton | lower bound | upper bound |
|---|---|---|---|---|---|
| C10 | 7 | U | H6 | 3 | 7 |
| C9 | 7 | U | H6 | 3 | 7 |
| H1 | 6 | C | H2' | 3 | 7 |
| H1 | 7 | U | H2' | 3 | 7 |
| H2 | 6 | C | H2' | 3 | 7 |
| H2 | 7 | U | H2' | 3 | 7 |
| H4 | 6 | C | H2' | 3 | 7 |
| H4 | 7 | U | H2' | 3 | 7 |
| C19 | 19 | C | H1' | 3 | 7 |
| C19 | 19 | C | H2' | 3 | 7 |
| C19 | 20 | U | H1' | 3 | 7 |
| C19 | 20 | U | H2' | 3 | 7 |
| C19 | 21 | G | H1' | 3 | 7 |
| C19 | 21 | G | H2' | 3 | 7 |
| C20 | 19 | C | H1' | 3 | 7 |
| C20 | 19 | C | H2' | 3 | 7 |
| C20 | 19 | C | H5 | 3 | 7 |
| C20 | 20 | U | H1' | 3 | 7 |
| C20 | 20 | U | H2' | 3 | 7 |
| H5 | 19 | C | H2' | 3 | 7 |
| H6 | 20 | U | H2' | 3 | 7 |

**Table S4C**. Restraints between r(CUG) duplex and compound **27.**

| Compound **27** atom | nucleotide # | nucleotide | proton | lower bound | upper bound |
|---|---|---|---|---|---|
| H12 | 6 | C | H6 | 3 | 7 |
| H12 | 6 | C | H1' | 3 | 7 |
| H12 | 6 | C | H3' | 3 | 7 |
| H12 | 7 | U | H6 | 3 | 7 |
| H12 | 7 | U | H1' | 3 | 7 |
| H11 | 6 | C | H6 | 3 | 7 |
| H11 | 7 | U | H6 | 3 | 7 |
| H11 | 6 | C | H1' | 3 | 7 |
| H11 | 7 | U | H1' | 3 | 7 |
| H9 | 8 | G | H1' | 3 | 7 |
| H11 | 6 | C | H3' | 3 | 7 |
| H2 | 8 | G | H1' | 3 | 7 |
| H2 | 7 | U | H1' | 3 | 7 |
| H4 | 6 | C | H6 | 3 | 7 |
| H4 | 7 | U | H1' | 3 | 7 |
| H3 | 6 | C | H6 | 3 | 7 |
| H3 | 7 | U | H1' | 3 | 7 |
| C19 | 19 | C | H6 | 3 | 7 |
| C19 | 21 | G | H1' | 3 | 7 |
| C20 | 21 | G | H1' | 3 | 7 |
| C20 | 20 | U | H1' | 3 | 7 |

**Table S5**. $^1H$ NMR chemical shifts of r(CUG) duplex-**24** complex.

**Table S5A**. $^1H$ NMR chemical shifts of RNA in the r(CUG) duplex-**24** complex.

| Residue | H1′ | H2′ | H3′ | H4′ | H2/H5 | H6/H8 | H1/H3 | H21/41/61, H22/42/62 amino |
|---|---|---|---|---|---|---|---|---|
| G1 | 5.475 | 4.717 | 4.613 | 4.357 | n/a | 7.974 | 12.31 | - |
| A2 | 6.016 | 4.481 | 4.75 | 4.521 | 7.765 | 8.135 | n/a | - |
| C3 | 5.393 | 4.297 | 4.489 | 4.393 | 5.185 | 7.567 | n/a | 8.189, 6.893 |
| A4 | 5.87 | 4.55 | 4.707 | 4.471 | 7.032 | 7.95 | n/a | - |
| G5 | 5.592 | 4.326 | 4.439 | - | n/a | 7.26 | 13.44 | - |
| C6 | 5.479 | 4.265 | - | - | 5.105 | 7.424 | n/a | 8.286, 6.641 |
| U7 | 5.535 | 4.272 | 4.454 | 4.389 | 5.491 | 7.623 | | n/a |
| G8 | 5.64 | 4.521 | - | - | n/a | 7.781 | 13.2 | - |
| C9 | 5.514 | 4.348 | 4.432 | - | 5.215 | 7.744 | n/a | 8.54, 6.804 |
| U10 | 5.517 | - | 4.61 | - | 5.414 | 7.926 | 13.53 | n/a |
| G11 | 5.757 | 4.423 | 4.556 | 4.481 | n/a | 7.726 | 12.55 | - |
| U12 | 5.451 | 4.198 | 4.45 | 4.372 | 5.086 | 7.781 | 14.53 | n/a |
| C13 | 5.765 | 3.819 | 4.071 | 4.138 | 5.583 | 7.667 | n/a | 8.364, 7.024 |

Table **S5B**. $^1H$ NMR chemical shifts of compound **24** in the r(CUG) duplex-**24** complex.

| Hydrogen | Chemical shift |
|---|---|
| H1 | 7.237 |
| H2 | 7.589 |
| H3 | 7.247 |
| H4 | 7.783 |
| H5 | 7.325 |
| H6 | 7.009 |
| H9/10 | 3.631 |
| H11/12 | 3.768 |
| H16/17/22/23 | 3.123 |
| H18/19/20/21 | 3.875 |

Chemical shifts are in ppm units. Non-exchangeable protons were assigned at 35 °C. Exchangeable protons were assigned at 5 °C.

**Table S6**. $^1H$ NMR chemical shifts of r(CUG) duplex-**27** complex.

**Table S6A**. $^1H$ NMR chemical shifts of RNA in the r(CUG) duplex-**27** complex.

| Residue | H1′ | H2′ | H3′ | H4′ | H2/H5 | H6/H8 | H1/H3 | H21/41/61, H22/42/62 amino |
|---|---|---|---|---|---|---|---|---|
| G1 | 5.478 | 4.725 | 4.619 | 4.363 | n/a | 7.983 | 12.32 | - |
| A2 | 6.025 | 4.487 | 4.759 | 4.529 | 7.772 | 8.143 | n/a | - |
| C3 | 5.401 | 4.302 | 4.494 | 4.401 | 5.191 | 7.579 | n/a | 8.215, 6.886 |
| A4 | 5.878 | 4.554 | 4.716 | 4.478 | 7.04 | 7.962 | n/a | - |
| G5 | 5.606 | 4.339 | 4.453 | - | n/a | 7.279 | 13.46 | - |
| C6 | 5.479 | 4.277 | - | - | 5.126 | 7.451 | n/a | 8.314, 6.623 |
| U7 | 5.519 | 4.275 | 4.447 | 4.397 | 5.482 | 7.621 | n/a | n/a |
| G8 | 5.701 | 4.531 | - | - | n/a | 7.808 | 13.22 | - |
| C9 | 5.519 | 4.355 | 4.441 | - | 5.228 | 7.755 | n/a | 8.56, 6.798 |
| U10 | 5.524 | - | 4.616 | - | 5.427 | 7.936 | 13.54 | n/a |
| G11 | 5.767 | 4.432 | 4.559 | 4.487 | n/a | 7.735 | 12.57 | - |
| U12 | 5.458 | 4.207 | 4.457 | 4.379 | 5.094 | 7.79 | 14.53 | n/a |
| C13 | 5.772 | 3.823 | 4.079 | 4.146 | 5.592 | 7.678 | n/a | 8.376, 7.014 |

**Table S6B**. $^1H$ NMR chemical shifts of **27** in the r(CUG) duplex -**27** complex.

| Hydrogen | Chemical shift |
|---|---|
| H1 | 7.258 |
| H2 | 7.611 |
| H3 | 7.267 |
| H4 | 7.786 |
| H5 | 7.334 |
| H6 | 7.010 |
| H9/10 | 3.638 |
| H11/12 | 3.679 |
| H16/17/22/23 | 3.126 |
| H18/19/20/21 | 3.881 |
| H25/26/27 | 3.306 |

Chemical shifts are in ppm units. Non-exchangeable protons were assigned at 35 °C. Exchangeable protons were assigned at 5 °C.

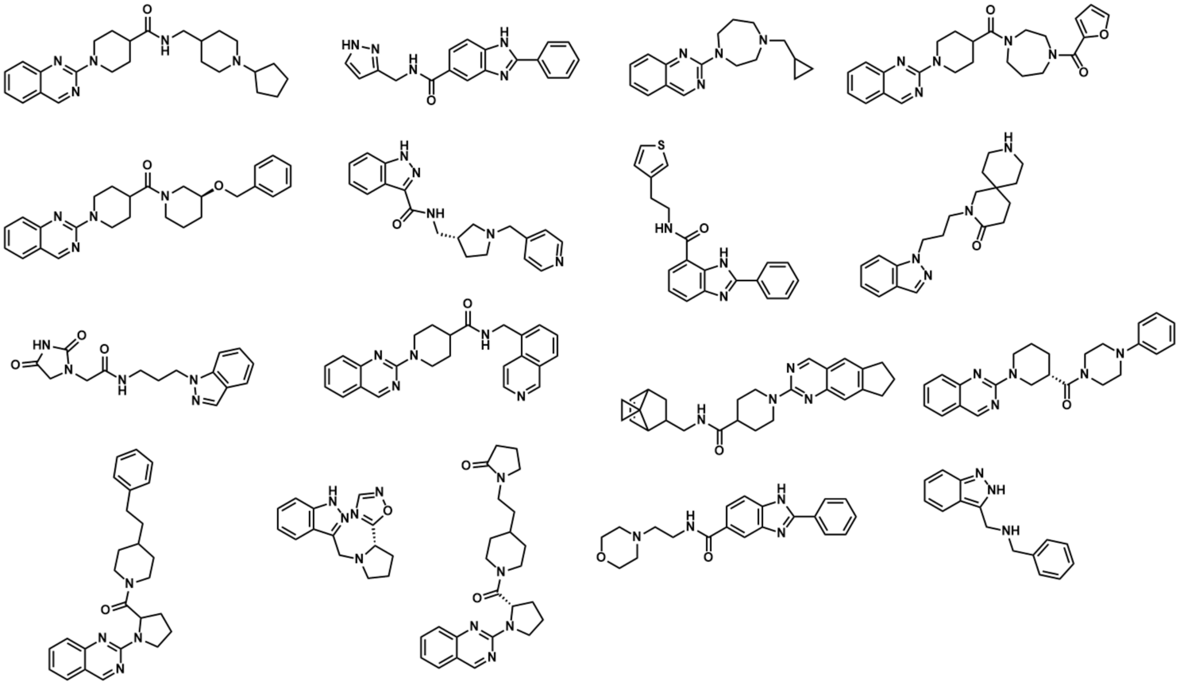

**Figure S1. Representative chemical structures of the 1,379 unique scaffolds present in the RNA-focused library.**

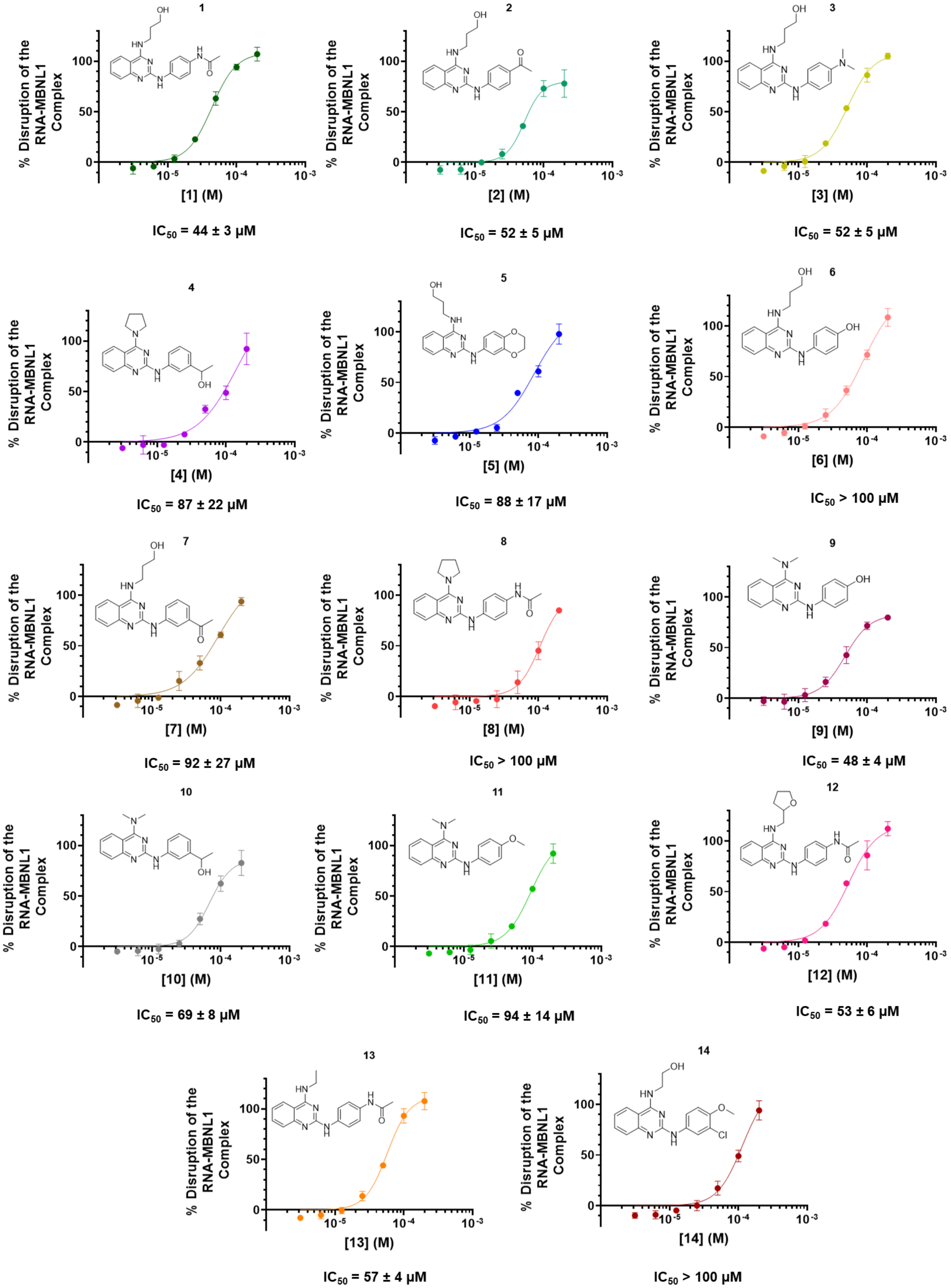

**Figure S2. $IC_{50}$ curves of RNA-focused library hits, as measured by an in vitro TR-FRET that reports on complex formation between $r(CUG)_{12}$ and MBNL1, the pathogenic driver of DM1.**

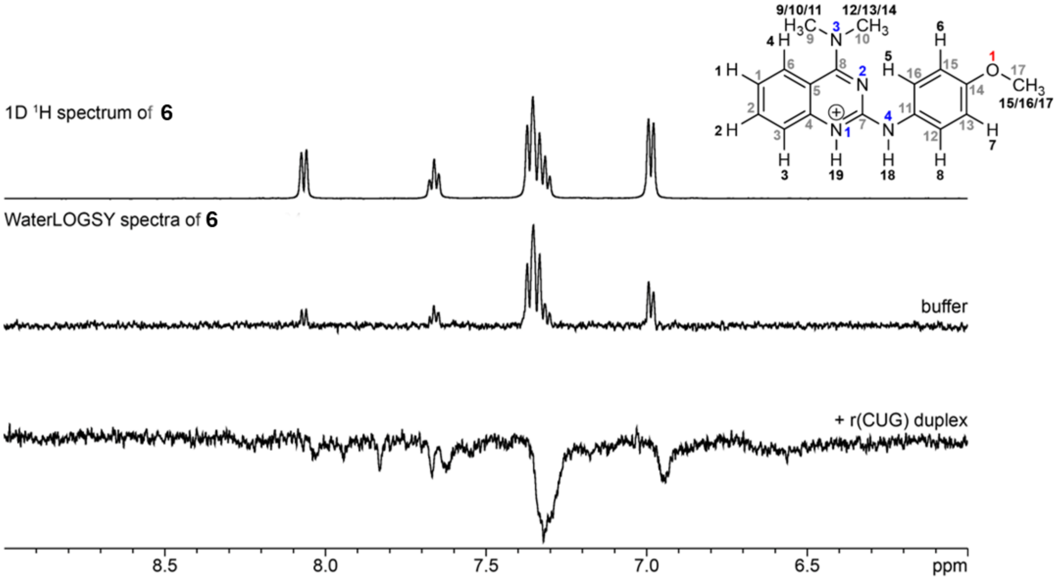

**Figure S3. Compound 6 binds the internal loop harbored in r(CUG)$^{exp}$, as determined by WaterLOGSY.** Representative 1D $^1H$ NMR spectrum of 300 µM of **6** in NMR buffer (see Methods) and WaterLOGSY spectra of 300 µM of **6** in NMR buffer with or without 15 µM of the r(CUG) duplex model. Spectra were acquired at 25 °C.

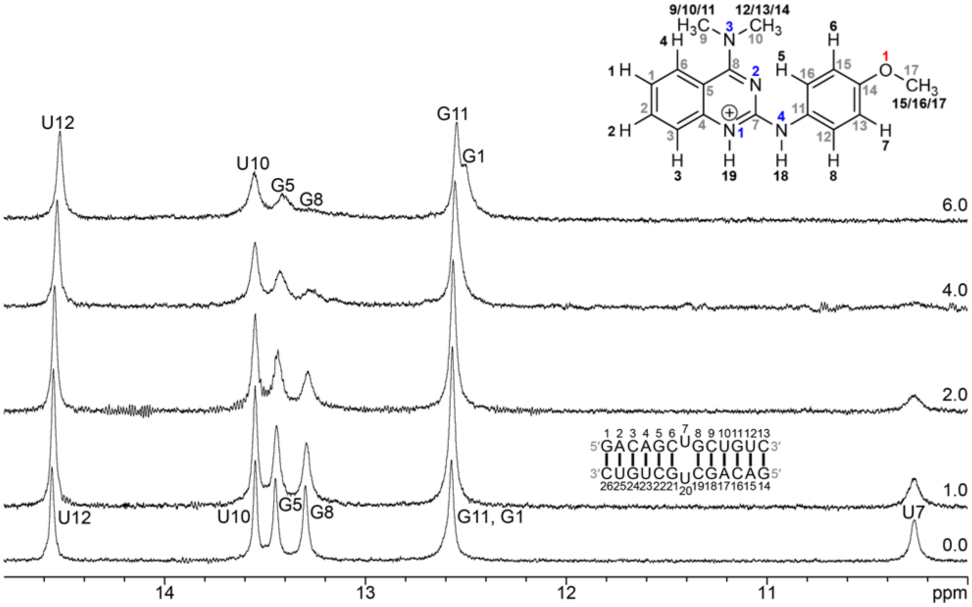

**Figure S4. Compound 6 binds the internal loop harbored in r(CUG)$^{exp}$, as determined by RNA-observed NMR spectra.** Representative 1D $^1H$ imino proton spectra for the r(CUG) duplex model upon addition of **6**. The molar ratio of **6** to RNA is shown on the right side of each spectrum. Resonances corresponding to H6 or H8 of RNA are only labeled with their residues as noted in the secondary structure. Spectra were acquired at 25 °C with the duplex model of r(CUG) or r(CUG) duplex-**6** complex dissolved in $D_2O$.

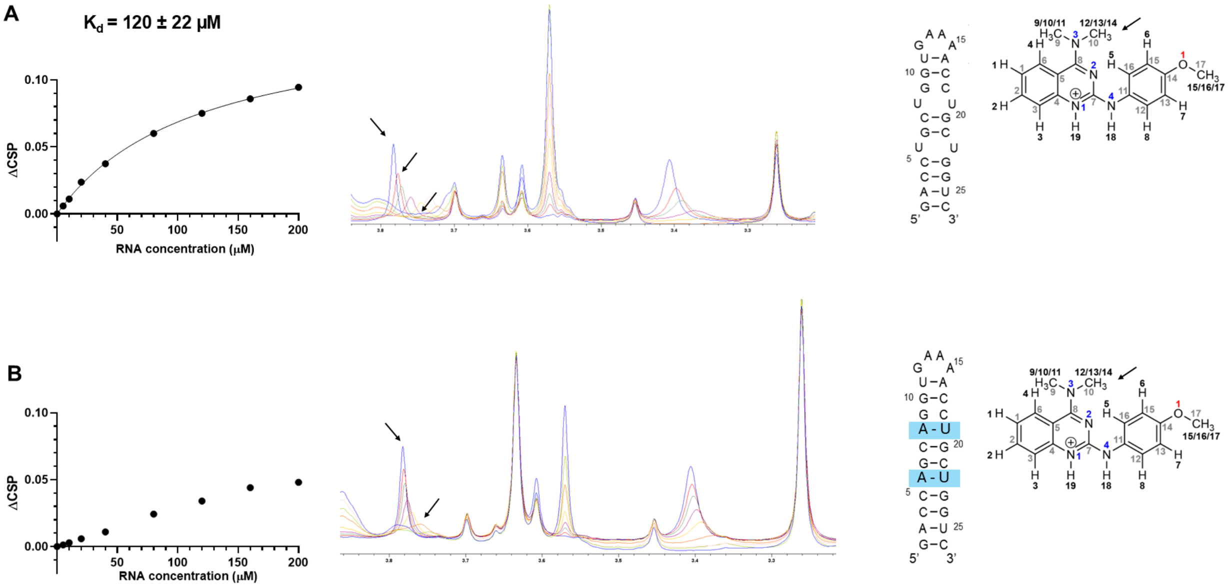

**Figure S5. Ligand-observed NMR titrations demonstrate selective recognition of the $r(CUG)_4$ U/U internal loop by 6.** (A) Binding of compound **6** to $r(CUG)_4$ RNA monitored by following the chemical shift perturbation (ΔCSP) of the *N*-methyl proton resonance (pointer) during titration with increasing RNA concentrations. Fitting the data to a one-site binding model yielded a dissociation constant ($K_d$) of 120 ± 22 μM. (B) Control titration performed using an RNA construct in which the tandem U/U internal loops were replaced by A–U base pairs (highlighted in blue). No saturation was observed over the titration range, preventing reliable $K_d$ determination and demonstrating that the U/U internal loop is required for efficient binding.

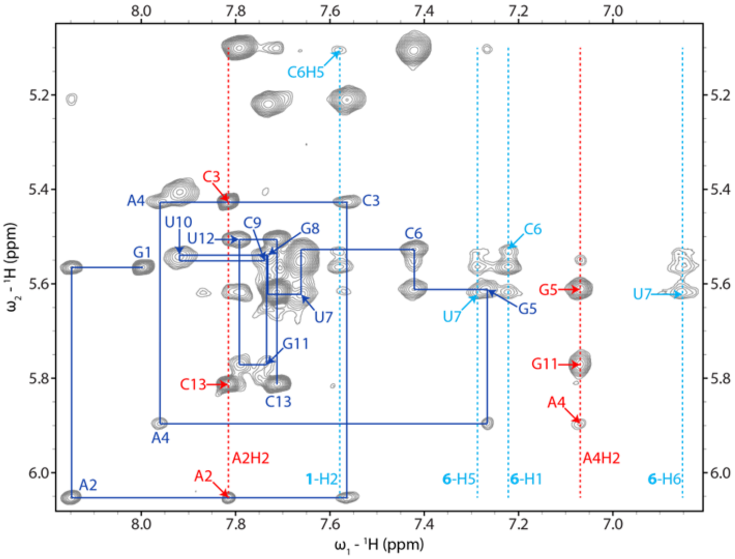

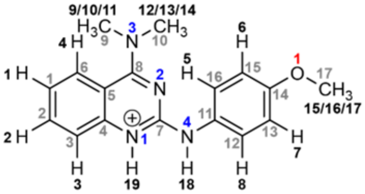

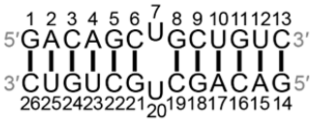

**Figure S6. H6/H8-H1′ region of a 2D $^1H$ NOESY NMR spectrum of the r(CUG) duplex-6 complex.** A sequential H6/H8-H1′ walk through all residues is depicted with a blue line. Blue labels correspond to H6/H8-H1′ NOEs. Adenine H2 resonances are shown with red dashed lines and labels. Compound **6** resonances and the H1′ and H5 resonances of RNA residues to which they have NOEs are shown with light blue dashed lines and labels. Intraresidue H6/8-H1′ NOEs of RNA are only labeled with their residues. In the chemical structure of **6**, the numbering scheme used in NMR spectra and structural modeling is shown. Black numbers correspond to hydrogens, gray numbers to carbons, red numbers to oxygens, and blue numbers to nitrogens. The spectrum was acquired at 35 °C with 400 ms mixing time.

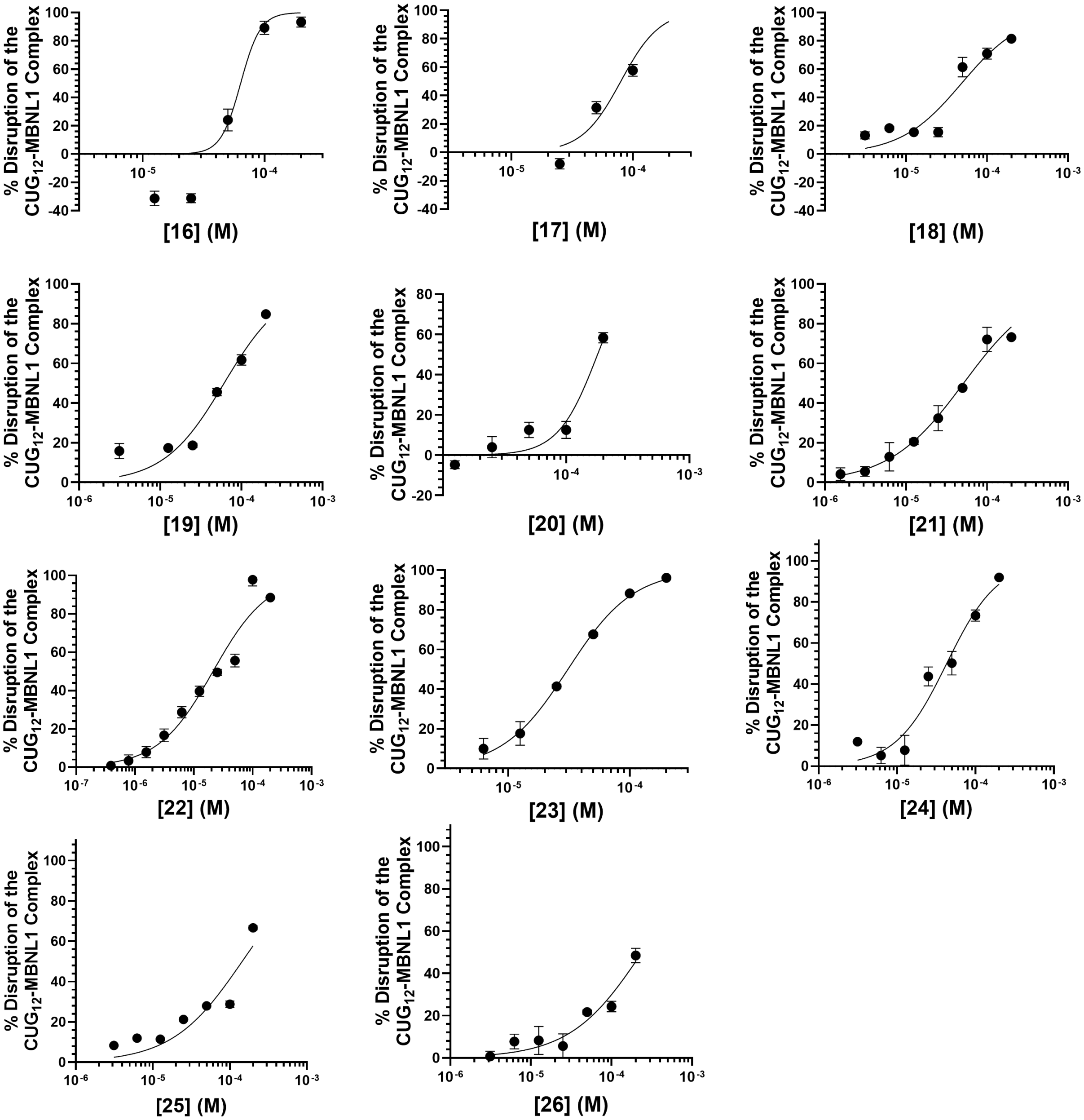

**Figure S7. Dose-dependent inhibition curves for 11 additional small molecules, designed through SAR optimization of compound 6, as measured by an in vitro TR-FRET assay reporting on $r(CUG)_{12}$–MBNL1 complex formation.**

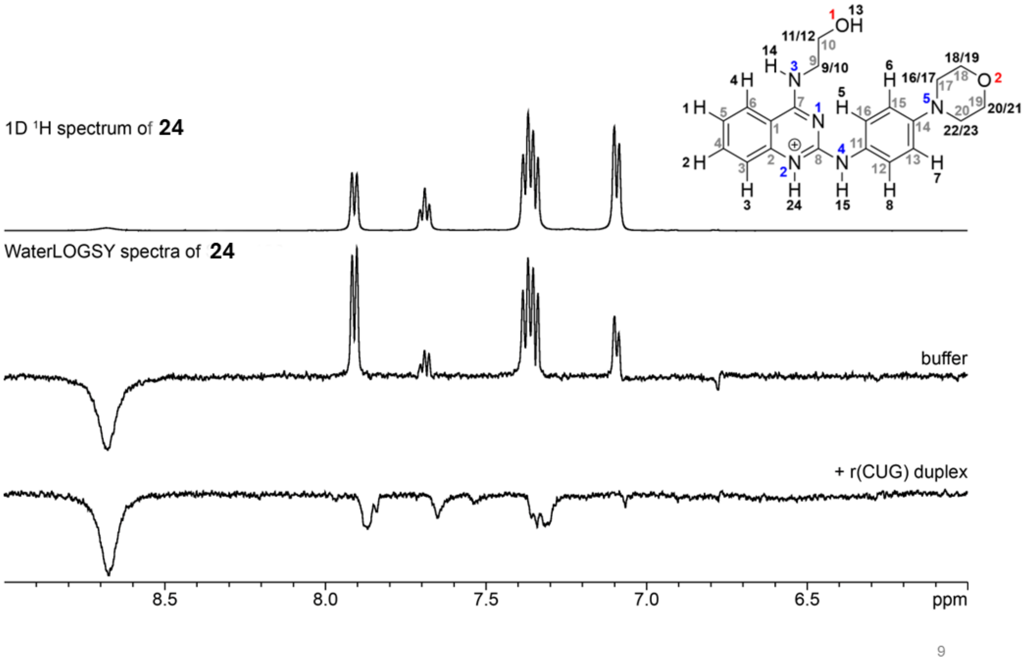

**Figure S8. Compound 24 binds the internal loop harbored in r(CUG)$^{exp}$, as determined by WaterLOGSY.** Representative 1D $^1H$ NMR spectrum of 300 μM of **24** in NMR buffer and WaterLOGSY spectra of 300 μM of **24** in NMR buffer with or without 15 μM of r(CUG) duplex RNA. Spectra were acquired at 25 °C.

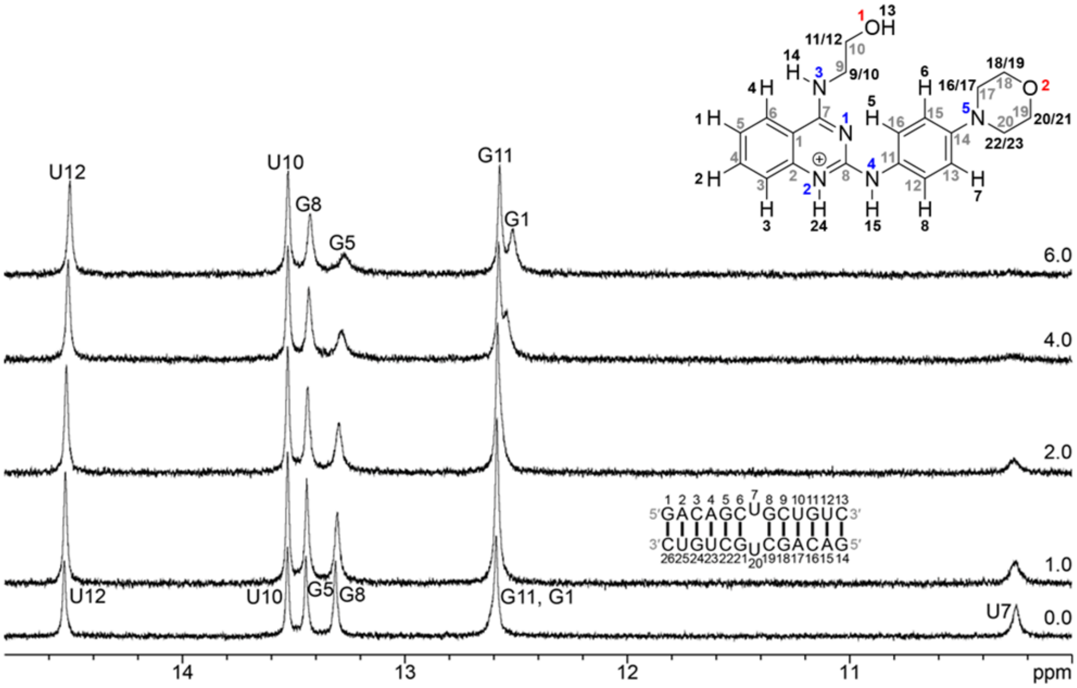

**Figure S9. Compound 24 binds the internal loop harbored in r(CUG)$^{exp}$, as determined by RNA-observed NMR spectra.** Representative 1D $^1H$ imino proton spectra for the r(CUG) duplex model upon addition of **24**. The molar ratio of **24** to RNA is shown on the right side of each spectrum. Resonances corresponding to H6 or H8 of RNA are only labeled with their residues. Spectra were acquired at 25 °C with the r(CUG) duplex model or the r(CUG) duplex-**24** complexes dissolved in $D_2O$.

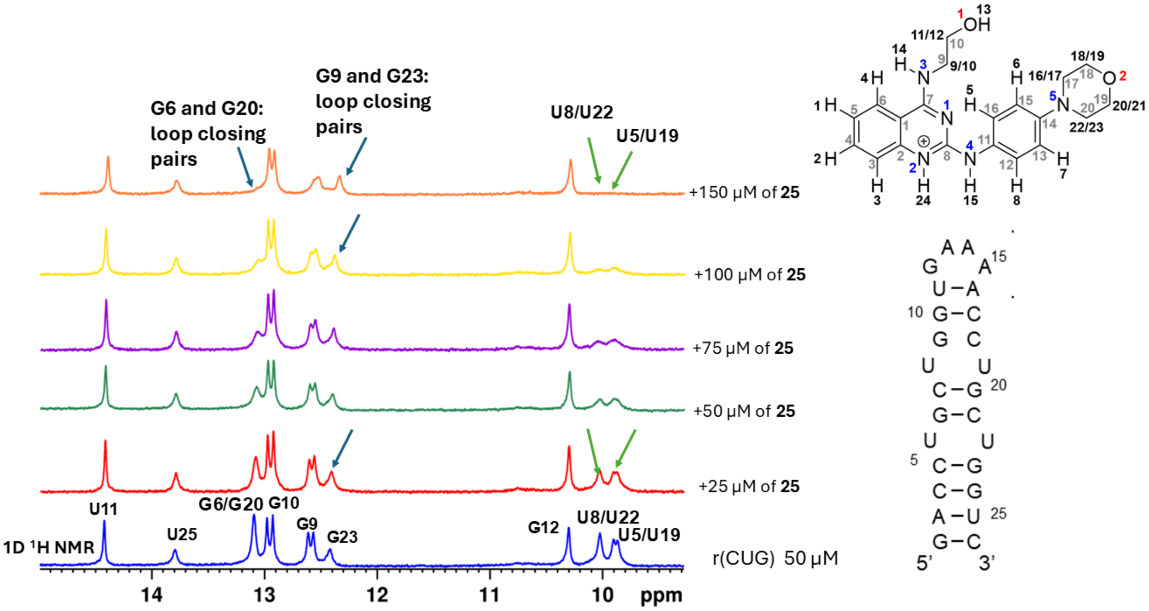

**Figure S10. Concentration-dependent 1D $^1H$ imino proton NMR titration of r(CUG)$_4$ RNA with 24**. Representative 1D $^1H$ imino proton spectra of r(CUG)$_4$ upon addition of **24**. Increasing concentrations of **24** produce localized chemical shift perturbations and resonance broadening primarily within the U/U internal loop region and the adjacent closing G–C base pairs (blue and green arrows, respectively). In contrast, imino resonances corresponding to more distal base pairs remain largely unchanged throughout the titration. The localized nature of the perturbations is consistent with specific recognition of the U/U internal loop rather than global destabilization of the RNA structure.

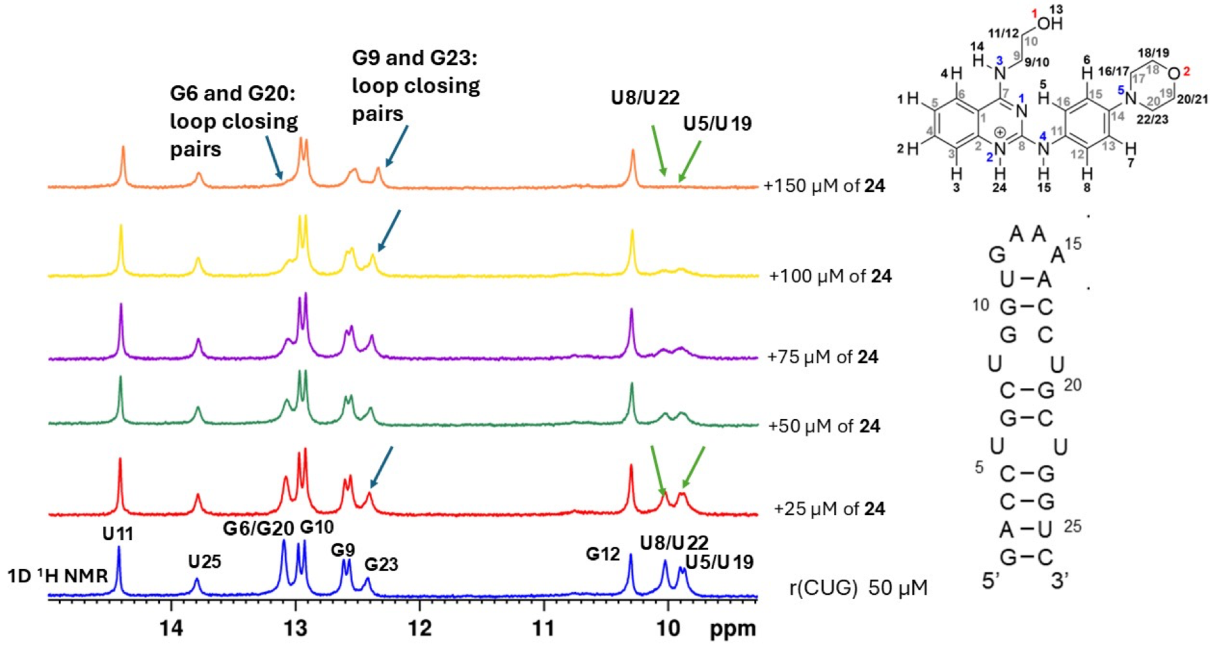

**Figure S11. Concentration-dependent 1D $^1H$ imino proton NMR titration of a fully base-paired control RNA with 24**. Representative 1D $^1H$ imino proton spectra of a fully paired RNA upon addition of **24**. Addition of **24** produces little or no detectable chemical shift perturbation or line broadening of the imino resonances, including those arising from the corresponding A–U base pairs highlighted in blue. The absence of significant spectral changes demonstrates that **24** does not appreciably interact with canonical RNA duplexes, supporting its selectivity for the U/U internal loop present in r(CUG) RNA.

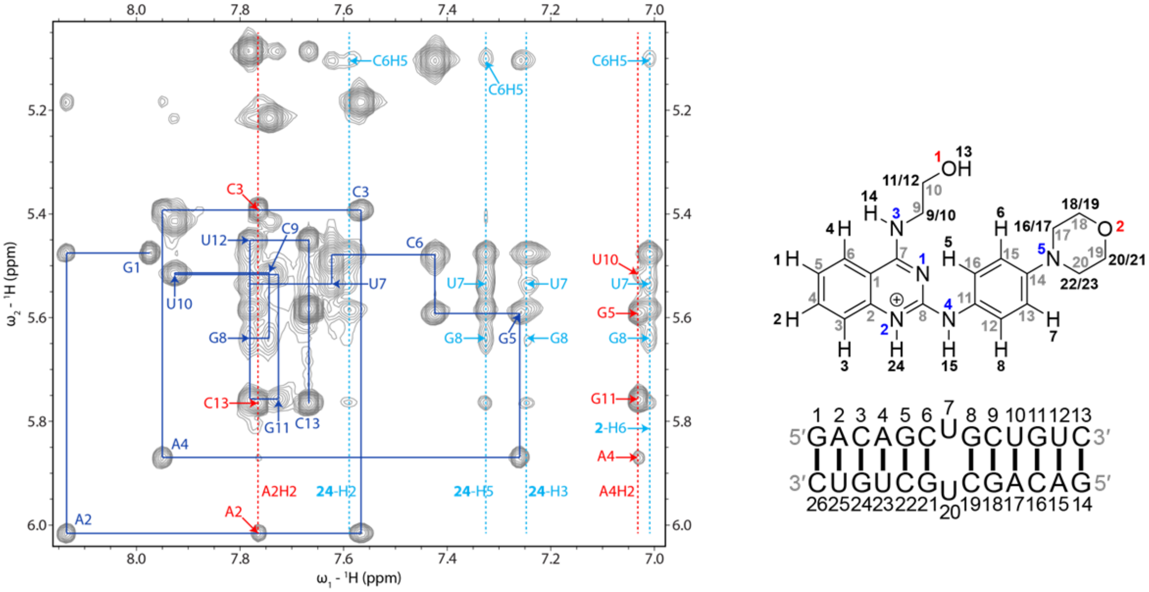

**Figure S12. H6/H8-H1′ region of a 2D $^1H$ NOESY NMR spectrum of r(CUG) duplex-24 complex.** A sequential H6/H8-H1′ walk through all residues is depicted with a blue line. Blue labels correspond to H6/H8-H1′ NOEs. Adenine H2 resonances are shown with red dashed lines and labels. Compound **24** resonances and the H1′ and H5 resonances of RNA residues to which they have NOEs are shown with light blue dashed lines and labels. Intraresidue H6/8-H1′ NOEs of RNA are only labeled with their residues. In the chemical structure of **24**, the numbering scheme used in NMR spectra and structural modeling is shown. Black numbers correspond to hydrogens, gray numbers to carbons, red numbers to oxygens, and blue numbers to nitrogens. The spectrum was acquired at 35 °C with 400 ms mixing time.

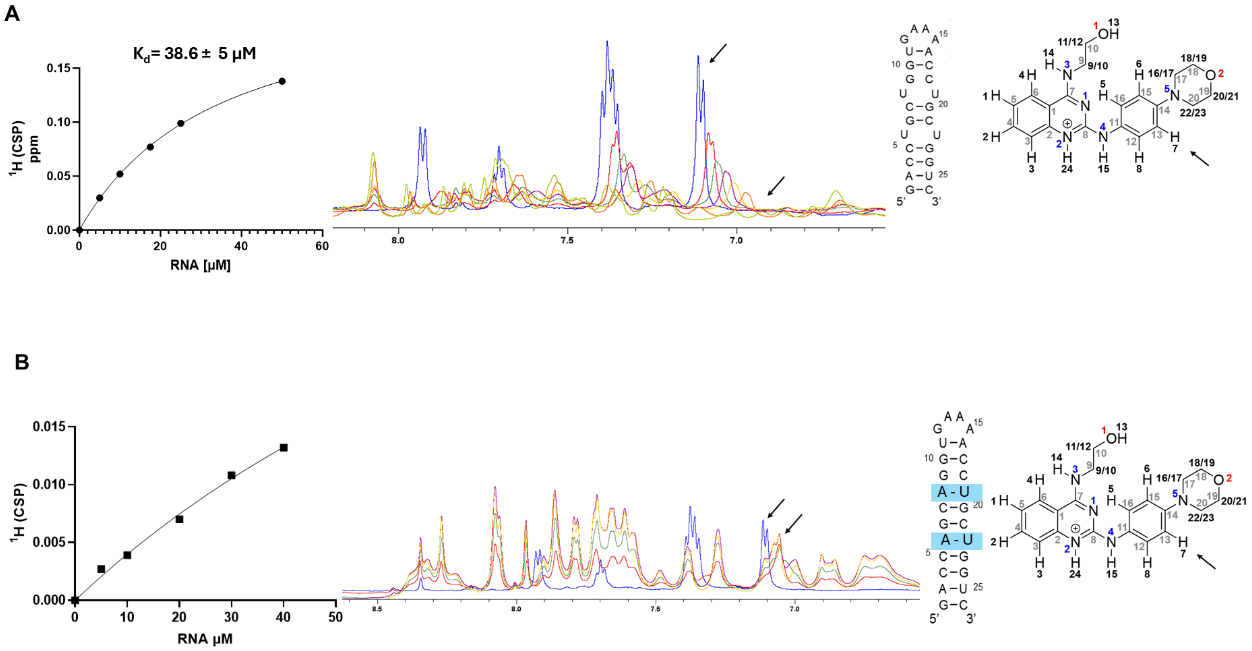

**Figure S13. NMR-based $K_d$ measurement of 24 binding to $r(CUG)_4$ RNA**. (A) Representative 1D $^1H$ spectra of **24** upon addition of $r(CUG)_4$, where RNA-induced chemical shift perturbation of proton 7 (7H) was monitored. Fitting the resulting binding isotherm to a one-site binding model yielded a $K_d$ of 40 ± 5 µM, demonstrating substantially improved affinity relative to the parent scaffold, **6**. (B) Representative 1D $^1H$ spectra of **24** upon addition of a fully base paired RNA where the tandem U/U internal loops were replaced by Watson–Crick A–U base pairs (highlighted in blue). The same proton in **24** monitored as in panel A. Only small, non-saturating chemical shift perturbations were observed over the concentration range examined, preventing reliable determination of a dissociation constant and demonstrating that binding of compound **24** depends on the presence of the disease-associated U/U internal loops rather than non-specific interactions.

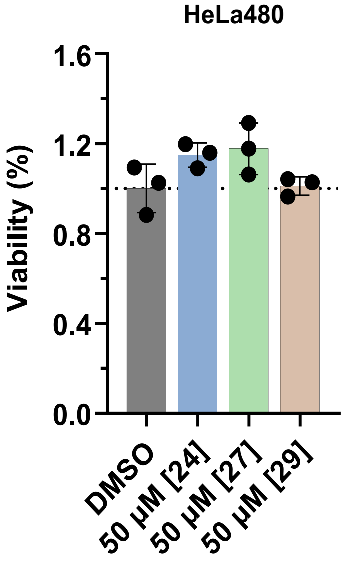

**Figure S14. Effect of small molecules (50 μM) on the viability of $HeLa_{480}$.** Viability after 16h compound treatment was measured using a luminescence-based ATP assay and normalized to the DMSO-treated control. Data are reported as the mean ± standard deviation (n = 3 biological replicates).

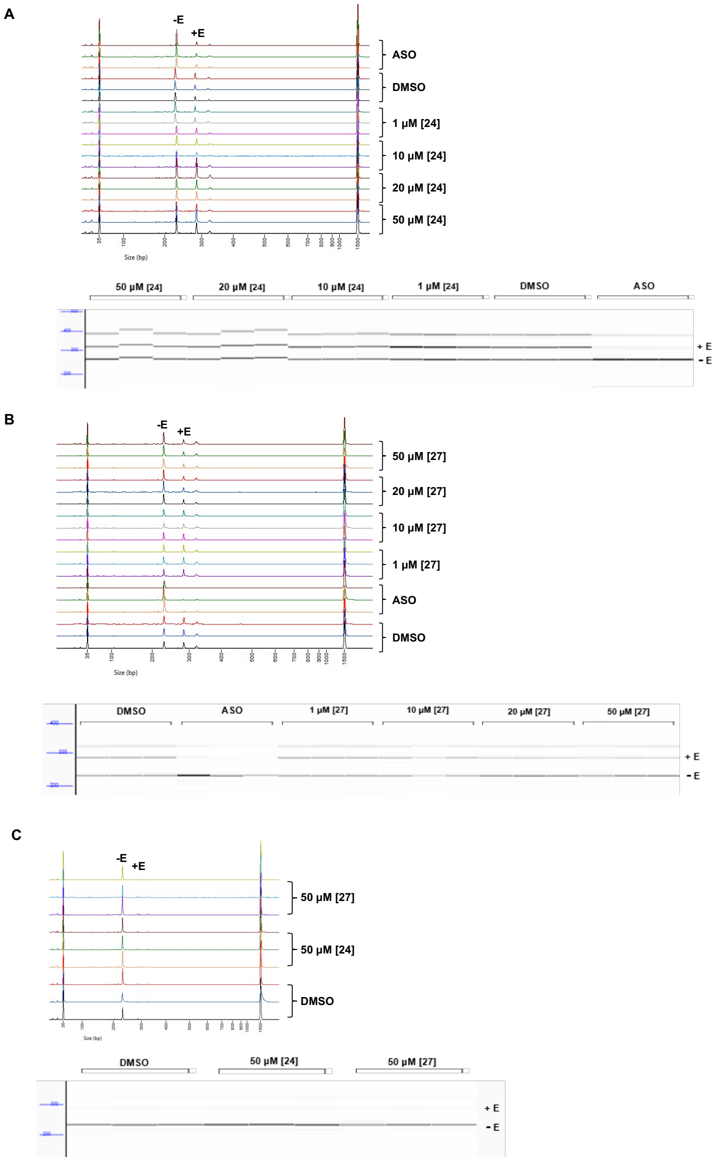

**Figure S15. Effect of 24 and 27 on *MBNL1* exon 5 alternative splicing in DM1 and WT myoblasts.** (A) Representative fragment analyzer electropherogram and pseudogel of *MBNL1* exon 5 alternative splicing DM1 patient-derived myoblasts upon treatment with **24**, as measured by end-point RT-PCR. DM1 patient-derived myoblasts were treated with 1, 10, 20, or 50 µM of **24**. Quantification of these data can be found in **Figure 2E**. (B) Representative fragment analyzer electropherogram and pseudogel of *MBNL1* exon 5 alternative splicing DM1 patient-derived myoblasts upon treatment with **27**, as measured by end-point RT-PCR. DM1 patient-derived myoblast was treated with 1, 10, 20, 50 µM of **27**. Quantification of these data can be found in **Figure 3C**. (C) Representative fragment analyzer electropherogram and pseudogel of *MBNL1* exon 5 alternative splicing in WT myoblasts upon treatment with 50 of µM **24** or **27**, as measured by end-point RT-PCR. For all panels, exon 5 inclusion is indicated by “+E” while exclusion is indicated by “-E” (n = 3 biological replicates). The additional band above “+E” represents a hybrid duplex formed by annealing between the exon5–containing and exon5–skipped amplicons and was excluded from quantification.

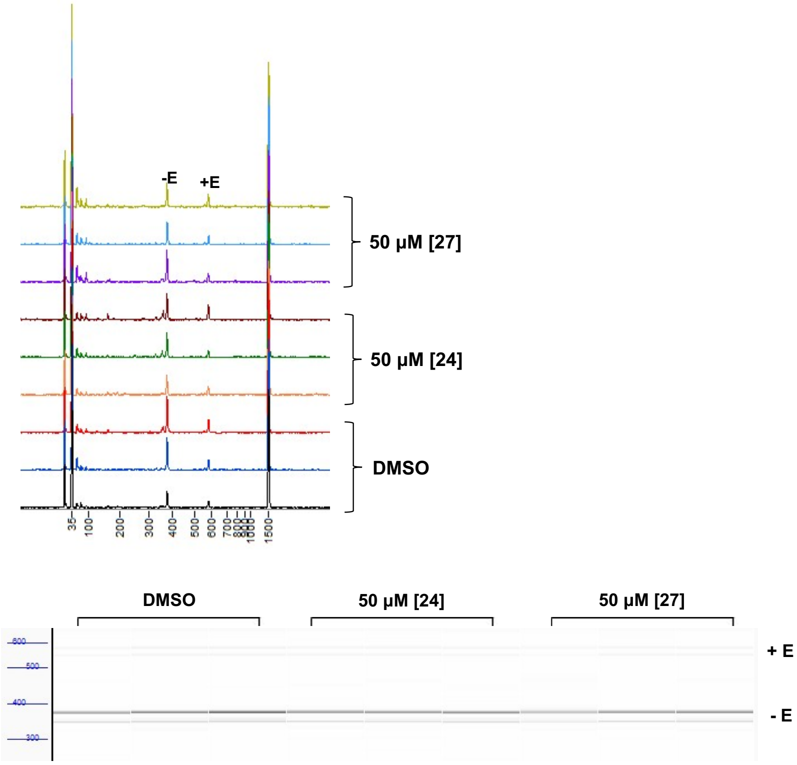

**Figure S16. Effect of 24 and 27 on *MAP4K4* exon 22a alternative splicing in DM1 myoblasts.** Representative fragment analyzer electropherogram and pseudogel of NOVA-regulated *MAP4K4* exon 22a alternative splicing DM1 patient-derived myoblasts upon treatment with **24** or **27** (50 µM), as measured by end-point RT-PCR (n = 3 biological replicates). Two exon 22a inclusion bands are indicated by “+E” while two exclusion bands are indicated by “-E”.

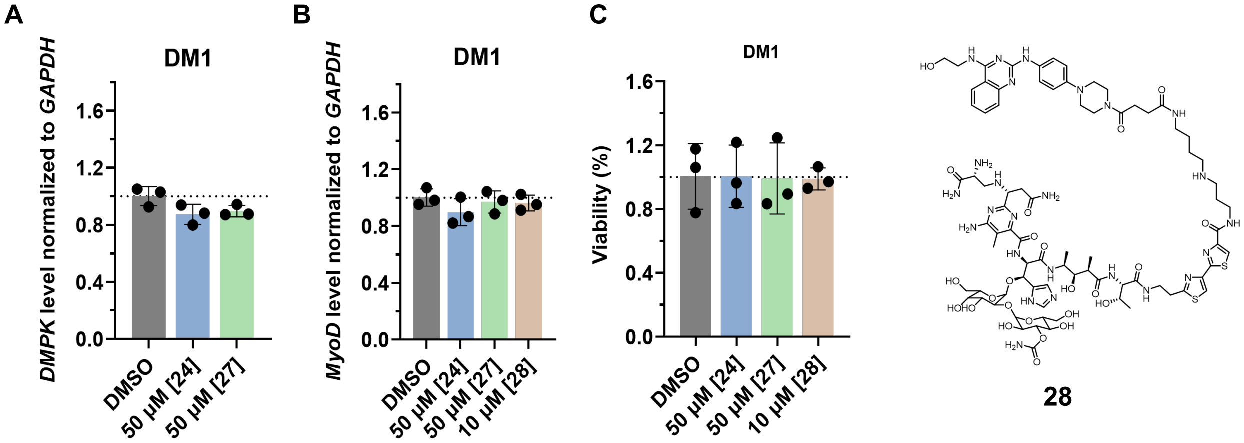

**Figure S17. Evaluation of *DMPK* and *MyoD* transcript levels in DM1 myoblasts after compound treatment.** (A) Effect of 50 μM of **24** or **27** on *DMPK* transcript levels upon treatment of DM1 patient-derived myotubes, as determined by RT-qPCR (normalized to *GAPDH*; n = 3 biological replicates). (B) Effect of **24** (50 μM), **27** (50 μM), or **28** (10 μM) on *MyoD* transcript levels upon treatment of DM1 patient-derived myotubes, as determined by RT-qPCR (normalized to *GAPDH*; n = 3 biological replicates). (C) Effect of **24** (50 μM), **27** (50 μM), or **28** (10 μM) on cell viability upon treatment of DM1 patient-derived myotubes (n = 3 biological replicates).

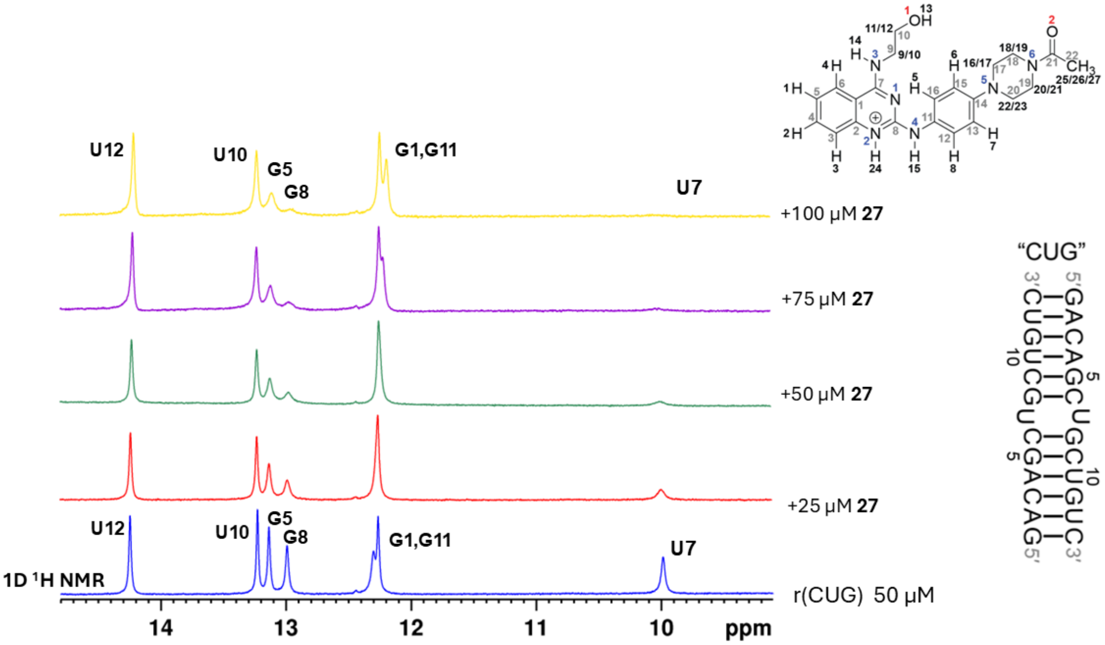

**Figure S18. Concentration-dependent 1D $^1H$ imino proton NMR titration of r(CUG) RNA with 27**. Representative 1D $^1H$ imino proton spectra of the r(CUG) duplex model upon addition of **27**. Increasing concentrations of **27** (25–100 μM) were titrated into 50 μM of the r(CUG) duplex model, and imino proton spectra were monitored at 5 °C. Progressive chemical shift perturbations and exchange broadening were observed for resonances assigned to the U/U internal loop (U10 and U12) and the neighboring closing G–C base pairs (G5, G8, and G1/G11), whereas more distant resonances, including U7, remain largely unaffected throughout the titration. The localized nature of these perturbations indicates that **27** selectively recognizes the U/U internal loop without inducing global unfolding of the RNA hairpin.

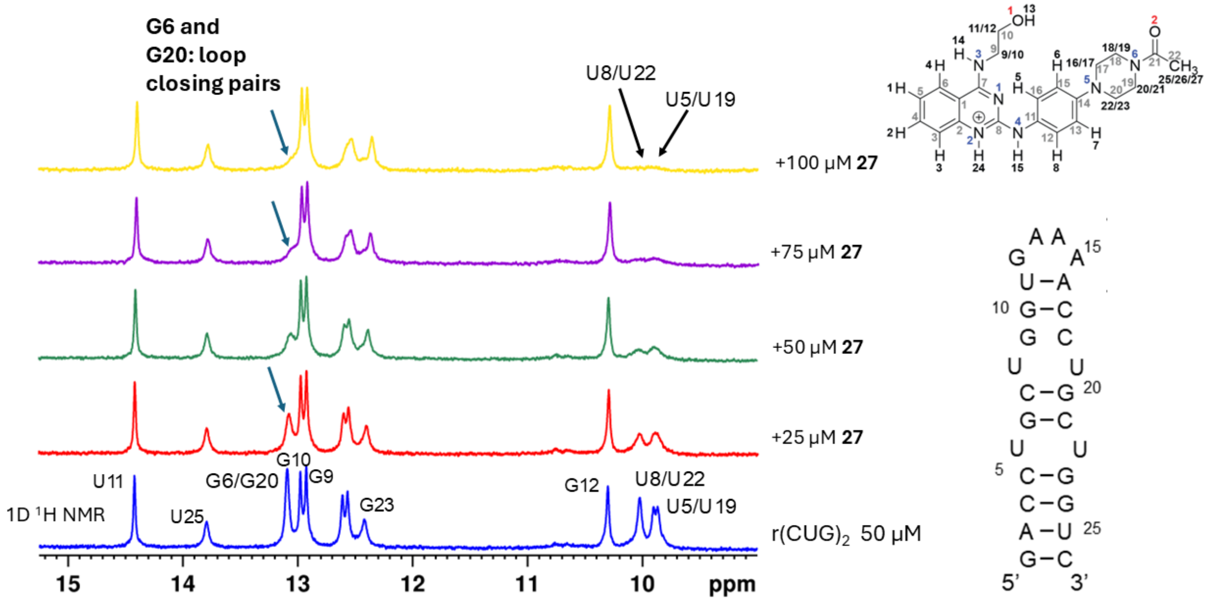

**Figure S19. Compound 27 selectively perturbs the U/U internal loop of r(CUG)$_4$ RNA.** Representative 1D $^1$H imino proton spectra of r(CUG)$_4$ upon addition of **27**. Concentration-dependent 1D $^1$H imino proton NMR titration of r(CUG)$_4$ RNA with **27**. Increasing concentrations of **27** (25–100 μM) were titrated into 50 μM r(CUG)$_4$ RNA, and imino proton resonances were monitored at 5 °C. Progressive exchange broadening and attenuation of the imino resonances arising from the U/U internal loop (blue arrows) were observed with increasing ligand concentration, consistent with direct engagement of the internal loop and intermediate exchange on the NMR timescale. In contrast, resonances corresponding to the more distal Watson–Crick base pairs remain largely unchanged throughout the titration, indicating that **27** induces localized structural perturbations without disrupting the overall RNA secondary structure.

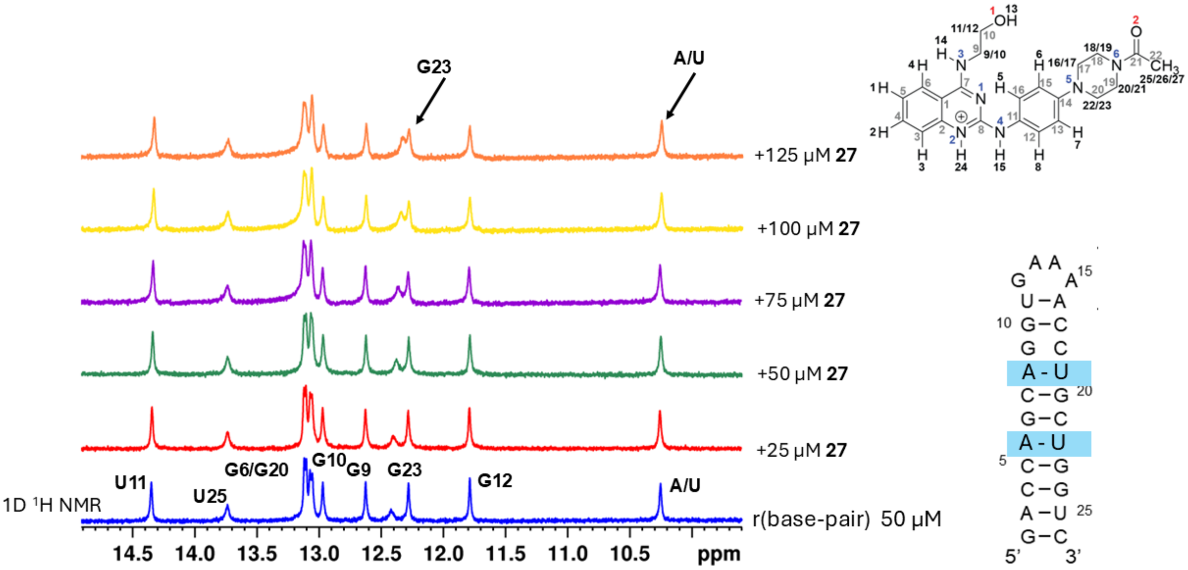

**Figure S20. Compound 27 does not appreciably interact with a fully base-paired control RNA**. Representative 1D $^1H$ imino proton spectra of a fully paired RNA upon addition of **27**. Increasing concentrations of **27** (25–125 µM) produce negligible changes in the imino proton resonances, including those arising from the corresponding A–U base pairs highlighted in blue. No significant chemical shift perturbation, exchange broadening, or loss of signal intensity is observed throughout the titration, indicating that **27** does not measurably perturb the structure of the base-pair RNA.

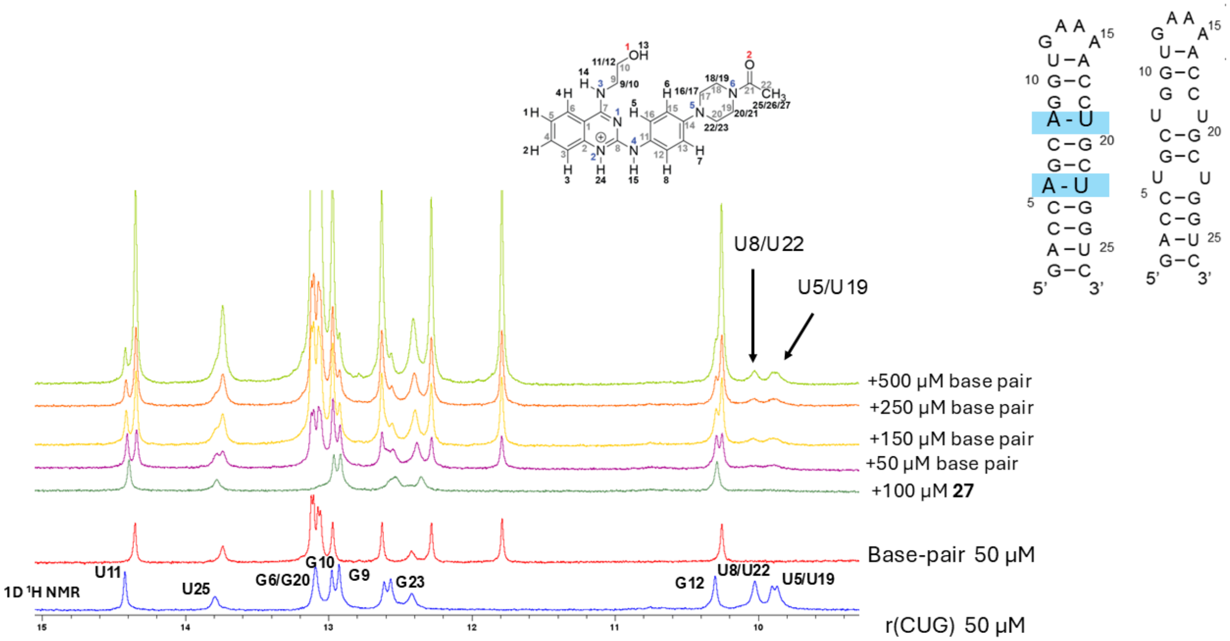

**Figure S21. Competition NMR experiment demonstrates selective recognition of $r(CUG)_4$ RNA by 27 over a fully base-paired RNA**. Representative 1D $^1H$ imino proton NMR spectra of $r(CUG)_4$ RNA (50 μM), recorded following addition of **27** (100 μM) and subsequent titration with increasing concentrations (50, 250, and 500 μM) of a fully base-paired RNA lacking U/U internal loops. The characteristic spectral perturbations induced by **27** on $r(CUG)_4$ were largely maintained despite the presence of up to a 10-fold excess of competing fully paired.

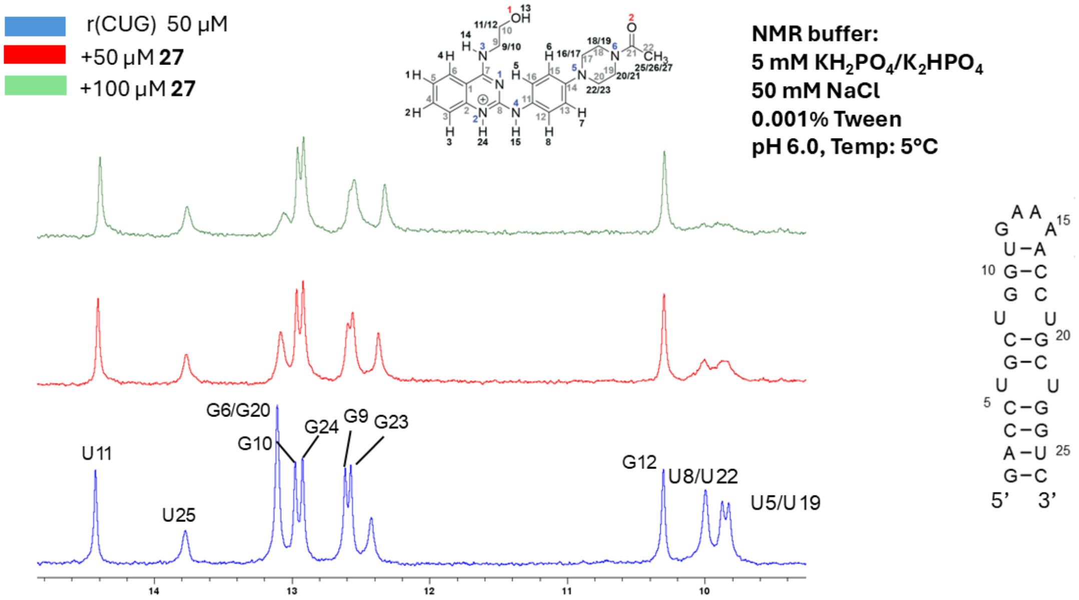

**Figure S22. Ligand-induced NMR perturbations are independent of detergent-mediated solubilization.** Representative 1D $^1H$ imino proton NMR spectra of $r(CUG)_4$ (50 µM) alone and upon addition of **27** in the presence of 0.001% (v/v) Tween-20. Although Tween-20 improves the aqueous solubility of **27**, the characteristic exchange broadening of the U/U internal loop imino resonances is preserved, indicating that the observed spectral changes are intrinsic to ligand binding and are not a consequence of compound aggregation or nonspecific colloidal interactions.

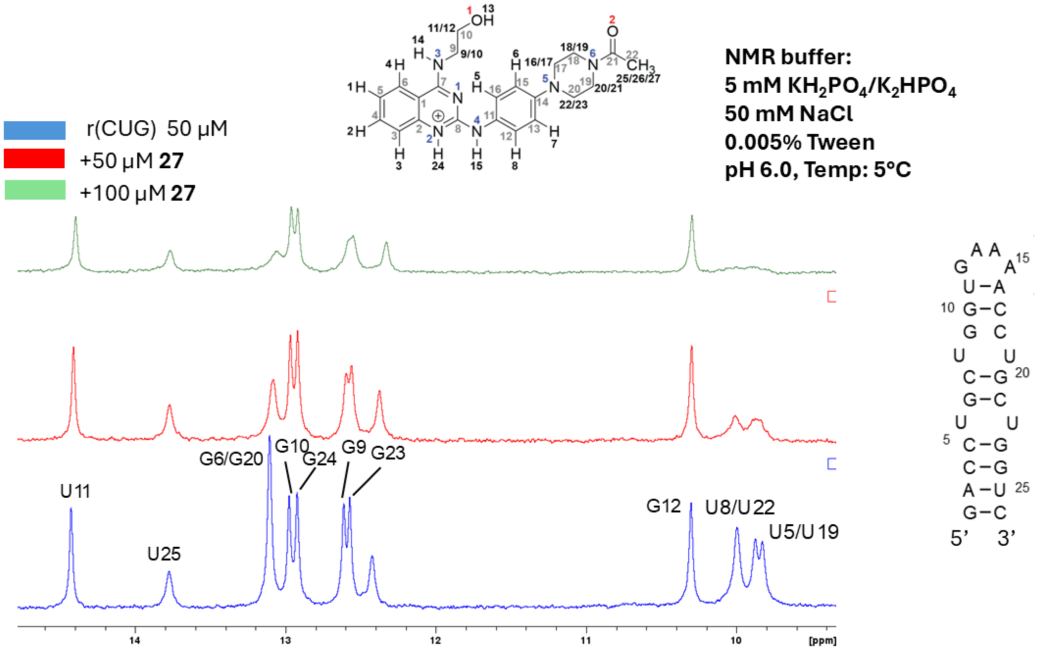

**Figure S23. Ligand-induced NMR perturbations are independent of detergent-mediated solubilization.** Representative 1D $^1H$ imino proton NMR spectra of $r(CUG)_4$ (50 µM) alone and upon addition of **27** in the presence of 0.005% (v/v) Tween-20. Although Tween-20 improves the aqueous solubility of **27**, the characteristic exchange broadening of the U/U internal loop imino resonances is preserved, indicating that the observed spectral changes are intrinsic to ligand binding and are not a consequence of compound aggregation or nonspecific colloidal interactions.

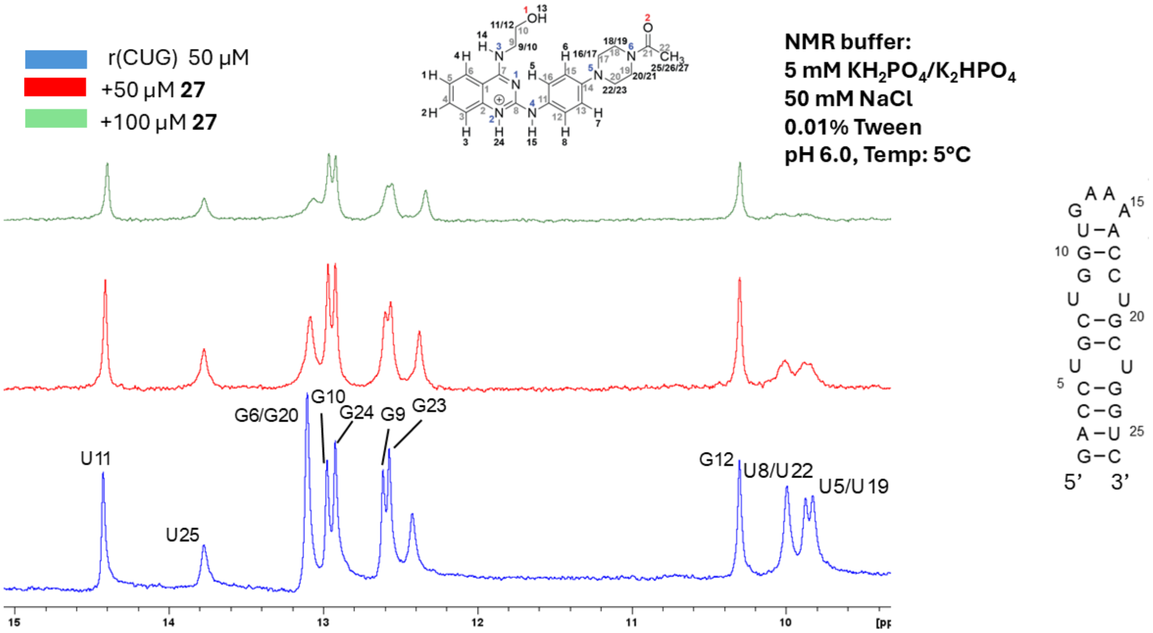

**Figure S24. Ligand-induced NMR perturbations are independent of detergent-mediated solubilization.** Representative 1D $^1H$ imino proton NMR spectra of $r(CUG)_4$ (50 µM) alone and upon addition of **27** in the presence of 0.01% (v/v) Tween-20. Although Tween-20 improves the aqueous solubility of compound **27**, the characteristic exchange broadening of the U/U internal loop imino resonances is preserved, indicating that the observed spectral changes are intrinsic to ligand binding and are not a consequence of compound aggregation or nonspecific colloidal interactions.

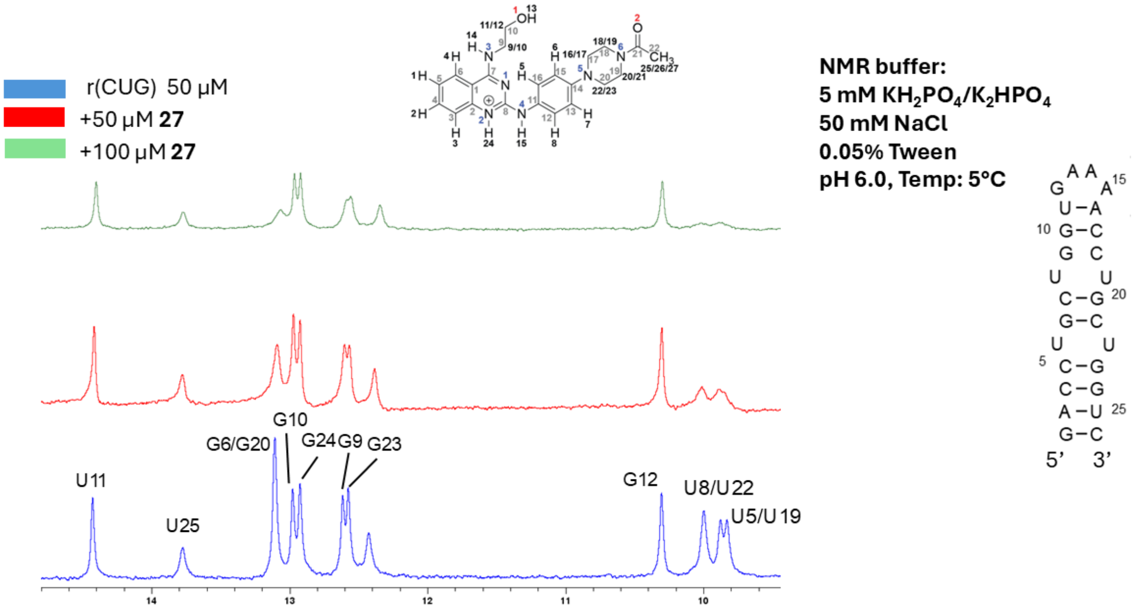

**Figure S25. Ligand-induced NMR perturbations are independent of detergent-mediated solubilization.** Representative 1D $^1H$ imino proton NMR spectra of $r(CUG)_4$ (50 µM) alone and upon addition of **27** in the presence of 0.05% (v/v) Tween-20. Although Tween-20 improves the aqueous solubility of compound **27**, the characteristic exchange broadening of the U/U internal loop imino resonances is preserved, indicating that the observed spectral changes are intrinsic to ligand binding and are not a consequence of compound aggregation or nonspecific colloidal interactions.

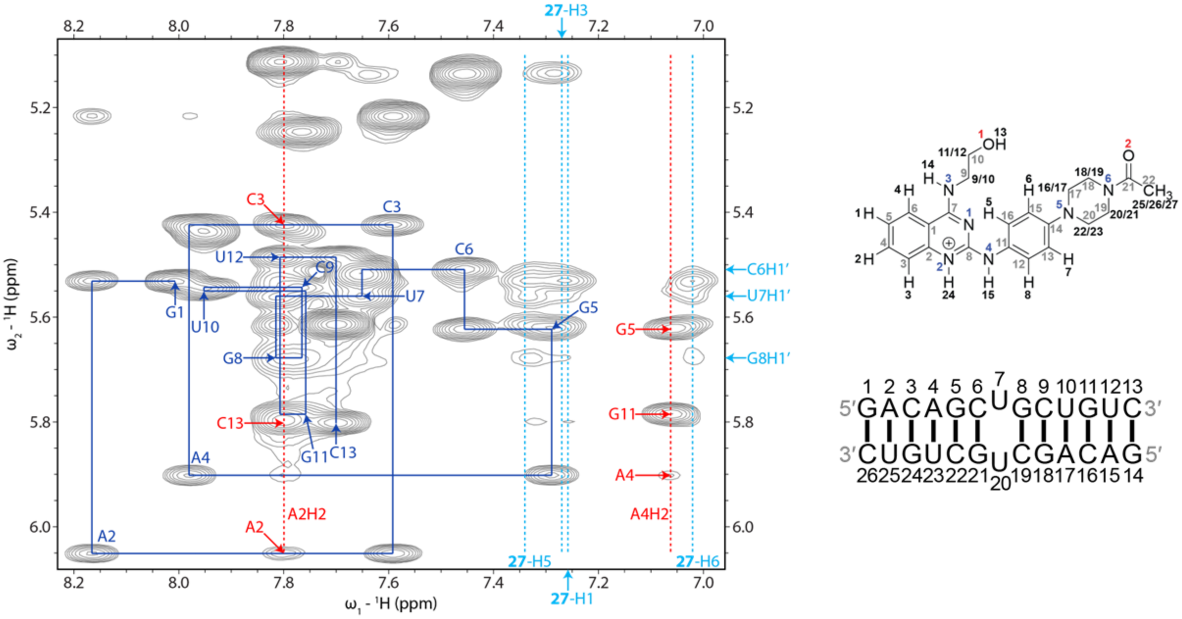

**Figure S26. H6/H8-H1′ region of a 2D $^1H$ NOESY NMR spectrum of r(CUG) duplex-27 complex.** A sequential H6/H8-H1′ walk through all residues is depicted with a blue line. Blue labels correspond to H6/H8-H1′ NOEs. Adenine H2 resonances are shown with red dashed lines and labels. Compound **27** resonances and the H1′ and H5 resonances of RNA residues to which they have NOEs are shown with light blue dashed lines and labels. Intraresidue H6/8-H1′ NOEs of RNA are only labeled with their residues. In the chemical structure of **27**, the numbering scheme used in NMR spectra and structural modeling is shown. Black numbers correspond to hydrogens, gray numbers to carbons, red numbers to oxygens, and blue numbers to nitrogens. The spectrum was acquired at 35 °C with 400 ms mixing time.

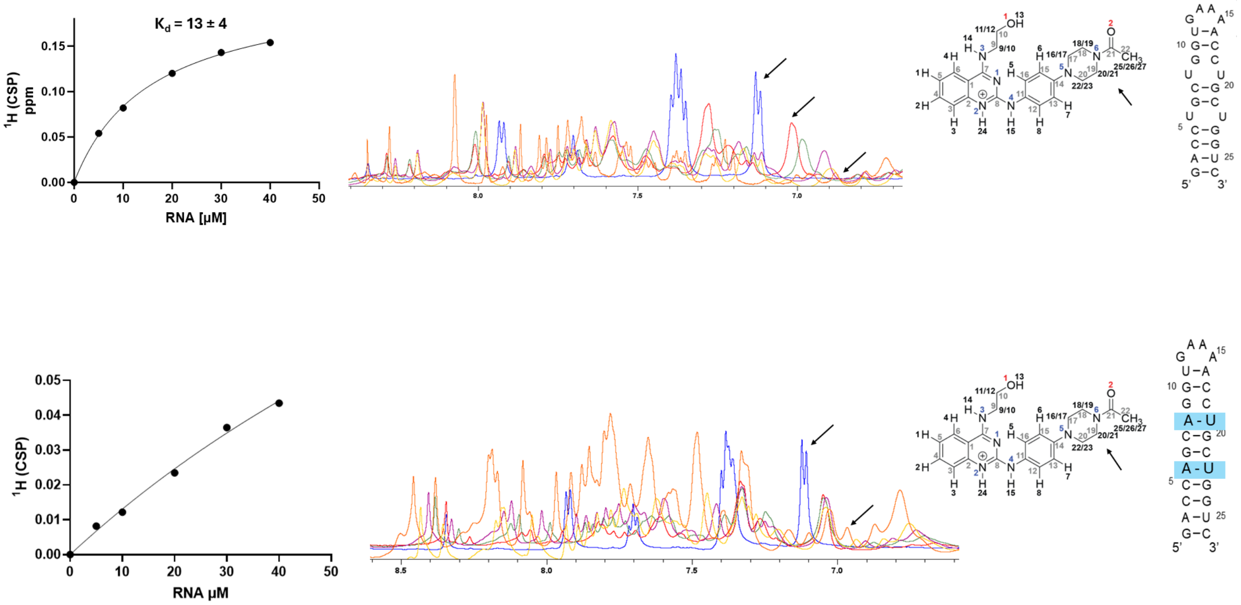

**Figure S27. NMR-based $K_d$ measurement of 27 binding to $r(CUG)_4$ RNA**. (A) Representative 1D $^1H$ spectra of **27** upon addition of $r(CUG)_4$, where RNA-induced chemical shift perturbation of proton H9 was monitored. Fitting the resulting binding isotherm to a one-site binding model yielded a $K_d$ of 13 ±4 µM, demonstrating substantially improved affinity relative to the parent scaffold, **6**. (B) Representative 1D $^1H$ spectra of **27** upon addition of a fully base paired RNA where the tandem U/U internal loops were replaced by Watson–Crick A–U base pairs (highlighted in blue). The same proton in **27** monitored as in panel A. Only weak, non-saturating chemical shift perturbations were observed over the concentration range examined, precluding reliable determination of a dissociation constant and demonstrating that binding of **27** depends on the presence of the disease-associated U/U internal loops rather than non-specific interactions.

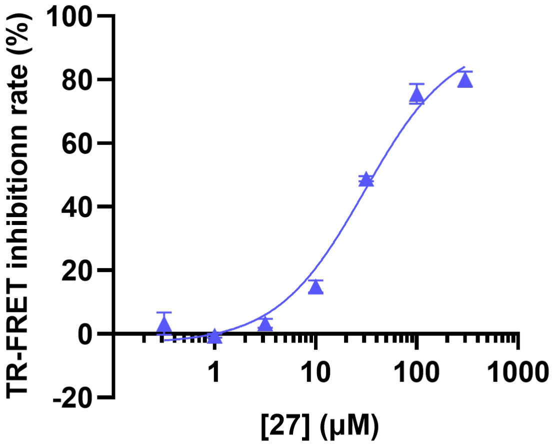

**Figure S28**. **Dose-dependent disruption of r(CUG)$_{12}$-MBNL1 complex in vitro by 27.** Dose dependent inhibition of the r(CUG)$_{12}$-MBNL1 complex by **27** (0.3 - 300 µM) were tested. The percent disruption of the r(CUG)$_{12}$-MBNL1 complex was calculated relative to untreated controls and samples lacking MBNL1. Data are reported as mean ± SD from three independent replicates.

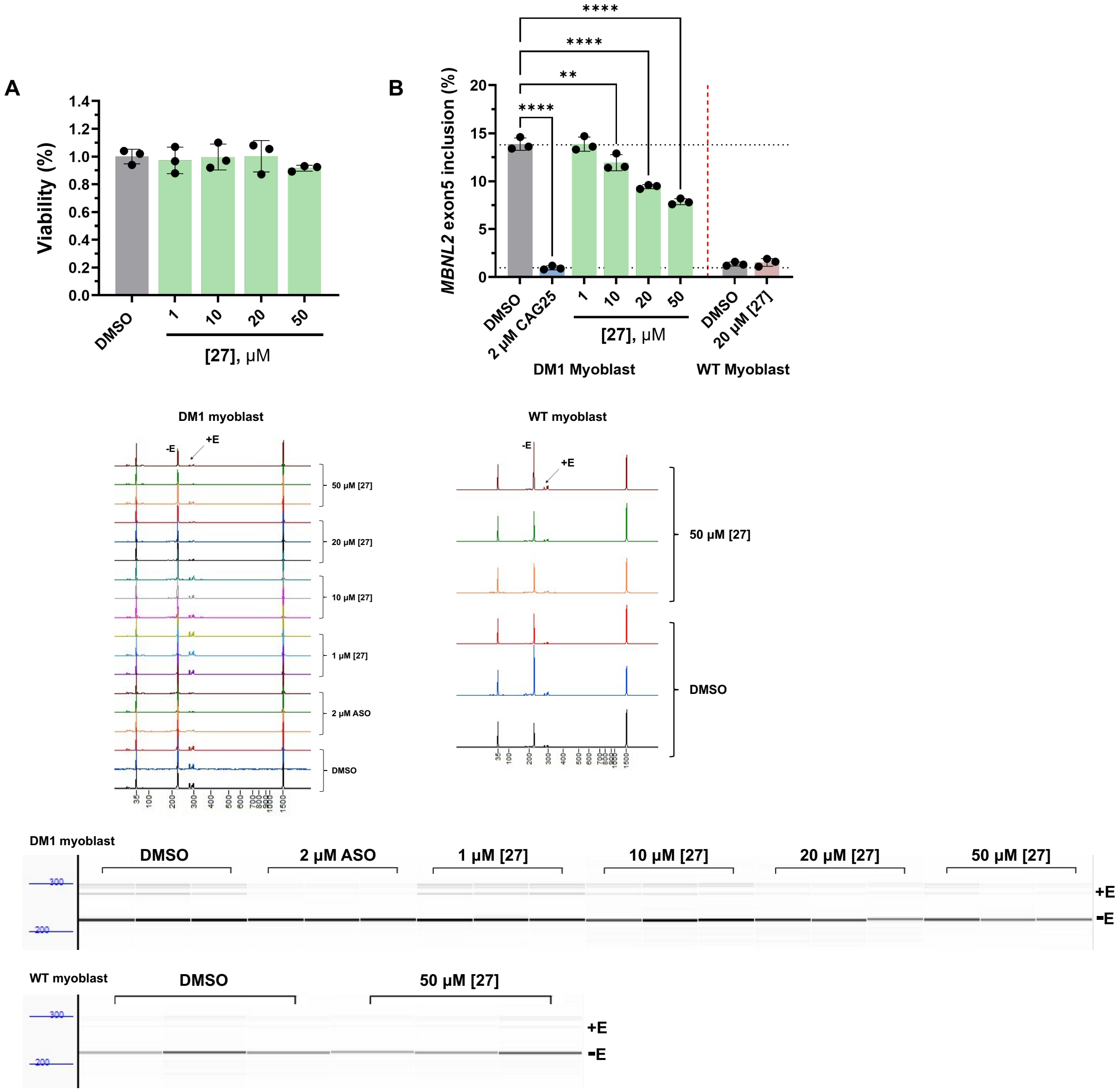

**Figure S29. Effect of 27 on viability and *MBNL2* exon 5 alternative splicing in DM1 patient-derived myotubes.** (A) Viability was measured using a luminescence-based ATP assay and normalized to the DMSO-treated control. Data are reported as the mean ± standard deviation (n = 3 biological replicates) (B) Representative fragment analyzer electropherograms and pseudogels to assess *MBNL2* exon 5 splicing, measured by end-point RT-PCR. DM1 patient-derived myoblast was treated with 1, 10, 20 and 50 µM of **27**. Exon 5 inclusion is indicated by “+E” while exclusion is indicated by “-E” (n = 3 biological replicates). Quantification is provided. Statistical significance was determined by student’s t-test with significance thresholds: **, $P < 0.01$.

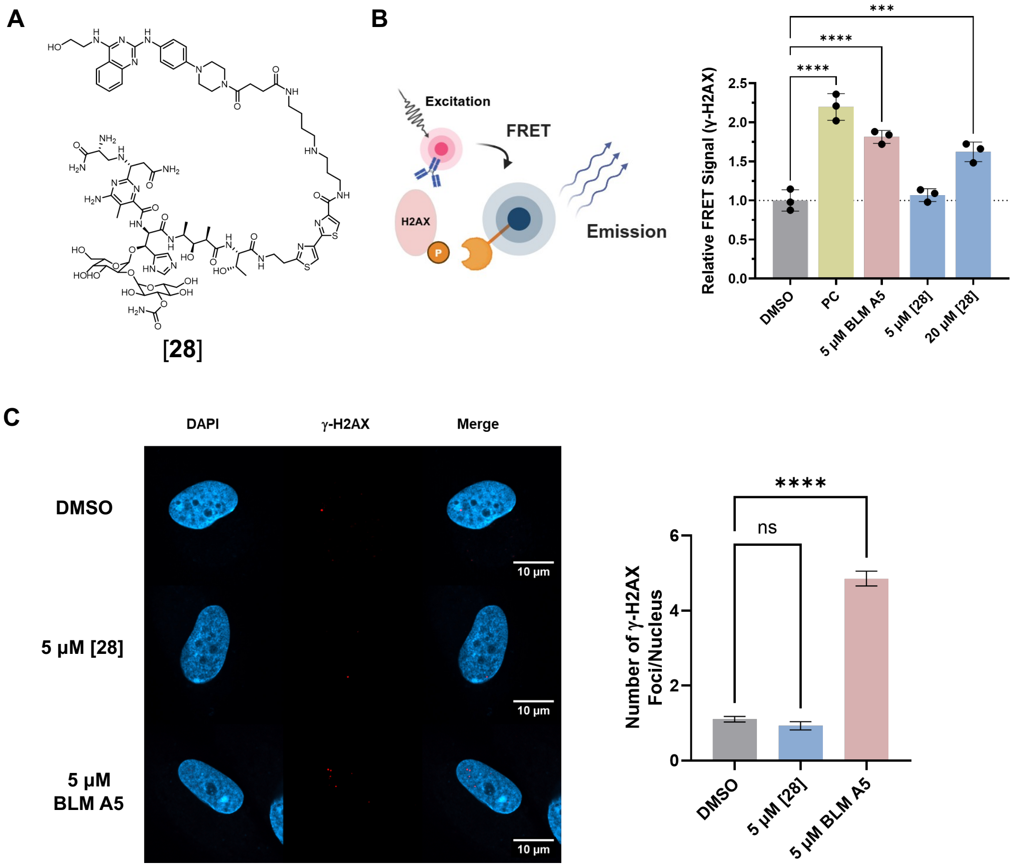

**Figure S30. Effect of 28 on g-H2AX, a marker of DNA damage, in $HeLa_{480}$ cells.** (A) Structure of compound **28**. (B) Left: schematic of the FRET-based assay to detect phosphorylated γ-H2AX in cell lysates. Right: Effects of **28**, the **27**-bleomycin A5 conjugate (5 and 10 µM), and bleomycin A5 (**BLM A5**; 5 µM) on γ-H2AX. A positive control lysate (PC) was included to validate assay performance (n = 3 biological replicates for all samples). (C) γ-H2AX immunostaining (red) and quantification thereof of $HeLa_{480}$ cells treated with vehicle (0.1% (v/v) DMSO), **28** (5 µM), or **BLM A5** (5 µM) to assess DNA damage (n = 3 biological replicates in which foci were quantified in 40 nuclei). DAPI staining (blue) was used to visualize nuclei. For all panels, data are reported as mean ± standard deviation, and statistical significance was determined by a One-way ANOVA with multiple comparisons: ***, $P < 0.001$; and ****, $P < 0.0001$, as compared to vehicle (0.1% (v/v) DMSO.

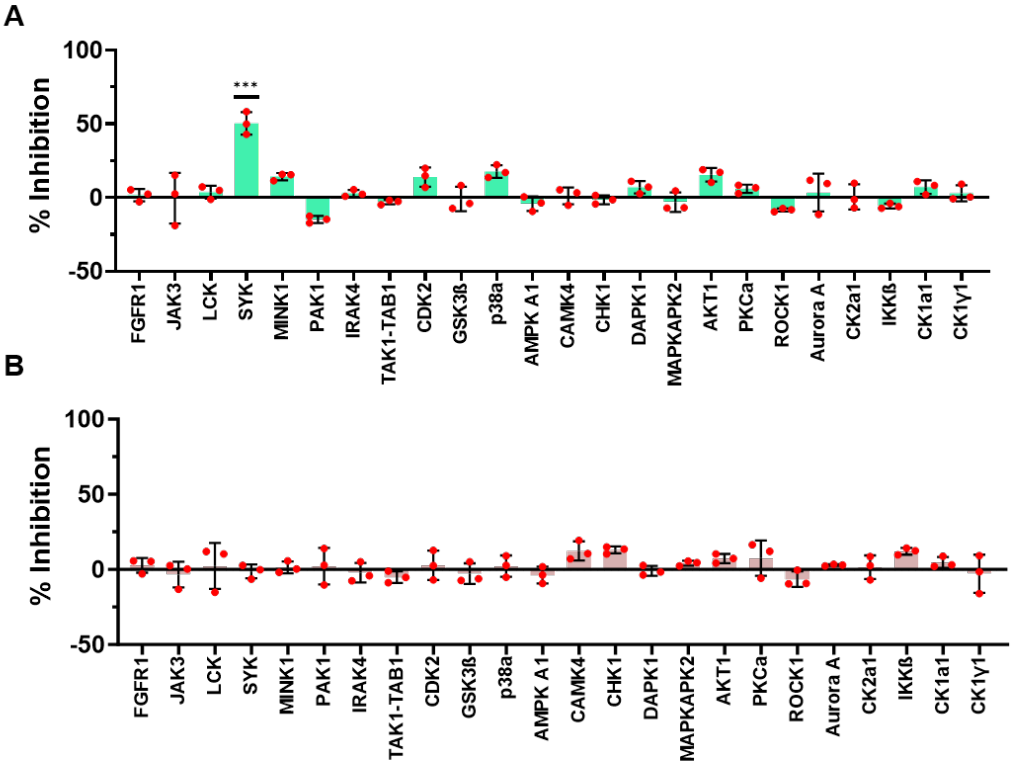

**Figure S31. Kinase inhibition profiling of 27 and 28.** (A) Rate of inhibition for a panel of kinases with 20 μM of **27.** (B) Rate of inhibition for a panel of kinases with 5 μM of **28**. For both panels, data are report as the mean ± SD of n = 3 independent replicates. Statistical significance was determined relative to vehicle-treated controls (0.1% (v/v) DMSO) using a two-tailed unpaired Student’s t-test; ***, $P < 0.001$.

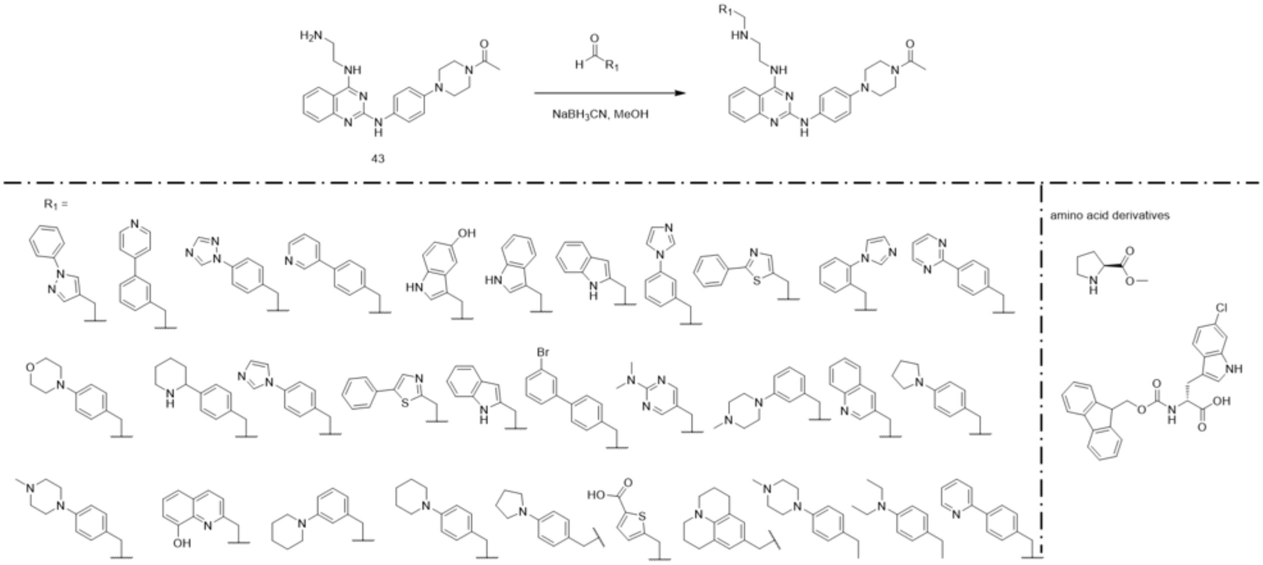

**Figure S32. High-throughput synthesis of analogs of 27 via conjugation of various aldehydes and amino acids.**

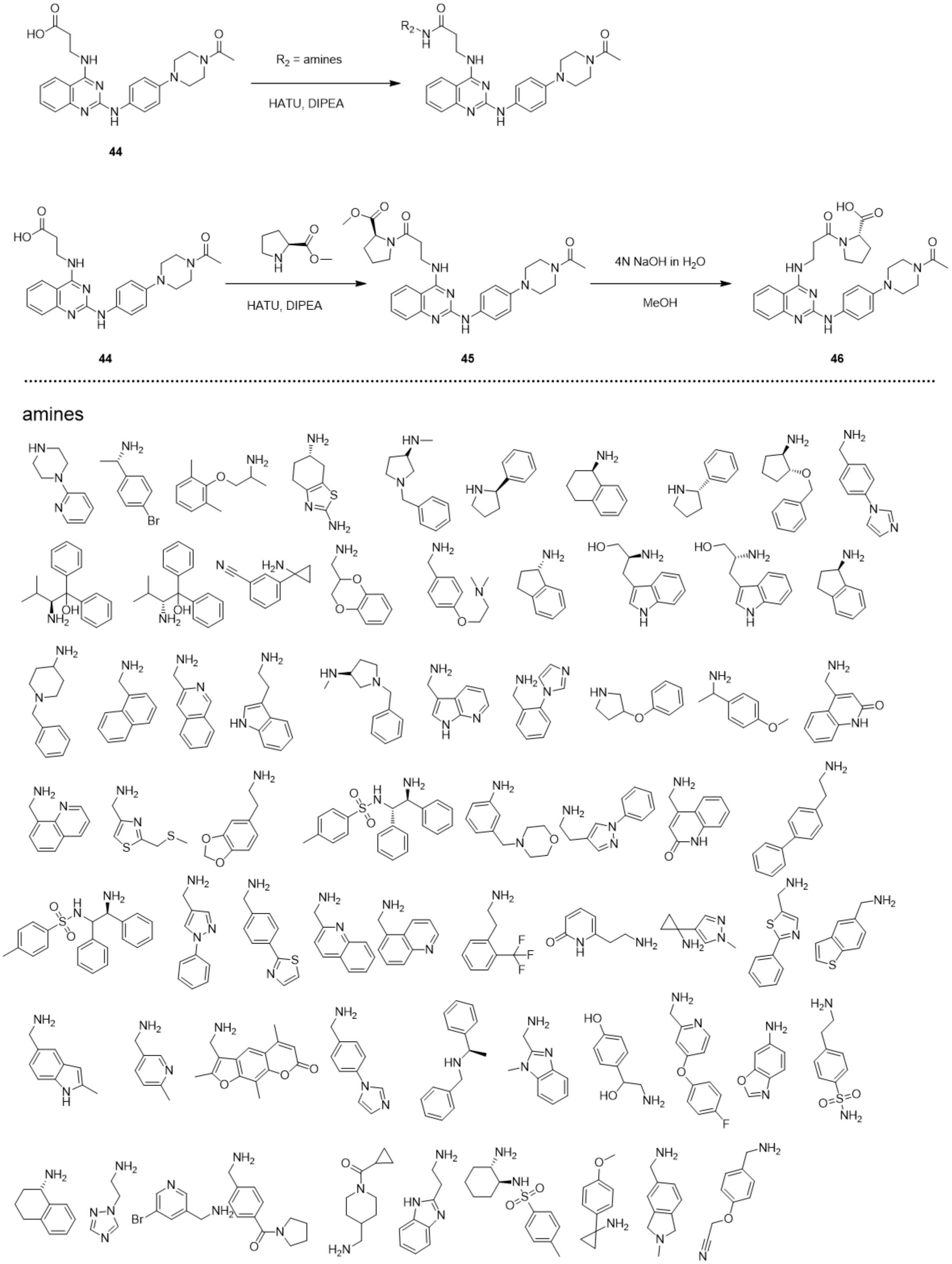

**Figure S33. High-throughput synthesis of analogs of 27 via conjugation of various amines.**

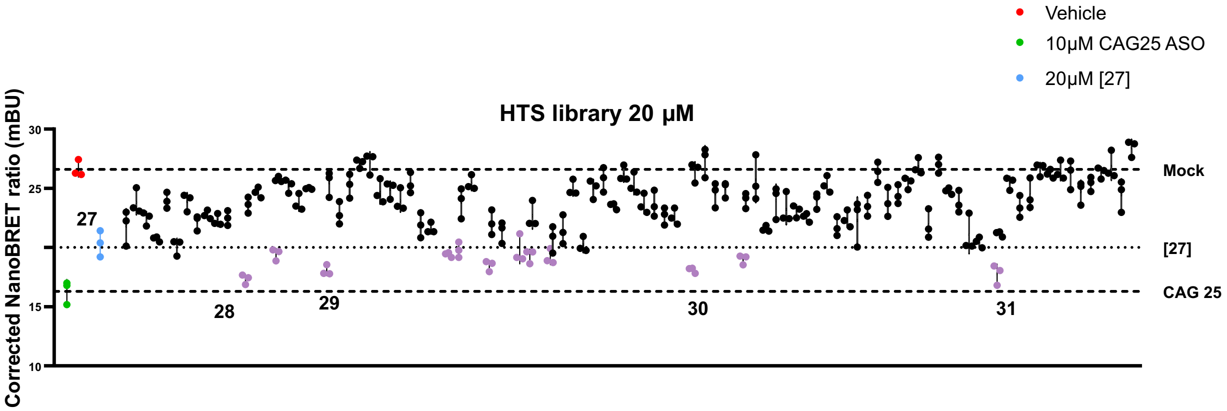

**Figure S34. Initial screening of the high-throughput synthesis library in the live-cell NanoBRET assay.** Small molecules were screened in biological triplicates in the $HeLa_{480}$ NanoBRET assay at a concentration of 20 µM to identify inhibitors of the $r(CUG)^{exp}$-MBNL1 complex. The corrected NanoBRET values (see Methods) are plotted for all screened compounds. Dashed lines indicate the activity of 20 µM of **27**, and compounds that are more potent than parent compound **27** are highlighted in purple. Mock-treated controls (red) and CAG25 Vivo-Morpholino-treated cells (green) are included for comparison.

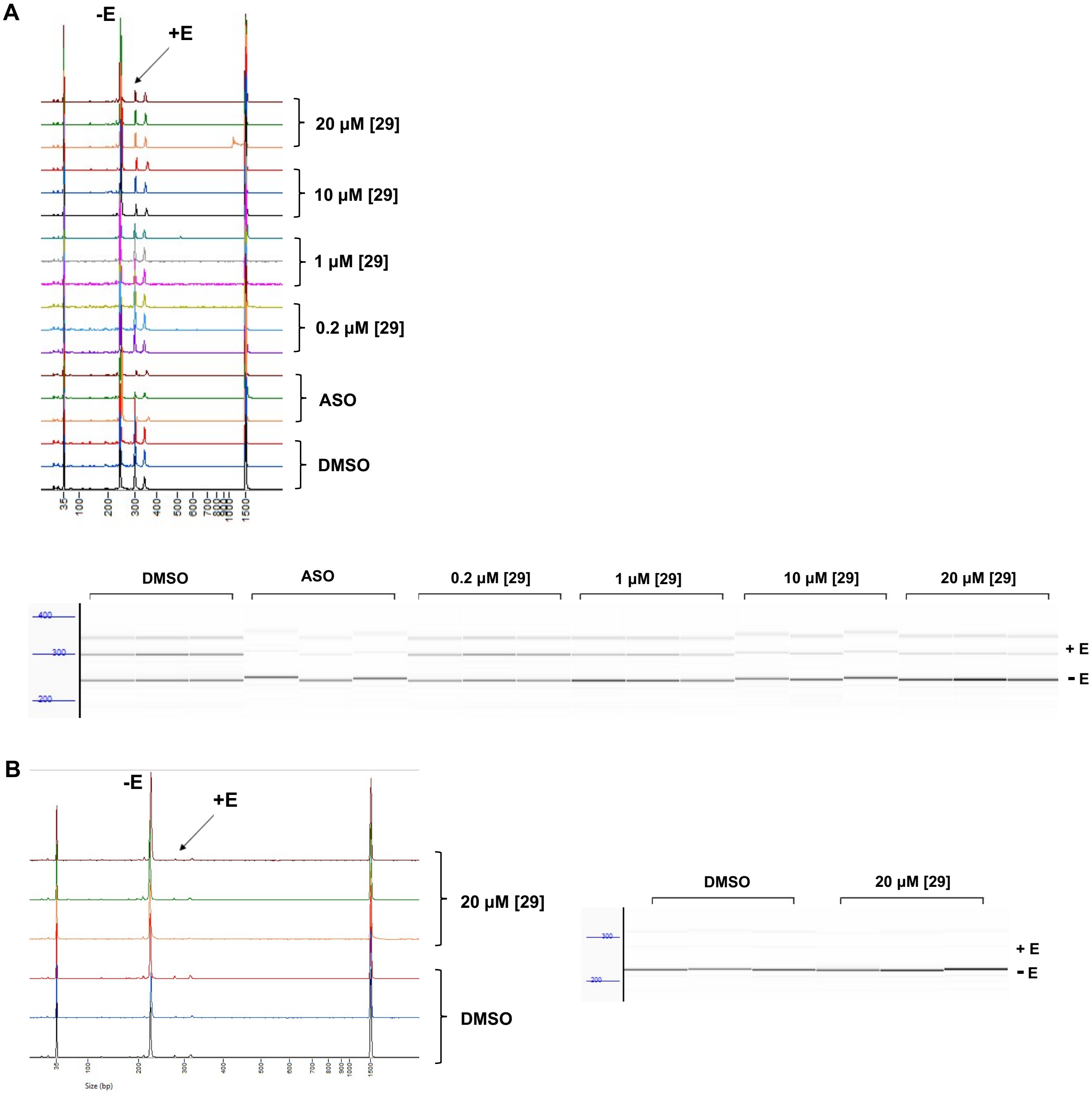

**Figure S35. Effect of 29 on *MBNL1* exon 5 alternative splicing in DM1 patient-derived and WT myoblasts.** (A) Representative electropherogram and pseudogel to assess the effect of **29** on *MBNL1* exon 5 alterative splicing in DM1 patient-derived myoblasts, as measured by end-point RT-PCR. DM1 patient-derived myoblasts were treated with 0.2, 1, 10, 20 µM of **29** (n = 3 biological replicates). The quantification of these data can be found in **Figure 4C**. (B) Representative electropherogram and pseudogel to assess the effect of **29** (20 µM) on *MBNL1* exon 5 alterative splicing in WT myoblasts, as measured by end-point RT-PCR (n = 3 biological replicates. The quantification of these data can be found in **Figure 4C**. For both panels, exon 5 inclusion is indicated by “+E” while exclusion is indicated by “-E”.

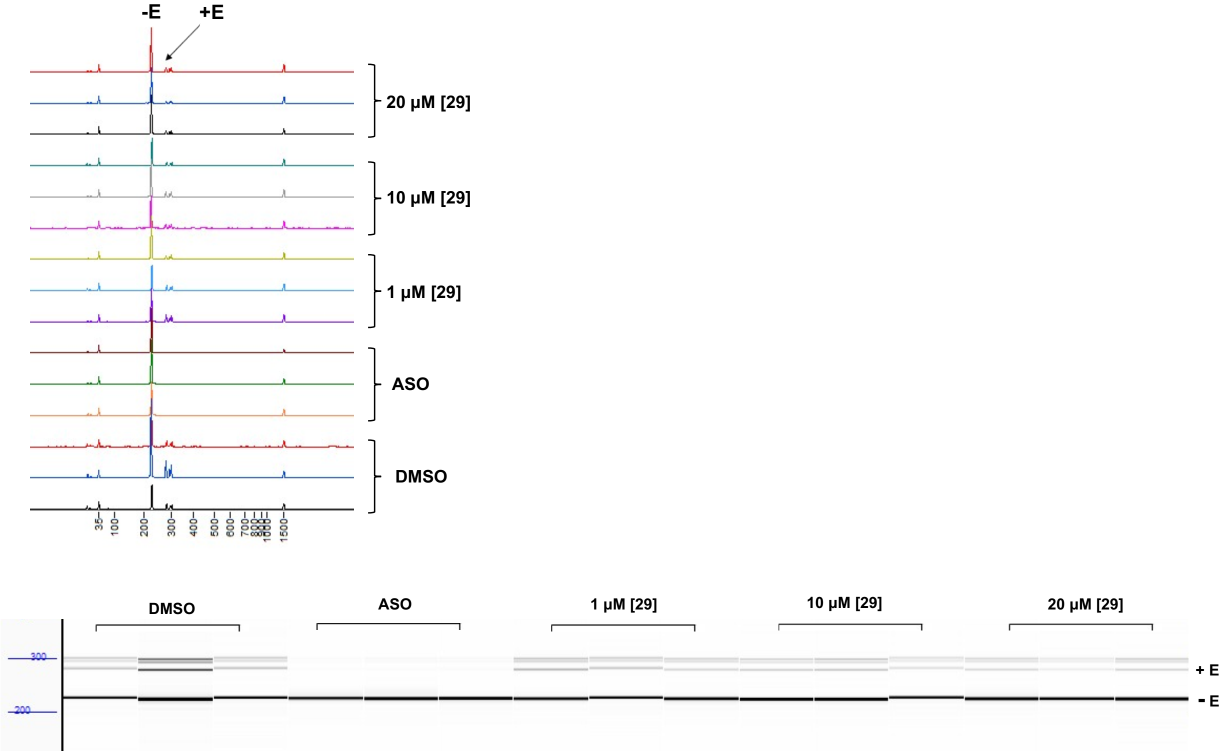

**Figure S36. Effect of 29 on *MBNL2* exon 5 alternative splicing in DM1 patient-derived myoblasts.** Representative electropherogram and pseudogel to assess the effect of **29** on *MBNL2* exon 5 alterative splicing in DM1 patient-derived myoblasts, as measured by end-point RT-PCR. DM1 patient-derived myoblasts were treated with 1, 10 and 20 µM (n = 3 biological replicates). The quantification of these data can be found in **Figure 4D**. Exon 5 inclusion is indicated by “+E” while exclusion is indicated by “-E”.

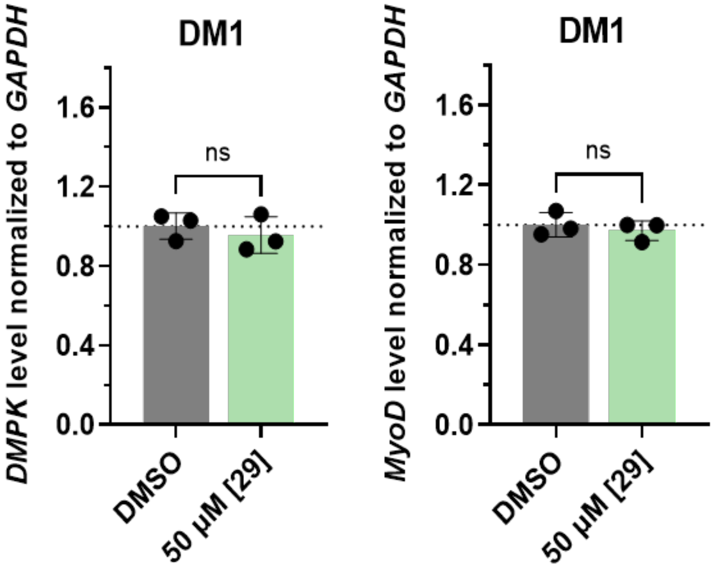

**Figure S37. Effect of 29 (50 µM) on *DMPK* and *MyoD* transcript abundance in DM1 myoblasts, as determined by RT-qPCR.**

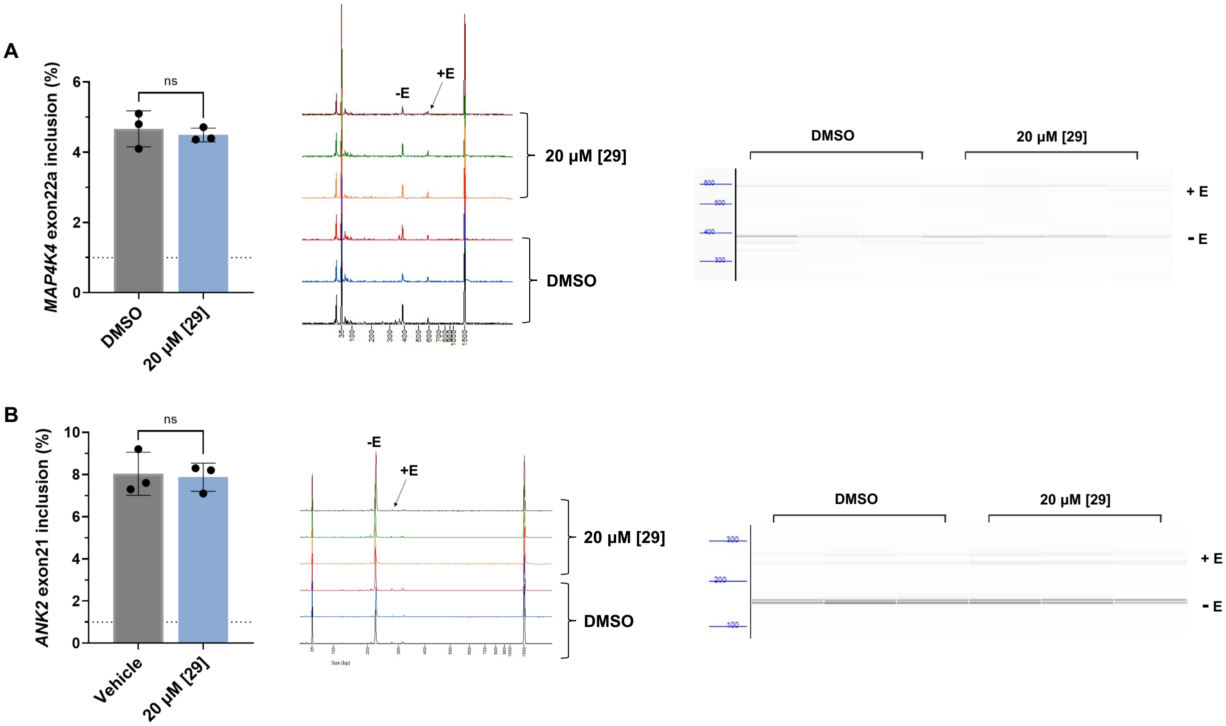

**Figure S38. Effect of 29 on MBNL1-independent splicing events in DM1 myoblasts.** (A) Representative electropherogram and pseudogel to assess the effect of **29** (20 µM) on NOVA-regulated *MAP4K4* exon 22a alterative splicing in DM1 patient-derived myoblasts, as measured by end-point RT-PCR (n = 3 biological replicates). Exon 22a inclusion is indicated by “+E” while exclusion is indicated by “-E”. The quantification of these data was provided. (B) Representative electropherogram and pseudogel to assess the effect of **29** (20 µM) on NOVA-regulated *ANK2* exon 21 alterative splicing in DM1 patient-derived myoblasts, as measured by end-point RT-PCR (n = 3 biological replicates) (n = 3 biological replicates). Exon 21 inclusion is indicated by “+E” while exclusion is indicated by “-E”. The quantification of these data was provided.

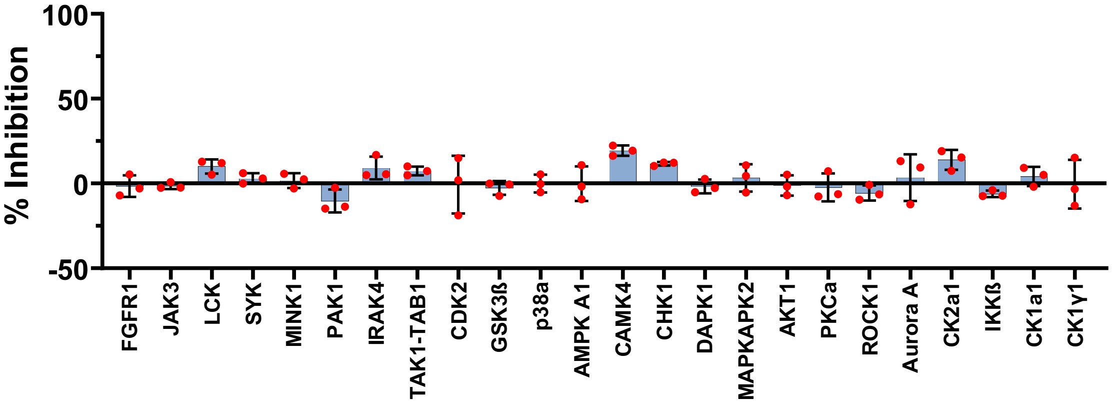

**Figure S39. Kinase inhibition profiling of 29.** Rate of inhibition for a panel of kinases with 20 µM of **29**. Data are report as the mean ± SD of n = 3 independent replicates.

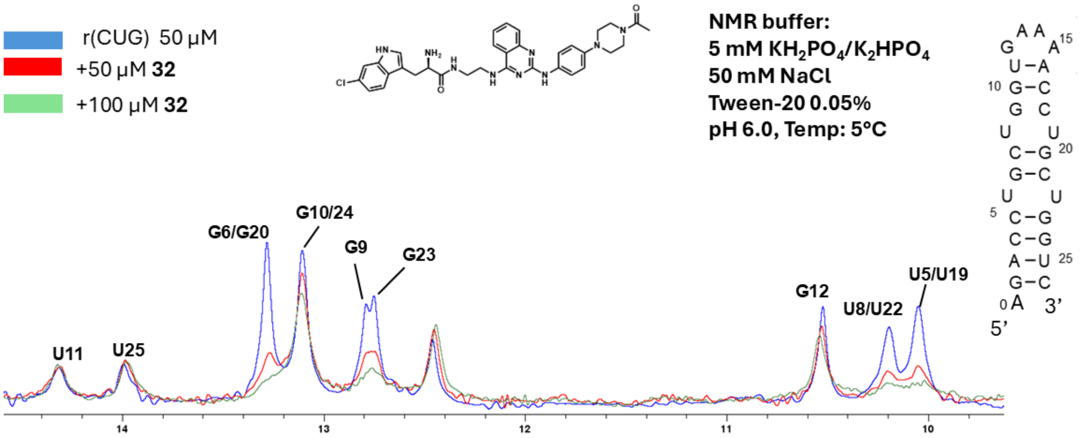

**Figure S40. Compound 29 binds the internal loops present in $r(CUG)_4$, as determined by NMR spectrometry.** Representative imino proton ($^1H$) NMR spectra of $r(CUG)_4$ (50 µM) in the absence and presence of **29** acquired in NMR buffer containing 5 mM $KH_2PO_4/K_2HPO_4$, pH 6.0, 50 mM NaCl, and 0.05% (v/v) Tween-20 at 5 °C. Addition of **29** induces selective line broadening and chemical shift perturbations of imino resonances surrounding the tandem U/U internal loops, particularly G9, G10/G24, G23, G12, U8/U22, and U5/U19, while more distal resonances are comparatively less affected.

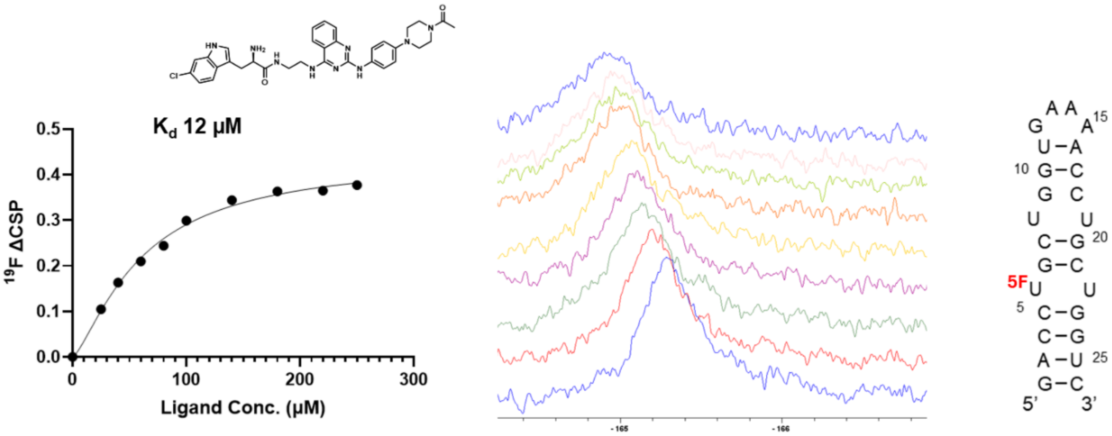

**Figure S41. Determination of the binding affinity of 29 for r(CUG)$_4$ by RNA-observed $^{19}F$ NMR spectrometry.** A fluorinated r(CUG)$_4$ RNA containing a single 5-fluorouridine (5FU) substitution (highlighted) was titrated with increasing concentrations of **29** while maintaining a constant RNA concentration. The concentration-dependent $^{19}F$ chemical shift perturbation (ΔCSP) of the fluorinated uridine was quantified and fitted to a one-site specific binding model with a Hill slope, yielding an apparent $K_d$ of $12 \pm 2$ µM. This RNA-observed $^{19}F$ NMR approach was employed because ligand-observed $^{1}H$ NMR titrations used for **6**, **24**, and **27** could not be used for **29** due to severe exchange broadening of the ligand resonances upon RNA binding. The selective response of the 5FU reporter demonstrates direct engagement of the tandem U/U internal loop by **29**.

### GENERAL SYNTHETIC METHODS

*Abbreviations.* DMF, *N*, *N*-dimethylformamide; Hex, hexanes; EtOH, ethanol; EtOAc, ethyl acetate; DMSO, dimethylsulfoxide; DCM, dichloromethane; *i*-PrOH, isopropanol; MeOH, methanol; TEA, triethylamine; TFA, trifluoroacetic acid; NBS, *N*-bromosuccinimide; DIPEA, diisopropylethylamine.

*Synthesis.* The 2,4-dichloquinazoline was purchased from Combi-blocks. Ethylenediamine, ethanolamine, 4-aminobenzonitrile, 3-aminobenzonitrile, and sulfur were purchased from Acros Organics. Succinic acid was purchased from Chem Impex. *N*, *N*-dimethylformamide (DMF, anhydrous) was purchased from EMD and used without further purification. Claricep S-series prepacked silica columns were purchased from Agela-Technologies.

*Purification.* Flash chromatography was carried out on the Biotage Isolera One automated flash chromatography system with prepacked Claricep S-series (40-60 µm); normal phase flash columns of various sizes were used. $^{1}H$ NMR and $^{13}C$ NMR spectra were collected on a Bruker 400 MHz and 600 MHz NMR spectrometer.

Preparative HPLC was performed using either (A) a Waters 1525 Binary HPLC pump equipped with a Waters 2487dual absorbance detector system and a Waters Sunfire C18 OBD 5 µm, 19 ´ 150 mm S-14 column. Absorbance was monitored at 254 and 345 nm. A linear gradient with a flowrate of 5 mL/min from 0-100% methanol in water with 0.1% (v/v) TFA over 100 min or (B) agilent 1260 Infinity II system equipped with Agilent 1260 Infinity II preparative binary pump, an Agilent VWD Infinity II dual absorbance detector system, a 1260 Infinity II preparative autosampler, an Agilent 1290 Infinity II fraction collector. Waters XBridge® C18 5 µm OBD, 19 ×150 mm column was used for separation of crude material. Absorbance was monitored at 254 nm and 220 nm. A linear gradient with a flow rate of 5 mL/min from 5 - 95% MeOH in water with 0.1% (v/v) FA was applied over 60 min Purity was assessed by analytical HPLC using a Waters Symmetry C18 5 µm,

4.6 ´ 150 mm column with a flow rate of 1 mL/min and a linear gradient from 0-100% methanol in water with 0.1% (v/v) TFA over 60 min. Absorbance was monitored at 254 and 220/345 nm

Low resolution mass spectrometry (MS) spectra were obtained with a LC-MS on Agilent 1260 Infinity II system equipped with 1260 Infinity II binary pump, 1260 Infinity II diode array detector (DAD), 1260 Infinity II Multisampler and 6130 Single Quadruple LC-MS (ESI). High resolution mass spectrometry was carried out using a LTQ Orbitrap hybris mass spectrometer with an electrospray ionization probe (Thermo Scientific, San Jose, CA) by direct infusion from pump syringe, to confirm the correct molar mass of the compounds.

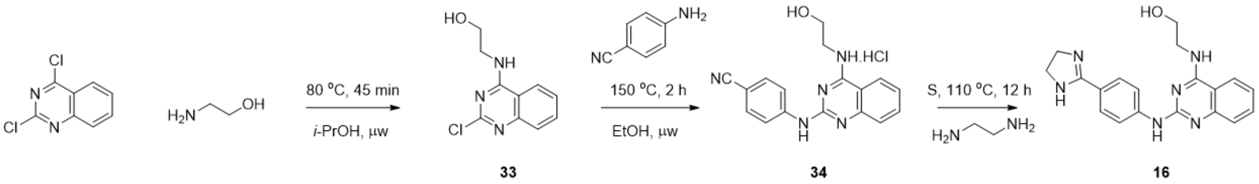

**Scheme 1: Synthesis of compound 16**

##### 2-((2-Chloroquinazolin-4-yl)amino)ethan-1-ol (33)

2,4-Dichloroquinazoline (0.5 g, 2.51 mmol, 1.0 eq) was dissolved in *i*-PrOH (15 mL) in a microwave vial. Ethanolamine (0.380 µL, 6.28 mmol, 2.5 eq) was added, and the reaction mixture was heated at 80 $^{o}C$ for 45 min. The product precipitated as a white colored powder which was filtered and dried under vacuum to afford the **33** as a white solid (0.38 g, 67.6%); $^{1}H$ NMR, ($CD_3OD$, 400 MHz): δ 8.10 (dd, $J_1$ = 8.0 Hz, $J_2$ = 4.0 Hz, 1H), 7.77 (t, $J$ = 12.0, 1H), 7.60 (d, $J$ = 8.0 Hz, 1H), 7.51 (t, $J$ = 8.0 Hz, 1H), 3.82 (t, $J$ = 8.0 Hz, 2H), 3.75 (t, $J$ = 8.0 Hz, 2H).

##### 2-((2-((4-(4,5-Dihydro-1*H*-imidazol-2-yl)phenyl)amino)quinazolin-4-yl)amino)ethan-1-ol (16)

Compound **33** (50 mg, 0.223 mmol, 1.0 eq) was dissolved in ethanol (2 mL), added to 4-aminobenzonitrile (32 mg, 0.268 mmol, 1.2 eq), and the reaction mixture was heated in microwave for 2 h. After the reaction was completed, **34** was precipitated as an HCl salt (63 mg, 82%); $^{1}H$ NMR (DMSO-$d_6$, 400 MHz): δ 10.60 (bds, 1H), 9.78 (bds, 1H), 8.38 (d, $J$ = 8.0 Hz, 1H), 7.87-7.84 (m, 5H), 7.61 (d, $J$ = 8.0 Hz, 1H), 7.51 (t, $J$ = 8.0 Hz, 1H), 3.72-3.68 (m, 4H). Compound **34** (0.030 g, 0.088 mmol) was dissolved in ethylenediamine (1 mL) and heated at 110 $^{o}C$ for 10 min. Sulfur (7 mg, 0.219 mmol) was added, and the reaction mixture was heated for 12 h. After cooling down the reaction, ether (5 mL) was added, which resulted in the formation of a white colored precipitate. The supernatant was removed, and the ether wash was repeated 2 more times. After drying under reduced pressure, the crude reaction mixture was purified by HPLC using method

(A) described in *Purification* above. Compound **16** was obtained as a white solid (16 mg, 40%); $^1H$ NMR (DMSO-$d_6$, 400 MHz): δ 10.35 (s, 2H), 8.28-8.30 (d, $J$ = 8.3, 1H), 8.01-8.03 (d, $J$ = 8.0, 2H), 7.93-7.95 (d, $J$ = 7.9, 2H), 7.80-7.84 (t, $J$ = 7.8, 1H), 7.55-7.57 (d, $J$ = 7.6, 1H), 7.44-7.47 (t, $J$ = 7.48, 1H), 4.0 (s, 4H), 3.71 (s, 4H).

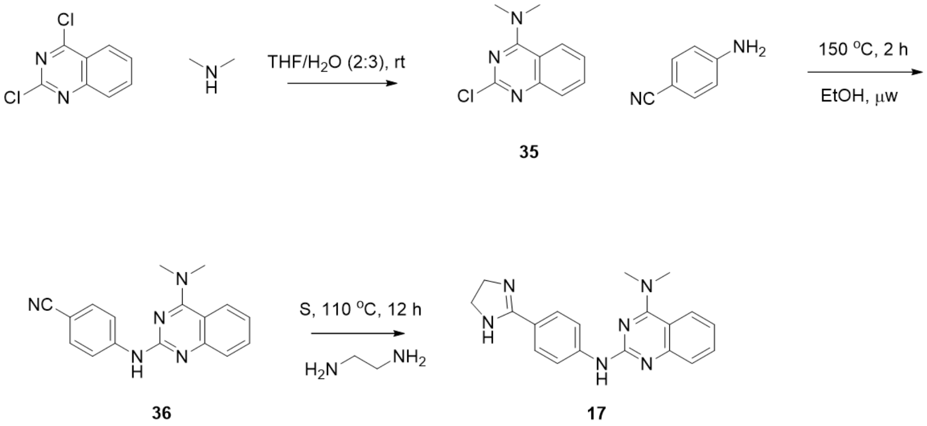

**Scheme 2: Synthesis of compound 17**

##### $N^2$-(4-(4,5-Dihydro-1*H*-imidazol-2-yl)phenyl)-$N^4$,$N^4$-dimethylquinazoline-2,4-diamine (17)

Dimethylamine (2 M solution in THF, 0.2 mL, 3 mmol, 3.0 eq) was added dropwise to a slurry of 2,4-dichloroquinazoline (0.2 g, 1.0 mmol, 1.0 eq) in THF (2 mL)/water (3 mL). The resulting mixture was stirred for 90 min at rt and then poured into water and extracted with EtOAc (3 × 15 mL). The combined extracts were dried ($MgSO_4$), filtered, dried and concentrated in vacuo, and purified by flash chromatography (hexanes/EtOAc) to afford the compound **35** as a white powder (0.2 g, 96%); $^1H$ NMR, ($CDCl_3$, 400 MHz): δ 8.02 (d, $J$ = 8.0 Hz, 1H), 7.78 (d, $J$ = 8.0 Hz, 1H), 7.70 (t, $J$ = 8.0 Hz, 1H), 7.39 (t, $J$ = 10.0 Hz, 1H), 3.42 (s, 6H).

Compound **35** (0.05 g, 0.241 mmol) was dissolved in ethanol (2 mL), 4-aminobenzonitrile (0.034 g, 0.289 mmol) was added, and the reaction mixture was heated in microwave for 2 h. After the reaction was completed, the compound precipitated out as a white solid to afford **36** (54 mg, 68.8%). $^1H$ NMR, ($CD_3OD$, 400 MHz) δ: 8.29 (d, $J$ = 12.0 Hz, 1H), 7.86 (t, $J$ = 8.0 Hz, 1H), 7.80 (s, 4H), 7.59 (d, $J$ = 12.0 Hz, 1H), 7.52 (t, $J$ = 8.0 Hz, 1H), 3.61 (s, 6H).

Compound **36** (30 mg, 0.104 mmol) was dissolved in ethylenediamine (1 mL) and heated at 110 °C for 10 min. Sulfur (8 mg, 0.259 mmol) was added, and the reaction mixture was heated for 12 h. After cooling down the reaction, ether (5 mL) was added, which resulted in the formation of a white colored precipitate. The supernatant was removed, and the ether wash was repeated two more times. After drying, reaction was purified by HPLC using method (A) described in *Purification* above. Compound **17** was obtained as a white colored solid (5 mg, 11%); $^1H$ NMR (DMSO-$d_6$, 400 MHz): δ 10.33 (s, 2H), 8.21 (d, $J$ = 8.0 Hz, 1H), 8.01 (d, $J$ = 8.0 Hz, 2H), 7.93 (d, $J$ = 12.0 Hz, 2H), 7.80 (t, $J$ = 6.0 Hz, 1H), 7.59 (d, $J$ = 8.0 Hz, 1H), 7.40 (t, $J$ = 8.0 Hz, 1H), 4.0 (s, 4H).

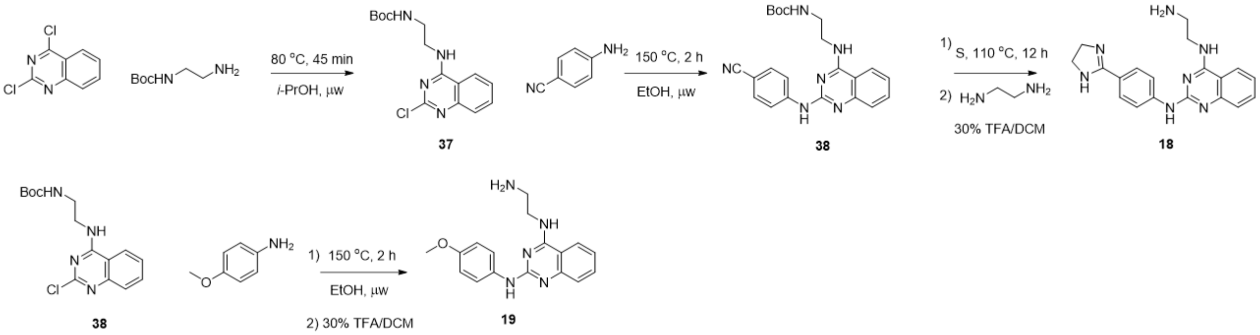

**Scheme 3: Syntheses of compound 18 and 19.**

##### *N*$^4$-(2-Aminoethyl)-*N*$^2$-(4-(4,5-dihydro-1*H*-imidazol-2-yl)phenyl)quinazoline-2,4-diamine (18)

2,4-Dichloroquinazoline (0.5 g, 2.51 mmol, 1.0 eq) was dissolved in *i*-PrOH (15 mL) in a microwave vial and then *tert*-Butyl (2-aminoethyl)carbamate (1.2 mL, 7.54 mmol, 3.0 eq) was added. The reaction mixture was heated at 80 °C for 45 min and then purified by flash chromatography using DCM/methanol solvent system. After purification, **37** was obtained as a pale yellow-colored semi solid (0.315 g, 39%); $^1H$ NMR ($CDCl_3$, 400 MHz) δ: 7.82 (d, $J$ = 8.0 Hz, 1H), 7.78-7.70 (m, 2H), 7.45 (t, $J$ = 6.0 Hz, 1H), 5.12 (t, $J$ = 6.0 Hz, 1H), 3.73-3.70 (m, 2H), 3.56-3.52 (m, 2H), 1.45 (s, 9H).

Compound **37** (0.05 g, 0.155 mmol) was dissolved in ethanol (2 mL), 4-aminobenzonitrile (0.037 g, 0.31 mmol) was added, and the reaction mixture was heated in microwave for 2 h. After the reaction was completed, the mixture was purified by flash chromatography using DCM/methanol solvent system to afford the compound **38** (0.022 mg, 35%); $^1H$ NMR ($CDCl_3$, 400 MHz) δ: 7.89 (d, $J$ = 12.0 Hz, 2H), 7.73 (d, $J$ = 8.0 Hz, 2H), 7.62-7.55 (m, 4H), 7.40 (s, 1H), 5.15 (t, $J$ = 6.0 Hz, 1H), 3.70-3.68 (m, 2H), 3.58-3.54 (m, 2H), 1.46 (s, 9H).

Compound **38** (0.022 g, 0.072 mmol) was dissolved in ethylenediamine (1 mL) and heated at 110 °C for 10 min. Sulfur (0.005 g, 0.144 mmol) was added, and the reaction mixture was heated for 12 h. After cooling down the reaction, ether (5 mL) was added, which resulted in the formation of a white colored precipitate. The supernatant was removed, and the ether wash was repeated two more times. After drying, the crude reaction mixture was subjected to deprotection using 30% (v/v) TFA in DCM. After reaction completion, the solvent was evaporated, and reaction was purified by HPLC using method (A) described in *Purification* above. Compound **18** was obtained as a white colored solid (0.035 g, 85%); $^1H$ NMR ($CD_3OD$, 400 MHz) δ: 8.16 (d, $J$ = 8.0 Hz, 1H), 7.99-7.92 (m, 4H), 7.88 (t, $J$ = 10.0 Hz, 1H), 7.65 (d, $J$ = 8.0 Hz, 1H), 7.52 (t, $J$ = 8.0 Hz, 1H), 4.11 (s, 4H), 4.02 (t, $J$ = 6.0 Hz, 2H), 3.36 (t, $J$ = 6.0 Hz, 2H).

##### *N*$^4$-(2-Aminoethyl)-*N*$^2$-(4-methoxyphenyl)quinazoline-2,4-diamine (19)

Compound **38** (0.05 g, 0.155 mmol, 1.0 eq) was dissolved in ethanol (2 mL), *p*-anisidine (0.029 g, 0.232 mmol, 1.5 eq) was added, and the reaction mixture was heated in microwave for 2 h. After evaporating the solvent, the crude reaction mixture was subjected to deprotection using 30% (v/v) TFA in DCM. After reaction completion, the solvent was evaporated, and reaction was purified by HPLC using method (A) described in *Purification* above to afford **19** (23 mg, 49%); $^1H$ NMR (DMSO-$d_6$, 400 MHz): δ 8.84 (s, 1H), 8.03 (d, $J$ = 8.0 Hz, 1H), 7.79 (d, $J$ = 8.0 Hz, 2H), 7.57 (t, $J$

= 8.0 Hz, 1H), 7.37 (d, *J* = 4.0 Hz, 1H), 7.15 (t, *J* = 8.0 Hz, 1H), 6.87 (d, *J* = 8.0 Hz, 2H), 3.72 (s, 3H), 3.64-3.61 (m, 2H), 3.02 (t, *J* = 6.0 Hz, 2H).

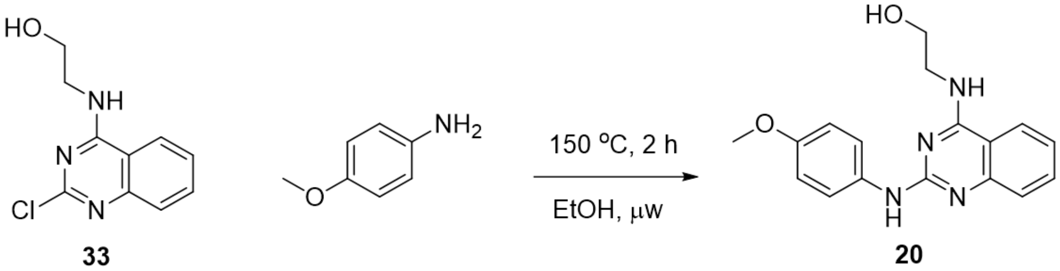

**Scheme 4: Synthesis of compound 20**

##### 2-((2-((4-Methoxyphenyl)amino)quinazolin-4-yl)amino)ethan-1-ol (20)

Compound **33** (0.035 g, 0.157 mmol, 1 eq) was dissolved in ethanol (2 mL), *p*-anisidine (0.029 g, 0.235 mmol, 1.5 eq) was added, and the reaction mixture was heated in microwave for 2 h. The product precipitated as a white colored powder which was filtered and dried under vacuum to afford **20** (0.042 g, 86.5%); $^1H$ NMR (DMSO-$d_6$, 400 MHz): δ 9.12 (s, 1H), 8.36 (s, 1H), 8.12 (d, *J* = 8.0 Hz, 1H), 7.73 (d, *J* = 8.0 Hz, 2H), 7.61 (t, *J* = 8.0 Hz, 1H), 7.40 (d, *J* = 8.0 Hz, 1H), 7.20 (t, *J* = 8.0 Hz, 1H), 6.89 (d, *J* = 8.0 Hz, 2H), 4.86 (s, 1H), 3.74 (s, 3H), 3.67 (t, *J* = 4.0 Hz, 2H), 3.63 (t, *J* = 4.0 Hz, 2H). $^{13}C$ NMR, (DMSO-$d_6$, 100 MHz) δ: 160.6, 156.4, 154.9, 134.0, 133.5, 123.9, 123.7, 122.3, 121.6, 114.4, 112.1, 59.8, 55.8, 43.6.

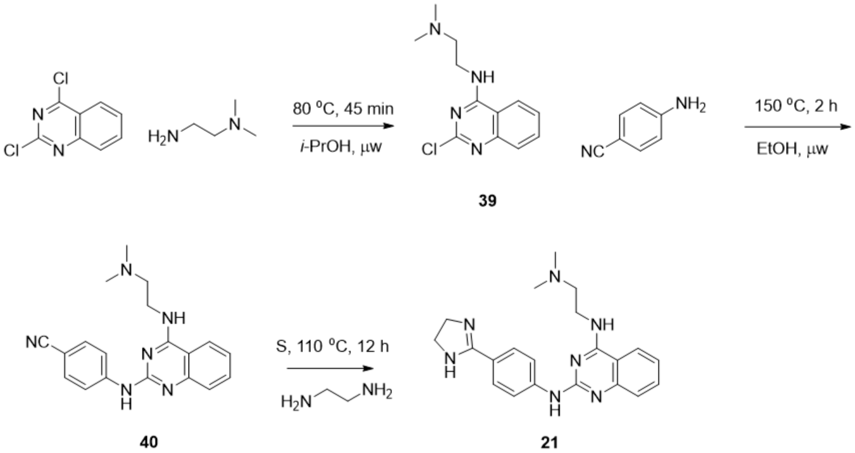

**Scheme 5: Synthesis of compound 21**

##### $N^2$-(4-(4,5-Dihydro-1*H*-imidazol-2-yl)phenyl)-$N^4$-(2-(dimethylamino)ethyl)quinazoline-2,4-diamine (21)

2,4-Dichloroquinazoline (0.2 g, 1.0 mmol, 1.0 eq) was dissolved in *i*-PrOH (15 mL) in a microwave vial. $N^1$,$N^1$-dimethylethane-1,2-diamine (0.11 mL, 1.0 mmol, 1.0 eq) was added, and the reaction mixture was heated at 80 °C for 45 min. The reaction mixture was purified by flash chromatography using DCM/methanol solvent system. After purification, **39** was obtained as a pale yellow-colored solid (0.315 g, 39%); $^1H$ NMR, ($CD_3OD$, 400 MHz): δ 8.20 (d, *J* = 12.0 Hz,

1H), 7.84 (t, *J* = 8.0 Hz, 1H), 7.66 (d, *J* = 8.0 Hz, 1H), 7.58 (t, *J* = 8.0 Hz, 1H), 4.01 (t, *J* = 6.0 Hz, 2H), 3.45 (t, *J* = 6.0 Hz, 2H), 2.99 (s, 6H).

Compound **39** (0.03 g, 0.120 mmol) was dissolved in ethanol (2 mL), 4-aminobenzonitrile (0.021 g, 0.18 mmol) was added, and the reaction mixture was heated in microwave for 2 h. After the reaction was completed, the compound precipitated to afford **40** (0.022 g, 35%) $^1H$ NMR, ($CD_3OD$, 400 MHz): δ 8.21 (d, *J* = 8.0 Hz, 1H), 7.94 (d, *J* = 8.0 Hz, 2H, 7.78 (t, *J* = 8.0 Hz, 1H), 7.75 (d, *J* = 8.0 Hz, 2H), 7.60 (d, *J* = 8.0 Hz, 1H), 7.43 (t, *J* = 8.0 Hz, 1H), 4.08 (t, *J* = 6.0 Hz, 2H), 3.57 (t, *J* = 6.0 Hz, 2H), 2.96 (s, 6H).

Compound **40** (0.031 g, 0.093 mmol, 1.0 eq) was dissolved in ethylenediamine (1 mL) and heated at 110 $^oC$ for 10 min. Sulfur (0.006 g, 0.186 mmol, 2.0 eq) was added, and the reaction mixture was heated for 12 h. After cooling down the reaction, ether (5 mL) was added, which resulted in the formation of a white colored precipitate. The supernatant was removed, and the ether wash was repeated two more times. After drying, the product was purified by HPLC using method (A) described in *Purification* above. Compound **21** was obtained as a white colored solid (0.035 g, 85%) $^1H$ NMR, (DMSO $d_6$, 400 MHz): δ 8.14 (d, *J* = 8.0 Hz, 1H), 7.95 (d, *J* = 8.0 Hz, 4H), 7.89 (t, *J* = 8.0 Hz, 1H), 7.65 (d, *J* = 8.0 Hz, 1H), 7.53 (t, *J* = 8.0 Hz, 1H), 4.13-4.11 (m, 6H), 3.52 (t, *J* = 6.0 Hz, 2H), 2.92 (s, 6H).

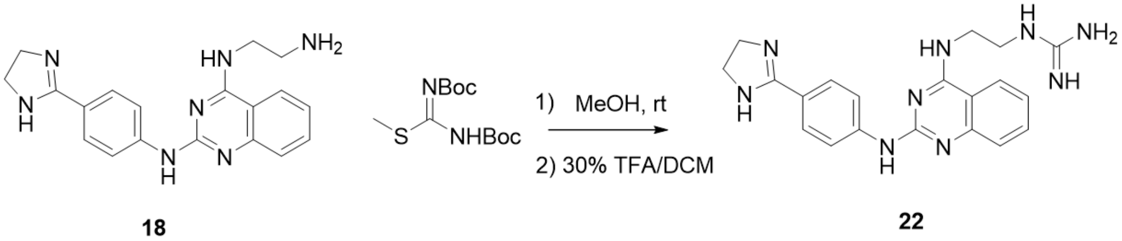

**Scheme 6: Synthesis of compound 22**

##### 1-(2-((2-((4-(4,5-Dihydro-1*H*-imidazol-2-yl)phenyl)amino)quinazolin-4-yl)amino)ethyl)guanidine (22)

Compound **18** (20 mg, 0.058 mmol, 1.0 eq) and 1,3-bis(tert-butoxycarbonyl)-2-methyl-2-thiopseudourea (17 mg, 0.058 mmol, 1.0 eq) were added to MeOH (2 mL). The reaction mixture was stirred at room temperature overnight. Then to the reaction mixture was added 1 mL of $H_2O_2$ followed by addition of water. The precipitate was collected by filtration and washed with water and ether. The collected powder was dried in vacuo, stirred in 2 mL of 30% TFA (v/v) in DCM at rt for 1 h. The crude reaction mixture was purified by HPLC using method (A) described in *Purification* above to afford **22** as a white powder (5 mg, 22%);$^1H$ NMR, ($CD_3OD$, 400 MHz): δ 10.37 (s, 2H), 8.22 (d, *J* = 8.0 Hz, 1H), 8.09 (s, 2H), 7.94 (d, *J* = 8.0 Hz, 2H), 7.81 (s, 2H), 7.57 (d, *J* = 4.0 Hz, 1H), 7.44 (s, 1.5H), 4.00 (s, 4H), 3.75 (q, *J* = 4.0 Hz, 2H), 3.53-3.50 (m, 2H).

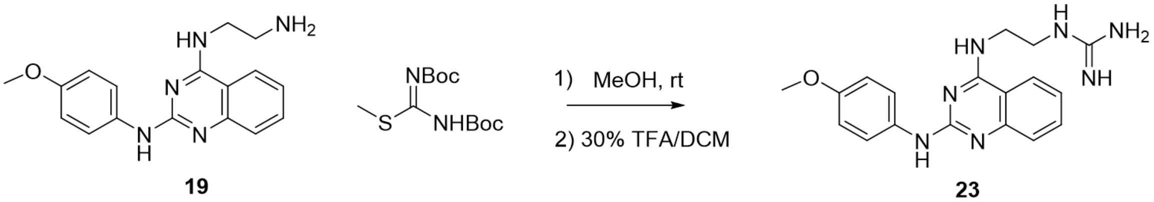

**Scheme 7: Synthesis of compound 23**

##### 1-(2-((2-((4-Methoxyphenyl)amino)quinazolin-4-yl)amino)ethyl)guanidine (23)

Compound **19** (0.025 g, 0.081 mmol, 1.0 eq) and 1,3-bis(tert-butoxycarbonyl)-2-methyl-2-thiopseudourea (0.028 g, 0.097 mmol, 1.1 eq) were added to MeOH (2 mL). The reaction mixture was stirred at room temperature overnight. Then to the reaction mixture was added 1 mL of $H_2O_2$ followed by addition of water. The precipitate was collected by filtration and washed with water and ether. The collected powder was dried in vacuo, stirred in 2 mL of 30% TFA(v/v) in DCM at rt for 1 h. The crude reaction mixture was purified by HPLC using method (A) described in *Purification* to afford **23** as a white powder (0.0065 g, 17%);$^1H$ NMR, ($CD_3OD$, 400 MHz): δ 8.09 (d, *J* = 12.0 Hz, 1H), 7.82 (t, *J* = 8.0 Hz, 1H), 7.56 (d, *J* = 8.0 Hz, 1H), 7.47 (t, *J* = 8.0 Hz, 1H), 7.40 (d, *J* = 8.0 Hz, 2H), 7.04 (d, *J* = 8.0 Hz, 2H), 3.814-3.81 (m, 5H), 3.53 (t, *J* = 8.0 Hz, 2H).

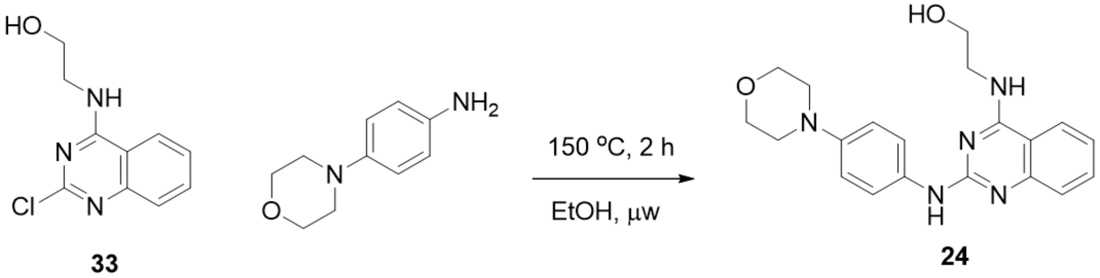

**Scheme 8: Synthesis of compound 24**

##### 2-((2-((4-Morpholinophenyl)amino)quinazolin-4-yl)amino)ethan-1-ol (24)

Compound **33** (0.2 g, 0.894 mmol, 1.0 eq) was dissolved in ethanol (5 mL), 4-morphoaniline (0.239 g, 1.34 mmol, 1.5 eq) was added, and the reaction mixture was heated in microwave for 2 h. The product precipitated as a yellow powder ,which was filtered and dried under vacuum to afford **24** as a yellow solid (0.29 g, 81%); $^1H$ NMR, (DMSO-$d_6$, 400 MHz): δ 10.23 (s, 1H), 9.67 (s, 1H), 8.38 (d, *J* = 8.0 Hz, 1H), 7.80 (t, *J* = 8.0 Hz, 1H), 7.56 (d, *J* = 8.0 Hz, 1H), 7.46-7.39 (m, 3H), 7.01 (d, *J* = 12.0 Hz, 2H), 4.95 (s, 1H), 3.75 (t, *J* = 12.0 Hz, 4H), 3.68-3.64 (m, 4H), 3.13 (t, *J* = 4.0 Hz, 4H).

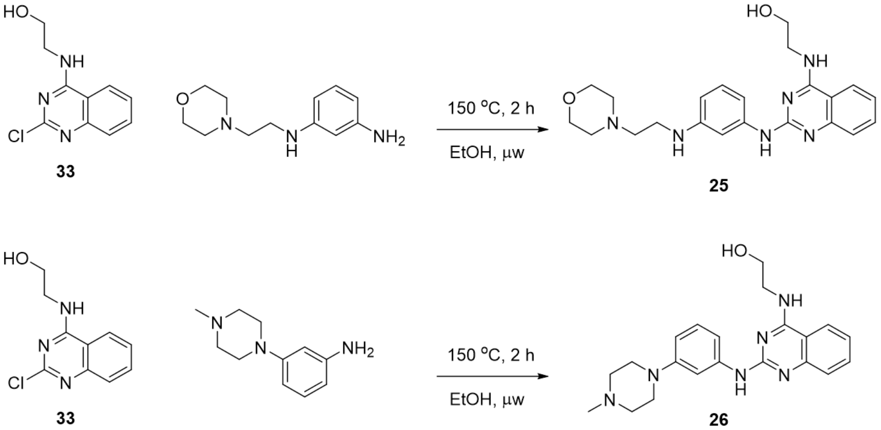

**Scheme 9: Synthesis of compound 25 and 26**

##### 2-((2-((3-((2-Morpholinoethyl)amino)phenyl)amino)quinazolin-4-yl)amino)ethan-1-ol (25)

Compound **33** (0.03 g, 0.134 mmol, 1.0 eq) was dissolved in ethanol (2 mL), 3-(4- N1-(2-morpholinoethyl)benzene-1,3-diamine (0.06 g, 0.268 mmol, 2.0 eq) was added, and the reaction mixture was heated in microwave for 2 h. The product precipitated as a yellow-colored powder, which was filtered and dried under vacuum to afford **25** (0.043 g, 79%); $^1H$ NMR, (DMSO-$d_6$, 400 MHz): δ 8.18 (s, 1H), 7.68 (s, 1H), 7.48 (d, $J$ = 8.0 Hz, 1H), 7.29 (s, 1H), 7.16 (s, 1H), 7.05 (t, $J$ = 8.0 Hz, 1H), 6.95 (s, 1H), 6.13 (s, 1H), 4.91 (s, 1H), 3.85-3.60 (m, 10H), 3.19-2.62 (m, 6H), 1.06 (t, $J$ = 4.0 Hz, 1H)

##### 2-((2-((3-(4-Methylpiperazin-1-yl)phenyl)amino)quinazolin-4-yl)amino)ethan-1-ol (26)

Compound **33** (0.03 g, 0.134 mmol, 1.0 eq) was dissolved in ethanol (2 mL), 3-(4-methylpiperazin-1-yl)aniline (0.051 g, 0.268 mmol, 2.0 eq) was added, and the reaction mixture was heated in microwave for 2 h. The product precipitated as a yellow-colored powder, which was filtered and dried under vacuum to afford **26** (0.052 g, 87%); $^1H$ NMR, (DMSO-$d_6$, 400 MHz): δ 8.86 (s, 1H), 8.08 (d, $J$ = 8.0 Hz, 1H), 8.05 (bds, 1H), 7.74 (s, 1H), 7.58 (t, $J$ = 4.0 Hz, 1H), 7.37 (d, $J$ = 4.0 Hz, 1H), 7.31 (d, $J$ = 4.0 Hz, 1H), 7.16 (t, $J$ = 4.0 Hz, 1H), 7.09 (t, $J$ = 4.0 Hz, 1H), 6.51 (d, $J$ = 4.0 Hz, 1H), 4.80 (s, 1H), 3.67 (s, 2H), 3.64 (t, $J$ = 4.0 Hz, 2H), 3.30 (s, 2H), 3.22 (s, 2H), 2.75 (s, 2H), 2.43 (s, 2H)

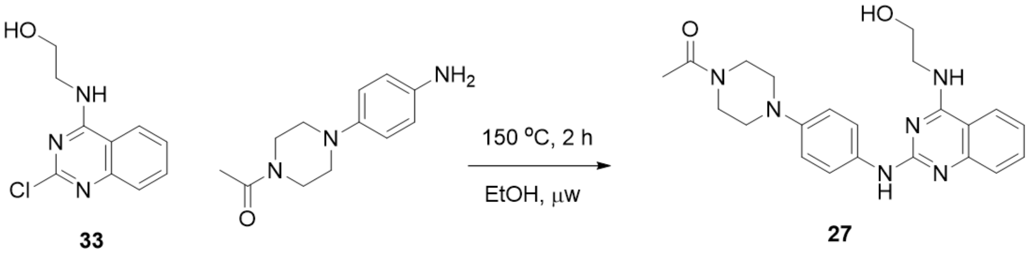

**Scheme 10:  Synthesis of compound 27**

##### 1-(4-(4-((4-((2-Hydroxyethyl)amino)quinazolin-2-yl)amino)phenyl)piperazin-1-yl)ethan-1-one (27)

Compound **33** (0.03 g, 0.134 mmol, 1.0 eq) was dissolved in ethanol (2 mL), 1-(4-(4-aminophenyl)piperazin-1-yl)ethan-1-one (0.044 g, 0.201 mmol, 1.5 eq) was added, and the reaction mixture was heated in microwave for 2 h.  The product precipitated as a yellow-colored powder, which was filtered and dried under vacuum to afford **27** (0.052 g, 87%**)**. $^1H$ NMR, (DMSO-$d_6$, 400 MHz): δ 10.26 (s, 1H), 9.70 (s, 1H), 8.40 (d, *J* = 8.0 Hz, 1H), 7.80 (t, *J* = 8.0 Hz, 1H), 7.55 (d, *J* = 8.0 Hz, 1H), 7.46-7.41 (m, 3H), 7.03 (d, *J* = 8.0 Hz, 2H), 4.97 (s, 1H), 3.66 (t, *J* = 10.0 Hz, 4H), 3.61-3.58 (m, 4H), 3.19 (t, *J* = 6.0 Hz, 2H), 3.12 (t, *J* = 6.0 Hz, 2H), 2.05 (s, 3H); $^{13}C$ NMR, DMSO-$d_6$ (100 MHz) δ 168.7, 160.6, 156.8, 150.5, 146.0, 134.2, 133.3, 124.7, 123.4, 121.8, 117.1, 120.7, 112.0, 59.8, 50.2, 49.8, 46.2, 41.3, 44.0, 21.7; HRMS (ESI), *m/z* calcd for $C_{22}H_{26}N_6O_2^+$ $[M+H]^+$ 407.2201, found 407.2187; $t_R$ = 25.6 min

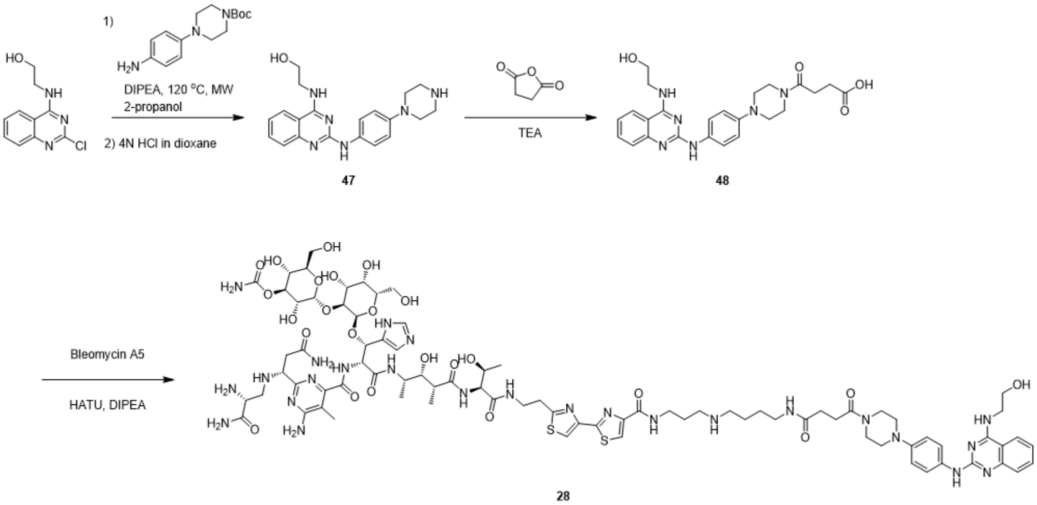

**Scheme 11:  Synthesis of compound 28**

##### 2-((2-((4-(Piperazin-1-yl)phenyl)amino)quinazolin-4-yl)amino)ethan-1-ol (47)

To a stirred solution of 2-((2-chloroquinazolin-4-yl)amino)ethan-1-ol (**33**; 100 mg, 0.45 mmol, 1 eq) in 2-propanol (5 mL), were added *tert*-butyl 4-(4-aminophenyl)piperazine-1-carboxylate (124 mg, 0.45 mmol, 1 eq), and DIPEA (120 µM, 0.68 mmol, 1.5 eq).  The reaction mixture was stirred for 4 h at 120 $^oC$ using microwave vial.  After the reaction was complete, as monitored by LC-MS, the reaction mixture was prepared for the next step without purification.

##### 4-(4-(4-((4-((2-Hydroxyethyl)amino)quinazolin-2-yl)amino)phenyl)piperazin-1-yl)-4-oxobutanoic acid (48)

To a stirred solution of **47** (10 mg, 0.03 mol, 1 eq) in DMF (200 μL) were added TEA (6 μL, 0.05 mmol, 1.5 eq) and succinic anhydride (3.3 mg, 0.03 mmol, 1.1 eq). The reaction mixture was stirred for 1 h at rt. After reaction was complete, as monitored by LC-MS, the reaction mixture was concentrated under reduced pressure. The reaction mixture was used without further purification.

**(2*R*,3*R*,4*S*,5*R*,6*R*)-2-(((2*R*,3*S*,4*R*,5*S*,6*S*)-2-((1*S*,2*R*)-2-(6-Amino-2-((*R*)-3-amino-1-(((*R*)-2,3-diamino-3-oxopropyl)amino)-3-oxopropyl)-5-methylpyrimidine-4-carboxamido)-3-(((2*S*,3*R*,4*R*)-3-hydroxy-5-(((2*S*,3*S*)-3-hydroxy-1-((2-(4-((3-((4-(4-(4-(4-((4-((2-hydroxyethyl)amino)quinazolin-2-yl)amino)phenyl)piperazin-1-yl)-4-oxobutanamido)butyl)amino)propyl)carbamoyl)-[2,4'-bithiazol]-2'-yl)ethyl)amino)-1-oxobutan-2-yl)amino)-4-methyl-5-oxopentan-2-yl)amino)-1-(1H-imidazol-5-yl)-3-oxopropoxy)-4,5-dihydroxy-6-(hydroxymethyl)tetrahydro-2H-pyran-3-yl)oxy)-3,5-dihydroxy-6-(hydroxymethyl)tetrahydro-2H-pyran-4-yl carbamate (27-bleomycin A5 conjugate, 28)**

To a stirred solution of **48** (5 mg, 0.01 mmol, 2 eq) in DMF (100 μL) were added HATU (3.8 mg, 0.01 mmol, 2 eq), and DIPEA (3.5 μL, 0.02 mmol, 4 eq). The reaction mixture was stirred for 5 min at rt, followed by addition of bleomycin A5 (7 mg, 5 μmol, 1 eq). The reaction mixture was stirred for 2 h at rt. After reaction was complete, as determined by LC-MS), it was purified by HPLC by first using 0.1 mM EDTA in water (pH 6.3) for 15 min followed by 100% water for 15 min and then 20-100% MeOH/$H_2O$ over 1 h to afford **28** as a yellow solid (1.8 mg, 18%); HR-MS (ESI), *m/z* calcd for $C_{81}H_{119}N_{25}O_{24}S_2^+$ $[M+4H]^{4+}$ 472.4580, found 472.4566; $t_R$: 23.2 min

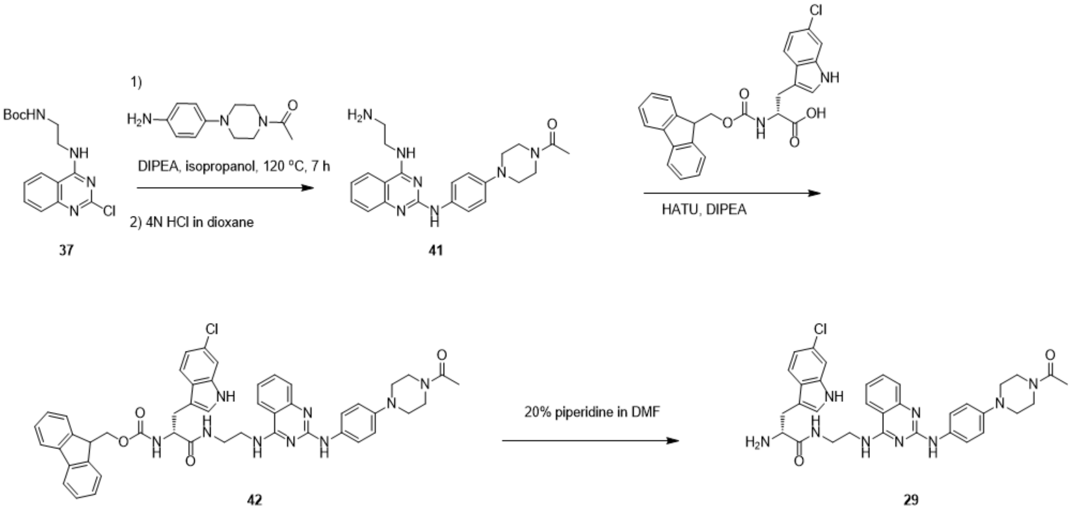

**Scheme 12: Synthesis of compound 29**

**1-(4-(4-((4-((2-Aminoethyl)amino)quinazolin-2-yl)amino)phenyl)piperazin-1-yl)ethan-1-one (29)**

To a stirred solution of **37** (400 mg, 1.24 mmol, 1.0 eq) in isopropanol (25 mL), prepared in a microwave vial, were added 1-(4-(4-aminophenyl)piperazin-1-yl)ethan-1-one (415 mg, 1.89 mmol, 1.5 eq), and DIPEA (440 μL, 2.52 mmol, 2.0 eq) . The reaction mixture was stirred for 7 h at 120 $^oC$ using microwave reactor. After reaction over (reaction was monitored by LC/Mass), the reaction mixture was concentrated under reduced pressure and purified by flash column to afford the *tert*-Butyl (2-((2-((4-(4-acetylpiperazin-1-yl)phenyl)amino)quinazolin-4-yl)amino)ethyl)carbamate.

To a stirred solution of tert-butyl (2-((2-((4-(4-acetylpiperazin-1-yl)phenyl)amino)quinazolin-4-yl)amino)ethyl)carbamate in MeOH (3 mL) was added 4N HCl (10 mL) in dioxane. The reaction mixture was stirred for 1 h at rt. After the reaction was complete as determined by LC-MS, the mixture concentrated under reduced pressure and purified by HPLC using method (A) described in *Purification* to afford **41** as a yellow solid (3 step 61%, 306 mg) ; $^{1}H$ NMR, (DMSO-$d_6$, 400MHz): δ 10.55 (bds, 1H), 9.52 (bds, 1H), 8.21 (d, $J$ = 8.2 Hz, 1H), 7.91 (bds, 2H), 7.84 (t, $J$ = 7.8 Hz, 1H), 7.59 (d, $J$ = 8.1 Hz, 1H), 7.49 (t, $J$ = 7.5 Hz, 1H), 7.40 (d, $J$ = 7.8 Hz, 2H), 7.05 (d, $J$ = 9.0 Hz, 2H), 3.77 (q, $J$ = 5.4 Hz, 2H), 3.64-3.57 (m, 4H), 3.23-3.11 (m, 6H), 2.06 (s, 3H), $^{13}C$ NMR (DMSO-$d_6$, 150 MHz): δ 168.8, 161.3, 158.8, 135.8, 125.0, 124.7, 116.7, 110.8, 49.1, 48.7, 45.9, 38.0, 21.7; HRMS (ESI), $m/z$ calcd for $C_{22}H_{28}N_7O^+$ $[M+H]^+$406.2360, found 406.2337.

##### (9*H*-Fluoren-9-yl)methyl (*R*)-(1-((2-((2-((4-(4-acetylpiperazin-1-yl)phenyl)amino)quinazolin-4-yl)amino)ethyl)amino)-3-(6-chloro-1*H*-indol-3-yl)-1-oxopropan-2-yl)carbamate (42)

To a stirred solution of (*R*)-2-((((9*H*-fluoren-9-yl)methoxy)carbonyl)amino)-3-(6-chloro-1*H*-indol-3-yl)propanoic acid (23 mg, 0.05 mmol, 2.0 eq) in DMF (1 mL) were added HATU (19 mg, 0.05 mmol, 2.0 eq), and DIPEA (13 µL, 0.075 mmol, 3.0 eq). The reaction mixture was stirred for 5 min at rt. After, **41** (10 mg, 0.025 mmol, 1.0 eq) was added, and the reaction mixture stirred for 1 h at rt. After reaction completion as determined by LC-MS, the reaction was quenched with $H_2O$ (0.5 mL), concentrated under reduced pressure, and purified by HPLC using method (A) described in *Purification*to afford **42** as a yellow solid (43%, 9 mg); $^{1}H$ NMR, (DMSO-$d_6$, 600MHz): δ 11.01 (s, 1H), 10.44 (d, $J$ = 1.2 Hz, 1H), 9.51 (bds, 0.8H), 8.34 (t, $J$ = 5.6 Hz, 1H), 8.23 (d, $J$ = 8.2 Hz, 1H), 7.95-7.80 (m, 3H), 7.68-7.55 (m, 5H), 7.50-7.41 (m, 4H), 7.40-7.38 (m, 1H), 7.35 (t, $J$ = 7.4 Hz, 1H), 7.30 (t, $J$ = 7.4 Hz, 1H), 7.24 (s, 1H), 7.07 (d, $J$ = 8.9 Hz, 2H), 6.96 (dd, $J_1$ = 8.5 Hz, $J_2$ = 1.7 Hz, 1H), 4.29-4.21 (m, 1H), 4.20-4.00 (m, 3H), 3.79-3.65 (m, 3H), 3.64-3.60 (m, 3H), 3.47-3.41 (m, 2H), 3.22-3.07 (m, 5H), 3.00-2.92 (m, 1H), 2.06 (s, 3H), $^{13}C$ NMR, (DMSO-$d_6$, 150 MHz): δ 172.9, 168.8, 160.8, 156.3, 144.2, 144.1, 141.1, 139.4, 136.9, 135.6, 128.1, 127.5, 126.4, 126.1, 125.8, 125.7, 125.4, 124.9, 124.4, 120.6, 120.3, 118.9, 117.7, 116.6, 111.4, 111.1, 110.7, 66.1, 56.0, 49.2, 48.8, 47.0, 45.8, 41.8, 41.1, 37.9, 28.0, 21.6; HRMS (ESI), $m/z$ calcd for $C_{48}H_{47}ClN_9O_4^+$ $[M+H]^+$848.3445, found 848.3412.

##### (*R*)-*N*-(2-((2-((4-(4-Acetylpiperazin-1-yl)phenyl)amino)quinazolin-4-yl)amino)ethyl)-2-amino-3-(6-chloro-1*H*-indol-3-yl)propenamide (29)

To a stirred solution of **42** (9 mg, 10.6 µmol) in MeOH (200 µL) was added 20% (v/v) piperidine in DMF (200 µL). The reaction mixture was stirred for 30 min at rt. Once the reaction was complete, as determined by LC-MS, the reaction mixture was purified by HPLC using method (A) described in *Purification* to afford **29** as a yellow solid (72%, 4.7 mg); $^{1}H$ NMR, ($CD_3OD$, 600MHz): δ 7.92-7.78 (m, 2H), 7.56-7.33 (m, 5H), 7.19 (s, 1H), 7.15-7.02 (m, 3H), 6.88 (dd, $J_1$ = 12.7 Hz, $J_2$ = 2.8, 1H), 4.06 (t, $J$ = 10.0, 1H), 3.78-3.58 (m, 7H), 3.50-3.34 (m, 2H), 3.27-3.16 (m, 5H), 2.14 (s, 3H), $^{13}C$ NMR, ($CD_3OD$, 150 MHz); δ 169.4, 168.7, 163.5, 160.8, 158.5, 158.3, 154.9, 137.2, 126.5,

126.4, 126.2, 120.2, 119.2, 116.7, 111.6, 107.7, 53.2, 45.9, 44.2, 41.1, 34.8, 27.8, 22.7, 22.1, 21.7; HRMS (ESI), *m/z* calcd for $C_{33}H_{37}ClN_9O_2^+$ $[M+H]^+$ 626.2764, found 626.2743; $t_R$: 29.3 min

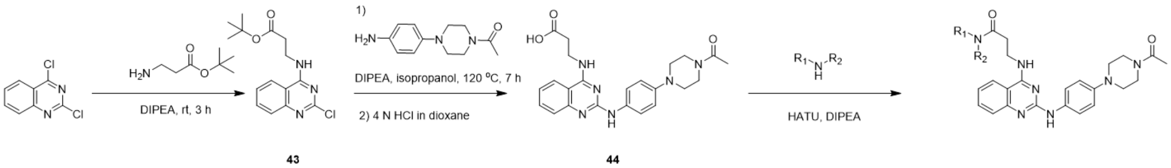

**Scheme 13: Synthesis of intermediate 44 and high throughput synthesis with amines**

##### *tert*-Butyl 3-((2-chloroquinazolin-4-yl)amino)propanoate (43)

To a stirred solution of 2,4-dichloroquinazoline(250 mg, 1.26 mmol, 1.0 eq) in DCM (10 mL) were added *tert*-butyl 3-aminopropanoate (200 mg, 1.39 mmol, 1.1 eq), and DIPEA(330 µL, 1.9 mmol, 1.5 eq). The reaction mixture was stirred for 3 h at rt. After the reaction was complete at determined by LC-MS, the reaction mixture was concentrated under reduced pressure and prepared for the next step without purification.

##### 3-((2-((4-(4-Acetylpiperazin-1-yl)phenyl)amino)quinazolin-4-yl)amino)propanoic acid (44)

To a stirred solution of **43** (1.26 mmol, 1.0 eq) in isopropanol (10 mL) in a microwave vial were added 1-(4-(4-aminophenyl)piperazin-1-yl)ethan-1-one (414 mg, 1.89 mmol, 1.5 eq), and DIPEA (264 µL, 1.52 mmol, 2.0 eq). The reaction mixture was stirred for 7 h at 120 $^oC$ using microwave reactor. After reaction was complete as monitored by LC-MS, the reaction mixture was concentrated under reduced pressure and purified by flash column.

To a stirred solution of *tert*-Butyl 3-((2-((4-(4-acetylpiperazin-1-yl)phenyl)amino)quinazolin-4-yl)amino)propanoate in $H_2O$ (1 mL) was added 4N HCl in dioxane (4 mL). The reaction mixture was stirred for 1 h at rt (monitored by LC-MS), concentrated under reduced pressure, and purified by HPLC using method (A) described in *Purification* to afford **44** as a white solid (3 steps, 50%, 273 mg) $^1H$ NMR, (DMSO-$d_6$, 400MHz): δ 10.41 (s, 1H), 9.84 (s, 1H), 8.34 (d, $J$ = 8.3 Hz, 1H), 7.82 (t, $J$ = 8.2 Hz, 1H), 7.63-7.41 (m, 4H), 7.24-7.12 (m, 2H), 3.80-3.73 (m, 3H), 3.67-3.64 (m, 3H), 3.28-3.15 (m, 5H), 2.71 (t, $J$ = 7.1 Hz, 2H), 2.07 (s, 3H), $^{13}C$ NMR, (DMSO-$d_6$, 150 MHz): δ 173.0, 168.9, 160.5, 151.9, 139.1, 135.8, 125.1, 124.7, 117.8, 110.6, 66.8, 50.1, 45.5, 38.2, 33.0, 31.2, 21.7; HRMS (ESI), *m/z* calcd for $C_{23}H_{27}N_6O_3^+$ $[M+H]^+$ 435.2150, found 435.2131.

**High-throughput Synthesis.** The aldehydes shown in Figure S30 were conjugated according to HTS1, and the amino acids shown in Figure S30 were conjugated according to HTS2. The amines shown in Figure S31 were conjugated according to HTS3

*General Procedure for HTS1.* To a stirred solution of **41** (3 mg, 7.4 µmol, 1.0 eq) in MeOH (100 µL) was added the corresponding aldehyde (1.2 eq) and acetic acid (2.0 eq). The reaction mixture was stirred for 1 h at rt followed by addition of sodium cyanoborohydride (2 eq). The reaction mixture was stirred for overnight at rt and purified by HPLC using method (B) described in *Purification* once the reaction was complete as determined by LC-MS.

*General Procedure for HTS2.* To a stirred solution of the corresponding amine (1.5 eq) in DMF (100 μL) were added HATU (1.5 eq) and DIPEA (2.0 eq), and the reaction mixture was stirred for 10 min at rt. Compound **41** (3 mg, 7.4 μmol, 1.0 eq) was then added, and the reaction mixture was stirred for overnight at rt. After confirming the reaction was complete as determined by LC-MS, the compound was purified by HPLC using method (B) described in *Purification*.

*General Procedure for HTS3.* To a stirred solution of **44** (1.0 eq) and **46** (1.0 eq), each prepared in DMF (100 μL) were added HATU (1.5 eq), and DIPEA (2.0 eq). The reaction mixture was stirred for 10 min at rt followed by addition of the corresponding amine (1.5 eq). The reaction mixture was stirred overnight at rt. After confirming the reaction was complete as determined by LC-MS, the compound was purified by HPLC using method (B) described in *Purification*.

*Resynthesis of compounds **30 – 33** were synthesized using general procedure HTS3.*

Compound **30** was obtained as a yellow solid (75%, 3 mg); $^{1}H$ NMR, ($CD_3OD$, 400MHz): δ 9.66 (s, 1H), 8.60-8.46 (m, 2H), 8.33 (d, $J$ = 8.2 Hz, 1H), 8.05 (d, $J$ = 6.4 Hz, 1H), 7.98 (d, $J$ = 8.2 Hz, 1H), 7.90-7.77 (m, 2H), 7.51 (d, $J$ = 8.2 Hz, 1H), 7.46-7.36 (m, 3H), 7.08 (d, $J$ = 8.8 Hz, 2H), 4.95-4.90 (m, 2H), 3.96 (t, $J$ = 6.5 Hz, 2H), 3.72 (p, $J$ = 5.1 Hz, 4H), 3.28-3.14 (m, 4H), 2.74 (t, $J$ = 6.6 Hz, 2H), 2.15 (s, 3H), $^{13}C$ NMR, ($CD_3OD$, 150 MHz): δ 172.0, 170.3, 160.7, 148.2, 138.9, 136.7, 135.2, 135.1, 130.1, 129.6, 128.1, 124.9, 123.2, 121.0, 117.1, 116.9, 110.2, 49.3, 48.9, 45.9, 41.2, 39.5, 38.1, 34.3, 19.1; HRMS (ESI), *m/z* calcd for $C_{33}H_{35}N_8O_2^+$ $[M+H]^+$ 575.2888, found 575.2869; $t_R$: 25.5 min

Compound **31** was obtained as a yellow solid (65%, 2.7 mg); $^{1}H$ NMR, (DMSO-$d_6$,, 600MHz): 11.7 (s, 1H), 10.4 (s, 1H), 9.6 (bds, 1H), 8.54 (t, $J$ = 5.6 Hz, 1H), 8.24 (d, $J$ = 8.2 Hz, 1H), 7.81 (t, $J$ = 7.7, 1H), 7.74 (d, $J$ = 8.0, 1H), 7.57 (d, $J$ = 7.4 Hz, 1H), 7.51-7.41 (m, 4H), 7.31 (d, $J$ = 8.2 Hz, 1H), 7.15 (t, $J$ = 7.5 Hz, 1H), 7.02 (d, $J$ = 8.4 Hz, 2H), 6.37 (s, 1H), 4.53 (d, $J$ = 5.6 Hz, 2H), 3.88-3.79 (m, 2H), 3.59-3.54 (m, 4H), 3.17-3.07 (m, 4H), 2.71 (t, $J$ = 6.8 Hz, 2H), 2.04 (s, 3H), $^{13}C$ NMR, (DMSO-$d_6$, 150 MHz): δ 170.8, 168.8, 162.0, 160.5, 159.1, 158.9, 148.4, 139.4, 139.3, 130.9, 125.1, 124.5, 124.3, 122.2, 119.1, 118.1, 117.8, 116.7, 116.1, 115.8, 110.6, 49.2, 49.1, 48.8, 45.9, 41.1, 38.6, 34.4, 21.7; HRMS (ESI), *m/z* calcd for $C_{33}H_{35}N_8O_3^+$ $[M+H]^+$ 591.2837, found 591.2816; $t_R$: 19.3 min

Compound **32** was obtained as a yellow solid (70%, 2.8 mg); $^{1}H$ NMR, (DMSO-$d_6$,, 400MHz): δ 10.34 (s, 1H), 9.55 (bds, 1H), 8.20 (t, $J$ = 5.7 Hz, 1H), 8.15 (d, $J$ = 7.8 Hz, 1H), 7.72 (d, $J$ = 7.7 Hz, 1H), 7.48 (d, $J$ = 7.1 Hz, 1H), 7.39-7.32 (m, 2H), 6.95 (d, $J$ = 8.6 Hz, 2H), 6.79-6.67 (m, 4H), 4.15 (dd, $J_1$ = 11.5 Hz, $J_2$ = 2.3 Hz, 1H), 4.13-4.07 (m, 1H), 3.79 (dd, $J_1$ = 11.5 Hz, $J_2$ = 7.3 Hz, 1H), 3.76-3.68 (m, 2H), 3.55-3.48 (m, 4H), 3.27-3.23 (m, 2H), 3.13-3.00 (m, 4H), 2.57-2.49 (m 2H), 1.98 (s, 3H), $^{13}C$ NMR, (DMSO-$d_6$, 150 MHz): δ 171.1, 168.8, 160.5, 159.1, 158.9, 143.3, 143.2, 135.6, 125.0, 124.4, 121.9, 121.7, 117.5, 117.4, 117.3, 116.6, 110.7, 72.1, 65.9, 49.2, 48.8, 45.9, 41.1, 38.6, 34.3, 21.7; HRMS (ESI), *m/z* calcd for $C_{32}H_{36}N_7O_4^+$ $[M+H]^+$ 582.2834, found 582.2806; $t_R$: 33.7 min

##### Methyl (3-((2-((4-(4-acetylpiperazin-1-yl)phenyl)amino)quinazolin-4-yl)amino)propanoyl)-*L*-prolinate (45)

To a stirred solution of **44** (200 mg, 0.46 mmol, 1.0 eq) in DMF (10 mL) were added HATU (263 mg, 0.69 mmol, 1.5 eq), and DIPEA (160 μL, 0.92 mmol, 2.0 eq). The reaction mixture was stirred for 10 min at rt followed by addition of methyl *L*-prolinate (90 mg, 0.69 mmol, 1.5 eq). The reaction mixture was stirred for overnight at rt, quenched with $H_2O$, and extracted with EtOAc. The organic layer was dried over $MgSO_4$, filtered, and evaporated under reduced pressure. The crude mixture was purified by silica gel column chromatography (0 to 10% DCM/MeOH) to afford **45** as a yellow solid (60%, 150 mg); $^1H$ NMR, (acetone-$d_{6,}$ 600MHz): 8.12 (d, $J$ = 8.2 Hz, 1H), 7.84 (t, $J$ = 7.7 Hz, 1H), 7.70 (bds, 2H), 7.54 (dd, $J_1$ = 8.3 Hz, $J_2$ = 2.0 Hz, 1H). 7.42 (t, $J$ = 7.7 Hz, 1H), 7.16 (d, $J$ = 8.9 Hz, 2H), 4.59-4.37 (m, 6H), 4.03-3.92 (m, 2H), 3.76-3.72 (m, 4H), 3.67 (s, 3H), 3.59-3.50 (m, 2H), 3.25-3.21 (m, 2H), 2.96-2.82 (m, 2H), 2.25-2.17 (m, 1H), 2.11 (s, 3H), 1.97-1.90 (m, 2H); $^{13}C$ NMR, (acetone-$d_{6,}$ 150 MHz): δ 172.6, 169.3, 160.8, 135.4, 124.5, 123.4, 122.4, 117.2, 110.0, 59.1, 58.5, 51.9, 51.4, 50.2, 49.7, 48.8, 46.7, 46.1, 45.6, 40.8, 38.2, 38.1, 38.0, 32.4, 32.1, 30.9, 24.5, 22.3, 20.3

##### (3-((2-((4-(4-Acetylpiperazin-1-yl)phenyl)amino)quinazolin-4-yl)amino)propanoyl)-*L*-proline (46)

To a stirred solution of **45** (120 mg, 0.22 mmol, 1.0 eq) in MeOH (5 mL) was added 4N NaOH in $H_2O$ (2 mL). The reaction mixture was stirred for 1 h at 60 $^oC$. After the reaction was complete as monitored by LC-MS, 4 N $HCl_{aq}$ (2.5 mL) was added dropwise until a solid precipitated. The precipitated solid was collected to afford **46** as a yellow solid and used directly in the next step without further purification.

#### COMPOUND CHARACTERIZATION

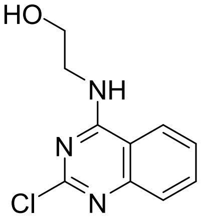

**33**

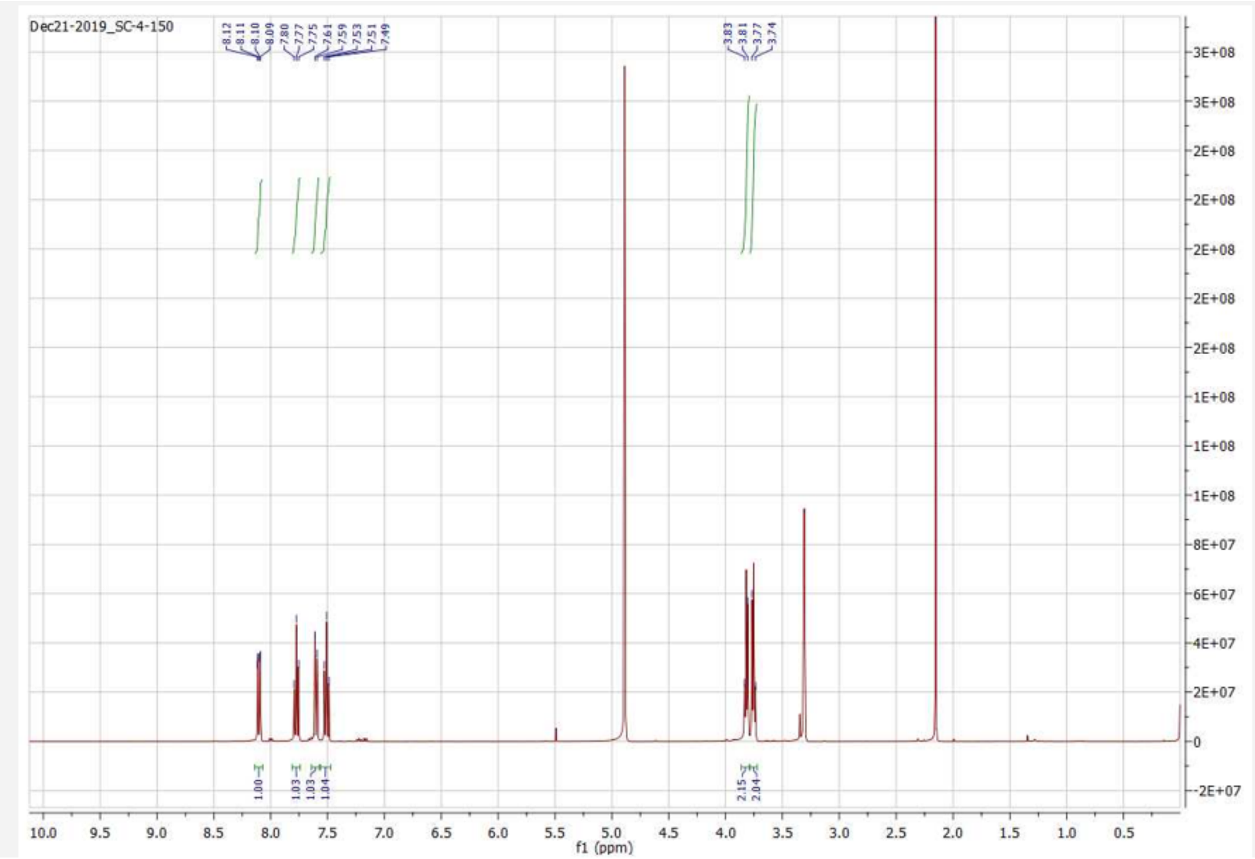

Dec21-2019_SC-4-150
8.12
8.11
8.10
8.09
7.80
7.77
7.75
7.61
7.59
7.53
7.51
7.49
3.83
3.81
3.77
3.74
3E+08
3E+08
2E+08
2E+08
2E+08
2E+08
2E+08
1E+08
1E+08
1E+08
8E+07
6E+07
4E+07
2E+07
0
-2E+07
1.00
1.03
1.03
1.04
2.15
2.04
10.0
9.5
9.0
8.5
8.0
7.5
7.0
6.5
6.0
5.5
5.0
4.5
4.0
3.5
3.0
2.5
2.0
1.5
1.0
0.5
f1 (ppm)

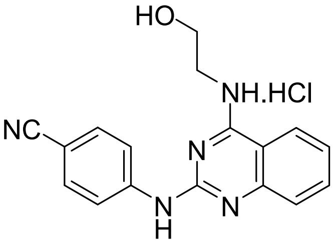

HO
NH.HCl
NC
N
N
N
H

**34**

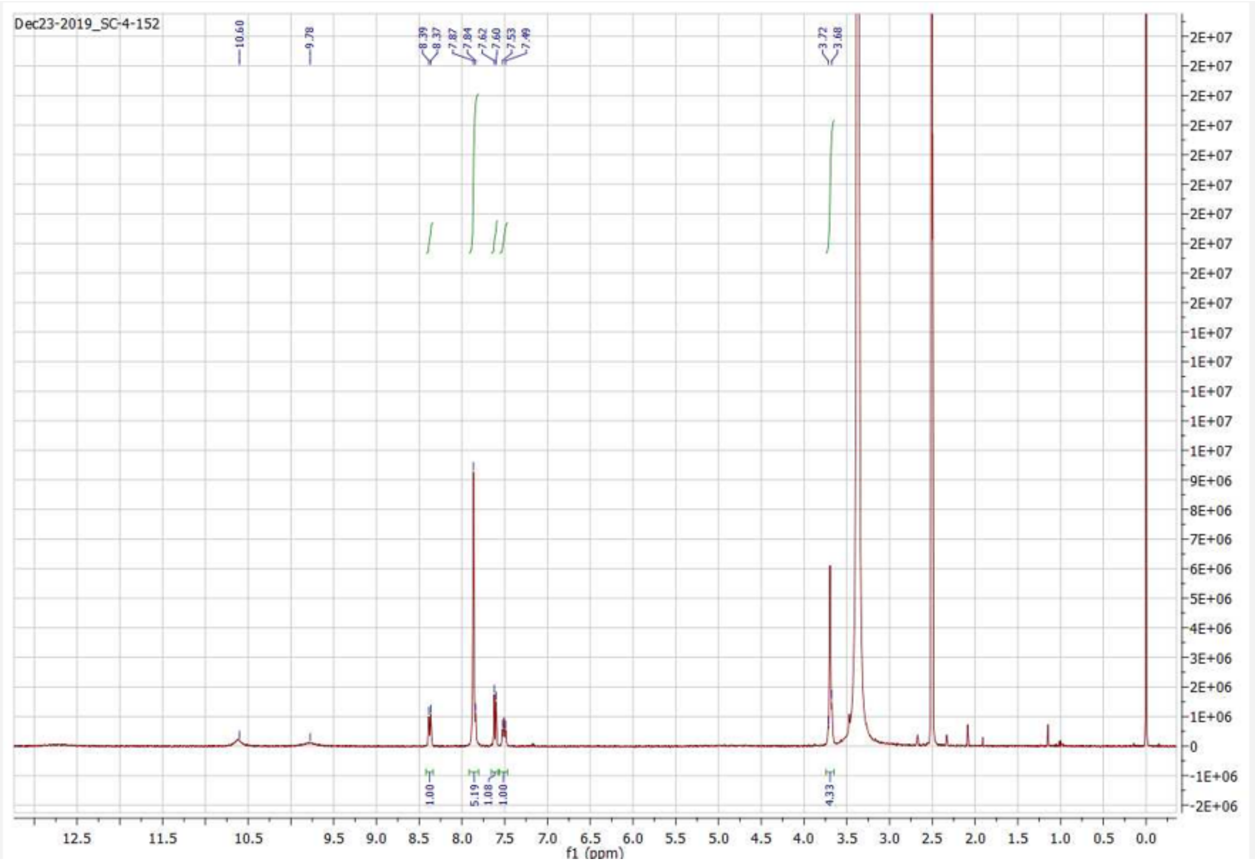

Dec23-2019_SC-4-152
10.60
9.78
8.39
8.37
7.87
7.84
7.62
7.60
7.53
7.49
3.72
3.68
2E+07
2E+07
2E+07
2E+07
2E+07
2E+07
2E+07
2E+07
2E+07
2E+07
1E+07
1E+07
1E+07
1E+07
1E+07
9E+06
8E+06
7E+06
6E+06
5E+06
4E+06
3E+06
2E+06
1E+06
0
-1E+06
-2E+06
1.00
5.19
1.08
1.00
4.33
12.5 11.5 10.5 9.5 9.0 8.5 8.0 7.5 7.0 6.5 6.0 5.5 5.0 4.5 4.0 3.5 3.0 2.5 2.0 1.5 1.0 0.5 0.0
f1 (ppm)

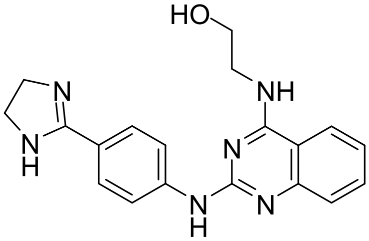

HO
NH
N
N
H
N
N
N
H

**16**

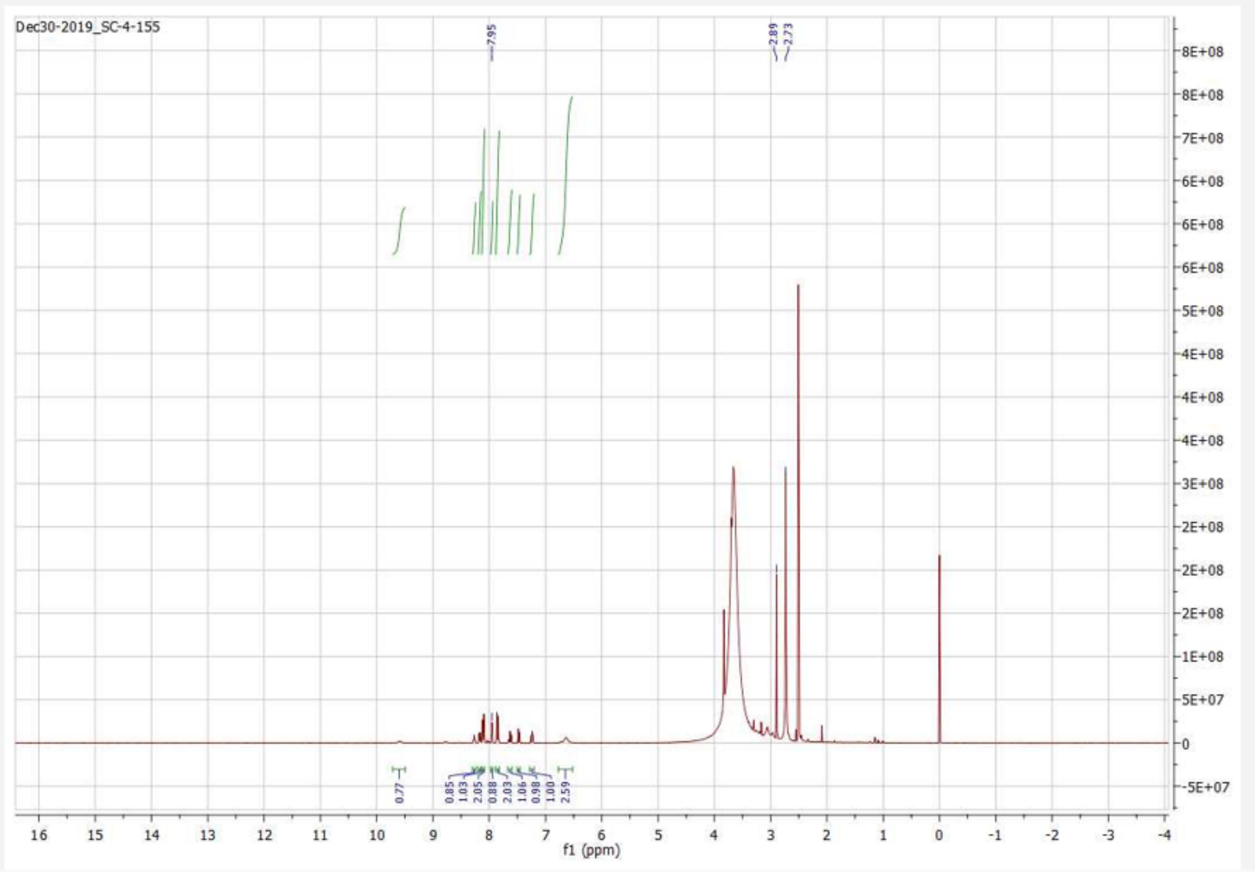

Dec30-2019_SC-4-155
7.95
2.89
2.73
8E+08
8E+08
7E+08
6E+08
6E+08
6E+08
5E+08
4E+08
4E+08
4E+08
3E+08
2E+08
2E+08
2E+08
1E+08
5E+07
0
-5E+07
0.77
0.85
1.03
2.05
0.88
2.03
1.06
0.98
1.00
2.59
16 15 14 13 12 11 10 9 8 7 6 5 4 3 2 1 0 -1 -2 -3 -4
f1 (ppm)

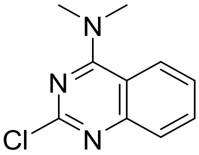

N
N
Cl
N

**35**

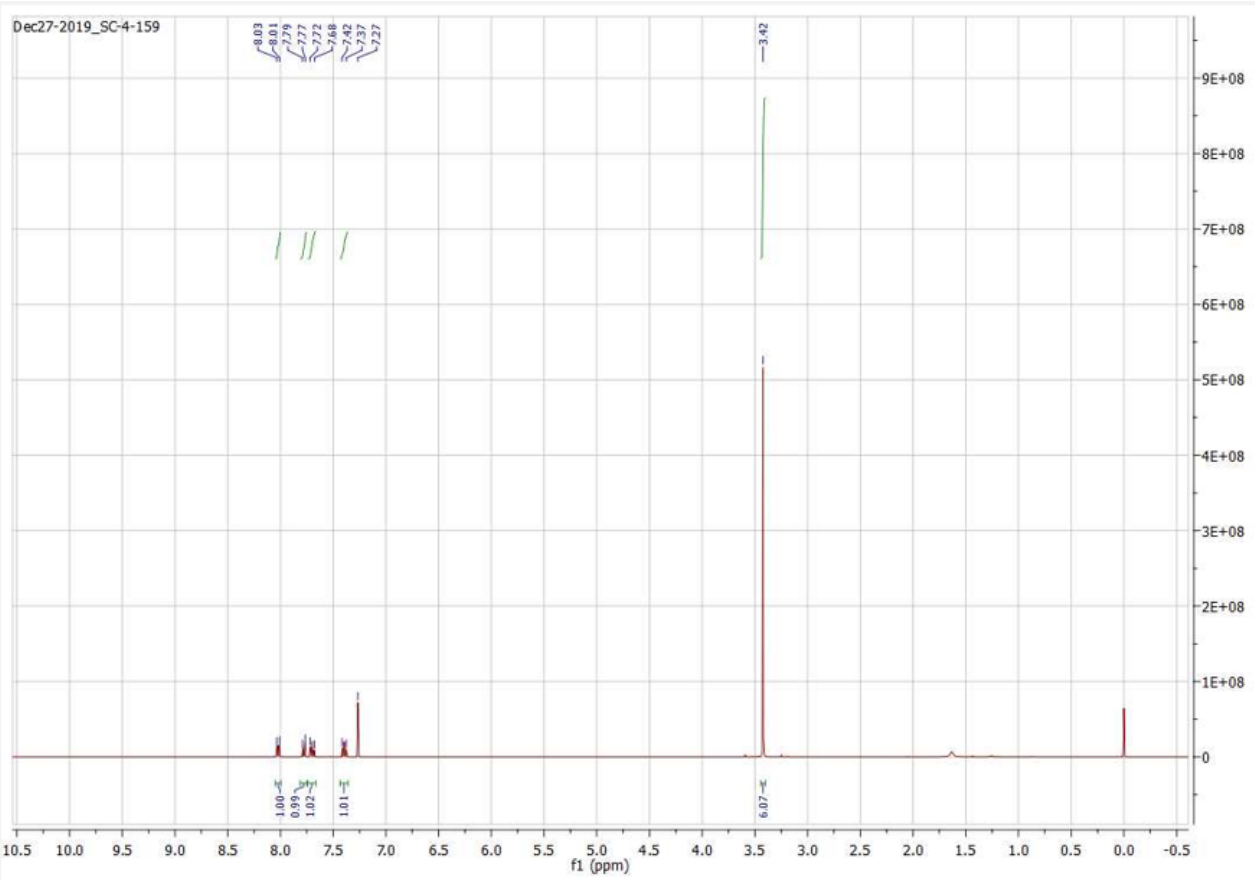

Dec27-2019_SC-4-159
8.03
8.01
7.79
7.77
7.72
7.68
7.42
7.37
7.27
3.42
9E+08
8E+08
7E+08
6E+08
5E+08
4E+08
3E+08
2E+08
1E+08
0
1.00
0.99
1.02
1.01
6.07
10.5 10.0 9.5 9.0 8.5 8.0 7.5 7.0 6.5 6.0 5.5 5.0 4.5 4.0 3.5 3.0 2.5 2.0 1.5 1.0 0.5 0.0 -0.5
f1 (ppm)

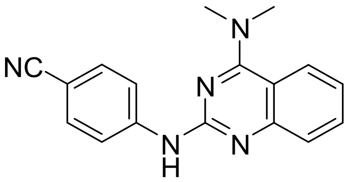

N
NC
N
N
N
H

**36**

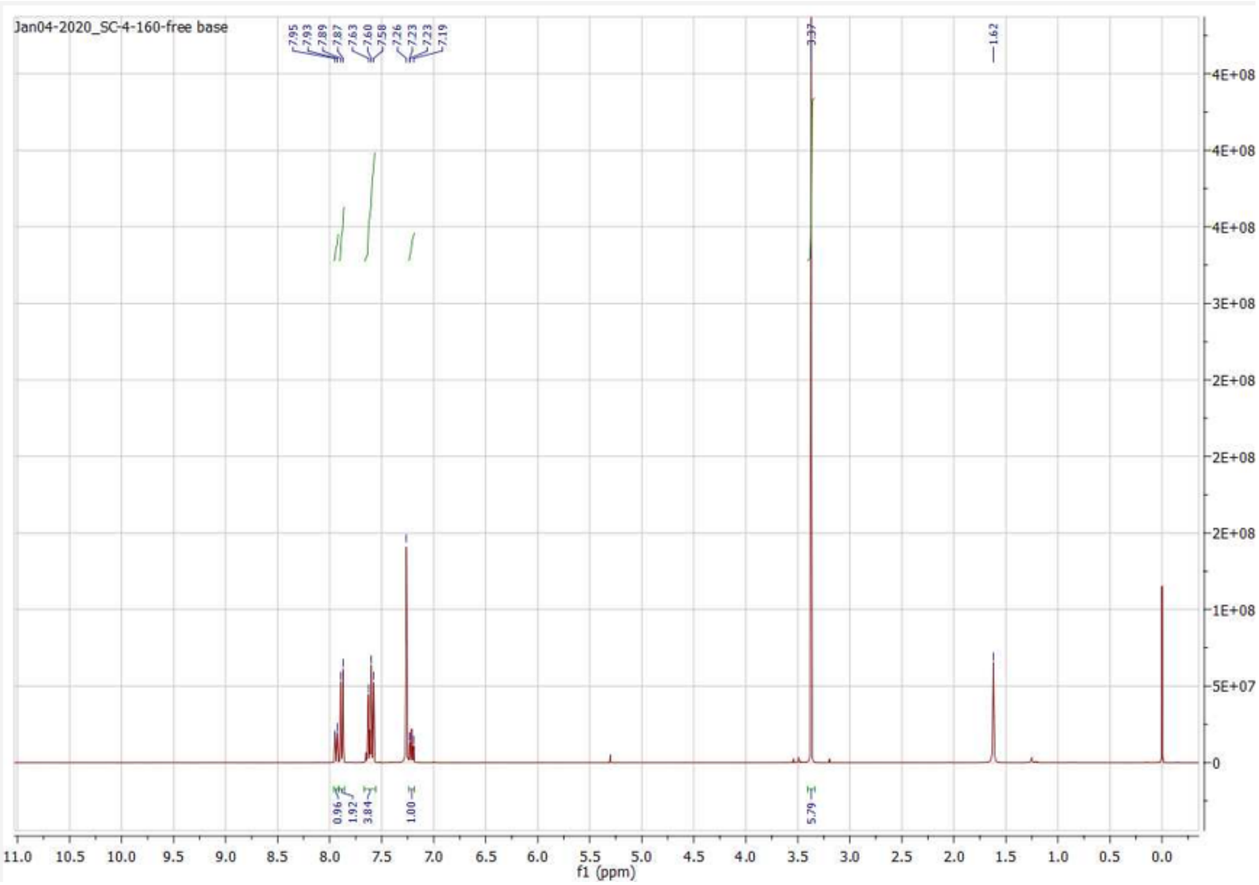

Jan04-2020_SC-4-160-free base
7.95
7.93
7.89
7.87
7.63
7.60
7.58
7.26
7.23
7.23
7.19
3.37
1.62
4E+08
4E+08
4E+08
3E+08
2E+08
2E+08
2E+08
1E+08
5E+07
0
0.96
1.92
3.84
1.00
5.79
11.0 10.5 10.0 9.5 9.0 8.5 8.0 7.5 7.0 6.5 6.0 5.5 5.0 4.5 4.0 3.5 3.0 2.5 2.0 1.5 1.0 0.5 0.0
f1 (ppm)

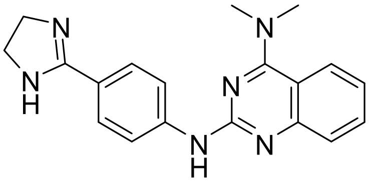

N
N
H
N
N
N
H
N

**17**

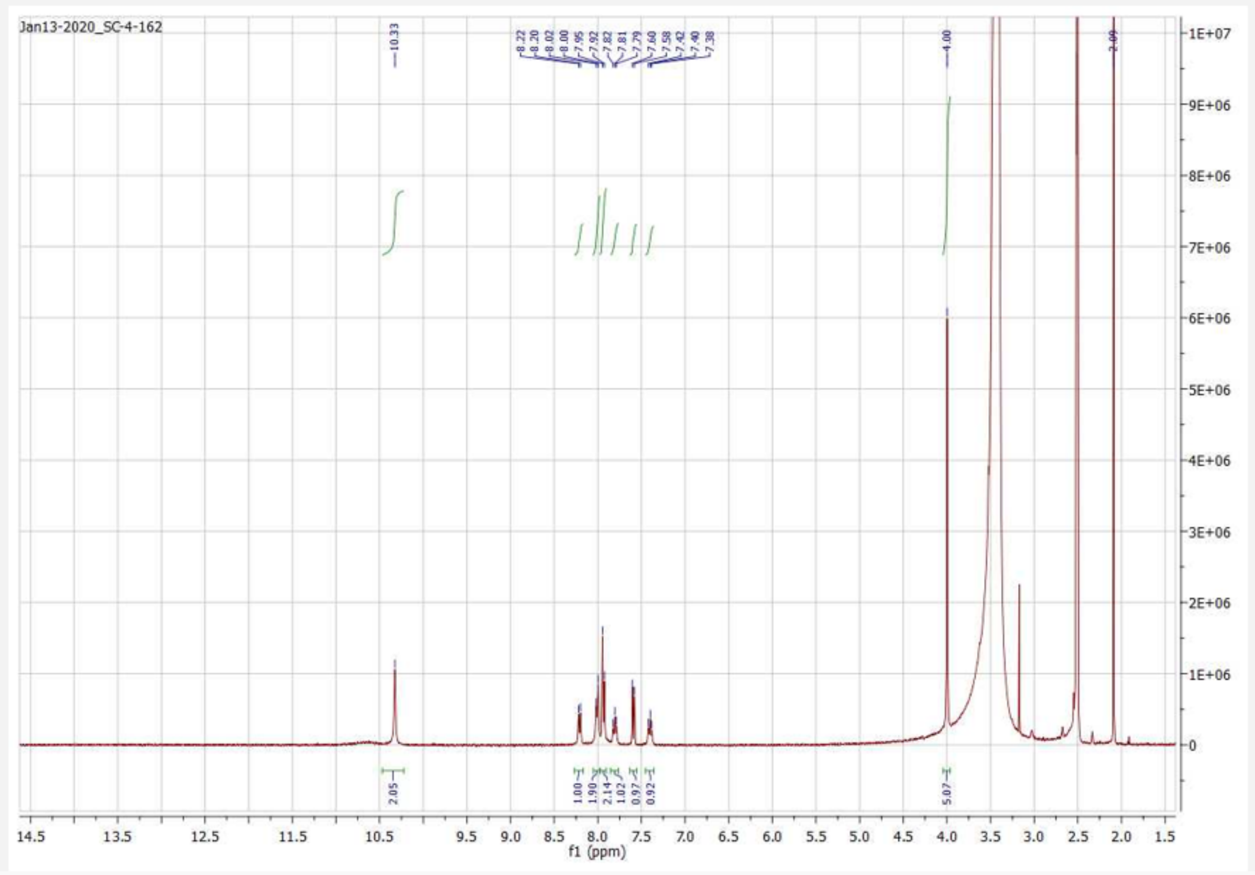

Jan13-2020_SC-4-162
10.33
8.22
8.20
8.02
8.00
7.95
7.92
7.82
7.81
7.79
7.60
7.58
7.42
7.40
7.38
4.00
2.09
1E+07
9E+06
8E+06
7E+06
6E+06
5E+06
4E+06
3E+06
2E+06
1E+06
0
2.05
1.00
1.90
2.14
1.02
0.97
0.92
5.07
14.5 13.5 12.5 11.5 10.5 9.5 9.0 8.5 8.0 7.5 7.0 6.5 6.0 5.5 5.0 4.5 4.0 3.5 3.0 2.5 2.0 1.5
f1 (ppm)

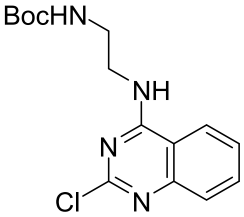

BocHN
NH
N
N
Cl

**37**

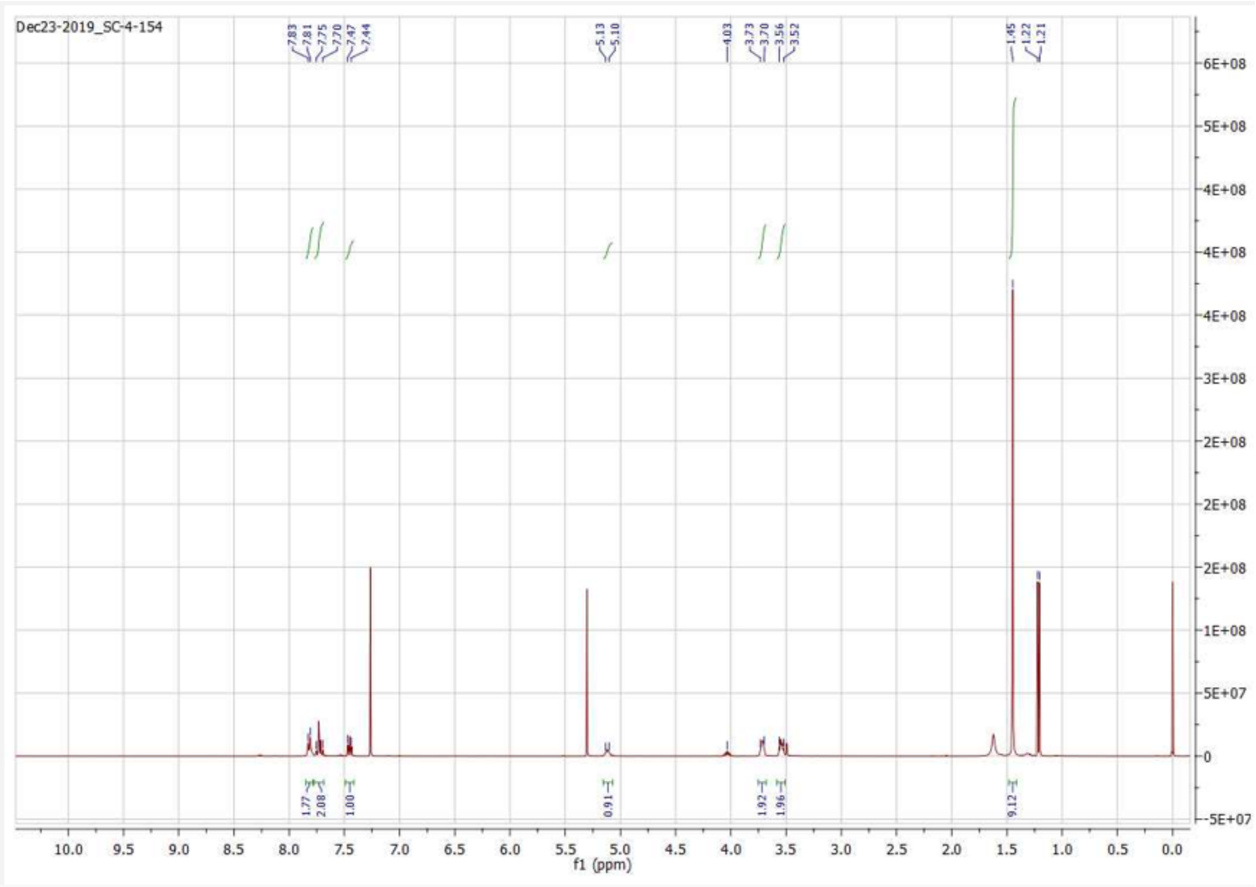

Dec23-2019_SC-4-154
7.83 7.81 7.75 7.70 7.47 7.44
5.13 5.10
4.03 3.73 3.70 3.56 3.52
1.45 1.22 1.21
6E+08
5E+08
4E+08
4E+08
4E+08
3E+08
2E+08
2E+08
2E+08
1E+08
5E+07
0
-5E+07
1.77 2.08 1.00 0.91 1.92 1.96 9.12
10.0 9.5 9.0 8.5 8.0 7.5 7.0 6.5 6.0 5.5 5.0 4.5 4.0 3.5 3.0 2.5 2.0 1.5 1.0 0.5 0.0
f1 (ppm)

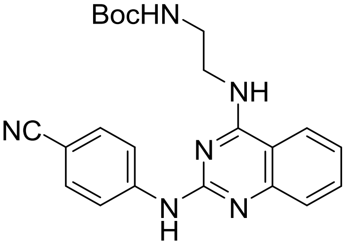

BocHN
NH
NC
N
N
N
H

**38**

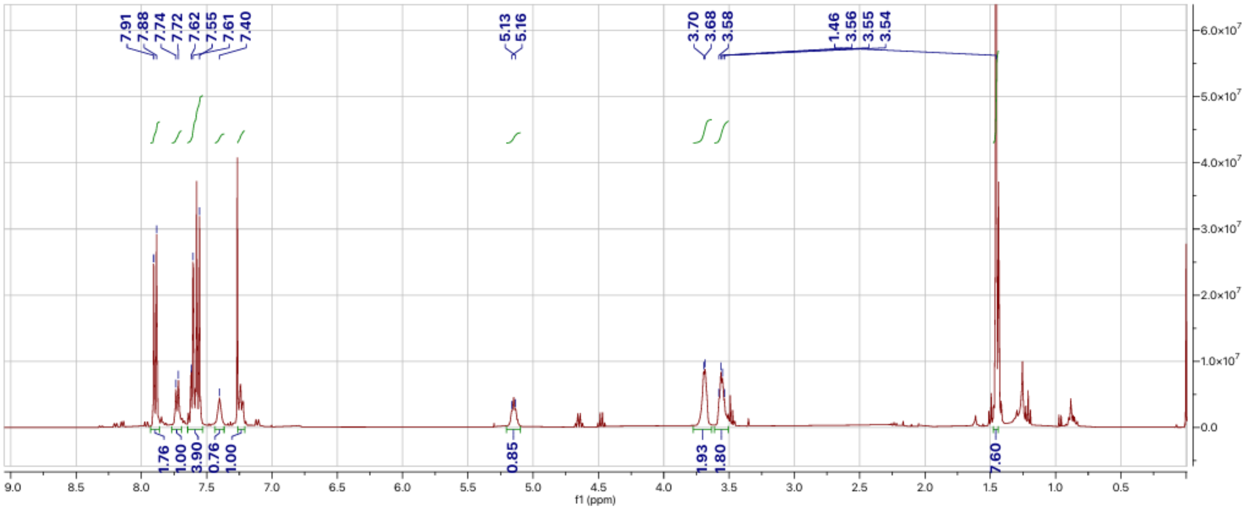

7.91 7.88 7.74 7.72 7.62 7.55 7.61 7.40
5.13 5.16
3.70 3.68 3.58
1.46 3.56 3.55 3.54
$6.0×10^7$
$5.0×10^7$
$4.0×10^7$
$3.0×10^7$
$2.0×10^7$
$1.0×10^7$
0.0
1.76 1.00 3.90 0.76 1.00 0.85 1.93 1.80 7.60
9.0 8.5 8.0 7.5 7.0 6.5 6.0 5.5 5.0 4.5 4.0 3.5 3.0 2.5 2.0 1.5 1.0 0.5
f1 (ppm)

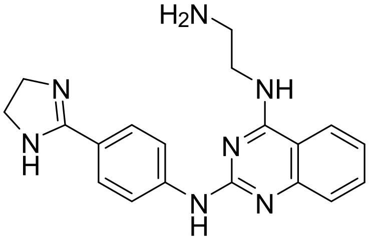

$H_2N$
NH
N
N
H
N
N
N
H

**18**

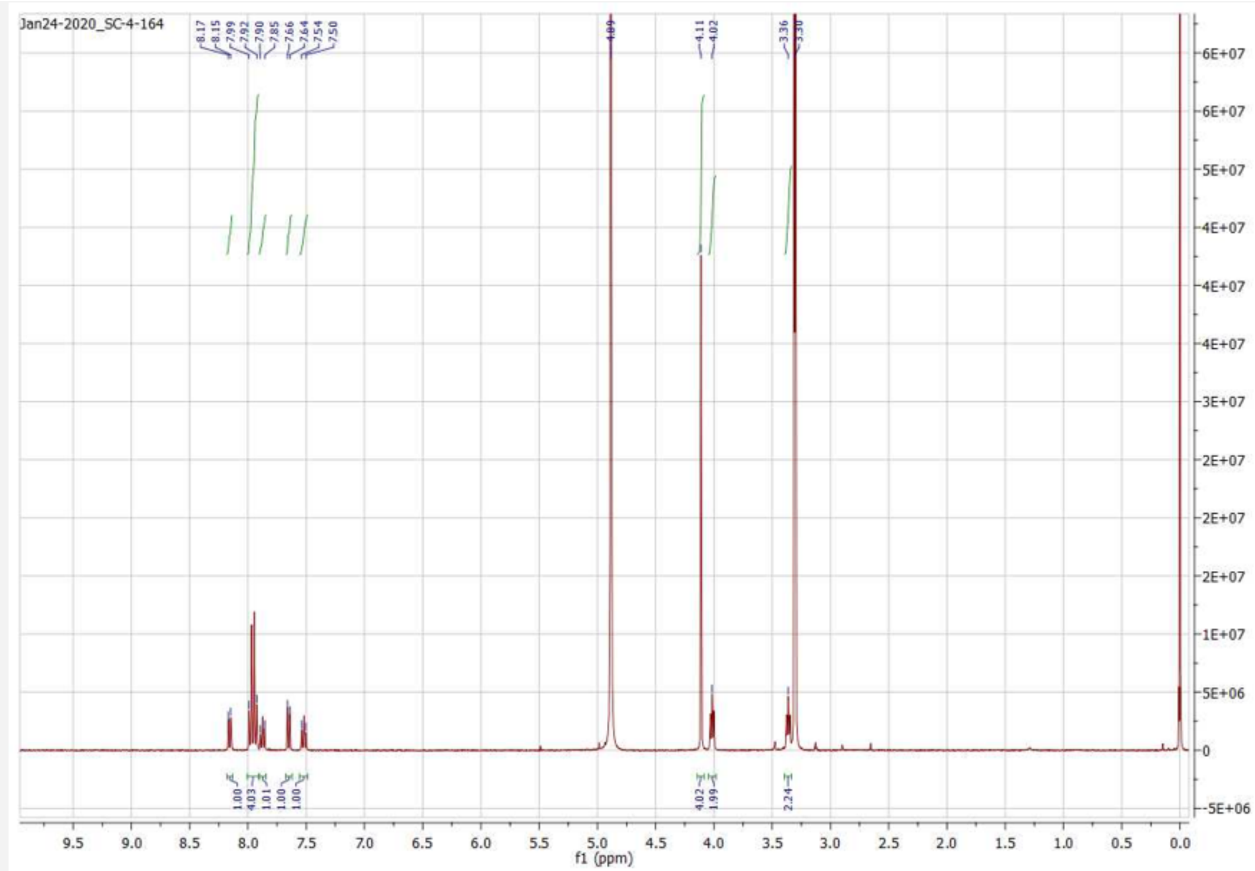

Jan24-2020_SC-4-164
8.17
8.15
7.99
7.92
7.90
7.85
7.66
7.64
7.54
7.50
4.89
4.11
4.02
3.36
3.30
6E+07
6E+07
5E+07
4E+07
4E+07
4E+07
3E+07
2E+07
2E+07
2E+07
1E+07
5E+06
0
-5E+06
1.00
4.03
1.01
1.00
1.00
4.02
1.99
2.24
9.5 9.0 8.5 8.0 7.5 7.0 6.5 6.0 5.5 5.0 4.5 4.0 3.5 3.0 2.5 2.0 1.5 1.0 0.5 0.0
f1 (ppm)

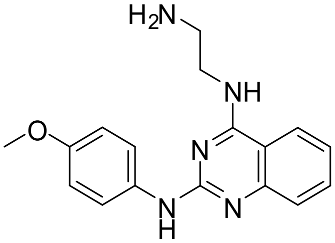

$H_2N$
NH
O
N
N
N
H

**19**

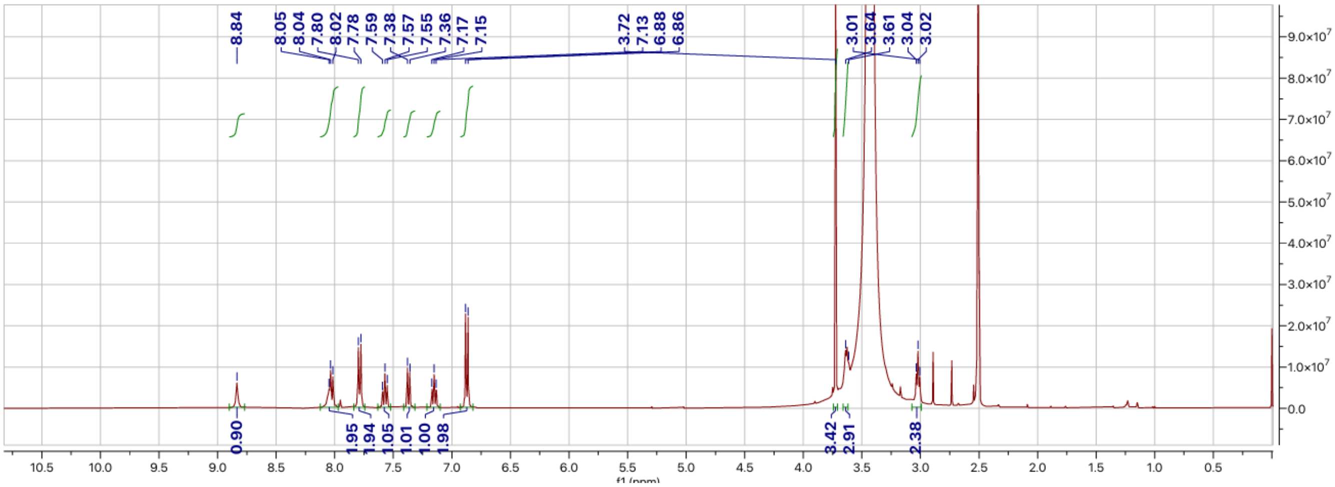

8.84 8.05 8.04 7.80 8.02 7.78 7.59 7.38 7.57 7.55 7.36 7.17 7.15 3.72 7.13 6.88 6.86 3.01 3.64 3.61 3.04 3.02
$9.0×10^7$
$8.0×10^7$
$7.0×10^7$
$6.0×10^7$
$5.0×10^7$
$4.0×10^7$
$3.0×10^7$
$2.0×10^7$
$1.0×10^7$
0.0
0.90 1.95 1.94 1.05 1.01 1.00 1.98 3.42 2.91 2.38
10.5 10.0 9.5 9.0 8.5 8.0 7.5 7.0 6.5 6.0 5.5 5.0 4.5 4.0 3.5 3.0 2.5 2.0 1.5 1.0 0.5
f1 (ppm)

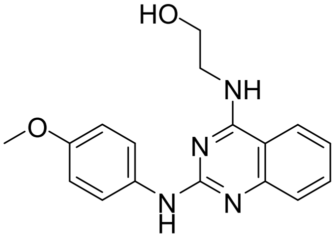

HO
NH
O
N
N
N
H

**20**

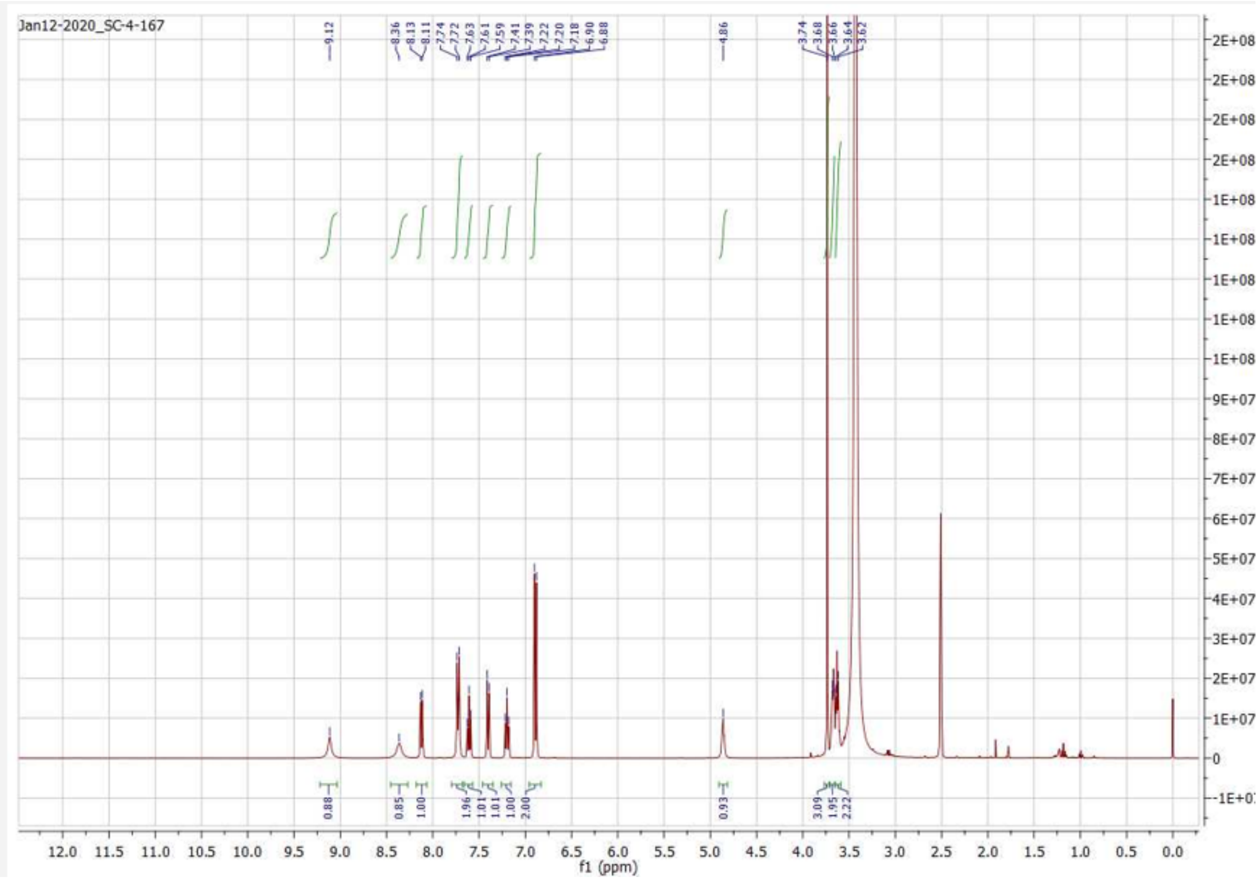

Jan12-2020_SC-4-167
9.12 8.36 8.13 8.11 7.74 7.72 7.63 7.61 7.59 7.41 7.39 7.22 7.20 7.18 6.90 6.88 4.86 3.74 3.68 3.66 3.64 3.62
2E+08
2E+08
2E+08
2E+08
1E+08
1E+08
1E+08
1E+08
1E+08
9E+07
8E+07
7E+07
6E+07
5E+07
4E+07
3E+07
2E+07
1E+07
0
-1E+0
0.88 0.85 1.00 1.96 1.01 1.01 1.00 2.00 0.93 3.09 1.95 2.22
12.0 11.5 11.0 10.5 10.0 9.5 9.0 8.5 8.0 7.5 7.0 6.5 6.0 5.5 5.0 4.5 4.0 3.5 3.0 2.5 2.0 1.5 1.0 0.5 0.0
f1 (ppm)

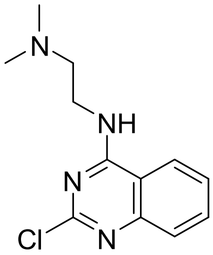

N
NH
N
N
Cl

**39**

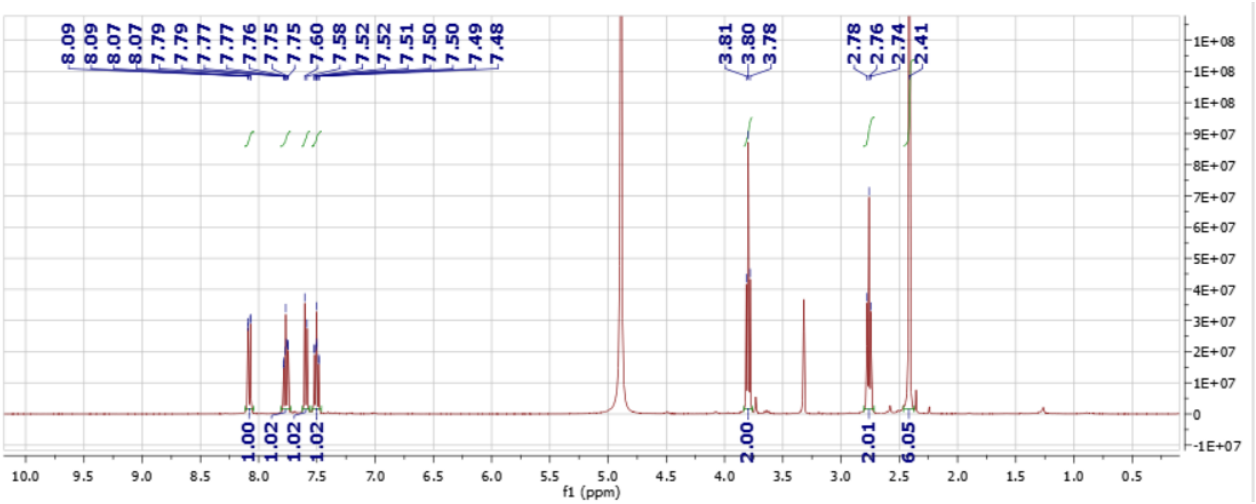

8.09
8.09
8.07
8.07
7.79
7.79
7.77
7.77
7.76
7.75
7.75
7.60
7.58
7.52
7.52
7.51
7.50
7.50
7.49
7.48
3.81
3.80
3.78
2.78
2.76
2.74
2.41
1E+08
1E+08
1E+08
9E+07
8E+07
7E+07
6E+07
5E+07
4E+07
3E+07
2E+07
1E+07
0
-1E+07
1.00
1.02
1.02
1.02
2.00
2.01
6.05
10.0
9.5
9.0
8.5
8.0
7.5
7.0
6.5
6.0
5.5
5.0
4.5
4.0
3.5
3.0
2.5
2.0
1.5
1.0
0.5
f1 (ppm)

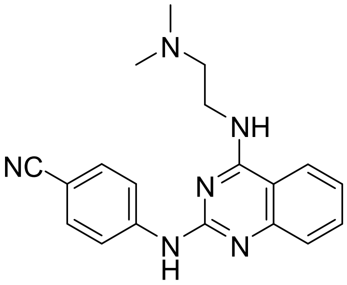

N
NH
NC
N
N
H
N

**40**

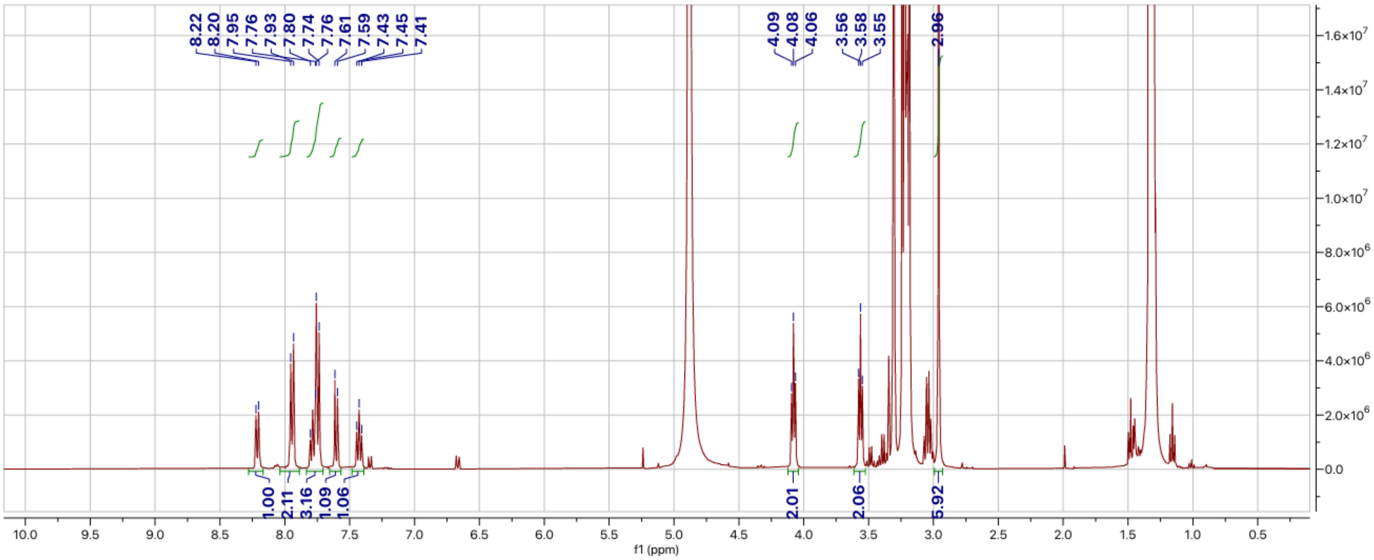

8.22
8.20
7.95
7.76
7.93
7.80
7.74
7.76
7.61
7.59
7.43
7.45
7.41
4.09
4.08
4.06
3.56
3.58
3.55
2.96
$1.6×10^7$
$1.4×10^7$
$1.2×10^7$
$1.0×10^7$
$8.0×10^6$
$6.0×10^6$
$4.0×10^6$
$2.0×10^6$
0.0
1.00
2.11
3.16
1.09
1.06
2.01
2.06
5.92
10.0 9.5 9.0 8.5 8.0 7.5 7.0 6.5 6.0 5.5 5.0 4.5 4.0 3.5 3.0 2.5 2.0 1.5 1.0 0.5
f1 (ppm)

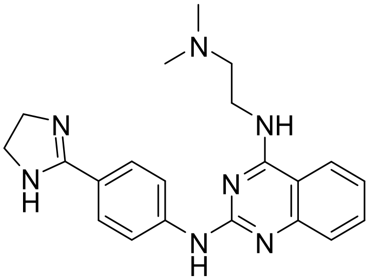

N
NH
N
N
H
N
N
N
H

**21**

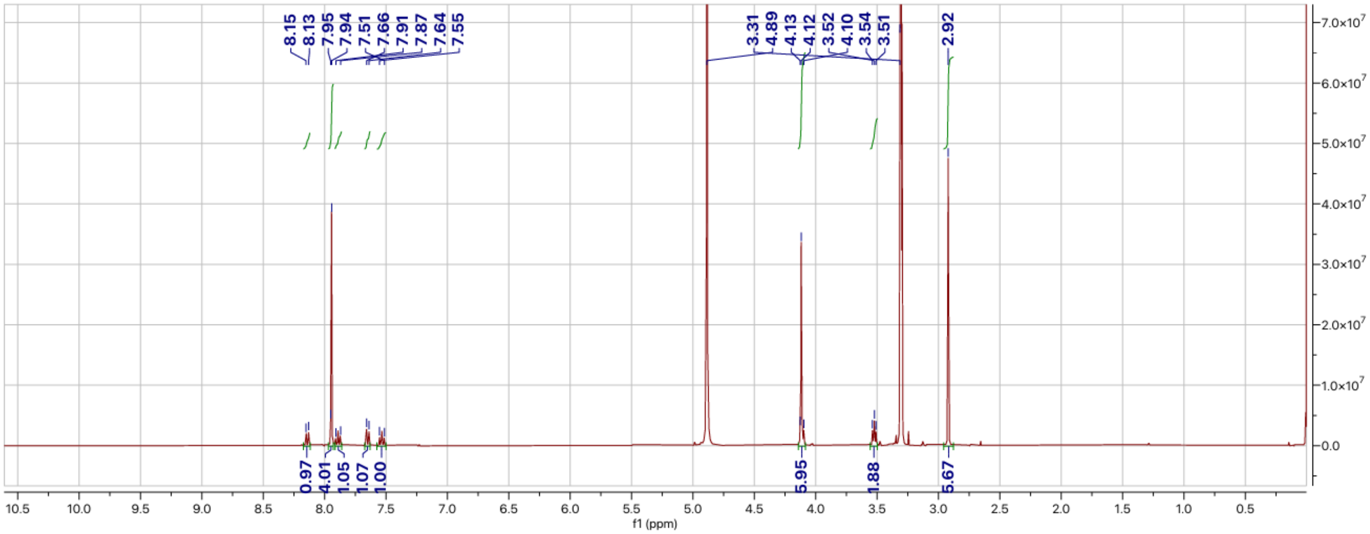

8.15
8.13
7.95
7.94
7.51
7.66
7.91
7.87
7.64
7.55
3.31
4.89
4.13
4.12
3.52
4.10
3.54
3.51
2.92
$7.0×10^7$
$6.0×10^7$
$5.0×10^7$
$4.0×10^7$
$3.0×10^7$
$2.0×10^7$
$1.0×10^7$
0.0
0.97
4.01
1.05
1.07
1.00
5.95
1.88
5.67
10.5 10.0 9.5 9.0 8.5 8.0 7.5 7.0 6.5 6.0 5.5 5.0 4.5 4.0 3.5 3.0 2.5 2.0 1.5 1.0 0.5
f1 (ppm)

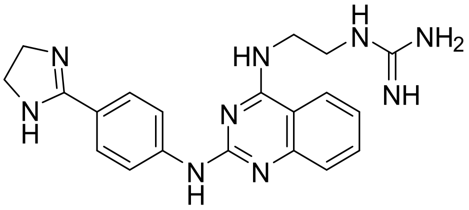

N
NH
HN
N
N
NH
H
N
NH
$NH_2$

**22**

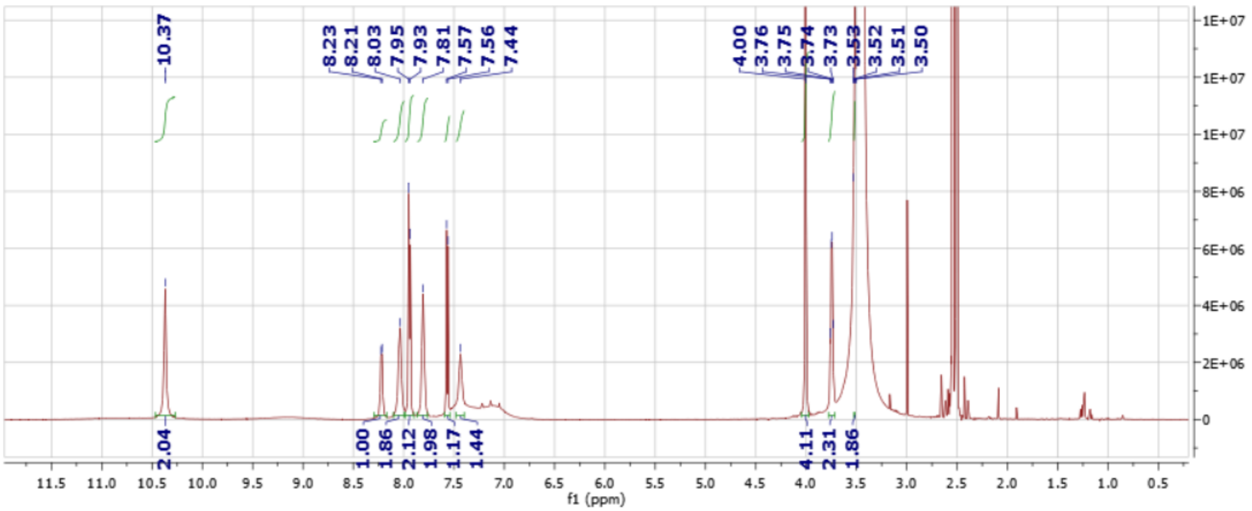

10.37
8.23
8.21
8.03
7.95
7.93
7.81
7.57
7.56
7.44
4.00
3.76
3.75
3.74
3.73
3.53
3.52
3.51
3.50
1E+07
1E+07
1E+07
8E+06
6E+06
4E+06
2E+06
0
2.04
1.00
1.86
2.12
1.98
1.17
1.44
4.11
2.31
1.86
11.5 11.0 10.5 10.0 9.5 9.0 8.5 8.0 7.5 7.0 6.5 6.0 5.5 5.0 4.5 4.0 3.5 3.0 2.5 2.0 1.5 1.0 0.5
f1 (ppm)

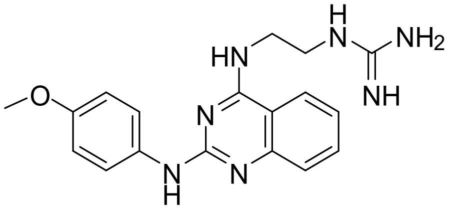

O
NH
HN
N
N
H
N
NH
$NH_2$

**23**

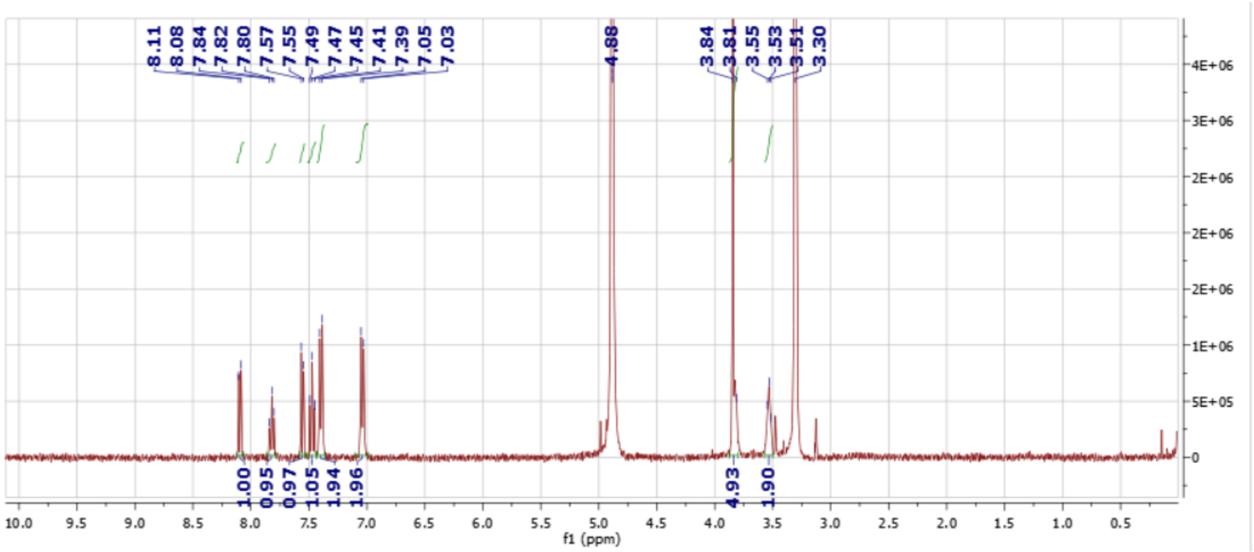

8.11
8.08
7.84
7.82
7.80
7.57
7.55
7.49
7.47
7.45
7.41
7.39
7.05
7.03
4.88
3.84
3.81
3.55
3.53
3.51
3.30
4E+06
3E+06
2E+06
2E+06
2E+06
1E+06
5E+05
0
1.00
0.95
0.97
1.05
1.94
1.96
4.93
1.90
10.0 9.5 9.0 8.5 8.0 7.5 7.0 6.5 6.0 5.5 5.0 4.5 4.0 3.5 3.0 2.5 2.0 1.5 1.0 0.5
f1 (ppm)

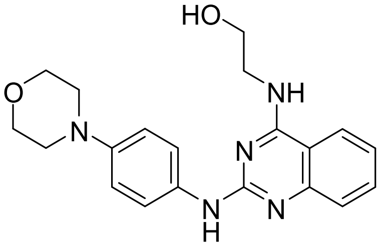

HO
NH
O
N
N
N
N
H

**24**

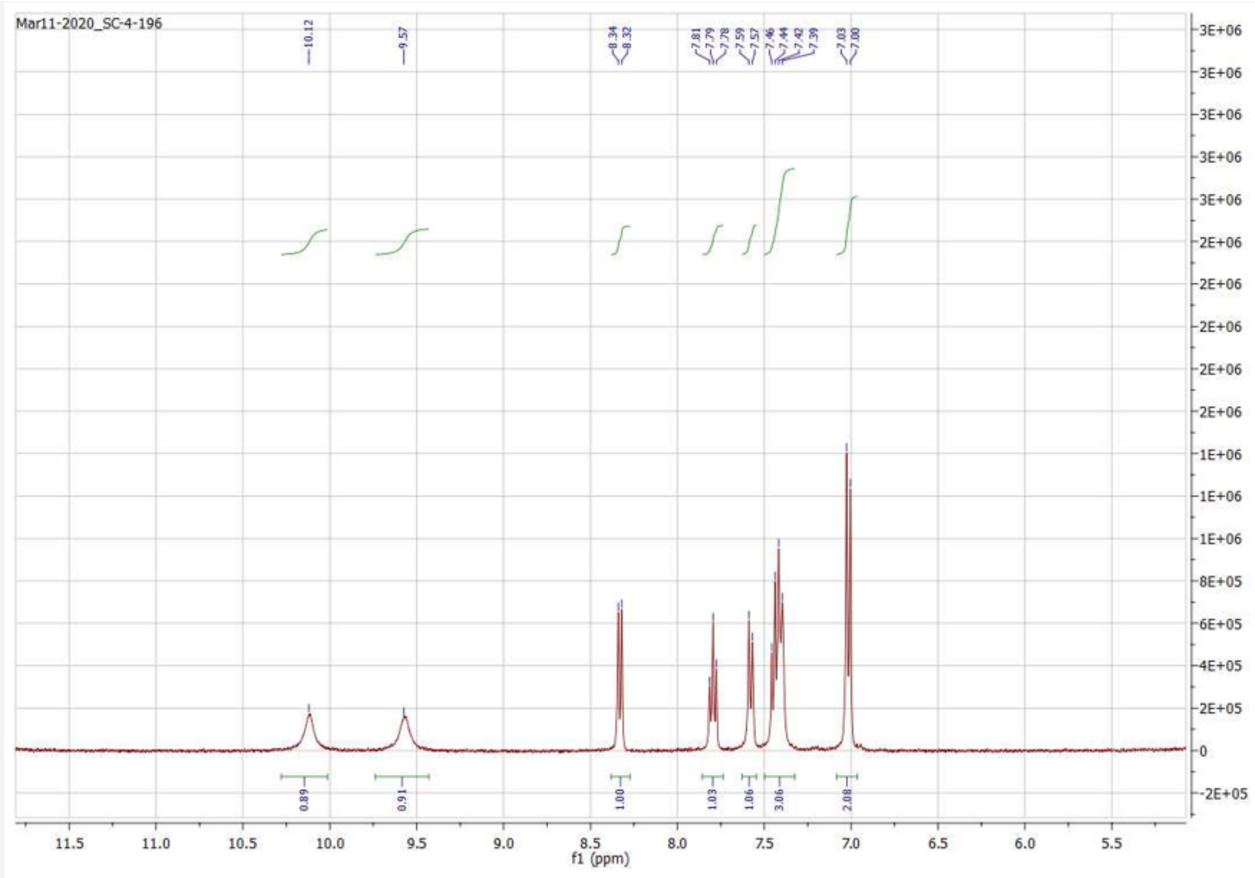

Mar11-2020_SC-4-196
10.12
9.57
8.34
8.32
7.81
7.79
7.78
7.59
7.57
7.46
7.44
7.42
7.39
7.03
7.00
3E+06
3E+06
3E+06
3E+06
3E+06
2E+06
2E+06
2E+06
2E+06
2E+06
1E+06
1E+06
1E+06
8E+05
6E+05
4E+05
2E+05
0
-2E+05
0.89
0.91
1.00
1.03
1.06
3.06
2.08
11.5
11.0
10.5
10.0
9.5
9.0
8.5
8.0
7.5
7.0
6.5
6.0
5.5
f1 (ppm)

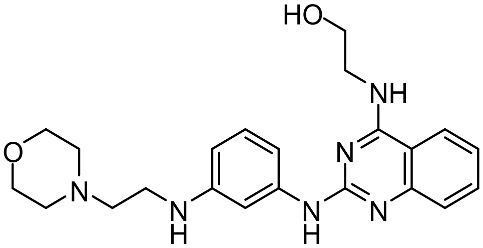

HO
NH
N
N
N
H
N
H
N
O

**25**

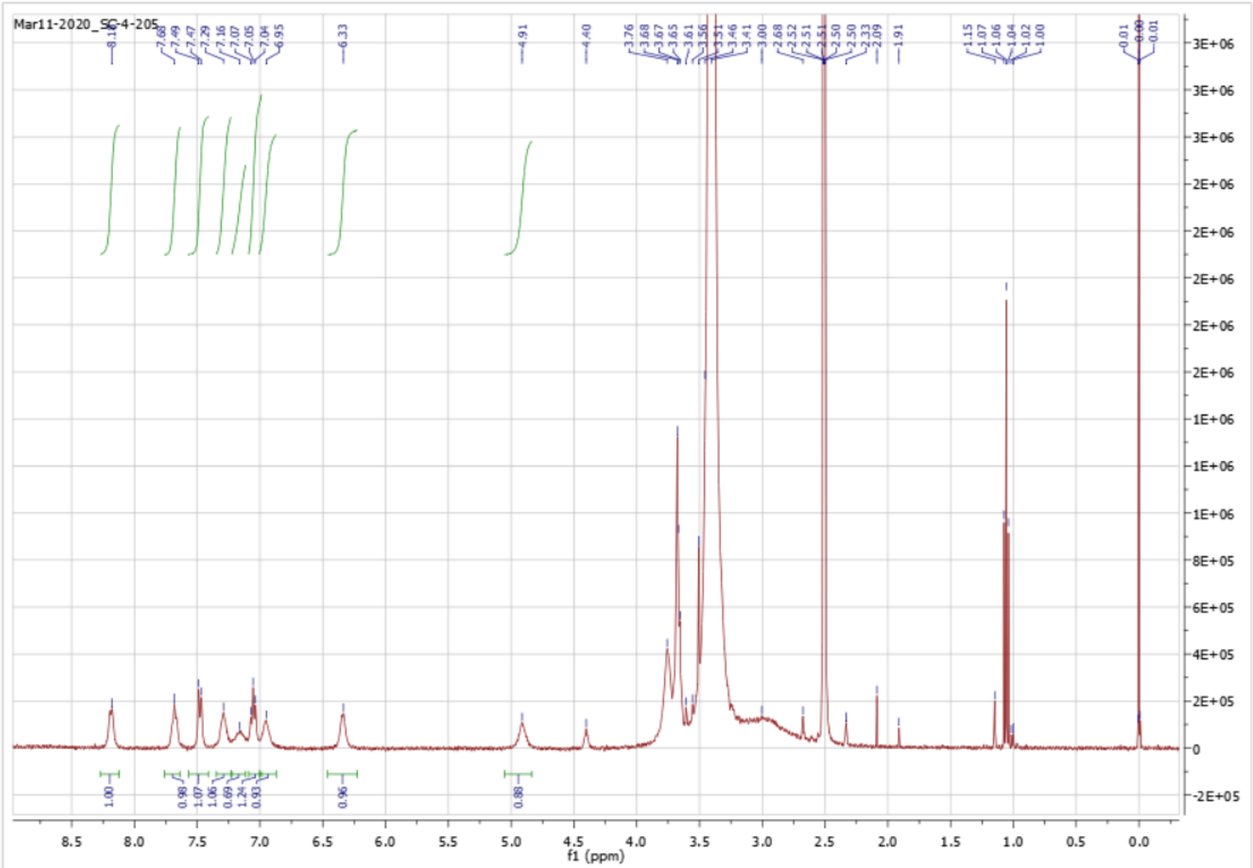

Mar11-2020_SC-4-205
8.18 7.68 7.49 7.47 7.29 7.16 7.07 7.05 7.04 6.95 6.33 4.91 4.40 3.76 3.68 3.67 3.65 3.61 3.56 3.51 3.46 3.41 3.00 2.68 2.52 2.51 2.51 2.50 2.50 2.33 2.09 1.91 1.15 1.07 1.06 1.04 1.02 1.00 0.01 0.00 0.01
3E+06
3E+06
3E+06
2E+06
2E+06
2E+06
2E+06
2E+06
1E+06
1E+06
1E+06
8E+05
6E+05
4E+05
2E+05
0
-2E+05
1.00 0.98 1.07 1.06 0.69 1.24 0.93 0.96 0.88
8.5 8.0 7.5 7.0 6.5 6.0 5.5 5.0 4.5 4.0 3.5 3.0 2.5 2.0 1.5 1.0 0.5 0.0
f1 (ppm)

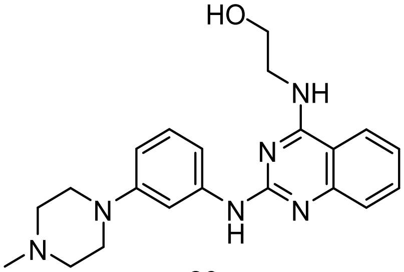

HO
NH
N
N
N
H
N
N

**26**

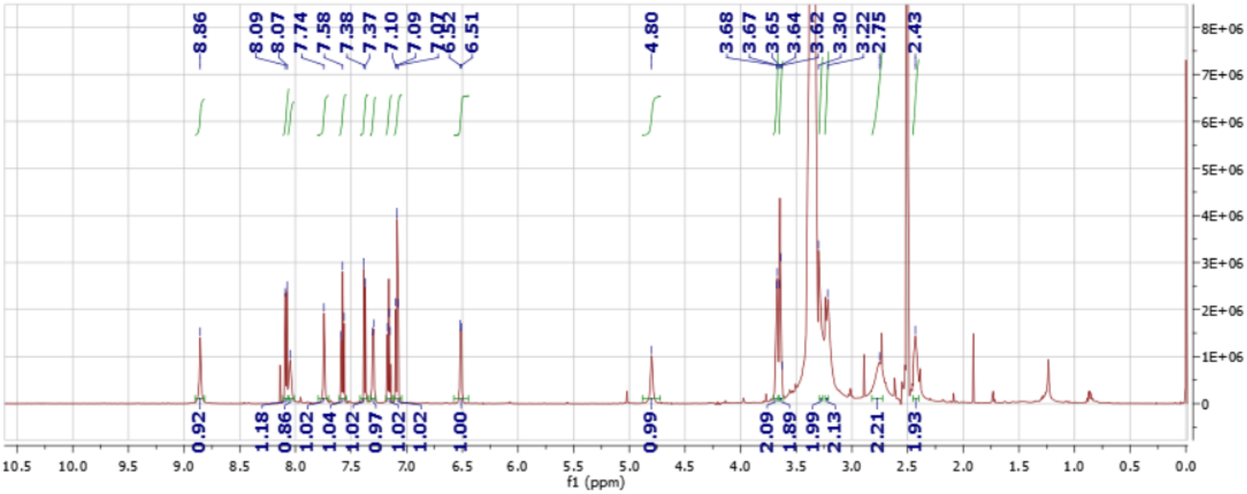

8.86
8.09
8.07
7.74
7.58
7.38
7.37
7.10
7.09
7.07
6.52
6.51
4.80
3.68
3.67
3.65
3.64
3.62
3.30
3.22
2.75
2.43
8E+06
7E+06
6E+06
5E+06
4E+06
3E+06
2E+06
1E+06
0
0.92
1.18
0.86
1.02
1.04
1.02
0.97
1.02
1.02
1.00
0.99
2.09
1.89
1.99
2.13
2.21
1.93
10.5
10.0
9.5
9.0
8.5
8.0
7.5
7.0
6.5
6.0
5.5
5.0
4.5
4.0
3.5
3.0
2.5
2.0
1.5
1.0
0.5
0.0
f1 (ppm)

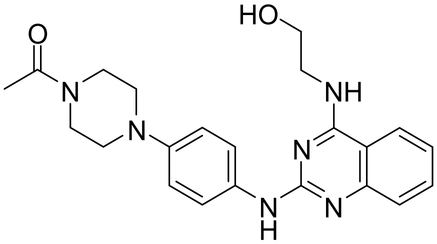

O
HO
N
NH
N
N
N
H
N

**27**

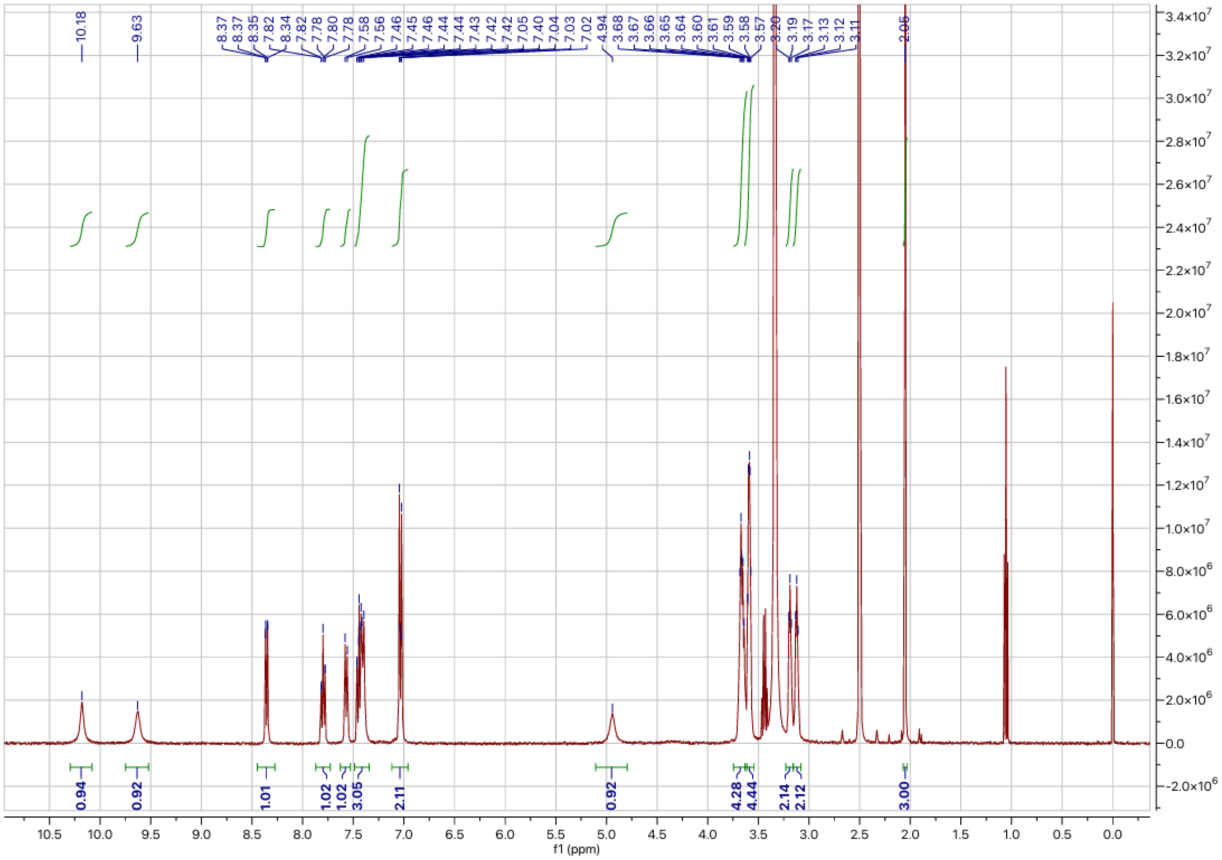

10.18
9.63
8.37
8.37
8.35
7.82
8.34
7.82
7.78
7.80
7.78
7.58
7.56
7.46
7.45
7.46
7.44
7.44
7.43
7.42
7.42
7.05
7.40
7.04
7.03
7.02
4.94
3.68
3.67
3.66
3.65
3.64
3.60
3.61
3.59
3.58
3.57
3.20
3.19
3.17
3.13
3.12
3.11
2.05
$3.4×10^7$
$3.2×10^7$
$3.0×10^7$
$2.8×10^7$
$2.6×10^7$
$2.4×10^7$
$2.2×10^7$
$2.0×10^7$
$1.8×10^7$
$1.6×10^7$
$1.4×10^7$
$1.2×10^7$
$1.0×10^7$
$8.0×10^6$
$6.0×10^6$
$4.0×10^6$
$2.0×10^6$
0.0
$-2.0×10^6$
0.94
0.92
1.01
1.02
1.02
3.05
2.11
0.92
4.28
4.44
2.14
2.12
3.00
10.5 10.0 9.5 9.0 8.5 8.0 7.5 7.0 6.5 6.0 5.5 5.0 4.5 4.0 3.5 3.0 2.5 2.0 1.5 1.0 0.5 0.0
f1 (ppm)

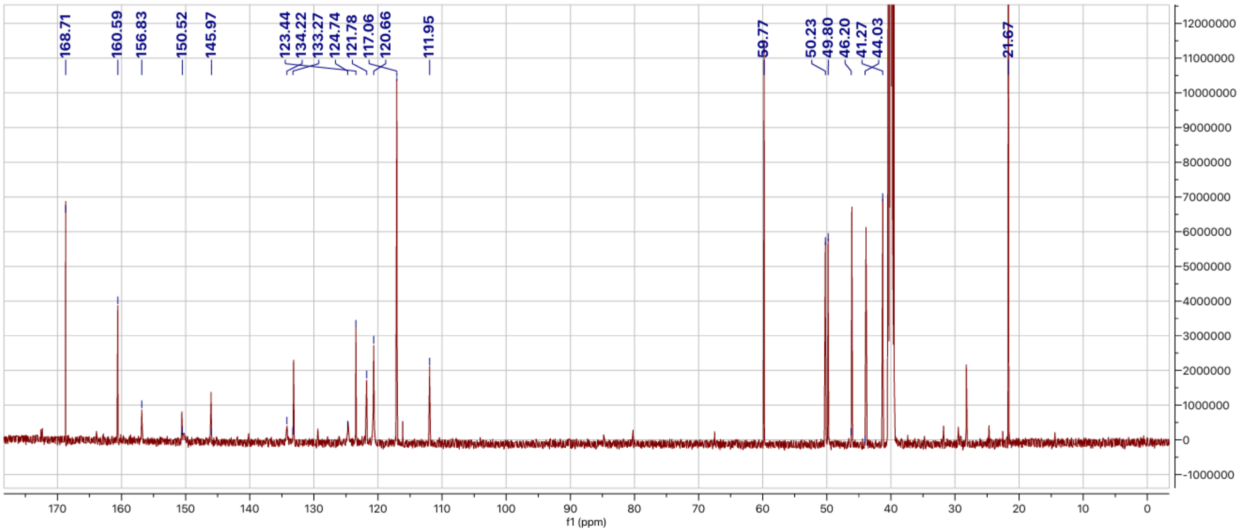

168.71
160.59
156.83
150.52
145.97
123.44
134.22
133.27
124.74
121.78
117.06
120.66
111.95
59.77
50.23
49.80
46.20
41.27
44.03
21.67
12000000
11000000
10000000
9000000
8000000
7000000
6000000
5000000
4000000
3000000
2000000
1000000
0
-1000000
170 160 150 140 130 120 110 100 90 80 70 60 50 40 30 20 10 0
f1 (ppm)

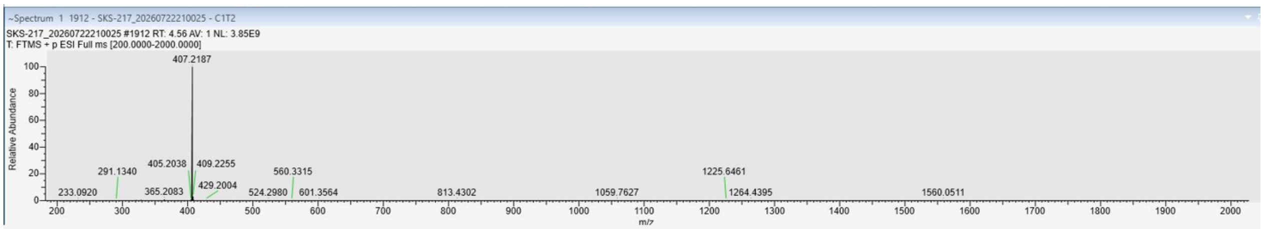

~Spectrum 1 1912 - SKS-217_20260722210025 - C1T2
SKS-217_20260722210025 #1912 RT: 4.56 AV: 1 NL: 3.85E9
T: FTMS + p ESI Full ms [200.0000-2000.0000]
Relative Abundance
100 80 60 40 20 0
407.2187
405.2038 409.2255
291.1340 560.3315 1225.6461
233.0920 365.2083 429.2004 524.2980 601.3564 813.4302 1059.7627 1264.4395 1560.0511
200 300 400 500 600 700 800 900 1000 1100 1200 1300 1400 1500 1600 1700 1800 1900 2000
m/z

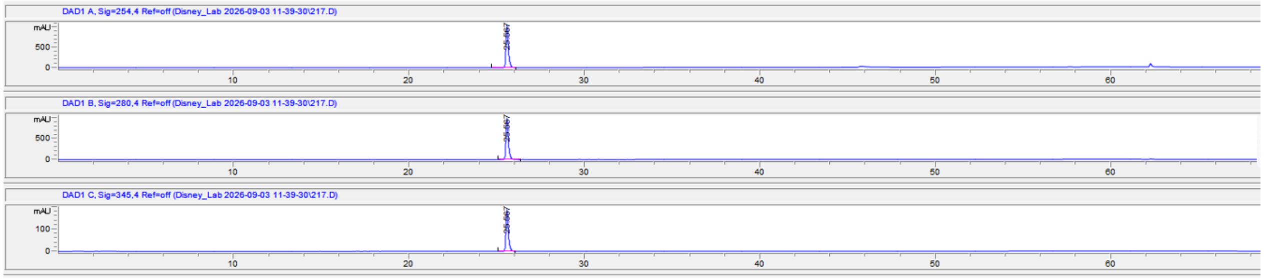

DAD1 A, Sig=254,4 Ref=off (Disney_Lab 2026-09-03 11-39-30\217.D)
mAU 500 0
25.567
10 20 30 40 50 60
DAD1 B, Sig=280,4 Ref=off (Disney_Lab 2026-09-03 11-39-30\217.D)
mAU 500 0
25.567
10 20 30 40 50 60
DAD1 C, Sig=345,4 Ref=off (Disney_Lab 2026-09-03 11-39-30\217.D)
mAU 100 0
25.567
10 20 30 40 50 60

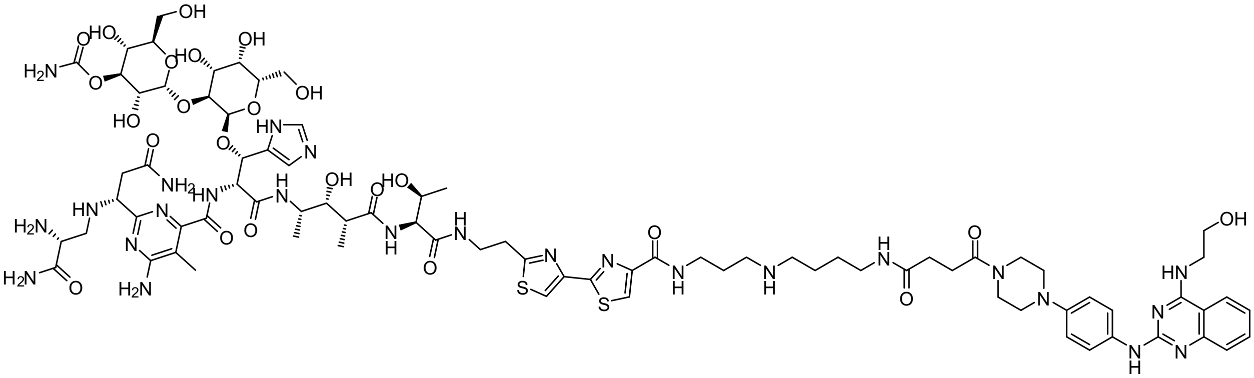

OH
HO
O
$H_2N$
O
O
HO
O
HO
OH
OH
O
O
HN
N
O
$NH_2$
HN
HN
$H_2N$
$H_2N$
O
N
N
$H_2N$
O
O
H
N
OH
O
HO
N
H
O
H
N
N
S
N
S
O
N
H
N
H
H
N
O
O
N
N
N
H
N
N
HN
OH

**28**

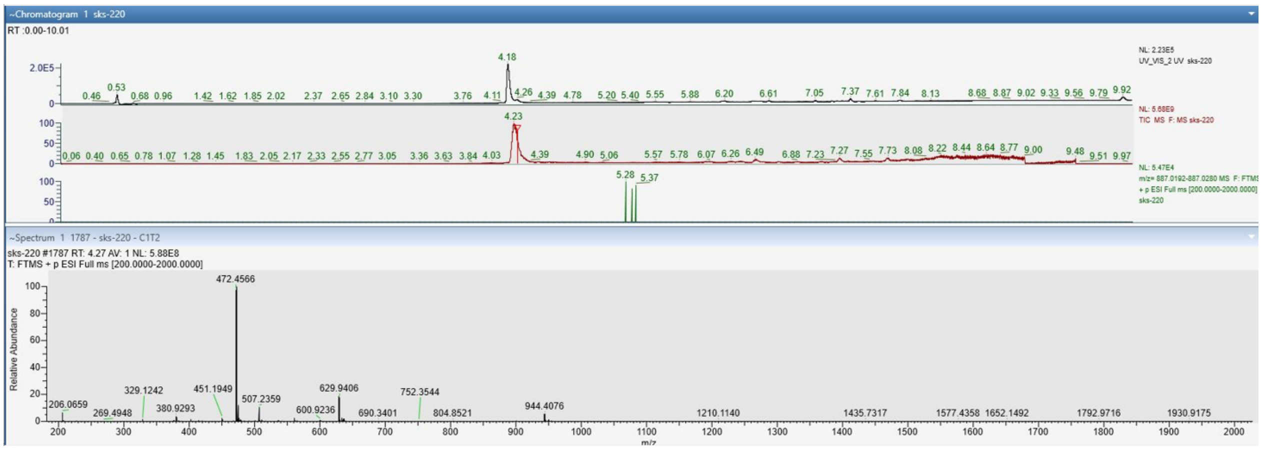

~Chromatogram 1 sks-220
RT :0.00-10.01
2.0E5 0
0.46 0.53 0.68 0.96 1.42 1.62 1.85 2.02 2.37 2.65 2.84 3.10 3.30 3.76 4.11 4.18 4.26 4.39 4.78 5.20 5.40 5.55 5.88 6.20 6.61 7.05 7.37 7.61 7.84 8.13 8.68 8.87 9.02 9.33 9.56 9.79 9.92
NL: 2.23E5
UV_VIS_2 UV sks-220
100 50 0
0.06 0.40 0.65 0.78 1.07 1.28 1.45 1.83 2.05 2.17 2.33 2.55 2.77 3.05 3.36 3.63 3.84 4.03 4.23 4.39 4.90 5.06 5.57 5.78 6.07 6.26 6.49 6.88 7.23 7.27 7.55 7.73 8.08 8.22 8.44 8.64 8.77 9.00 9.48 9.51 9.97
NL: 5.68E9
TIC MS F: MS sks-220
100 50 0
5.28 5.37
NL: 5.47E4
m/z= 887.0192-887.0280 MS F: FTMS
+ p ESI Full ms [200.0000-2000.0000]
sks-220
~Spectrum 1 1787 - sks-220 - C1T2
sks-220 #1787 RT: 4.27 AV: 1 NL: 5.88E8
T: FTMS + p ESI Full ms [200.0000-2000.0000]
Relative Abundance
100 80 60 40 20 0
472.4566
206.0659 269.4948 329.1242 380.9293 451.1949 507.2359 600.9236 629.9406 690.3401 752.3544 804.8521 944.4076 1210.1140 1435.7317 1577.4358 1652.1492 1792.9716 1930.9175
200 300 400 500 600 700 800 900 1000 1100 1200 1300 1400 1500 1600 1700 1800 1900 2000
m/z

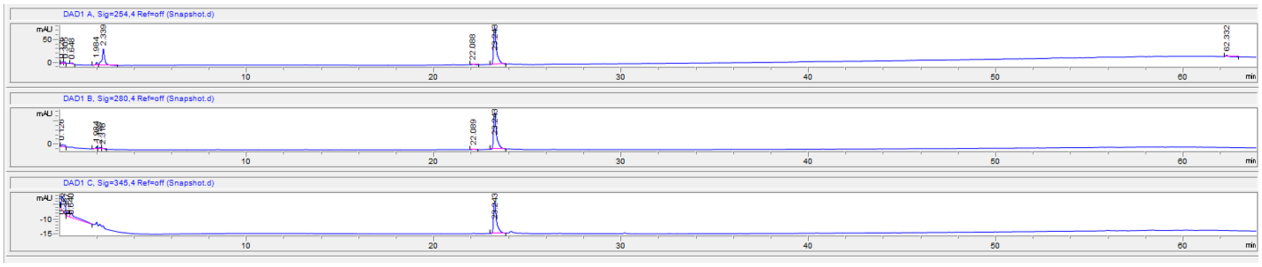

DAD1 A, Sig=254,4 Ref=off (Snapshot.d)
mAU 50 0
0.648 1.984 2.339 22.088 23.243 62.332
10 20 30 40 50 60 min
DAD1 B, Sig=280,4 Ref=off (Snapshot.d)
mAU 0
0.126 1.984 2.316 22.089 23.243
10 20 30 40 50 60 min
DAD1 C, Sig=345,4 Ref=off (Snapshot.d)
mAU -10 -15
0.640 23.243
10 20 30 40 50 60 min

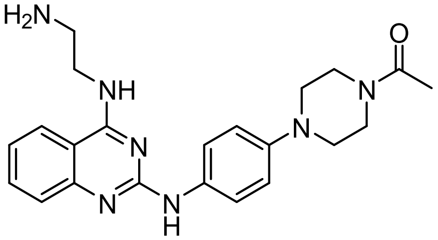

$H_2N$
NH
N
N
N
H
N
N
O

**41**

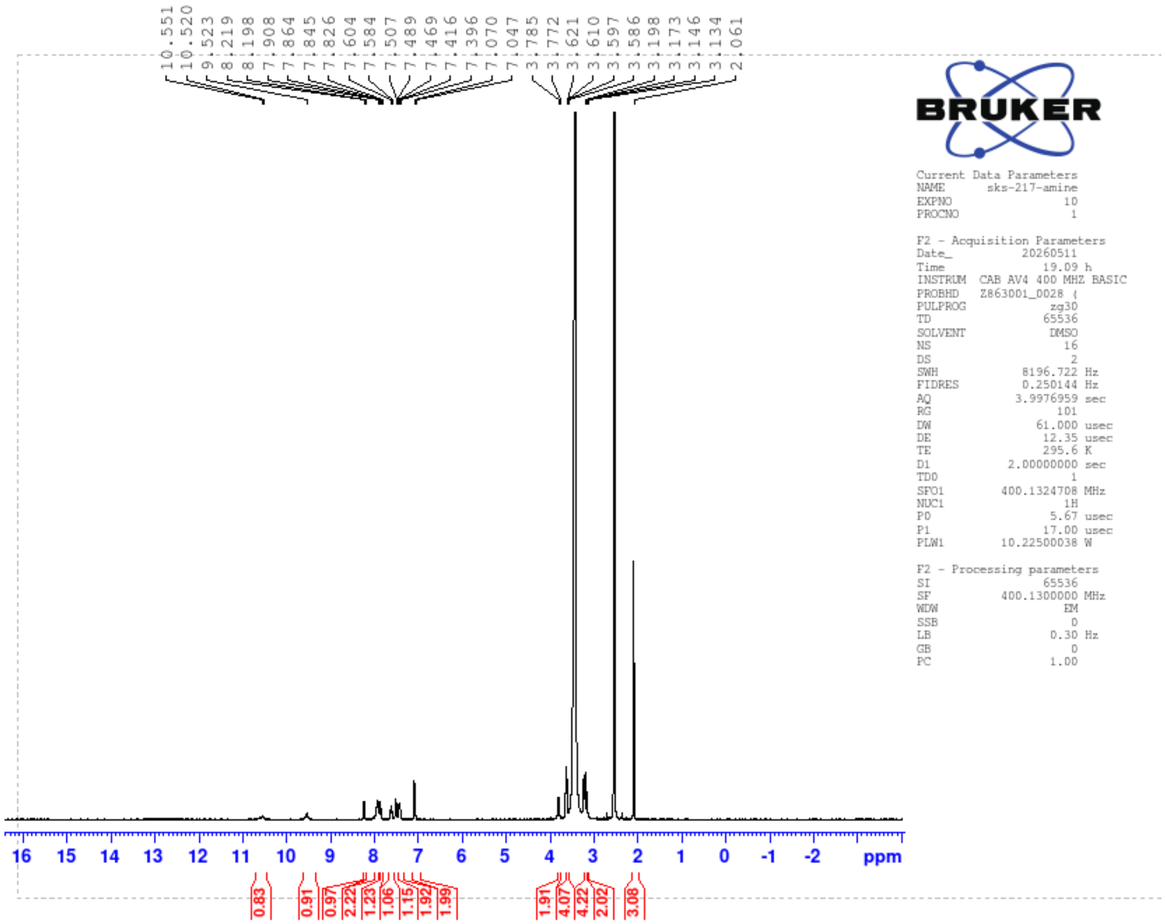

10.551
10.520
9.523
8.219
8.198
7.908
7.864
7.845
7.826
7.604
7.584
7.507
7.489
7.469
7.416
7.396
7.070
7.047
3.785
3.772
3.621
3.610
3.597
3.586
3.198
3.173
3.146
3.134
2.061
BRUKER
Current Data Parameters
NAME sks-217-amine
EXPNO 10
PROCNO 1
F2 - Acquisition Parameters
Date_ 20260511
Time 19.09 h
INSTRUM CAB AV4 400 MHZ BASIC
PROBHD Z863001_0028 (
PULPROG zg30
TD 65536
SOLVENT DMSO
NS 16
DS 2
SWH 8196.722 Hz
FIDRES 0.250144 Hz
AQ 3.9976959 sec
RG 101
DW 61.000 usec
DE 12.35 usec
TE 295.6 K
D1 2.00000000 sec
TD0 1
SFO1 400.1324708 MHz
NUC1 1H
P0 5.67 usec
P1 17.00 usec
PLW1 10.22500038 W
F2 - Processing parameters
SI 65536
SF 400.1300000 MHz
WDW EM
SSB 0
LB 0.30 Hz
GB 0
PC 1.00
16 15 14 13 12 11 10 9 8 7 6 5 4 3 2 1 0 -1 -2 ppm
0.83
0.91
0.97
2.22
1.23
1.06
1.15
1.92
1.99
1.91
4.07
4.22
2.02
3.08

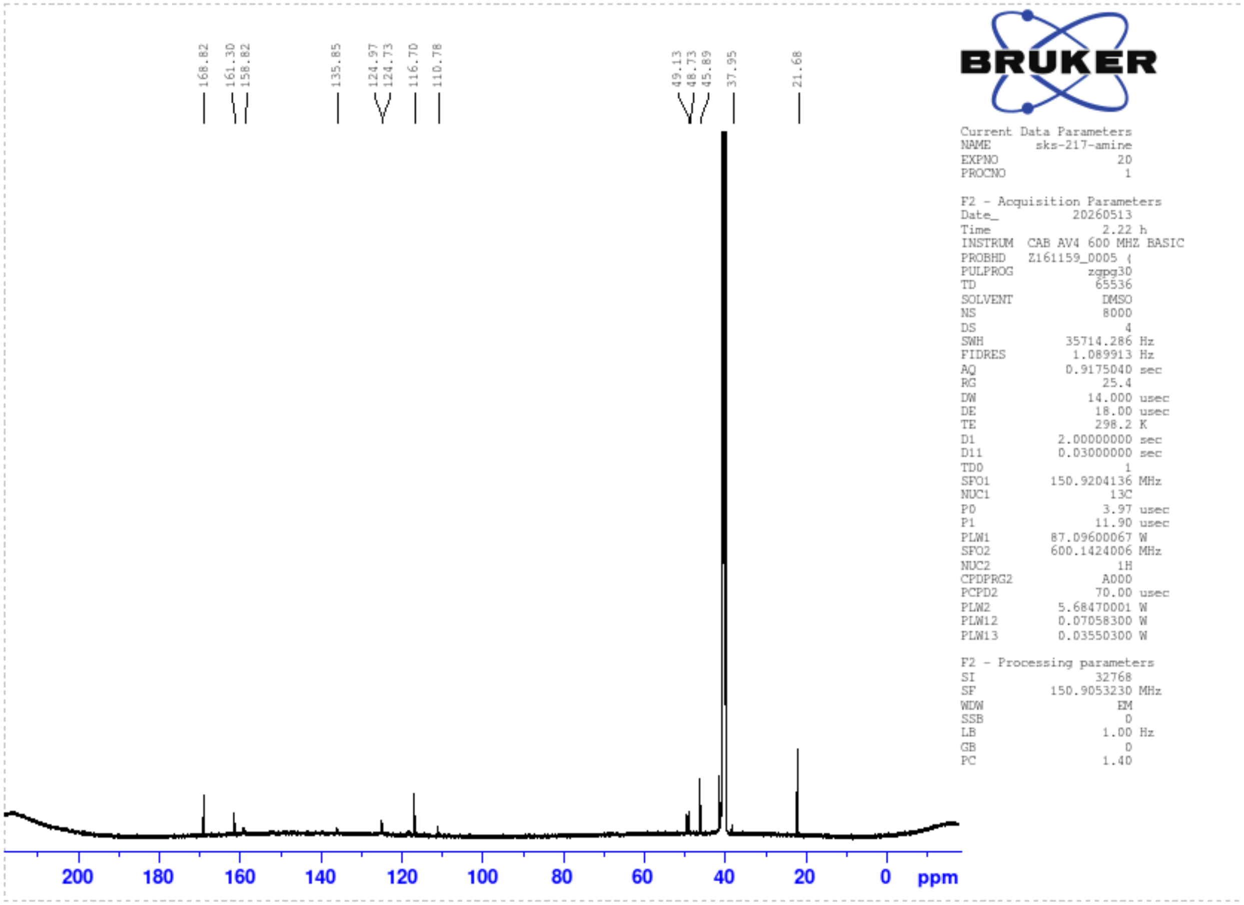

168.82
161.30
158.82
135.85
124.97
124.73
116.70
110.78
49.13
48.73
45.89
37.95
21.68
200 180 160 140 120 100 80 60 40 20 0 ppm
BRUKER
Current Data Parameters
NAME sks-217-amine
EXPNO 20
PROCNO 1
F2 - Acquisition Parameters
Date_ 20260513
Time 2.22 h
INSTRUM CAB AV4 600 MHZ BASIC
PROBHD Z161159_0005 (
PULPROG zgpg30
TD 65536
SOLVENT DMSO
NS 8000
DS 4
SWH 35714.286 Hz
FIDRES 1.089913 Hz
AQ 0.9175040 sec
RG 25.4
DW 14.000 usec
DE 18.00 usec
TE 298.2 K
D1 2.00000000 sec
D11 0.03000000 sec
TD0 1
SFO1 150.9204136 MHz
NUC1 13C
P0 3.97 usec
P1 11.90 usec
PLW1 87.09600067 W
SFO2 600.1424006 MHz
NUC2 1H
CPDPRG2 A000
PCPD2 70.00 usec
PLW2 5.68470001 W
PLW12 0.07058300 W
PLW13 0.03550300 W
F2 - Processing parameters
SI 32768
SF 150.9053230 MHz
WDW EM
SSB 0
LB 1.00 Hz
GB 0
PC 1.40

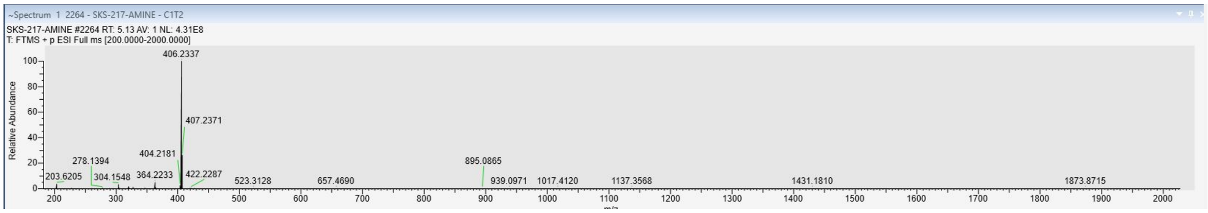

~Spectrum 1 2264 - SKS-217-AMINE - C1T2
SKS-217-AMINE #2264 RT: 5.13 AV: 1 NL: 4.31E8
T: FTMS + p ESI Full ms [200.0000-2000.0000]
Relative Abundance
100 80 60 40 20 0
203.6205
278.1394
304.1548
364.2233
404.2181
406.2337
407.2371
422.2287
523.3128
657.4690
895.0865
939.0971
1017.4120
1137.3568
1431.1810
1873.8715
200 300 400 500 600 700 800 900 1000 1100 1200 1300 1400 1500 1600 1700 1800 1900 2000

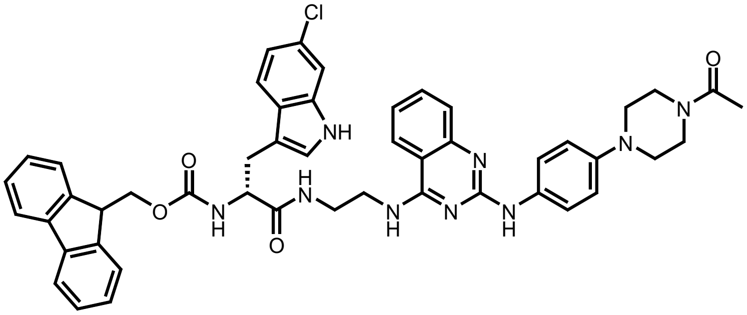

Cl
NH
O
O
N
H
O
H
N
N
H
N
N
N
H
N
N
O

**42**

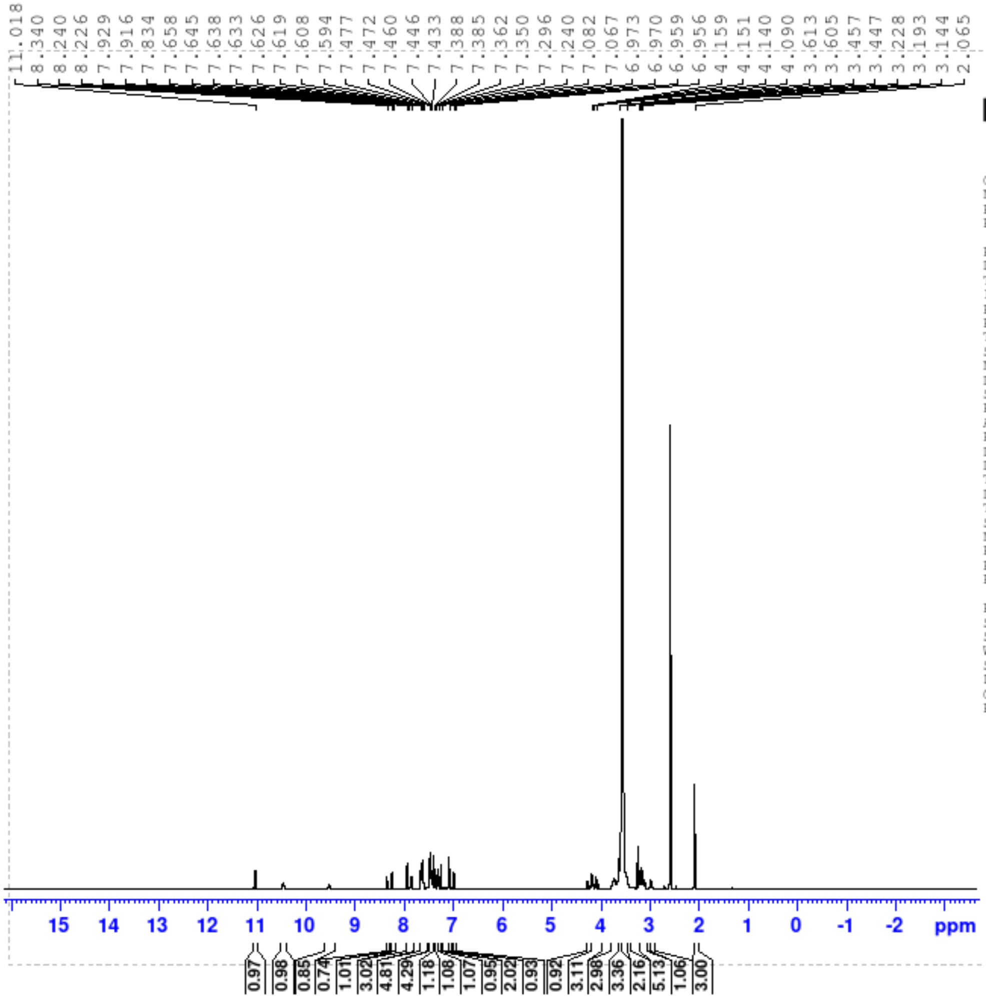

BRUKER

Current Data Parameters

| | |
|---|---|
| NAME | sks-217-cltrp-fmoc |
| EXPNO | 10 |
| PROCNO | 1 |

F2 - Acquisition Parameters

| | | |
|---|---|---|
| Date_ | 20260515 | |
| Time | 20.04 | h |
| INSTRUM | CAB AV4 600 MHZ BASIC | |
| PROBHD | Z161159_0005 ( | |
| PULPROG | zg30 | |
| TD | 65536 | |
| SOLVENT | DMSO | |
| NS | 16 | |
| DS | 2 | |
| SWH | 11904.762 | Hz |
| FIDRES | 0.363304 | Hz |
| AQ | 2.7525120 | sec |
| RG | 16 | |
| DW | 42.000 | usec |
| DE | 14.42 | usec |
| TE | 298.2 | K |
| D1 | 2.00000000 | sec |
| TD0 | 1 | |
| SFO1 | 600.1437061 | MHz |
| NUC1 | 1H | |
| P0 | 2.60 | usec |
| P1 | 7.80 | usec |
| PLW1 | 5.68470001 | W |

F2 - Processing parameters

| | | |
|---|---|---|
| SI | 65536 | |
| SF | 600.1399688 | MHz |
| WDW | EM | |
| SSB | 0 | |
| LB | 0.30 | Hz |
| GB | 0 | |
| PC | 1.00 | |

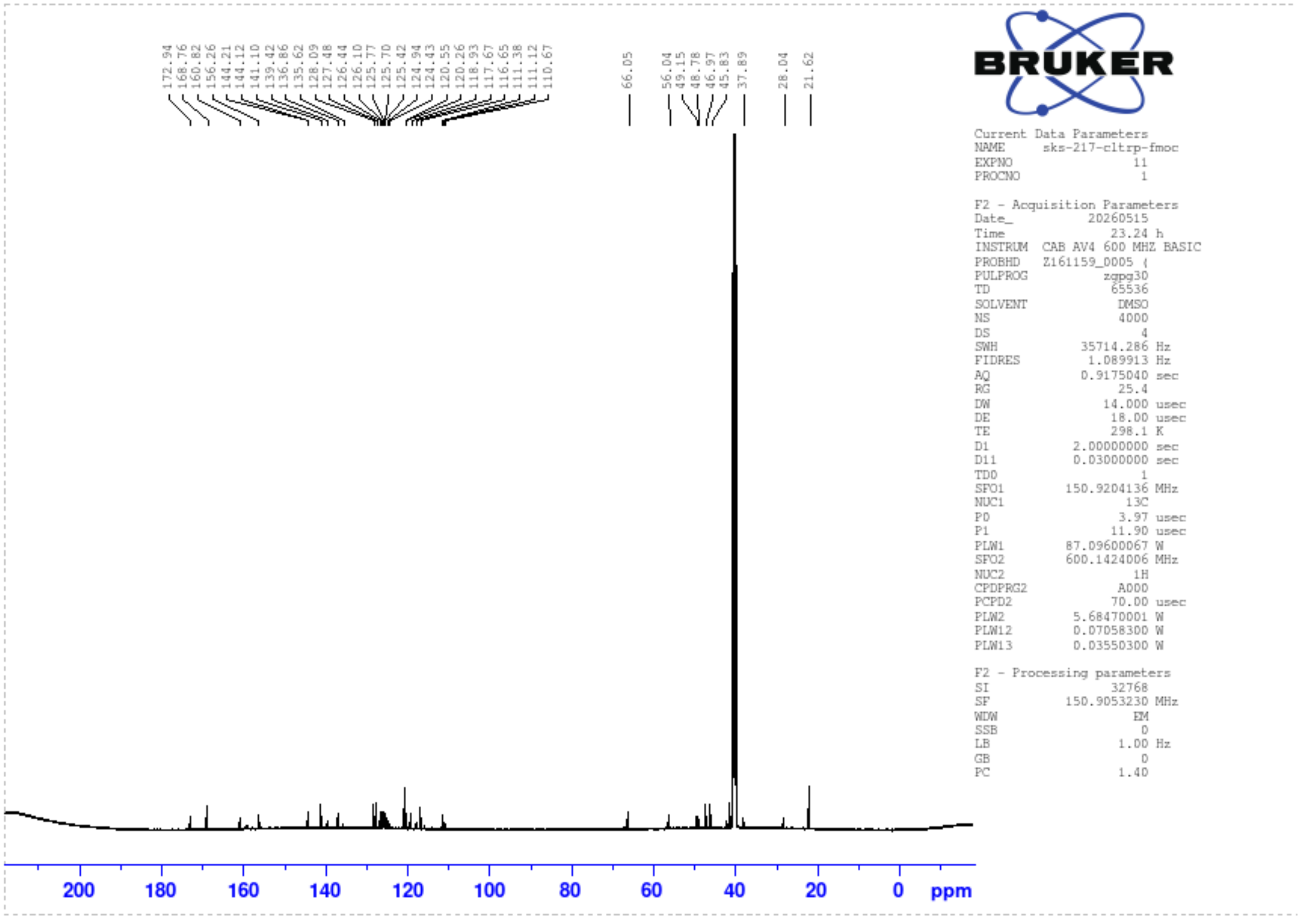

172.94
168.76
160.82
156.26
144.21
144.12
141.10
139.42
136.86
135.62
128.09
127.48
126.44
126.10
125.77
125.70
125.42
124.94
124.43
120.55
120.26
118.93
117.67
116.65
111.38
111.12
110.67
66.05
56.04
49.15
48.78
46.97
45.83
37.89
28.04
21.62
200 180 160 140 120 100 80 60 40 20 0 ppm
BRUKER
Current Data Parameters
NAME sks-217-cltrp-fmoc
EXPNO 11
PROCNO 1
F2 - Acquisition Parameters
Date_ 20260515
Time 23.24 h
INSTRUM CAB AV4 600 MHZ BASIC
PROBHD Z161159_0005 (
PULPROG zgpg30
TD 65536
SOLVENT DMSO
NS 4000
DS 4
SWH 35714.286 Hz
FIDRES 1.089913 Hz
AQ 0.9175040 sec
RG 25.4
DW 14.000 usec
DE 18.00 usec
TE 298.1 K
D1 2.00000000 sec
D11 0.03000000 sec
TD0 1
SFO1 150.9204136 MHz
NUC1 13C
P0 3.97 usec
P1 11.90 usec
PLW1 87.09600067 W
SFO2 600.1424006 MHz
NUC2 1H
CPDPRG2 A000
PCPD2 70.00 usec
PLW2 5.68470001 W
PLW12 0.07058300 W
PLW13 0.03550300 W
F2 - Processing parameters
SI 32768
SF 150.9053230 MHz
WDW EM
SSB 0
LB 1.00 Hz
GB 0
PC 1.40

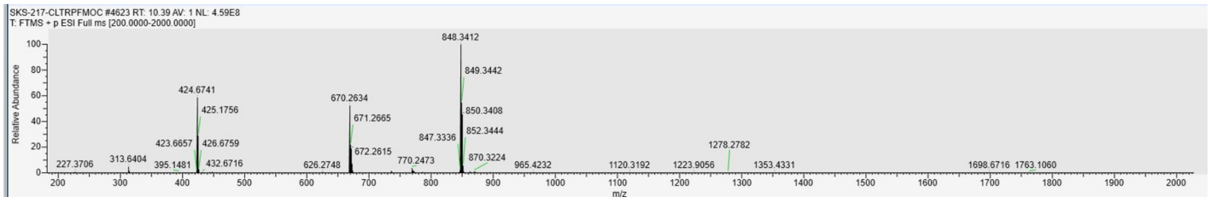

SKS-217-CLTRPFMOC #4623 RT: 10.39 AV: 1 NL: 4.59E8
T: FTMS + p ESI Full ms [200.0000-2000.0000]
Relative Abundance
100
80
60
40
20
0
227.3706
313.6404
395.1481
423.6657
424.6741
425.1756
426.6759
432.6716
626.2748
670.2634
671.2665
672.2615
770.2473
847.3336
848.3412
849.3442
850.3408
852.3444
870.3224
965.4232
1120.3192
1223.9056
1278.2782
1353.4331
1698.6716
1763.1060
200 300 400 500 600 700 800 900 1000 1100 1200 1300 1400 1500 1600 1700 1800 1900 2000
m/z

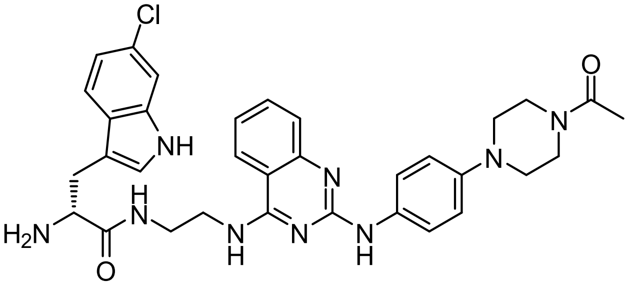

Cl
NH
$H_2N$
O
H
N
N
H
N
N
N
H
N
N
O

**29**

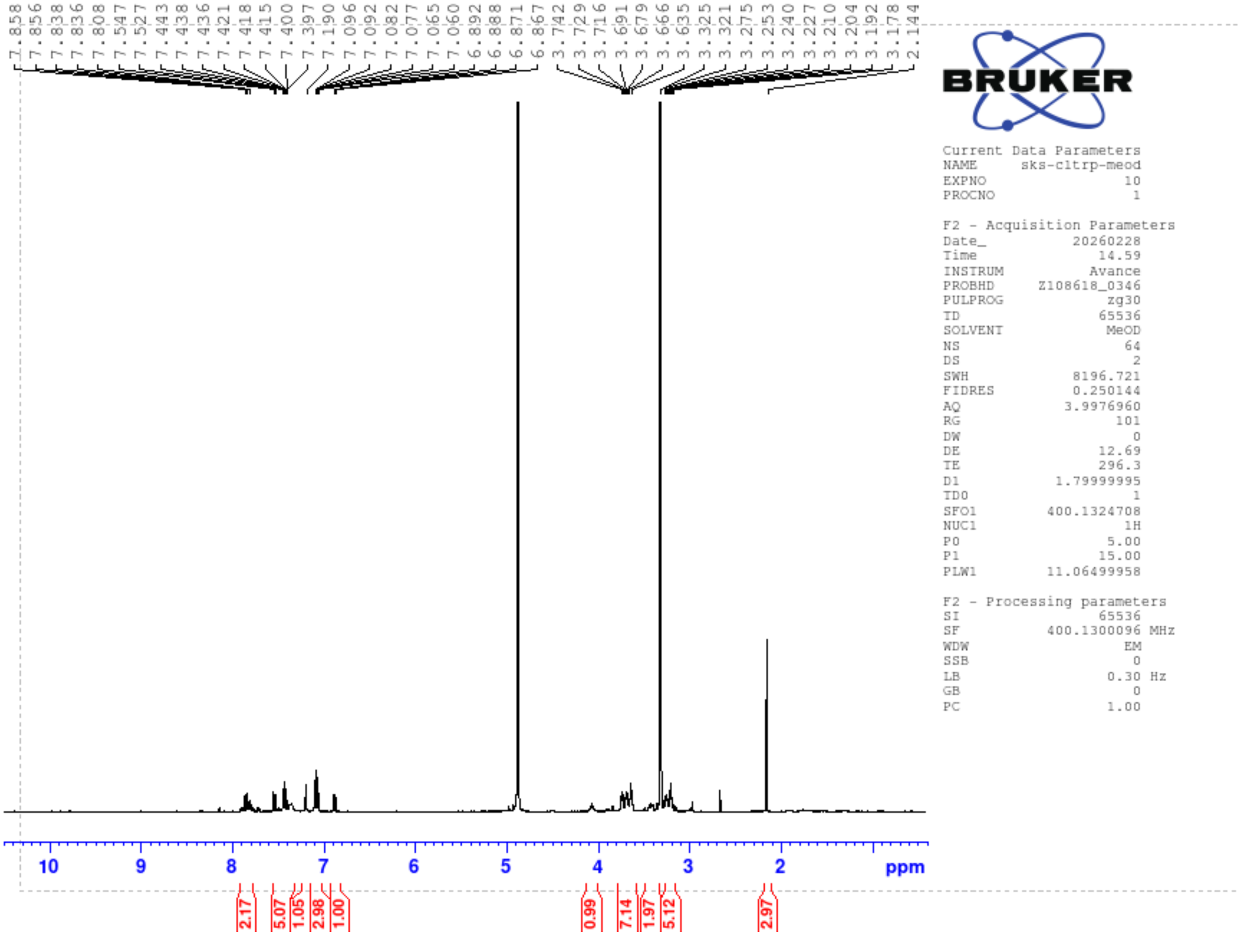

7.858
7.856
7.838
7.836
7.808
7.547
7.527
7.443
7.438
7.436
7.421
7.418
7.415
7.400
7.397
7.190
7.096
7.092
7.082
7.077
7.065
7.060
6.892
6.888
6.871
6.867
3.742
3.729
3.716
3.691
3.679
3.666
3.635
3.325
3.321
3.275
3.253
3.240
3.227
3.210
3.204
3.192
3.178
2.144
10 9 8 7 6 5 4 3 2 ppm
2.17
5.07
1.05
2.98
1.00
0.99
7.14
1.97
5.12
2.97
BRUKER
Current Data Parameters
NAME sks-cltrp-meod
EXPNO 10
PROCNO 1
F2 - Acquisition Parameters
Date_ 20260228
Time 14.59
INSTRUM Avance
PROBHD Z108618_0346
PULPROG zg30
TD 65536
SOLVENT MeOD
NS 64
DS 2
SWH 8196.721
FIDRES 0.250144
AQ 3.9976960
RG 101
DW 0
DE 12.69
TE 296.3
D1 1.79999995
TD0 1
SFO1 400.1324708
NUC1 1H
P0 5.00
P1 15.00
PLW1 11.06499958
F2 - Processing parameters
SI 65536
SF 400.1300096 MHz
WDW EM
SSB 0
LB 0.30 Hz
GB 0
PC 1.00

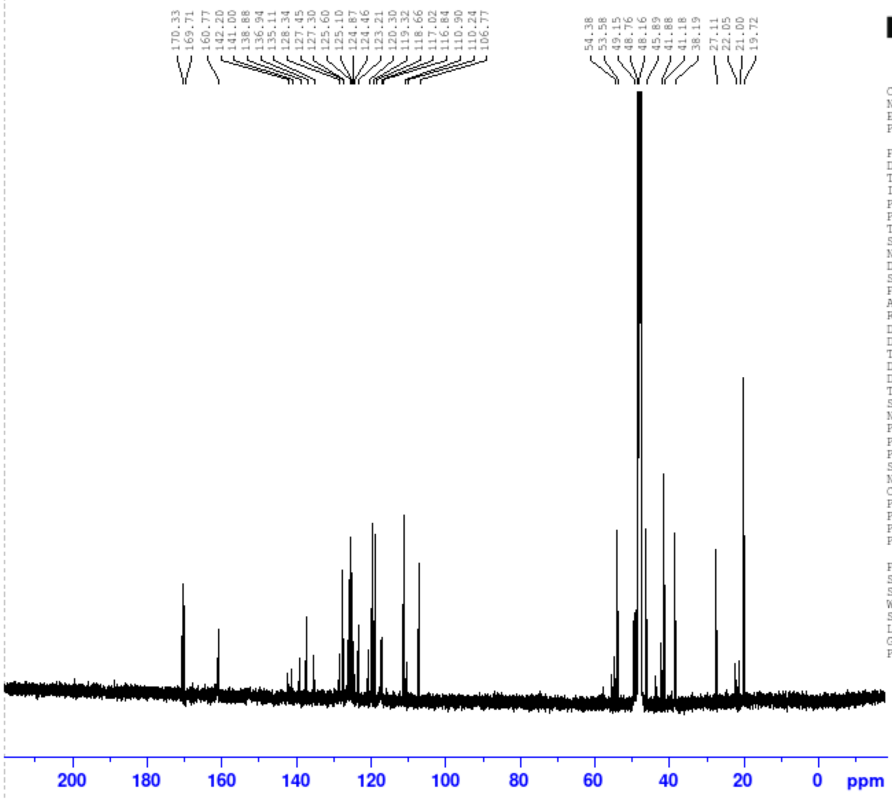

BRUKER

Current Data Parameters

| | |
|---|---|
| NAME | sks-217-cltrp-12c-meod |
| EXPNO | 10 |
| PROCNO | 1 |

F2 - Acquisition Parameters

| | | |
|---|---|---|
| Date_ | 20260304 | |
| Time | 14.31 | h |
| INSTRUM | CAB AV4 600 MHZ BASIC | |
| PROBHD | Z161159_0005 ( | |
| PULPROG | zgpg30 | |
| TD | 65536 | |
| SOLVENT | MeOD | |
| NS | 8000 | |
| DS | 4 | |
| SWH | 35714.286 | Hz |
| FIDRES | 1.089913 | Hz |
| AQ | 0.9175040 | sec |
| RG | 32 | |
| DW | 14.000 | usec |
| DE | 18.00 | usec |
| TE | 298.1 | K |
| D1 | 2.00000000 | sec |
| D11 | 0.03000000 | sec |
| TD0 | 1 | |
| SFO1 | 150.9279578 | MHz |
| NUC1 | 13C | |
| P0 | 3.97 | usec |
| P1 | 11.90 | usec |
| PLW1 | 87.09600067 | W |
| SFO2 | 600.1724007 | MHz |
| NUC2 | 1H | |
| CPDPRG2 | A000 | |
| PCPD2 | 70.00 | usec |
| PLW2 | 5.68470001 | W |
| PLW12 | 0.07058300 | W |
| PLW13 | 0.03550300 | W |

F2 - Processing parameters

| | | |
|---|---|---|
| SI | 32768 | |
| SF | 150.9128665 | MHz |
| WDW | EM | |
| SSB | 0 | |
| LB | 1.00 | Hz |
| GB | 0 | |
| PC | 1.40 | |

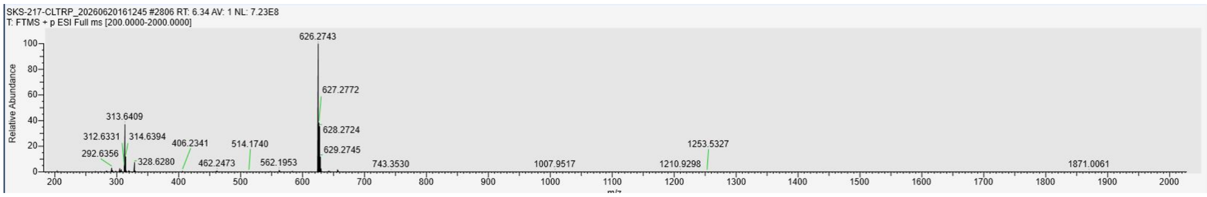

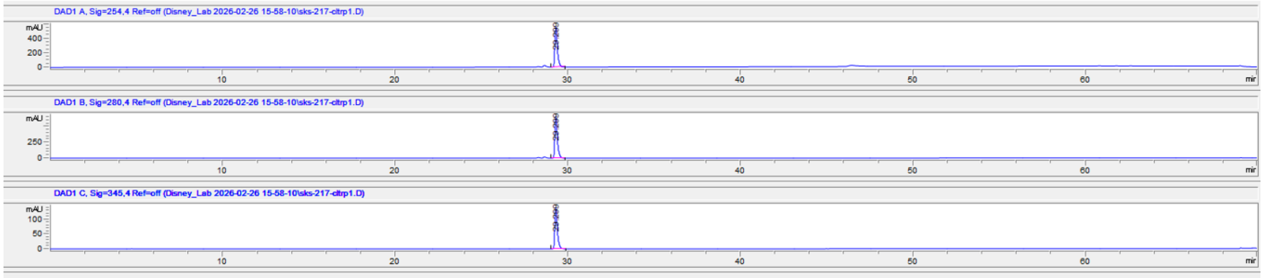

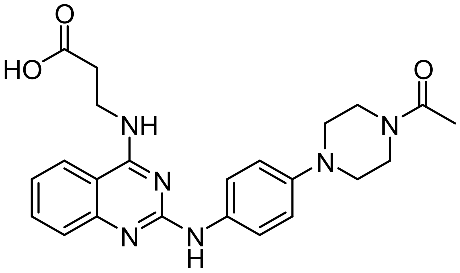

**44**

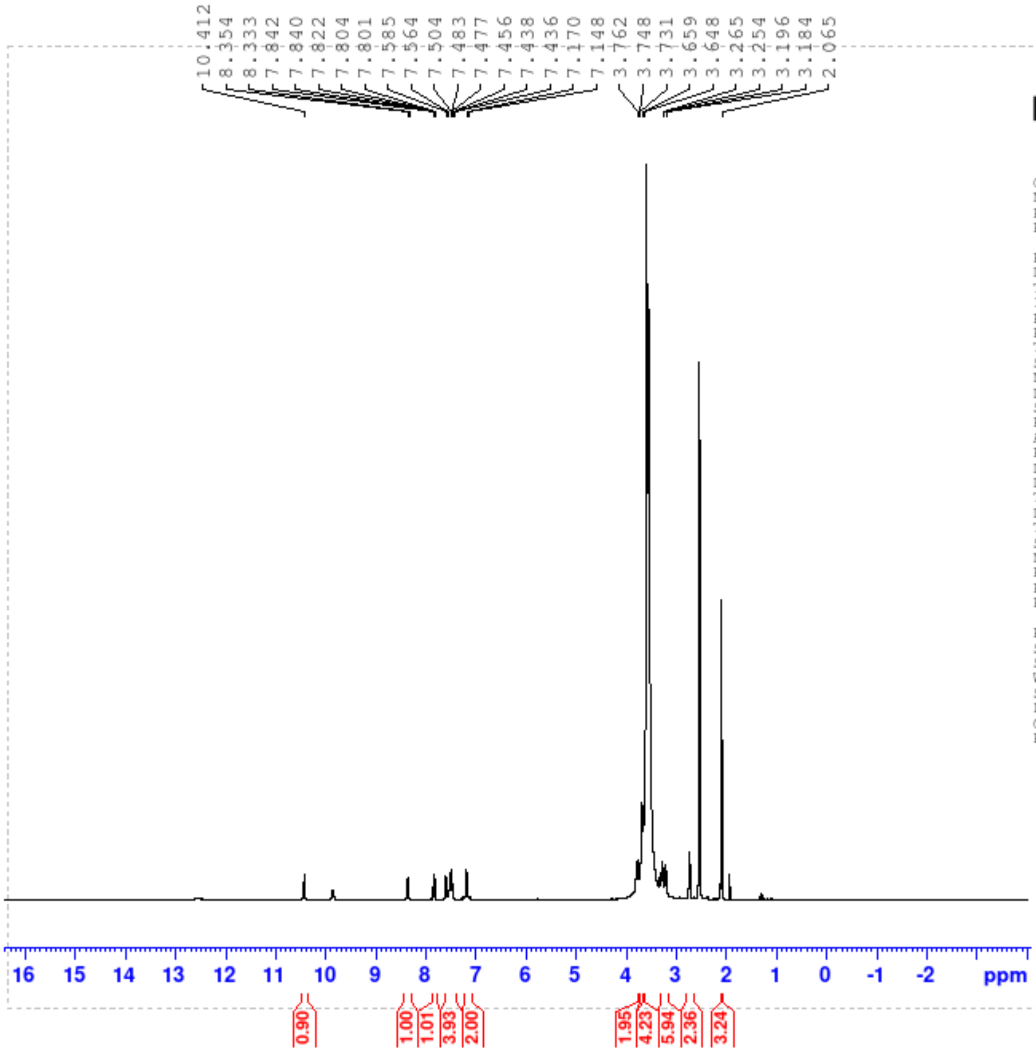

BRUKER

Current Data Parameters

| | |
|---|---|
| NAME | sks-217-acid |
| EXPNO | 10 |
| PROCNO | 1 |

F2 - Acquisition Parameters

| | | |
|---|---|---|
| Date_ | 20260511 | |
| Time | 18.04 | h |
| INSTRUM | CAB AV4 400 MHZ BASIC | |
| PROBHD | Z863001_0028 ( | |
| PULPROG | zg30 | |
| TD | 65536 | |
| SOLVENT | DMSO | |
| NS | 32 | |
| DS | 2 | |
| SWH | 8196.722 | Hz |
| FIDRES | 0.250144 | Hz |
| AQ | 3.9976959 | sec |
| RG | 101 | |
| DW | 61.000 | usec |
| DE | 12.35 | usec |
| TE | 295.3 | K |
| D1 | 2.00000000 | sec |
| TD0 | 1 | |
| SFO1 | 400.1324708 | MHz |
| NUC1 | 1H | |
| P0 | 5.67 | usec |
| P1 | 17.00 | usec |
| PLW1 | 10.22500038 | W |

F2 - Processing parameters

| | | |
|---|---|---|
| SI | 65536 | |
| SF | 400.1300000 | MHz |
| WDW | EM | |
| SSB | 0 | |
| LB | 0.30 | Hz |
| GB | 0 | |
| PC | 1.00 | |

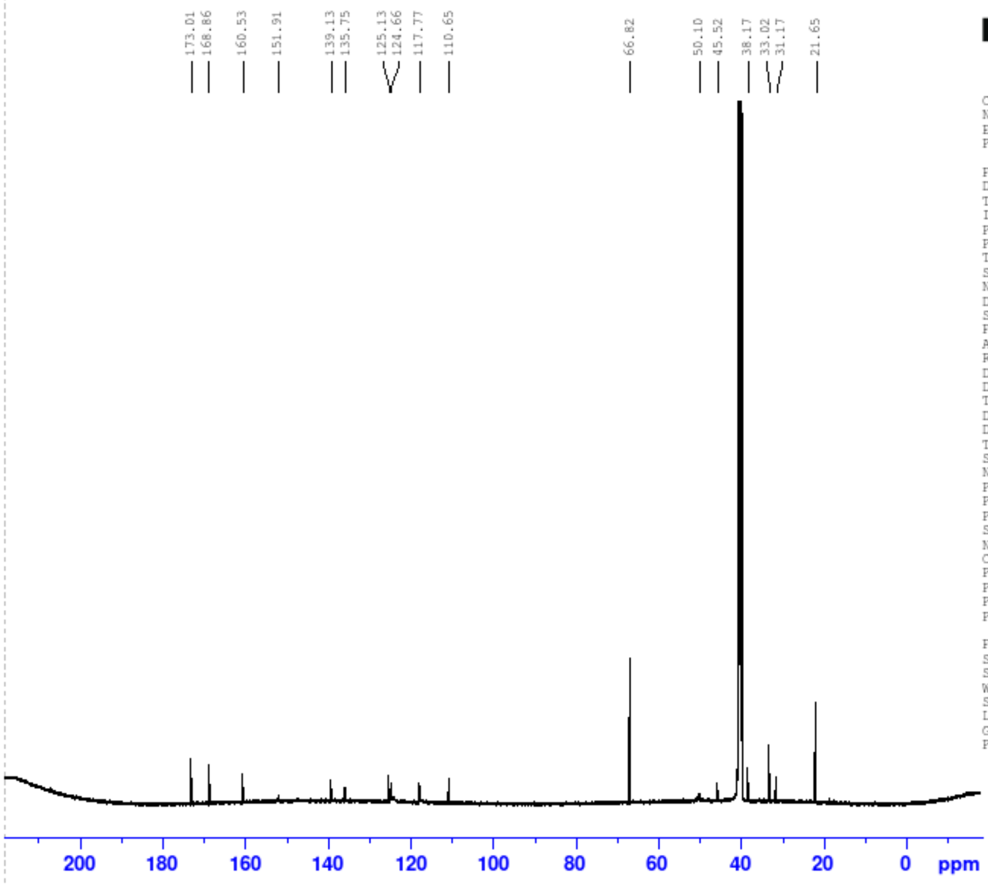

BRUKER

Current Data Parameters

| | |
|---|---|
| NAME | sks-217-acid |
| EXPNO | 10 |
| PROCNO | 1 |

F2 - Acquisition Parameters

| | | |
|---|---|---|
| Date_ | 20260512 | |
| Time | 14.29 | h |
| INSTRUM | CAB AV4 600 MHZ BASIC | |
| PROBHD | Z161159_0005 ( | |
| PULPROG | zgpg30 | |
| TD | 65536 | |
| SOLVENT | DMSO | |
| NS | 2048 | |
| DS | 4 | |
| SWH | 35714.286 | Hz |
| FIDRES | 1.089913 | Hz |
| AQ | 0.9175040 | sec |
| RG | 28.5 | |
| DW | 14.000 | usec |
| DE | 18.00 | usec |
| TE | 298.2 | K |
| D1 | 2.00000000 | sec |
| D11 | 0.03000000 | sec |
| TD0 | 1 | |
| SFO1 | 150.9204136 | MHz |
| NUC1 | 13C | |
| P0 | 3.97 | usec |
| P1 | 11.90 | usec |
| PLW1 | 87.09600067 | W |
| SFO2 | 600.1424006 | MHz |
| NUC2 | 1H | |
| CPDPRG2 | A000 | |
| PCPD2 | 70.00 | usec |
| PLW2 | 5.68470001 | W |
| PLW12 | 0.07058300 | W |
| PLW13 | 0.03550300 | W |

F2 - Processing parameters

| | | |
|---|---|---|
| SI | 32768 | |
| SF | 150.9053230 | MHz |
| WDW | EM | |
| SSB | 0 | |
| LB | 1.00 | Hz |
| GB | 0 | |
| PC | 1.40 | |

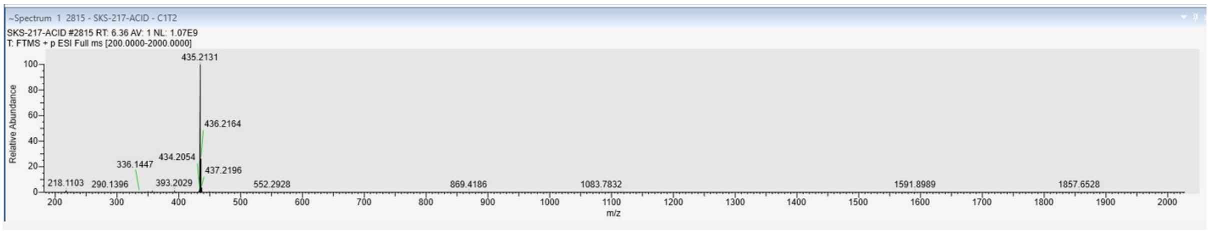

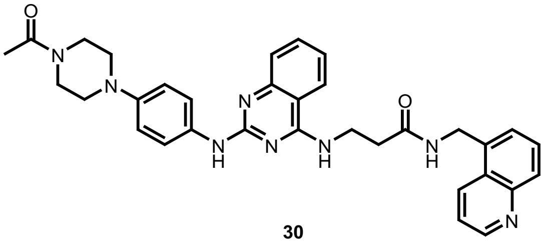

**30**

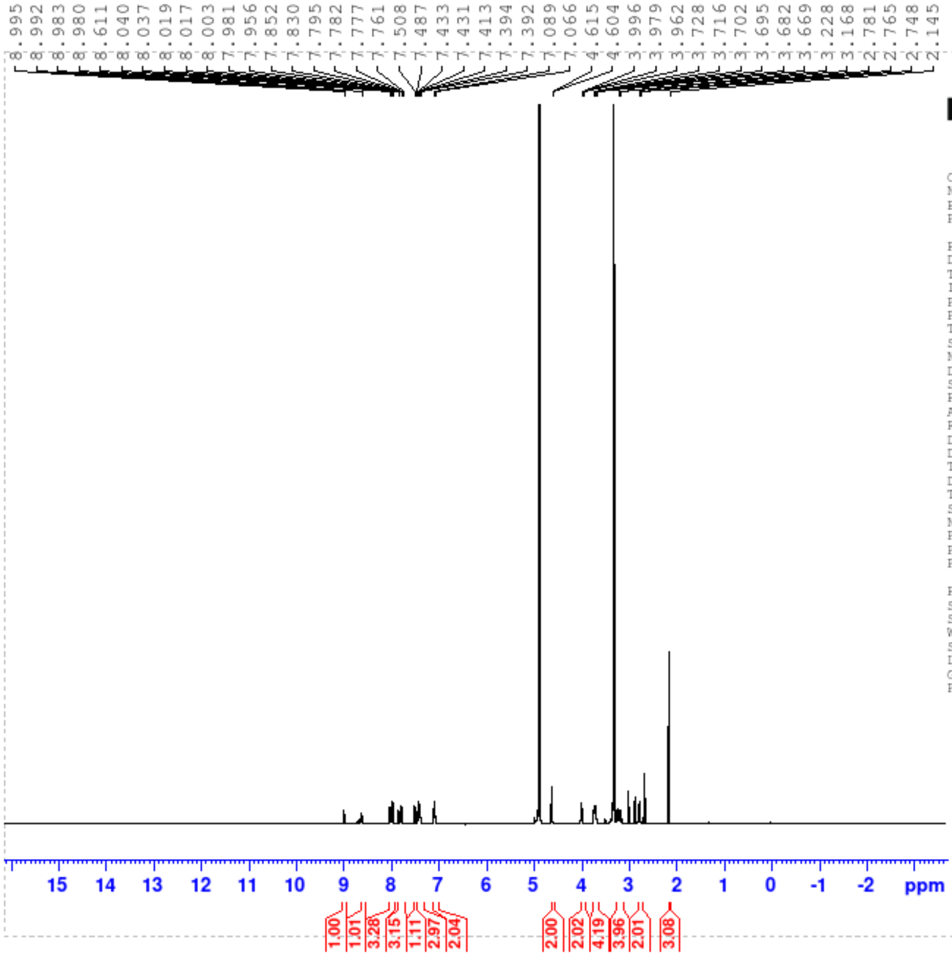

BRUKER

Current Data Parameters

| | |
|---|---|
| NAME | sks-217-2a5 |
| EXPNO | 10 |
| PROCNO | 1 |

F2 - Acquisition Parameters

| | | |
|---|---|---|
| Date_ | 20260220 | |
| Time | 14.22 | h |
| INSTRUM | CAB AV4 400 MHZ BASIC | |
| PROBHD | Z863001_0028 ( | |
| PULPROG | zg30 | |
| TD | 65536 | |
| SOLVENT | MeOD | |
| NS | 128 | |
| DS | 2 | |
| SWH | 8196.722 | Hz |
| FIDRES | 0.250144 | Hz |
| AQ | 3.9976959 | sec |
| RG | 101 | |
| DW | 61.000 | usec |
| DE | 12.35 | usec |
| TE | 294.8 | K |
| D1 | 2.00000000 | sec |
| TD0 | 1 | |
| SFO1 | 400.1324708 | MHz |
| NUC1 | 1H | |
| P0 | 5.67 | usec |
| P1 | 17.00 | usec |
| PLW1 | 10.22500038 | W |

F2 - Processing parameters

| | | |
|---|---|---|
| SI | 65536 | |
| SF | 400.1300097 | MHz |
| WDW | EM | |
| SSB | 0 | |
| LB | 0.30 | Hz |
| GB | 0 | |
| PC | 1.00 | |

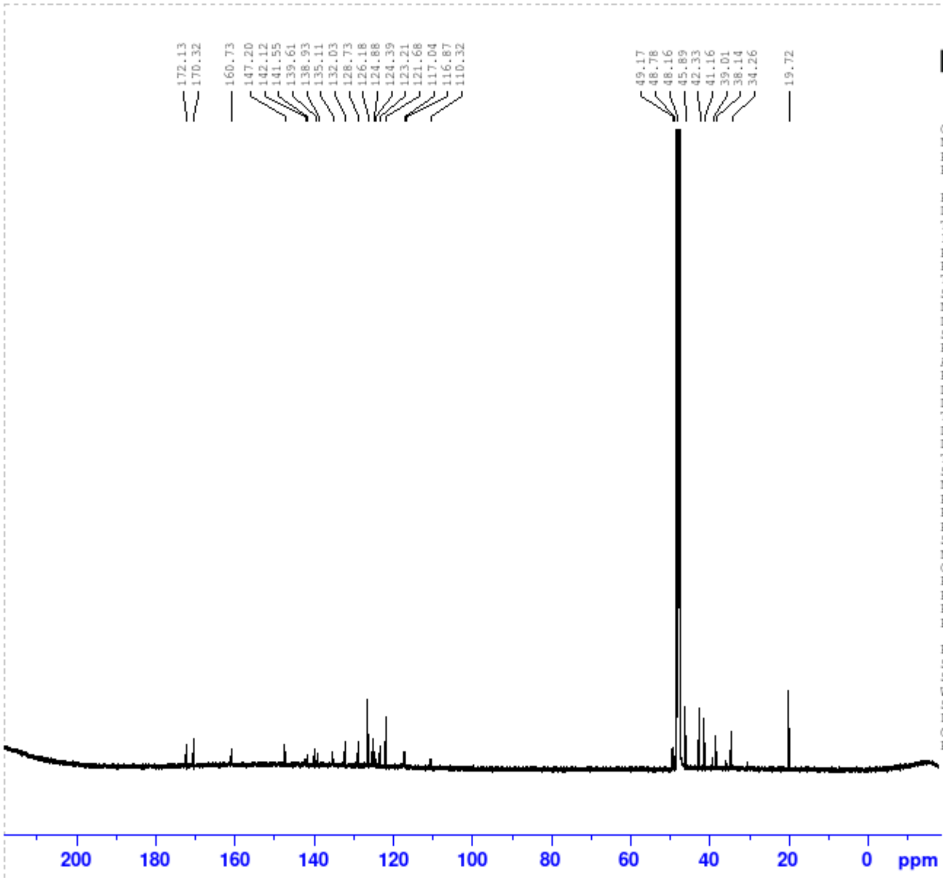

BRUKER

Current Data Parameters

| | |
|---|---|
| NAME | sks-217-2a5-022026 |
| EXPNO | 10 |
| PROCNO | 1 |

F2 - Acquisition Parameters

| | | |
|---|---|---|
| Date_ | 20260221 | |
| Time | 7.49 | h |
| INSTRUM | CAB AV4 600 MHZ BASIC | |
| PROBHD | Z161159_0005 ( | |
| PULPROG | zgpg30 | |
| TD | 65536 | |
| SOLVENT | MeOD | |
| NS | 8000 | |
| DS | 4 | |
| SWH | 35714.286 | Hz |
| FIDRES | 1.089913 | Hz |
| AQ | 0.9175040 | sec |
| RG | 32 | |
| DW | 14.000 | usec |
| DE | 18.00 | usec |
| TE | 298.2 | K |
| D1 | 2.00000000 | sec |
| D11 | 0.03000000 | sec |
| TD0 | 1 | |
| SFO1 | 150.9279578 | MHz |
| NUC1 | 13C | |
| P0 | 3.97 | usec |
| P1 | 11.90 | usec |
| PLW1 | 87.09600067 | W |
| SFO2 | 600.1724007 | MHz |
| NUC2 | 1H | |
| CPDPRG2 | A000 | |
| PCPD2 | 70.00 | usec |
| PLW2 | 5.68470001 | W |
| PLW12 | 0.07058300 | W |
| PLW13 | 0.03550300 | W |

F2 - Processing parameters

| | | |
|---|---|---|
| SI | 32768 | |
| SF | 150.9128665 | MHz |
| WDW | EM | |
| SSB | 0 | |
| LB | 1.00 | Hz |
| GB | 0 | |
| PC | 1.40 | |

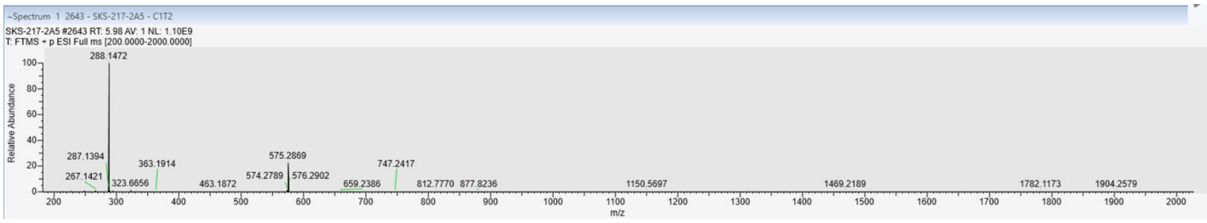

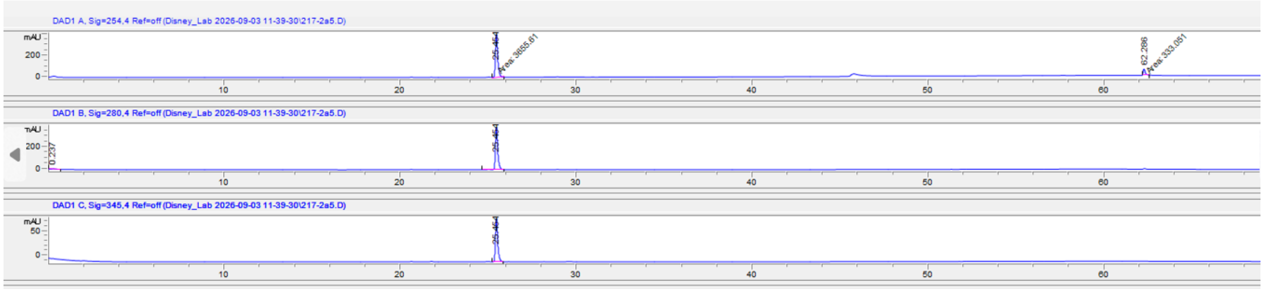

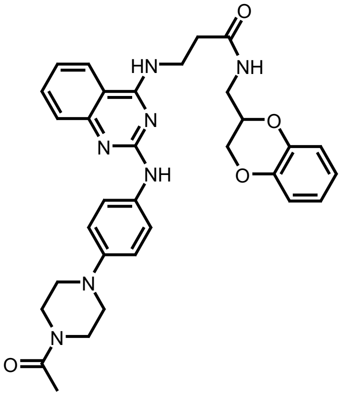

**32**

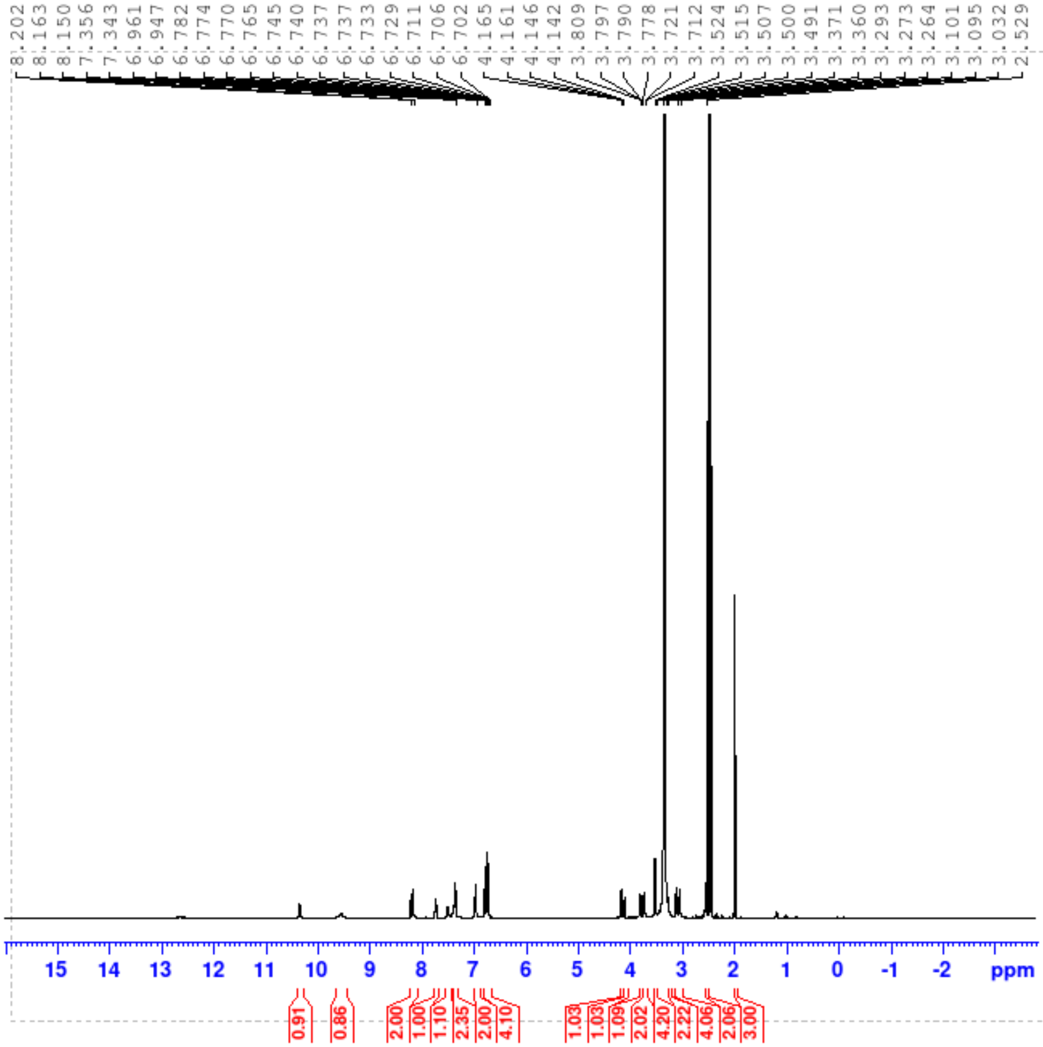

BRUKER

Current Data Parameters

| | |
|---|---|
| NAME | sks-217-1b7 |
| EXPNO | 10 |
| PROCNO | 1 |

F2 - Acquisition Parameters

| | | |
|---|---|---|
| Date_ | 20260521 | |
| Time | 14.55 | h |
| INSTRUM | CAB AV4 600 MHZ BASIC | |
| PROBHD | Z161159_0005 ( | |
| PULPROG | zg30 | |
| TD | 65536 | |
| SOLVENT | DMSO | |
| NS | 16 | |
| DS | 2 | |
| SWH | 11904.762 | Hz |
| FIDRES | 0.363304 | Hz |
| AQ | 2.7525120 | sec |
| RG | 20.2 | |
| DW | 42.000 | usec |
| DE | 14.42 | usec |
| TE | 298.2 | K |
| D1 | 2.00000000 | sec |
| TD0 | 1 | |
| SFO1 | 600.1437061 | MHz |
| NUC1 | 1H | |
| P0 | 2.60 | usec |
| P1 | 7.80 | usec |
| PLW1 | 5.68470001 | W |

F2 - Processing parameters

| | | |
|---|---|---|
| SI | 65536 | |
| SF | 600.1400436 | MHz |
| WDW | EM | |
| SSB | 0 | |
| LB | 0.30 | Hz |
| GB | 0 | |
| PC | 1.00 | |

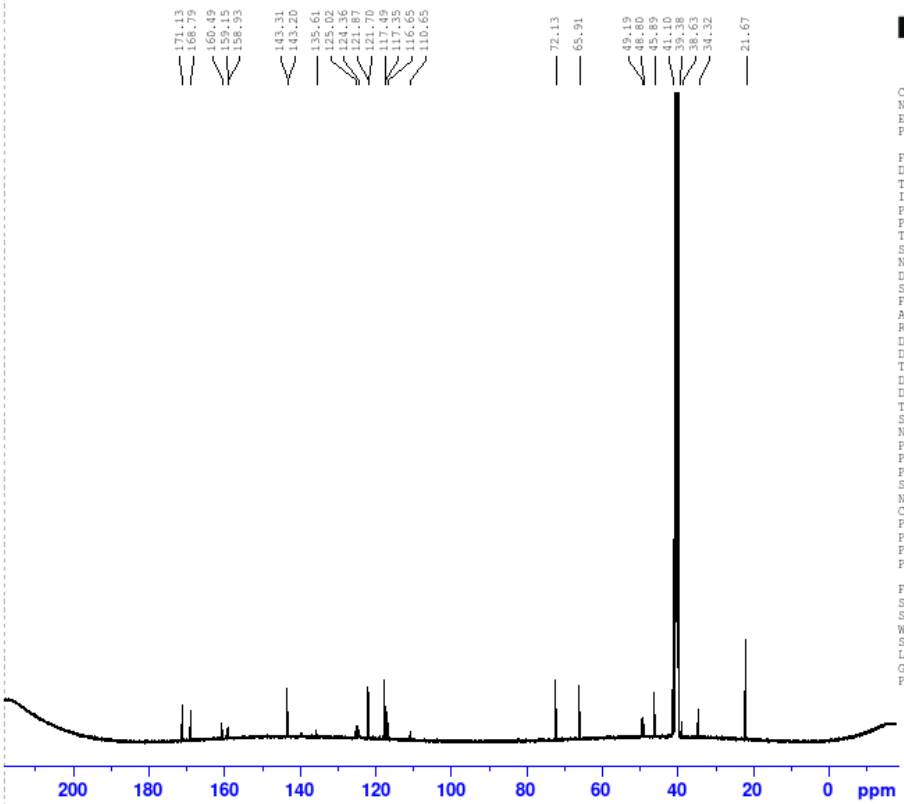

BRUKER

Current Data Parameters

| | |
|---|---|
| NAME | sks-217-1b7 |
| EXPNO | 11 |
| PROCNO | 1 |

F2 - Acquisition Parameters

| | | |
|---|---|---|
| Date_ | 20260521 | |
| Time | 18.14 | h |
| INSTRUM | CAB AV4 600 MHZ BASIC | |
| PROBHD | Z161159_0005 ( | |
| PULPROG | zgpg30 | |
| TD | 65536 | |
| SOLVENT | DMSO | |
| NS | 4000 | |
| DS | 4 | |
| SWH | 35714.286 | Hz |
| FIDRES | 1.089913 | Hz |
| AQ | 0.9175040 | sec |
| RG | 25.4 | |
| DW | 14.000 | usec |
| DE | 18.00 | usec |
| TE | 298.1 | K |
| D1 | 2.00000000 | sec |
| D11 | 0.03000000 | sec |
| TD0 | 1 | |
| SFO1 | 150.9204136 | MHz |
| NUC1 | 13C | |
| P0 | 3.97 | usec |
| P1 | 11.90 | usec |
| PLW1 | 87.09600067 | W |
| SFO2 | 600.1424006 | MHz |
| NUC2 | 1H | |
| CPDPRG2 | A000 | |
| PCPD2 | 70.00 | usec |
| PLW2 | 5.68470001 | W |
| PLW12 | 0.07058300 | W |
| PLW13 | 0.03550300 | W |

F2 - Processing parameters

| | | |
|---|---|---|
| SI | 32768 | |
| SF | 150.9053230 | MHz |
| WDW | EM | |
| SSB | 0 | |
| LB | 1.00 | Hz |
| GB | 0 | |
| PC | 1.40 | |

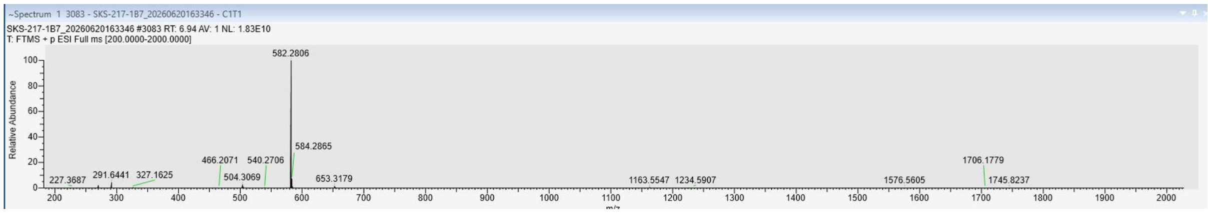

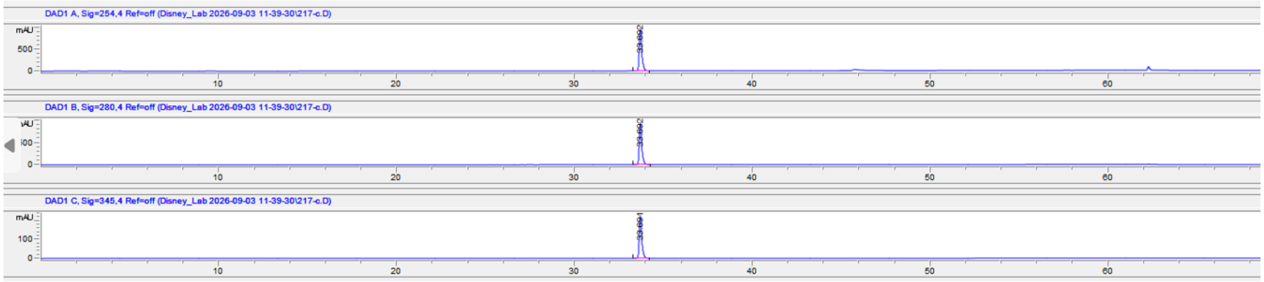

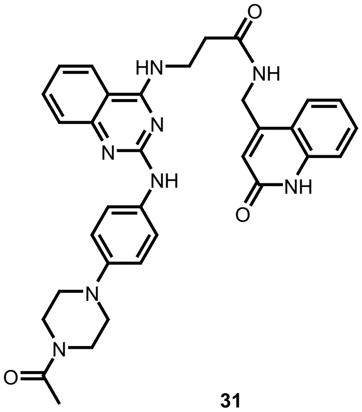

**31**

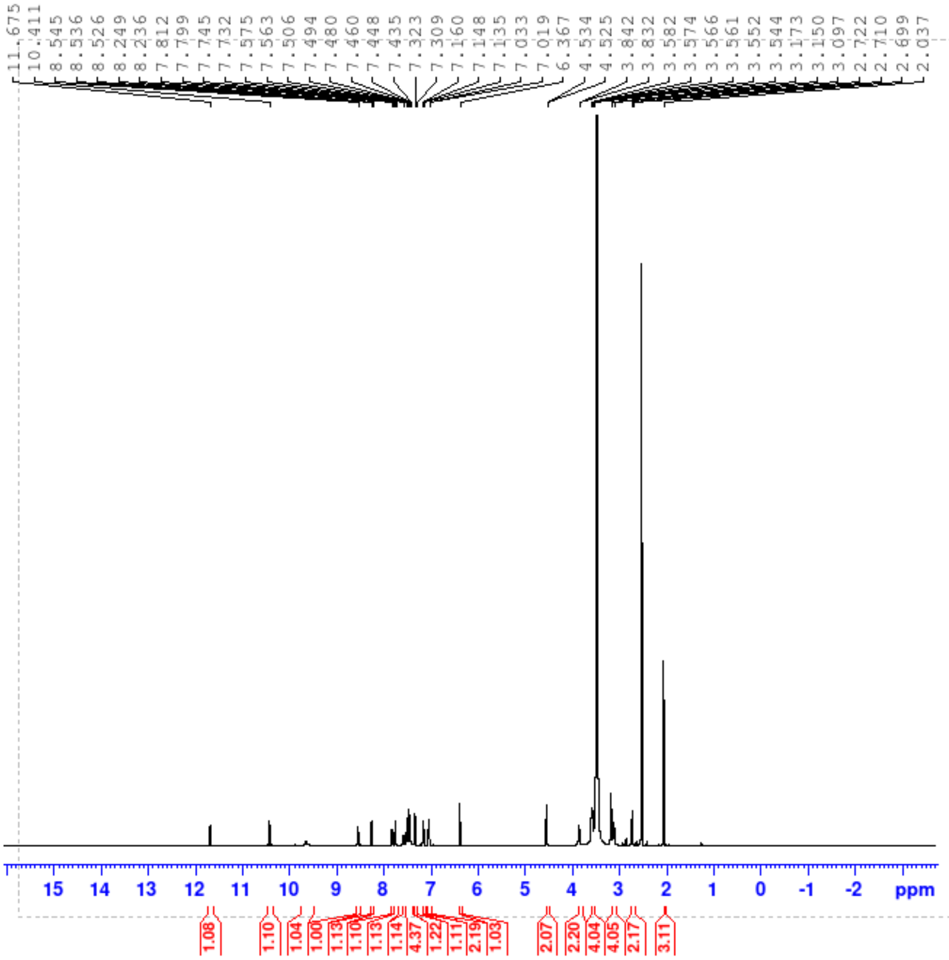

BRUKER

Current Data Parameters

| | |
|---|---|
| NAME | sks-217-5 dmso 600 1h |
| EXPNO | 10 |
| PROCNO | 1 |

F2 - Acquisition Parameters

| | | |
|---|---|---|
| Date_ | 20260522 | |
| Time | 1.17 | h |
| INSTRUM | CAB AV4 600 MHZ BASIC | |
| PROBHD | Z161159_0005 ( | |
| PULPROG | zg30 | |
| TD | 65536 | |
| SOLVENT | DMSO | |
| NS | 16 | |
| DS | 2 | |
| SWH | 11904.762 | Hz |
| FIDRES | 0.363304 | Hz |
| AQ | 2.7525120 | sec |
| RG | 18 | |
| DW | 42.000 | usec |
| DE | 14.42 | usec |
| TE | 298.2 | K |
| D1 | 2.00000000 | sec |
| TD0 | 1 | |
| SFO1 | 600.1437061 | MHz |
| NUC1 | 1H | |
| P0 | 2.60 | usec |
| P1 | 7.80 | usec |
| PLW1 | 5.68470001 | W |

F2 - Processing parameters

| | | |
|---|---|---|
| SI | 65536 | |
| SF | 600.1400000 | MHz |
| WDW | EM | |
| SSB | 0 | |
| LB | 0.30 | Hz |
| GB | 0 | |
| PC | 1.00 | |

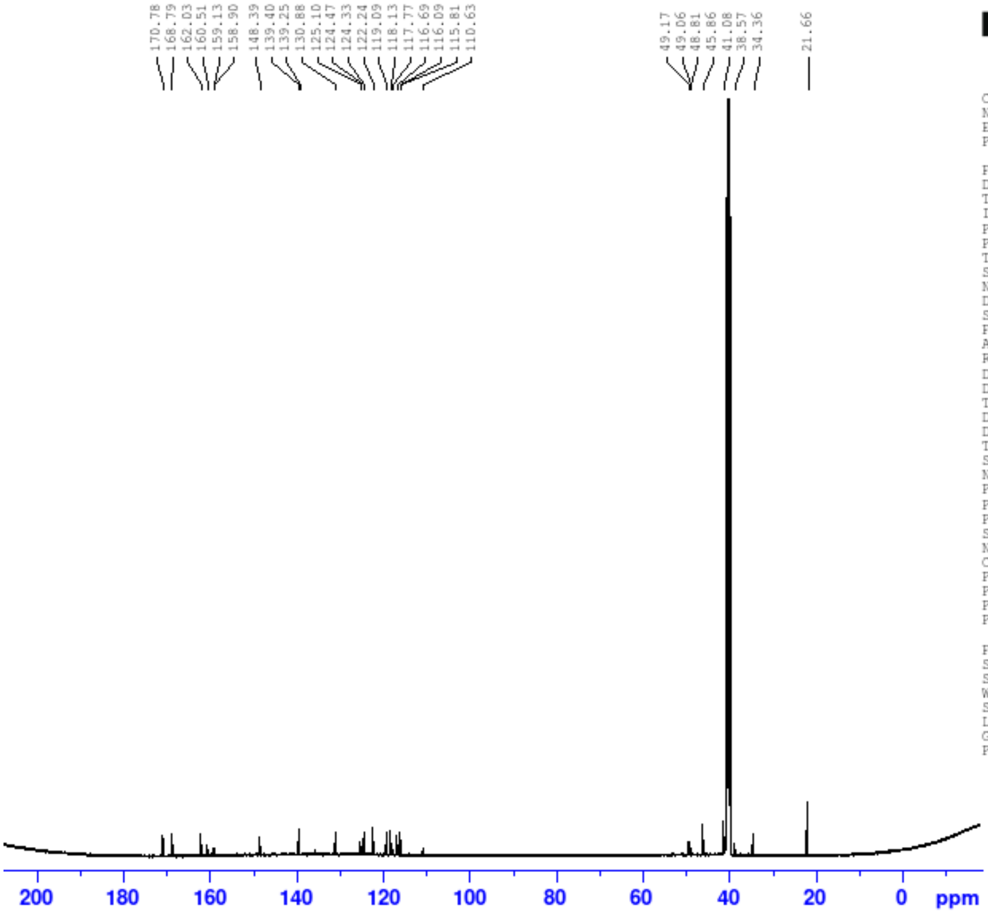

BRUKER

Current Data Parameters

| | |
|---|---|
| NAME | sks-217-5 dmso 600 13c |
| EXPNO | 12 |
| PROCNO | 1 |

F2 - Acquisition Parameters

| | | |
|---|---|---|
| Date_ | 20260522 | |
| Time | 4.37 | h |
| INSTRUM | CAB AV4 600 MHZ BASIC | |
| PROBHD | Z161159_0005 ( | |
| PULPROG | zgpg30 | |
| TD | 65536 | |
| SOLVENT | DMSO | |
| NS | 4000 | |
| DS | 4 | |
| SWH | 35714.286 | Hz |
| FIDRES | 1.089913 | Hz |
| AQ | 0.9175040 | sec |
| RG | 25.4 | |
| DW | 14.000 | usec |
| DE | 18.00 | usec |
| TE | 298.1 | K |
| D1 | 2.00000000 | sec |
| D11 | 0.03000000 | sec |
| TD0 | 1 | |
| SFO1 | 150.9204136 | MHz |
| NUC1 | 13C | |
| P0 | 3.97 | usec |
| P1 | 11.90 | usec |
| PLW1 | 87.09600067 | W |
| SFO2 | 600.1424006 | MHz |
| NUC2 | 1H | |
| CPDPRG2 | A000 | |
| PCPD2 | 70.00 | usec |
| PLW2 | 5.68470001 | W |
| PLW12 | 0.07058300 | W |
| PLW13 | 0.03550300 | W |

F2 - Processing parameters

| | | |
|---|---|---|
| SI | 32768 | |
| SF | 150.9053230 | MHz |
| WDW | EM | |
| SSB | 0 | |
| LB | 1.00 | Hz |
| GB | 0 | |
| PC | 1.40 | |

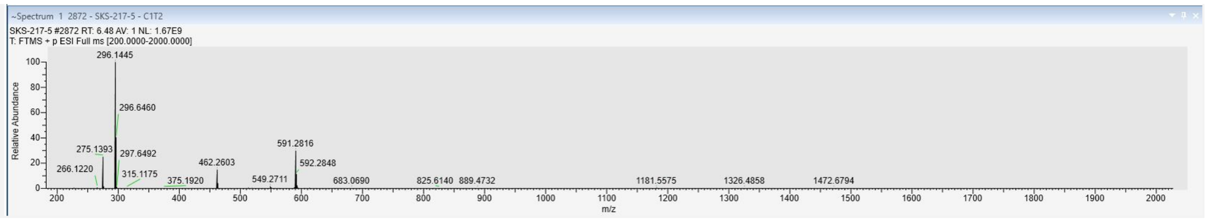

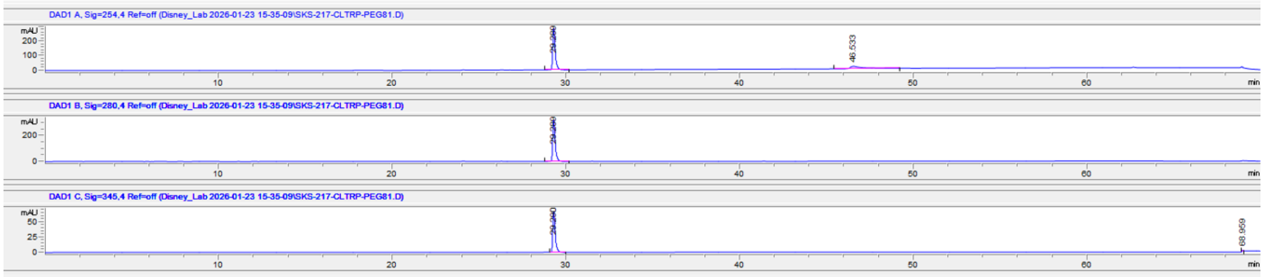

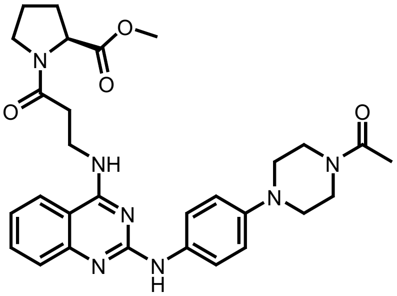

**45**

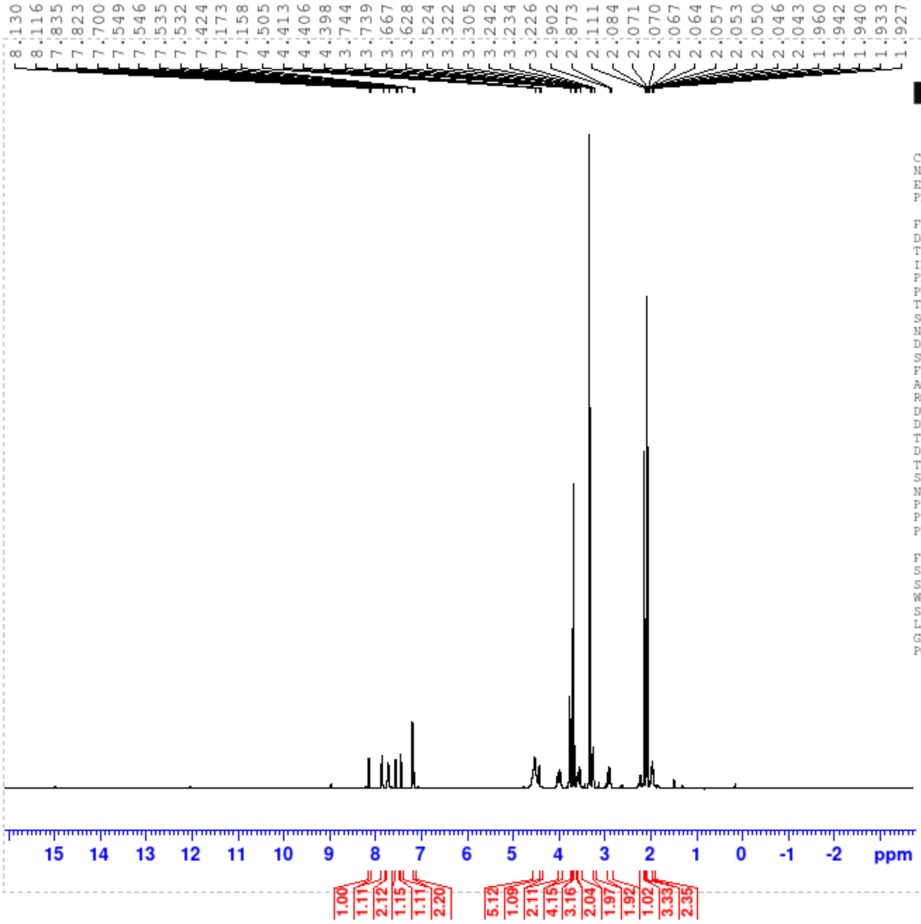

BRUKER

Current Data Parameters

| | |
|---|---|
| NAME | sks-217-promethyl-1h |
| EXPNO | 10 |
| PROCNO | 1 |

F2 - Acquisition Parameters

| | | |
|---|---|---|
| Date_ | 20260715 | |
| Time | 10.56 | h |
| INSTRUM | CAB AV4 600 MHZ BASIC | |
| PROBHD | Z161159_0005 ( | |
| PULPROG | zg30 | |
| TD | 65536 | |
| SOLVENT | Acetone | |
| NS | 16 | |
| DS | 2 | |
| SWH | 11904.762 | Hz |
| FIDRES | 0.363304 | Hz |
| AQ | 2.7525120 | sec |
| RG | 18 | |
| DW | 42.000 | usec |
| DE | 14.42 | usec |
| TE | 298.1 | K |
| D1 | 2.00000000 | sec |
| TD0 | 1 | |
| SFO1 | 600.1437061 | MHz |
| NUC1 | 1H | |
| P0 | 2.60 | usec |
| P1 | 7.80 | usec |
| PLW1 | 5.68470001 | W |

F2 - Processing parameters

| | | |
|---|---|---|
| SI | 65536 | |
| SF | 600.1400105 | MHz |
| WDW | EM | |
| SSB | 0 | |
| LB | 0.30 | Hz |
| GB | 0 | |
| PC | 1.00 | |
